# ER Stress Hormesis Is Associated with Adaptive Gene Expression Signatures That Persist Despite Resolution of Canonical UPR Signaling

**DOI:** 10.64898/2026.12.03.771156

**Authors:** Paulina Czechowicz, Magdalena Gebert, Anna Więch-Walow, Sylwia Koziol, Jakub Sławski, Mateusz Chmielarz, Sylwia Bartoszewska, Anna Barton, Leszek Kalinowski, David K. Crossman, Liliana Schaefer, James F. Collawn, Eric Chevet, Rafal Bartoszewski

## Abstract

Although hormetic adaptation induced by endoplasmic reticulum (ER) stress has been described in multiple experimental systems, the molecular mechanisms underlying acquisition of adaptive phenotypes remain poorly understood. In particular, the contribution of post-stress recovery phases has received little attention. Here, using recurrent low-dose exposure to two mechanistically distinct ER stressors, tunicamycin and thapsigargin, we demonstrate the acquisition of a stress dependent but stressor-independent hormetic phenotype characterized by attenuated induction of the canonical unfolded protein response (UPR) markers during a high-dose ER stress challenge. Analysis of the recovery kinetics revealed that canonical UPR markers returned largely to basal levels between consecutive stress episodes, indicating that sequential activation of classical UPR signaling is insufficient to explain the adaptive phenotype. In contrast, transcriptomic profiling uncovered extensive and progressive gene-expression remodeling associated with recovery, suggesting that recovery is associated with biological processes extending beyond the passive restoration of homeostasis. Integrative RNA-seq analyses, cross-preconditioning approaches, and independent experimental validation defined a stressor-independent adaptation-associated transcriptional signature associated with recurrent ER stress. Functional annotation revealed enrichment of pathways linked to metabolic regulation, mitochondrial function, proteostasis, and RNA metabolism. Among the validated candidates, several genes displayed progressive accumulation during recovery, with BCKDHA emerging as a reproducibly validated recovery-associated transcript. Functional analyses of the PPM1K–BCKDH axis linked recovery-associated gene-expression remodeling to metabolic adaptation and changes in cellular bioenergetics. Collectively, our findings identify a phase closely associated with adaptive ER stress responses and reveal recovery-associated transcriptional and metabolic reprogramming as a previously underappreciated component of ER stress hormesis that provides a framework for understanding how recurrent proteostatic challenges shape future cellular stress responses.

## INTRODUCTION

The endoplasmic reticulum (ER) is a central organelle responsible for secretory and transmembrane protein folding, post-translational modification, lipid biosynthesis, and maintenance of calcium homeostasis (1, 2). Perturbations of ER function caused by accumulation of improperly folded proteins, impaired protein trafficking, metabolic imbalance, or disruption of ER calcium homeostasis trigger a condition collectively referred to as ER stress (1, 2). To cope with stress, mammalian cells activate the unfolded protein response (UPR), an evolutionarily conserved signaling network coordinated by three ER-resident sensors: inositol-requiring enzyme 1 alpha (IRE1α), protein kinase RNA-like ER kinase (PERK), and activating transcription factor 6 alpha (ATF6α) (1–3). Activation of the UPR initiates coordinated transcriptional and translational programs aimed at reducing ER burden and restoring proteostasis. IRE1α promotes the unconventional splicing of XBP1 mRNA to generate the transcription factor XBP1s and regulates mRNA turnover through regulated IRE1-dependent decay. PERK attenuates global protein synthesis through phosphorylation of eIF2α while selectively enhancing translation of ATF4, a central regulator of amino acid metabolism, redox homeostasis, autophagy, and stress adaptation. ATF6 complements these pathways by inducing genes involved in protein folding and ER quality control (1–5). Together, these signaling branches determine whether cells successfully adapt to stress or engage apoptotic programs. Consequently, dysregulation of ER stress signaling contributes to numerous pathological conditions, including cancer, neurodegeneration, metabolic disease, and chronic inflammation (4, 6).

Although the molecular architecture of the unfolded protein response (UPR) has been characterized in considerable detail, substantially less is known about how cells adapt to recurrent episodes of ER stress. Most experimental studies have relied on acute, high-intensity pharmacological stimulation designed to maximize activation of canonical UPR pathways and characterize immediate stress responses (7, 8). In contrast, cells *in vivo* are more likely to experience repeated low-intensity proteostatic disturbances associated with chronic inflammation, metabolic imbalance, environmental exposures, or fluctuating oxygen availability. Under such conditions, cellular responses are likely to involve repeated cycles of stress and recovery rather than a single severe insult (1, 2, 9).

Accumulating evidence indicates that transient activation of ER stress signaling can induce adaptive states that enhance resistance to subsequent challenges, a phenomenon commonly referred to as ER hormesis or ER preconditioning (9, 10). Experimental models employing tunicamycin (Tm), thapsigargin (Thp), ischemic preconditioning, and genetic perturbations of ER proteostasis have demonstrated that mild ER stress may elicit protective rather than deleterious responses (10–12). These observations suggest that adaptive responses can emerge following repeated activation of ER stress pathways. However, the molecular processes underlying acquisition of such adaptive phenotypes remain incompletely understood (7, 10, 13). Importantly, most mechanistic studies of ER hormesis have focused on signaling events occurring during stress exposure itself. Comparatively little attention has been devoted to the biological significance of the recovery periods separating successive stress episodes (5, 14). Because adaptive phenotypes emerge after repeated cycles of stress and recovery, it remains unclear whether adaptation is maintained primarily through canonical signaling events occurring during ER stress or whether it is associated with broader cellular programs that develop during recovery and persist between successive stress exposures (10).

To address this question, we built upon our previous work defining low-dose tunicamycin and thapsigargin conditions that were sufficient to activate early UPR signaling while preserving cellular viability (15). Because these agents induce ER stress through distinct primary mechanisms, inhibition of protein glycosylation and disruption of ER calcium homeostasis, respectively, they provide an opportunity to identify adaptive responses that are independent of the initiating stress signal (15–17). We therefore established a recurrent ER stress paradigm incorporating repeated mild exposures and used this system to investigate the acquisition of ER stress tolerance. Using integrated RNA sequencing, cross-preconditioning, and experimental validation approaches, we sought to identify the molecular programs associated with adaptation to recurrent ER stress. We show that hormetic adaptation is accompanied by a reproducible stressor-independent gene expression signature that persists despite attenuation of canonical UPR signaling. Furthermore, we identify candidate pathways related to metabolism, proteostasis, RNA homeostasis, and mitochondrial function associated with the hormetic phenotype. We validated candidate genes and explored the functional relevance of selected recovery-associated transcripts in the context of ER stress adaptation. Together, these findings provide new insights into the molecular programs associated with ER stress hormesis and establish a framework for understanding how recurrent low-intensity ER stress reshapes subsequent cellular responses to ER stress

## MATERIALS AND METHODS

### Cell lines and culture conditions

Cell lines were obtained from ATCC: HeLa (CCL-2™), MDA-MB-231 (HTB-26™) and hTERT-HPNE (ACS-2103F™). Hela and MDA-MB-231 cell were cultured in Minimum Essential Modified Eagle’s Medium with 2 mM L-glutamine (MEM; Biowest, L0416) with antibiotics (penicillin 100 U/mL, streptomycin 100 µg/mL (Biowest, L0018)) and 10% fetal bovine serum (FBS, Sigma, F7524). HPNE cells were cultured in Dulbecco′s Modified Eagle′s Medium (Sigma, D5030) containing 25% of M3:10A™ medium (INCELL Corporation LLC, M310A-500). All cell lines were cultured in humidified incubator at 37°C in 5% CO_2_ in 6-well plates or 10 mm dishes and allowed to grow to 70–80% confluence prior to the start of the experiments.

### Induction of ER stress and activation of the UPR

Pharmacological induction of ER stress and activation of the UPR were performed as we previously described (15–19). Briefly, cell were treated with Tunicamycin (Tm, Sigma, T7765) or Thapsigargin (Thp, Sigma, T9033) with concentrations corresponding to low ER stress: 0.5 µg/mL (Tm) and 2.5 nM (Thp) and high (standard) ER stress: 2.5 µg/mL (Tm) and 50 nM (Thp) for the specified time periods. For the pharmacological inhibition of each UPR branch, cells were also treated with: 4µ8C (IRE1α inhibitor, 10 µM; Sigma SML0949), Ceapin-A7 (ATF6 inhibitor, 4 µM; Sigma SML2330) and ISRIB (inhibitor of the eIF2α–eIF2B arm of the integrated stress response (20, 21), 1 µM; Sigma SML0843). Control cells were treated in the presence of DMSO vehicle (Sigma, D2650).

### Isolation of RNA

Total RNA (containing both mRNA and miRNA) was isolated using miRNeasy kit (Qiagen) according to manufacture instructions. RNA concentrations were calculated based on the absorbance at 260 nm. RNA samples were stored at −20 °C until use.

### Measurement of mRNA quantitative real time PCR (qRT PCR)

The TaqMan™ RNA-to-CT™ 1-Step Kit (Applied Biosystems™, 4392938) was used as previously described (22), following the manufacturer’s protocol, including a 20-minute reverse-transcription step at 50°C. Relative mRNA levels were calculated using the 2⁻ΔΔCt method with the superoxide dismutase 1 (*SOD1*) and neutral ribosomal phosphoprotein P0 (*RPLP0*) genes as reference genes for the mRNA. For NGS data validation, 96 custom TaqMan expression array plates were used. TaqMan probe ids used are provided in Supplementary Tables 1-2. All probes were obtained from Life Technologies (Warsaw, Poland).

### Western blots

Cells were lysed on ice for 15 min in RIPA buffer (Sigma-Aldrich, R0278) supplemented with cOmplete Mini protease inhibitor. Lysates were homogenized by passing the suspension 20 times through a 27-gauge needle. Insoluble debris was removed by centrifugation (15,000 × g, 15 min, 4°C). Protein concentrations were measured using the DC Protein Assay (Bio Rad, 5000111) with bovine serum albumin (BSA; Biowest, P6155-KG) as a standard. Equal amounts of protein were mixed with 4× Laemmli buffer and heated for 5 min at 95°C before separation on Criterion TGX Stain Free 4 – 15% gradient gels (Bio Rad, 5678084) or Mini PROTEAN TGX Stain Free gels (Bio Rad, 4568084). Proteins were transferred to PVDF membranes at 300 mA for 90 min at 4°C. Membranes were blocked overnight in TBS (20 mM Tris, 150 mM NaCl, pH 7.6) containing 5% BSA and 0.5% Tween 20 (IBI Scientific, IB07200). Primary antibodies were applied in TBST containing 3% BSA). Primary antibodies used in this study: XBP1s (Cell Signaling Technology, #12782), phospho-IRE1α (Abcam, ab243665), CHOP (Cell Signaling Technology, #2895), HSPA5 (BiP; Sigma, HPA038845), phospho-eIF2α (Cell Signaling Technology, #9721), BCKDH-E1α (total; Cell Signaling Technology, #90198), phospho-BCKDH-E1α (Cell Signaling Technology, #40368). Following washes in TBST, membranes were incubated with horseradish peroxidase–conjugated goat anti-rabbit IgG secondary antibody (Bio Rad, 1706515) or mouse IgG secondary antibody (Bio Rad, 1706516). Signal detection was performed using SuperSignal West Femto substrate (Thermo Fisher Scientific, 34096), and chemiluminescence was recorded with a ChemiDoc XRS imaging system (Bio Rad). Band intensities were quantified using Image Lab software v4.1 (Bio Rad). All figures presenting Western blot data are provided in **Supplementary Material 1.**

### Next-generation RNA sequencing analyses

Cells treated with Tm, Thp, or DMSO vehicle control (as specified in the Results section) were used for RNA sequencing analyses. Following total RNA isolation, activation of the unfolded protein response was verified by quantitative real-time PCR analysis of canonical UPR markers. After rRNA depletion, sequencing libraries were prepared and subjected to 75-bp single-end sequencing using the Illumina NextSeq 550 platform (Illumina, San Diego, CA, USA). Read quality was assessed using FastQC v0.11.9. Adapter trimming and quality filtering were performed prior to downstream analyses, and only high-quality reads (mean Phred score >30) were retained. Sequencing reads were aligned to the human reference genome (GENCODE GRCh38.p13, Release 32) (23) using STAR version 2.7.3a (24) with the following parameters: --outReadsUnmapped Fastx --outSAMtype BAM SortedByCoordinate --outSAMattributes All. Gene-level read counts were generated using HTSeq-count version 0.11.3 (-m union -r pos -t exon -i gene_id -a 10 -s no -f bam)(25). The RNA-seq dataset consisted of 13 libraries representing 11 experimental conditions, with biological replicates available for a subset of conditions. Differential expression analysis was performed using DESeq2 for datasets containing biological replicates (26). For datasets lacking biological replicates, transcript abundance was estimated using Cufflinks and Cuffdiff (27, 28), and the resulting differential expression analyses were considered exploratory and used only for hypothesis generation. Genes identified in non-replicated datasets were not considered further unless independently validated experimentally. Genes were considered differentially expressed at an adjusted P value (FDR) < 0.05 and |log2FC| > 2. Candidate genes identified by RNA sequencing were subsequently validated experimentally by quantitative real-time PCR. Only genes that were reproducibly validated in independent biological experiments and exhibited concordant expression changes under both tunicamycin- and thapsigargin-induced ER stress conditions were retained as candidate hormesis-associated genes. Functional enrichment analyses were performed using WebGestalt (29). To minimize overinterpretation, analyses were restricted to experimentally supported annotations and only over-representation analysis (ORA) of experimentally validated annotations was performed. Results were independently verified using Enrichr (30) as previously described (22).

### siRNA transfections

Cells were transfected using the Lipofectamine RNAiMax (Invitrogen, 13778030) according to manufacturer’s protocol. The siRNAs were used at a final concentration of 20 nM for single knockdown. The transfected cells were cultured for 2 days prior to further analysis. Silencer Select Negative Control Ambion No. 1 (Invitrogen™, 4404021) was used as a control. In this study, siRNAs for following genes were used: BCKDHA (Invitrogen, s1910), ETV2 (Invitrogen, s229788), PLPP5 (PPAPDC1B; Invitrogen, s229913), SAP30 (Invitrogen, s16819), SRPRA (Invitrogen, s13456), TGIF1 (Invitrogen, s14080), PPM1K (Invitrogen, s45745), CREB5 (Invitrogen, s18422), CBY1 (Invitrogen, n342762). The efficiencies of siRNA-mediated knockdowns in all three cell lines used in this study are presented in **Supplementary Material 2.**

### CCK-8 for viability assay

HeLa cells were seeded in 96-well plates at a density of 8 × 10³ cells per well. Cells were exposed to tunicamycin (Tm; 0.5 or 4 µg/mL) or thapsigargin (Thp; 2.5 or 50 nM), corresponding to low- and high-stress conditions, respectively, for 0, 2, 4, 6, 8, 16, or 24 h. Cell viability was assessed using the Cell Counting Kit-8 (CCK-8) assay (Sigma-Aldrich 96992). Following treatment, 10 µL of CCK-8 reagent was added to each well, and cells were incubated for an additional 2 h at 37°C. Absorbance was measured at 450 nm using a Cytation 3 multimode imaging reader (BioTek). Cell viability was expressed relative to the corresponding untreated control, which was set to 100%.

### Seahorse XF metabolic assays

HeLa cells were cultured under standardized conditions in respective media and transfected with siRNAs as described above. Following the Tm and Thp treatment with DMSO as negative control, the media was replaced with DMEM XF Assay Media (Agilent Technologies, Santa Clara, CA), freshly supplemented prior to the experiment with glucose (25 mM), pyruvate (1 mM), and L-glutamine (2 mM). Before each assay, cells underwent a 1-hour incubation for degassing, followed by brightfield imaging using the Cytation5 Cell Imaging Multimode Reader (BioTek, Agilent, USA). During the ATP Rate Assay (Agilent Seahorse ATP Rate Assay Kit), oxygen consumption rate (OCR) and extracellular acidification rate (ECAR) were measured before and after sequential injections of 1.5 µM oligomycin and 1 µM rotenone/antimycin A mix (RAA), using the Seahorse XF96 Pro Analyzer. Analogously, during the Mito Stress Test (Agilent Seahorse Mito Stress Test Kit), OCR and ECAR were measured before and after the sequential injections of the same oligomycin and RAA concentration with an additional step of 1 µM FCCP (carbonyl cyanide-4 (trifluoromethoxy) phenylhydrazone) between those two. For each experiment, six to eight technical replicates were seeded per cell line. Normalization was performed using fluorescence Hoechst staining on the Cytation5 reader and expressed as a value per 1,000 cells. Data analysis was conducted using the dedicated Seahorse Wave software (Agilent).

### Statistical analysis

Results were expressed as means ± standard deviations (SD) in the case of technical replications and as means ± standard error (SE) for several independent experiments. Statistical significance among means was determined using one-way and two-way ANOVA test with *P* < 0.05 considered significant. “N” depicts number of biological replicates, “n” depicts number of technical replicates, all experiments were performed at minimum 3 technical replicates. All analyses were performed using GraphPad Prism version 11.2.0 (GraphPad Software, San Diego, CA). If representative results are presented, the remaining results are available as datasets.

## RESULTS

### Mild ER stress induces a reproducible hormetic phenotype in HeLa cells

Our previous studies established experimental conditions in which low concentrations of tunicamycin (Tm) and thapsigargin (Thp) induce moderate endoplasmic reticulum (ER) stress while preserving cell viability and recovery capacity (15). To investigate adaptation to recurrent ER stress, we extended this model by introducing repeated stress-recovery cycles, enabling assessment of cellular responses to successive mild ER stress episodes. We first defined experimental conditions suitable for induction of adaptive responses. Despite acting through distinct mechanisms, low-dose Tm and Thp induced highly comparable early unfolded protein response (UPR) activation patterns, characterized by increased expression of canonical UPR markers including *HSPA5* (*BiP*), *XBP1s*, *DDIT3* (*CHOP*), and *ERN1* (**Figure 1A**). Although Thp elicited faster response kinetics than Tm, both stressors produced coordinated activation of the canonical UPR during the early phase of ER stress. Importantly, measurable induction of canonical UPR markers was already evident after 6 h of exposure to the stressors, while cell viability remained largely unaffected at low-dose conditions **(Figure 1B)**. Because a 6-h exposure induced robust early UPR activation while preserving cell viability, this time point was selected for all subsequent preconditioning experiments.

**Figure 1.**
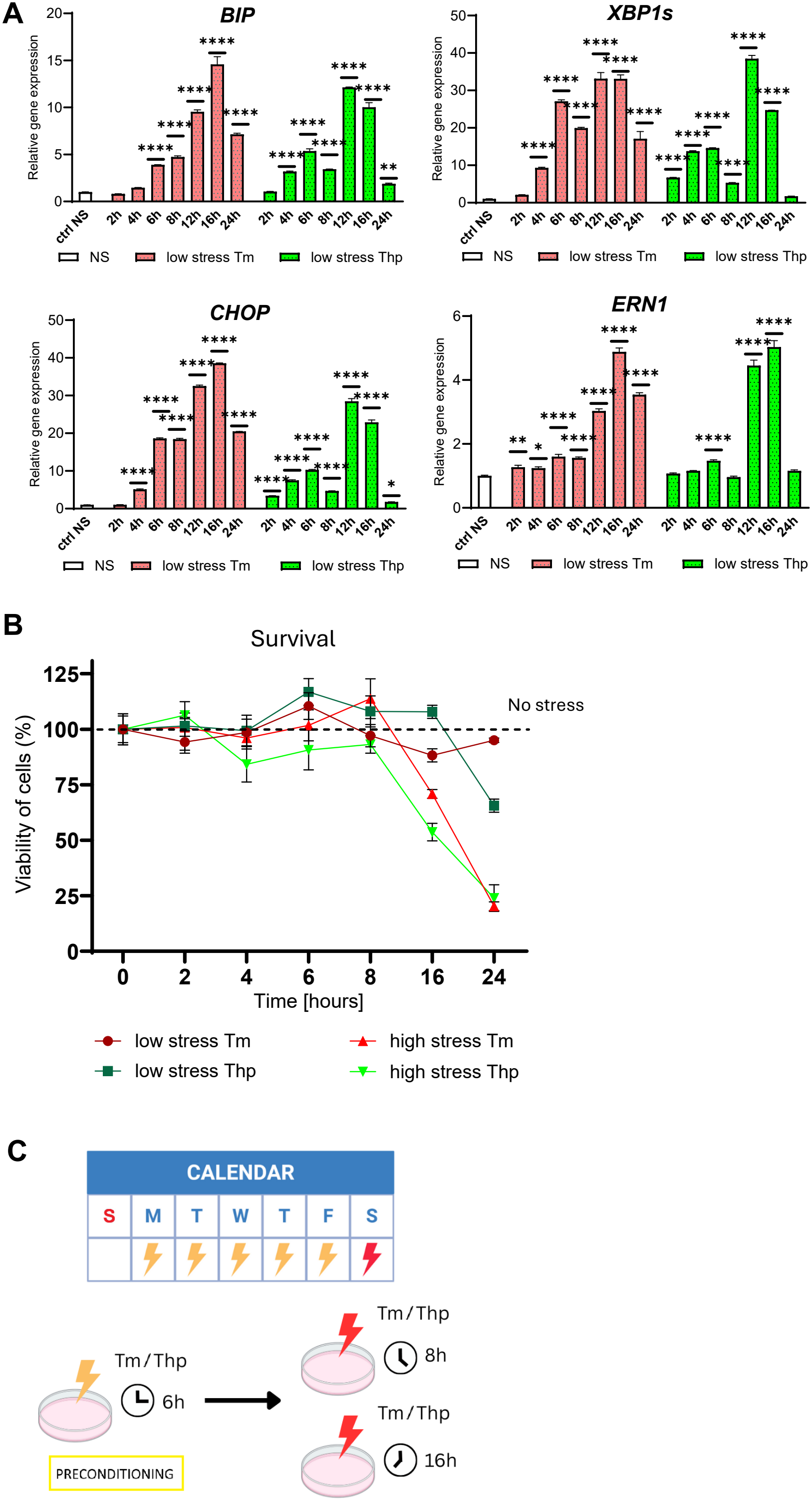
Establishment of a recurrent mild ER stress preconditioning model in HeLa cells. (**A**) Time-dependent transcriptional responses to mild ER stress. Relative mRNA expression of *HSPA5* (*BiP)*, *XBP1s*, *DDIT3* (*CHOP*), and *ERN1* (*IRE1*α) was determined in HeLa cells exposed to low-dose tunicamycin (Tm; 0.5 µg/mL) or thapsigargin (Thp; 2.5 nM) for the indicated times up to 24 h. Expression levels were normalized to non-stressed (NS) controls (*n=3*). (**B**) Cell viability during low- and high-dose ER stress. HeLa cells were exposed to low-dose Tm (0.5 µg/mL) or Thp (2.5 nM), or high-dose Tm (2.5 µg/mL) or Thp (50 nM), for the indicated times up to 24 h. Cell viability was assessed using the CCK-8 assay and expressed relative to untreated cells at 0 h, set to 100%. The dashed line indicates the 100% viability reference level (*n=3*). (**C**) Schematic representation of the recurrent ER stress preconditioning paradigm. Cells underwent five consecutive daily cycles of mild ER stress induced by 6-h exposure to low-dose Tm or Thp, each followed by a recovery period. On day 6, preconditioned cells were challenged with high-dose Tm or Thp for 8 or 16 h. Data in quantitative panels are presented as mean ± SD. Statistical analyses were performed using one-way ANOVA followed by Fisher’s least significant difference (LSD) post hoc test. Statistical significance (*, **, ***, ****) relative to the corresponding non-stressed control is indicated as *P* < 0.05, *P* < 0.01, *P* < 0.001, and *P* < 0.0001 respectively.

To further distinguish adaptive from overtly cytotoxic stress conditions, we assessed cell viability under both low- and high-dose treatment regimens (**Figure 1B**). Whereas high-dose Tm and Thp induced a pronounced decline in viability beginning approximately 6–8 h after treatment initiation, low-dose conditions maintained substantially higher viability throughout most of the observation period. These findings confirmed that the selected low-dose conditions induce ER stress while preserving cellular recovery capacity. Based on these observations and our previous characterization of stress recovery under low-dose of stressor [15], we established a recurrent mild ER stress protocol consisting of five consecutive cycles of 6-h low-dose Tm or Thp exposure followed by recovery periods prior to a high-dose challenge (**Figure 1C**). The protocol was designed to maximize the number of consecutive stress-recovery cycles while maintaining cell viability and avoiding excessive cell overgrowth and confluence during the experiment. An 18h recovery interval provided a practical balance between repeated stress exposures and sustained cell growth over the six-day protocol. This design allowed us to determine whether repeated mild ER stress modifies subsequent cellular responses to severe ER stress.

The recurrent preconditioning protocol resulted in reproducible attenuation of canonical UPR activation following high-dose challenge (**Figure 2A-B**). In non-preconditioned cells, severe ER stress induced robust expression of *BiP*, *XBP1s*, and *CHOP*. In contrast, preconditioned cells consistently displayed reduced induction of these markers, frequently approaching levels observed in non-stressed controls. Importantly, this adaptive response was observed following both Tm- and Thp-based preconditioning, indicating that the phenomenon is independent of the mechanism by which ER stress was initiated. The transcript-level responses were accompanied by corresponding changes at the protein level (**Figure 2C**). *XBP1s* accumulation was consistently reduced in preconditioned cells, whereas CHOP expression was diminished following Tm challenge. Although some quantitative differences were observed between individual stressors, the overall pattern remained consistent with attenuation of canonical UPR responsiveness following repeated mild ER stress exposure. Collectively, these findings establish a robust, stress-dependent and stressor-independent hormetic phenotype induced by recurrent mild ER stress. Because this adaptive state develops through repeated cycles of stress exposure and recovery, we next asked whether hormetic adaptation is associated with molecular programs emerging during stress resolution and recovery.

**Figure 2.**
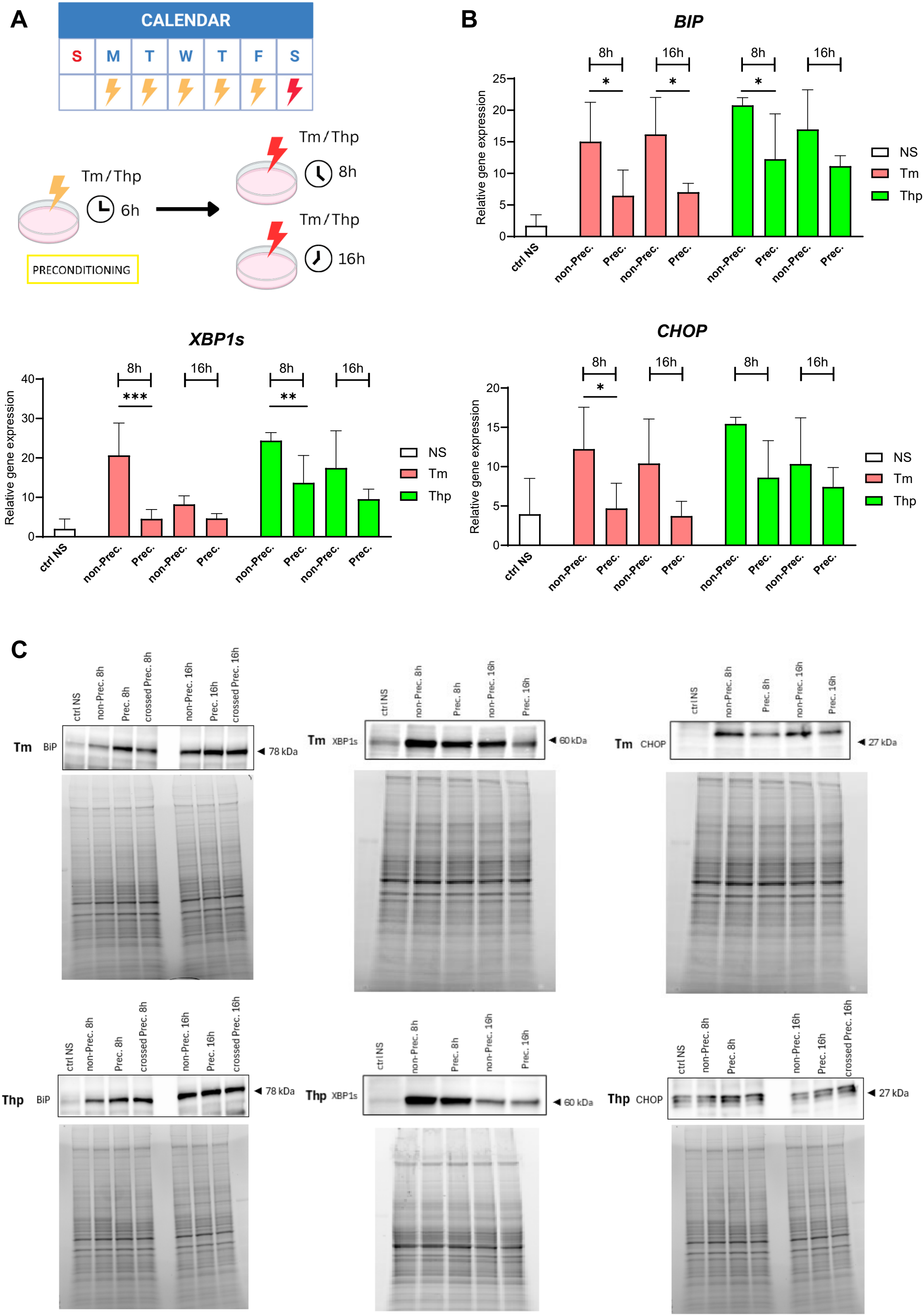
Repeated mild ER stress attenuates canonical UPR responses to subsequent severe ER stress. (**A**) Schematic representation of the recurrent ER stress preconditioning paradigm. HeLa cells underwent five consecutive daily cycles of mild ER stress induced by 6-h exposure to low-dose tunicamycin (Tm; 0.5 µg/mL) or thapsigargin (Thp; 2.5 nM), each followed by a recovery period. On day 6, non-preconditioned (non-Prec.) and preconditioned (Prec.) cells were challenged with high-dose Tm (2.5 µg/mL) or Thp (50 nM) for 8 or 16 h. (**B**) Relative mRNA expression of the canonical UPR markers *HSPA5* (*BiP*), *XBP1s*, and *DDIT3* (*CHOP*) in non-Prec. and Prec. cells following high-dose Tm or Thp challenge for 8 or 16 h. Expression levels were normalized to non-stressed (NS) controls. Data represent five independent biological experiments and are presented as mean ± SD (N=5). (**C**) Representative Western blots showing BiP, XBP1s, and CHOP protein levels in non-Prec. and Prec. cells following high-dose Tm or Thp challenge for 8 or 16 h. Corresponding stain-free total-protein images are shown below the immunoblots as loading controls. Statistical analyses were performed using one-way ANOVA followed by Fisher’s least significant difference (LSD) post hoc test. Statistical significance (*, **, ***, ****) for the indicated comparisons is shown as *P* < 0.05, *P* < 0.01, *P* < 0.001 and *P* < 0.0001 respectively.

### Recovery phases resolve canonical UPR signaling despite maintenance of the adaptive phenotype

Having established that repeated low-dose ER stress reduces subsequent activation of canonical UPR markers, thereby generating a reproducible hormetic phenotype (**Figure 2**), we next asked whether this adaptive state is maintained through persistent activation of canonical UPR pathways. To address this question, we monitored the expression of the principal outputs of the canonical UPR pathways, including *BiP, XBP1s*, and *CHOP*, throughout the preconditioning protocol and during subsequent recovery periods (**Figure 3A)**. To characterize stress signaling across repeated stress-recovery cycles, the high-dose challenge on day 6 was replaced with an additional low-dose treatment. Samples were collected immediately after each 6-h preconditioning exposure (Prec.) and following an 18-h recovery period (Rec.), enabling direct comparison of active stress responses and recovery states throughout the six-day protocol. As shown in **Figures 3B-D** and **Supplementary Figure 1**, repeated low-dose ER stress did not result in progressive accumulation of canonical UPR signaling. Instead, expression of canonical UPR markers remained transient and failed to accumulate progressively throughout the preconditioning protocol despite repeated daily ER stress exposure. This trend was particularly evident for *XBP1s* and, to a lesser extent, *CHOP*, whose expression generally declined during the course of the preconditioning protocol. Similar overall dynamics were observed for both Tm and Tg despite differences in activation kinetics. Importantly, recovery phases were generally associated with lower expression of canonical UPR markers than matched preconditioning samples. For nearly all analyzed time points, expression levels of *BiP, XBP1s*, and *CHOP* measured following recovery were lower than those observed immediately after stress exposure. By the final stages of the protocol, expression of these markers frequently approached levels observed in non-stressed controls, indicating substantial resolution of the canonical UPR between consecutive stress episodes rather than exhaustion of the UPR machinery.

**Figure 3.**
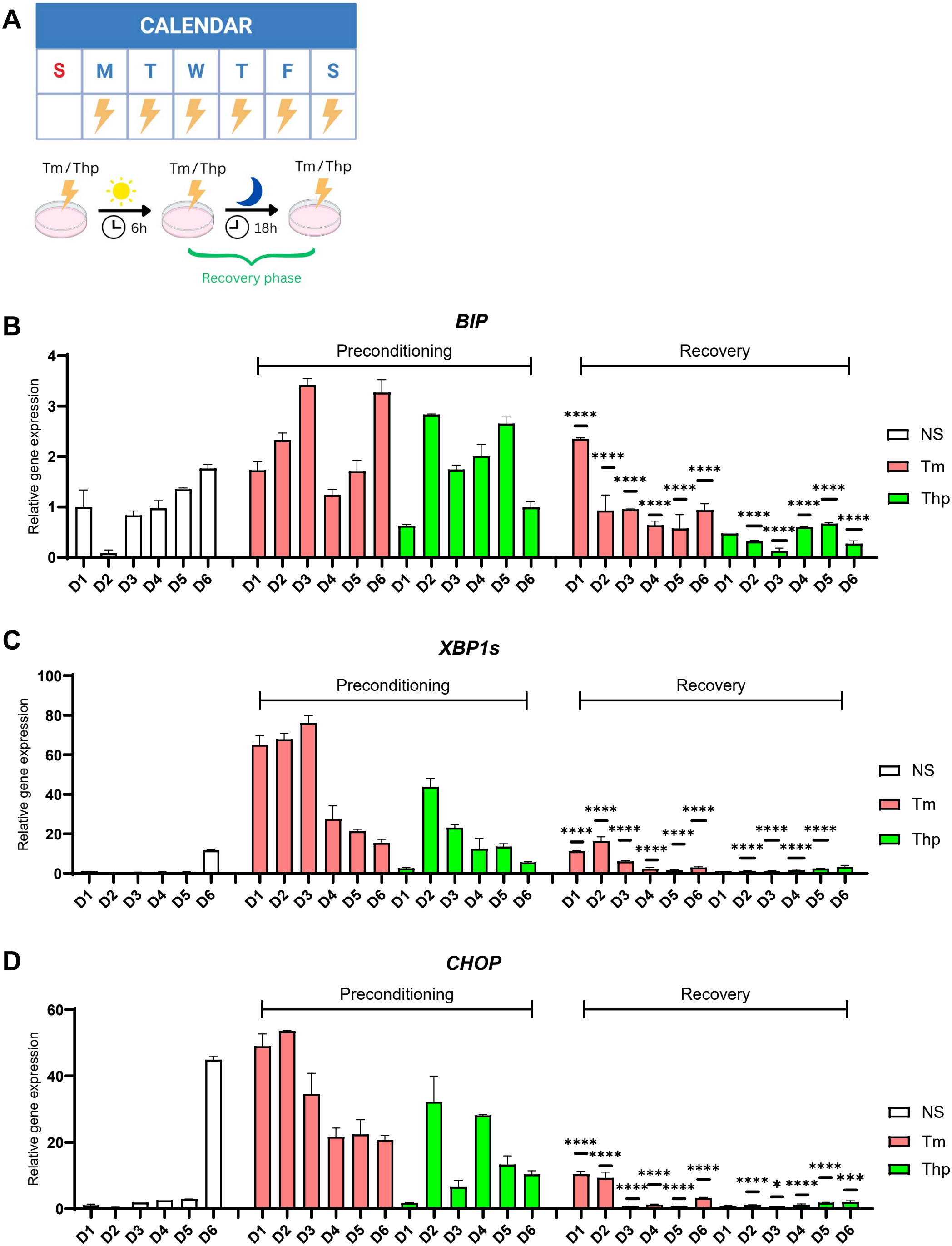
Canonical UPR signaling resolves during recovery between consecutive mild ER stress episodes. (**A**) Schematic representation of the recurrent mild ER stress-recovery protocol. HeLa cells underwent six consecutive daily exposures to low-dose tunicamycin (Tm; 0.5 µg/mL) or thapsigargin (Thp; 2.5 nM) for 6 h, each followed by an 18-h recovery period. Samples were collected immediately after each 6-h stress exposure (preconditioning, Prec.) and after the corresponding 18-h recovery period (REC.) on days 1–6 (D1–D6). (**B–D**) Relative mRNA expression of the canonical UPR markers *HSPA5* (*BiP*) (**B**), *XBP1s* (**C**), and *DDIT3* (*CHOP*) (**D**) during consecutive cycles of mild ER stress and recovery. Non-stressed (NS) cells were analyzed in parallel across the six-day protocol. Expression levels were normalized to the corresponding non-stressed control. Statistical comparisons were performed between matched Prec. and REC. samples for each day and separately for Tm- and Thp-treated cells. Data are presented as mean ± SD (n=2). Statistical analyses were performed using one-way ANOVA followed by Fisher’s least significant difference (LSD) post hoc test. Statistical significance (*, **, ***, ****) for the indicated Prec. versus REC. comparisons is shown as *P* < 0.05, *P* < 0.01, *P* < 0.001, and *P* < 0.0001 respectively.

These findings demonstrate that recurrent mild ER stress does not establish a hormetic phenotype through chronic activation or cumulative amplification of canonical UPR pathways. Instead, the expression of canonical stress-response markers is repeatedly resolved during recovery despite maintenance of the hormetic phenotype. Thus, the reduced responsiveness observed in preconditioned cells following severe ER stress challenge cannot be explained solely by sustained activation of classical UPR signaling. Collectively, these observations suggest that molecular mechanisms other than persistent activation of the canonical UPR contribute to adaptation induced by recurrent ER stress. We therefore sought to characterize the gene expression profiles associated with this adaptive phenotype using RNAseq.

### Recovery-associated transcriptomic remodeling defines a conserved adaptive signature

Having demonstrated that recurrent ER stress-induced hormesis is not maintained through persistent activation of the canonical UPR (**Figure 3**), we next sought to identify gene expression programs associated with the hormetic phenotype. To this end, we performed RNA sequencing using the ER stress hormesis model, including non-stressed controls, non-preconditioned cells challenged with high-dose Tm or Tg, and the corresponding preconditioned groups (**Figure 4A**). Because adaptation was observed following exposure to both stressors, subsequent analyses focused on identifying stressor-independent transcriptional responses associated with recurrent ER stress. To prioritize robust candidate genes, we first applied stringent filtering criteria requiring significant differential expression across all four challenge conditions (Tm 8h, Tm 16h, Thp 8h, and Thp 16h). This highly restrictive approach identified only five common transcripts. To avoid excluding potentially relevant adaptation-associated genes, filtering criteria were subsequently relaxed to retain transcripts displaying significant regulation in one stressor together with concordant directional changes in the second. This strategy identified 244 common candidates at 8 h and 218 candidates at 16 h (**Figure 4B**). Additional filtering based on sequencing depth and protein-coding annotation reduced the dataset to 92 candidate genes for subsequent analyses (**Figure 4C**). Unsupervised clustering of these 92 transcripts clearly separated preconditioned from non-preconditioned samples while preserving highly similar expression patterns between Tm- and Thp-treated groups (**Figure 4C**). Functional enrichment analysis organized the candidate genes into three major biological categories encompassing mitochondrial regulation and cell-fate-associated processes, RNA metabolism and proteostasis, and metabolism- and signaling-related pathways (**Figure 4D**). Collectively, these analyses indicated that adaptation to recurrent ER stress is associated with coordinated transcriptional changes involving multiple interconnected cellular processes rather than a single dominant pathway. To validate these observations experimentally, all 92 candidate genes were independently examined by qRT-PCR in two additional biological experiments. Representative examples from each category are shown in **Figure 4D**, whereas complete validation data are provided in the **Supplementary Figure 2**. Of the 92 candidates, 31 genes were reproducibly validated in independent biological experiments and displayed consistent expression patterns across both stressors and challenge conditions.

**Figure 4.**
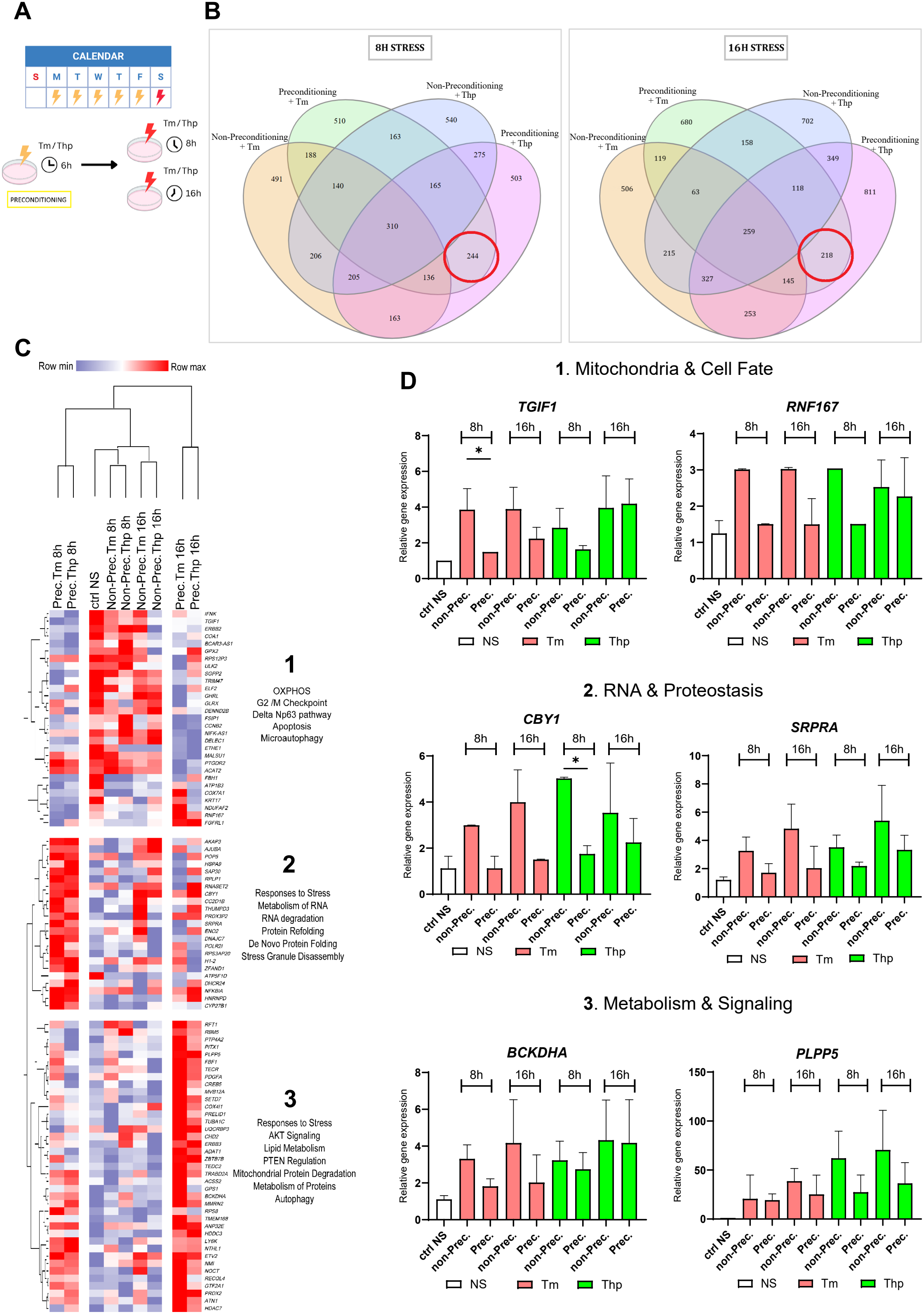
Integrated transcriptomic analysis identifies candidate genes associated with adaptation to recurrent ER stress. (**A**) Schematic representation of the recurrent ER stress preconditioning paradigm used for transcriptomic analysis. HeLa cells underwent five consecutive daily cycles of mild ER stress induced by 6-h exposure to low-dose tunicamycin (Tm; 0.5 µg/mL) or thapsigargin (Thp; 2.5 nM), each followed by a recovery period. On day 6, non-preconditioned (non-Prec.) and preconditioned (Prec.) cells were challenged with high-dose Tm (2.5 µg/mL) or Thp (50 nM) for 8 or 16 h. (**B**) Venn diagrams illustrating the transcript-selection strategy at 8 h (left) and 16 h (right) after high-dose ER stress challenge. Differentially expressed transcripts were initially compared across Tm- and Thp-based preconditioning conditions. To retain stressor-independent candidates while accounting for differences between the two ER stress paradigms, transcripts showing significant differential expression in one stressor together with a concordant direction of regulation in the second were selected. This analysis identified **244 common candidate transcripts at 8 h** and **218 at 16 h** (red circles), which were subjected to subsequent filtering. (**C**) Heatmap showing expression profiles of the **92 candidate genes** retained after additional filtering based on sequencing depth and protein-coding annotation. Expression profiles are shown for non-Prec. and Prec. cells challenged with high-dose Tm or Thp for 8 or 16 h. Hierarchical clustering was performed using Pearson correlation. Functional enrichment analysis organized the candidate genes into three major biological categories: Mitochondria & Cell Fate (1), RNA & Proteostasis (2), and Metabolism & Signaling (3). (**D**) Independent qRT-PCR validation of representative genes from the three functional categories identified in (**C**): *TGIF1* and *RNF167* (Mitochondria & Cell Fate), *CBY1* and *SRPRA* (RNA & Proteostasis), and *BCKDHA* and *PLPP5* (Metabolism & Signaling). Relative mRNA expression was determined in non-Prec. and Prec. cells following high-dose Tm or Thp challenge for 8 or 16 h. Expression levels are shown relative to non-stressed (NS) controls. Data are presented as mean ± SD from two independent biological experiments (N=2). Statistical analyses were performed using one-way ANOVA followed by Fisher’s least significant difference (LSD) post hoc test. Statistical significance (*, **, ***, ****) for the indicated comparisons between non-Prec. and Prec. cells is denoted as *P* < 0.05 respectively.

To determine whether these gene expression changes reflected a generalized adaptive state rather than residual stressor-specific effects, we next employed a cross-preconditioning approach. Cells preconditioned with low-dose Thp were challenged with high-dose Tm and vice versa (**Figure 5A)**. Consistent with the original model, cross-preconditioning attenuated induction of *BiP, XBP1s*, and *CHOP* (**Figure 5B**), demonstrating that the adaptive phenotype is largely independent of the specific stressor used during preconditioning. Comparable trends were observed at the protein level (**Supplementary Figure 3**). Analysis of the 31-gene subset under cross-preconditioning conditions likewise produced robust separation between preconditioned and non-preconditioned samples (**Figure 5C**). Functional enrichment analysis using WebGestalt (29) and Enrichr (30) identified genes enriched in pathways associated with mitochondrial regulation, oxidative phosphorylation, metabolic processes, and protein export (**Figure 5D**), further supporting the existence of a conserved adaptive transcriptional response. A second round of experimental validation identified a final set of 12 candidate genes characterized by reproducible and stressor-independent expression profiles across both conventional and cross-preconditioning paradigms (**Figure 5D** and and **Supplementary Figure 4**). Thus, successive rounds of RNAseq analysis, stressor-independence filtering, cross-preconditioning, and experimental validation reduced a large and heterogeneous dataset to a focused set of robust adaptation-associated candidate genes. Integration of these findings with the recovery analyses presented above indicates that recurrent ER stress is associated with a conserved, stress dependent but stressor-independent gene expression signature (the recovery associated genes) that remains detectable despite attenuation of the canonical UPR. These findings identify profound remodeling of the gene expression landscape as a defining feature of ER stress hormesis and provide a framework for subsequent mechanistic analyses.

**Figure 5.**
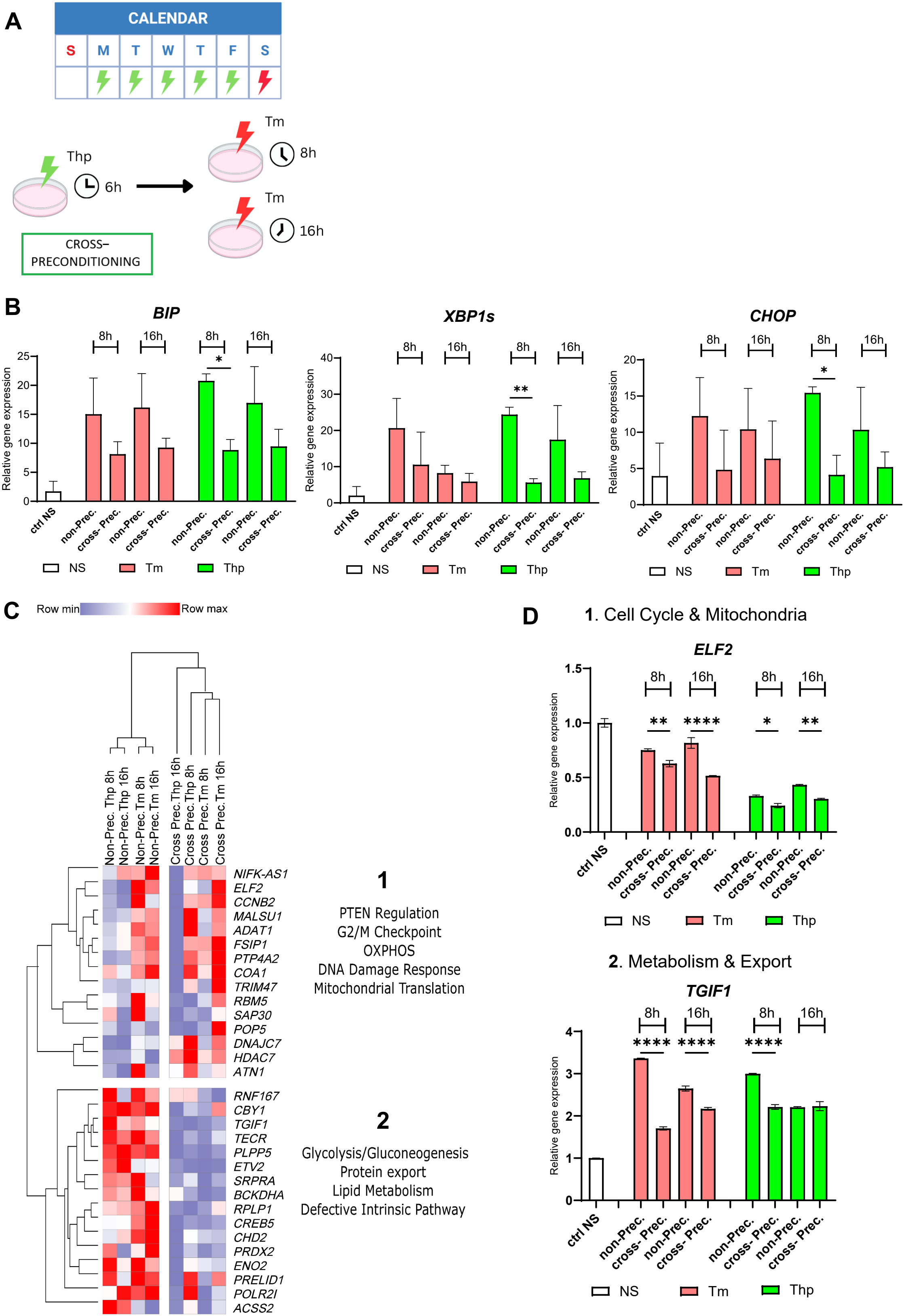
Cross-preconditioning identifies stressor-independent transcriptional responses associated with ER stress adaptation. **(A)** Schematic representation of the cross-preconditioning paradigm. HeLa cells were preconditioned by five consecutive daily 6-h exposures to low-dose tunicamycin (Tm) or thapsigargin (Thp), separated by recovery periods, and subsequently challenged on day 6 with a high dose of the alternative ER stressor for 8 or 16 h. Thus, Tm-preconditioned cells were challenged with Thp, whereas Thp-preconditioned cells were challenged with Tm. (**B**) Relative mRNA expression of the canonical UPR markers *HSPA5 (BiP), XBP1s*, and *DDIT3 (CHOP)* in non-preconditioned (non-Prec.) and cross-preconditioned (cross-Prec.) cells following high-dose Tm or Thp challenge for 8 or 16 h. Expression levels are shown relative to non-stressed (NS) controls. (**C**) Heatmap showing expression profiles of the 31-gene candidate subset in non-preconditioned and cross-preconditioned cells following Tm or Thp challenge for 8 or 16 h. Hierarchical clustering was performed using Pearson correlation and identified two major gene clusters. Functional annotations shown adjacent to the clusters summarize the principal biological processes identified by enrichment analysis. The **31-gene subset** corresponds to the independently validated candidates subsequently examined under cross-preconditioning conditions. (**D**) Representative qRT-PCR validation of genes from the two major functional groups identified in (**C**): *ELF2*, representing the Cell Cycle & Mitochondria cluster, and *TGIF1*, representing the Metabolism & Export cluster. Relative gene expression was assessed in non-preconditioned and cross-preconditioned cells following high-dose Tm or Thp challenge for 8 or 16 h. All experiments were performed in HeLa cells. Results are expressed relative to non-stressed (NS) controls (n=2). Error bars indicate SD. Statistical analyses were performed using one-way ANOVA followed by Fisher’s least significant difference (LSD) post hoc test. Statistical significance (*, **, ***, ****) is indicated as *P* < 0.05, *P* < 0.01, *P* < 0.001, and *P* < 0.0001 respectively.

### Silencing of selected adaptation-associated genes alters canonical UPR responses during ER stress

Having identified a conserved adaptation-associated transcriptional signature associated with recurrent ER stress (**Figures 4–5**), we next examined whether expression of the candidate genes was related to canonical UPR signaling pathways. To this end, cells were treated with established pharmacological inhibitors targeting the IRE1α, PERK, and ATF6 branches in combination with Tm or Thp treatment (**Figure 6A**). Analysis of the twelve validated candidate genes revealed a measurable relationship with canonical UPR signaling for six transcripts (**Figure 6B**). Expression of *ETV2*, *PLPP5*, and *SRPRA* was preferentially associated with IRE1α activity, whereas *BCKDHA*, *SAP30*, and *TGIF1* expression was preferentially affected by ISRIB, consistent with involvement of PERK–eIF2α/ISR signaling. In contrast, no clear association with ATF6 signaling was identified for any of the analyzed genes. Because the remaining candidates could not be confidently assigned to a single UPR branch, subsequent analyses focused on these six UPR-associated genes (**Supplementary Figure 5**). To determine whether these candidates influence canonical UPR responses, we next performed knockdown experiments and monitored expression of *BiP*, *XBP1s*, and *CHOP* under basal conditions and during ER stress (**Figure 7A–C** and **Supplementary Figure 6A**). Under non-stressed conditions, gene silencing produced only modest effects on canonical UPR markers. In contrast, under ER stress conditions, depletion of the analyzed genes frequently resulted in increased expression of *BiP*, *XBP1s*, and *CHOP*, indicating that these candidates influence the magnitude of canonical UPR responses under stress conditions. Similar expression patterns were observed in additional cell lines, including MDA-MB-231 and hTERT-HPNE cells (**Supplementary Figure 6B-C**).

**Figure 6.**
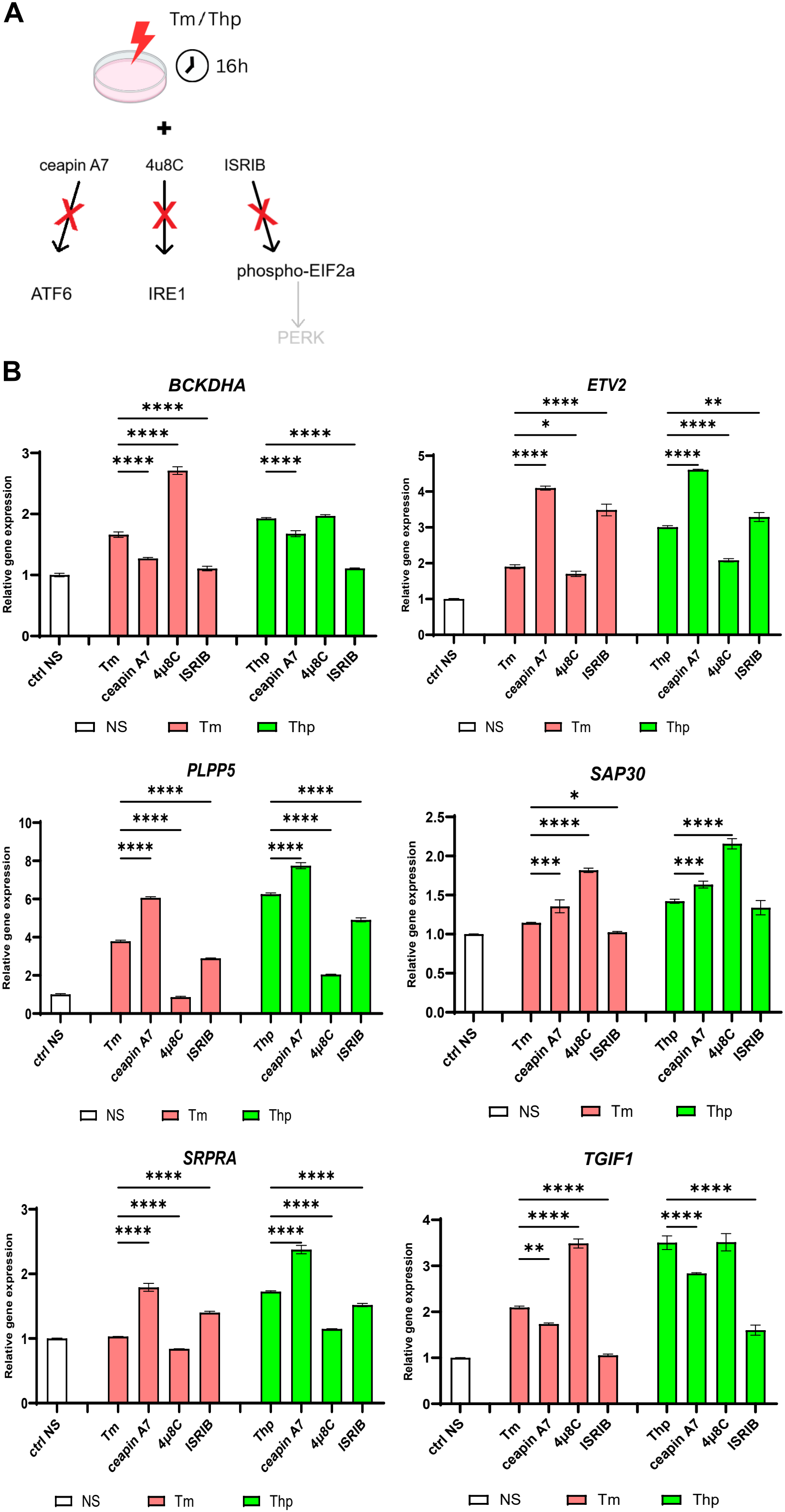
**Adaptation-associated candidate genes display differential sensitivity to modulation of canonical UPR and eIF2**α**–ISR signaling. (A)** Experimental design for pharmacological modulation of UPR and integrated stress response (ISR) signaling. HeLa cells were exposed to high-dose tunicamycin (Tm; 2.5 µg/mL) or thapsigargin (Thp; 50 nM) for 16 h in the presence of Ceapin-A7, 4µ8C, or ISRIB, targeting ATF6 signaling, IRE1α activity, or the eIF2α–eIF2B arm of the ISR, respectively. ISRIB antagonizes the effects of phosphorylated eIF2α through modulation of eIF2B activity. (**B**) Relative mRNA expression of six adaptation-associated candidate genes displaying differential sensitivity to pathway modulation. *ETV2, PLPP5*, and *SRPRA* showed preferential responses to IRE1α inhibition, whereas *BCKDHA, SAP30*, and *TGIF1* were preferentially affected by ISRIB, consistent with an association with eIF2α–ISR signaling. No clear association with ATF6 modulation was identified among the analyzed candidates. Expression levels are shown relative to non-stressed (NS) controls. Data are presented as mean ± SD (N=2). Statistical analyses were performed using one-way ANOVA followed by Fisher’s least significant difference (LSD) post hoc test. Statistical significance (*, **, ***, ****) for the indicated comparisons is denoted as *P* < 0.05, *P* < 0.01, *P* < 0.001, and *P* < 0.0001 respectively.

**Figure 7.**
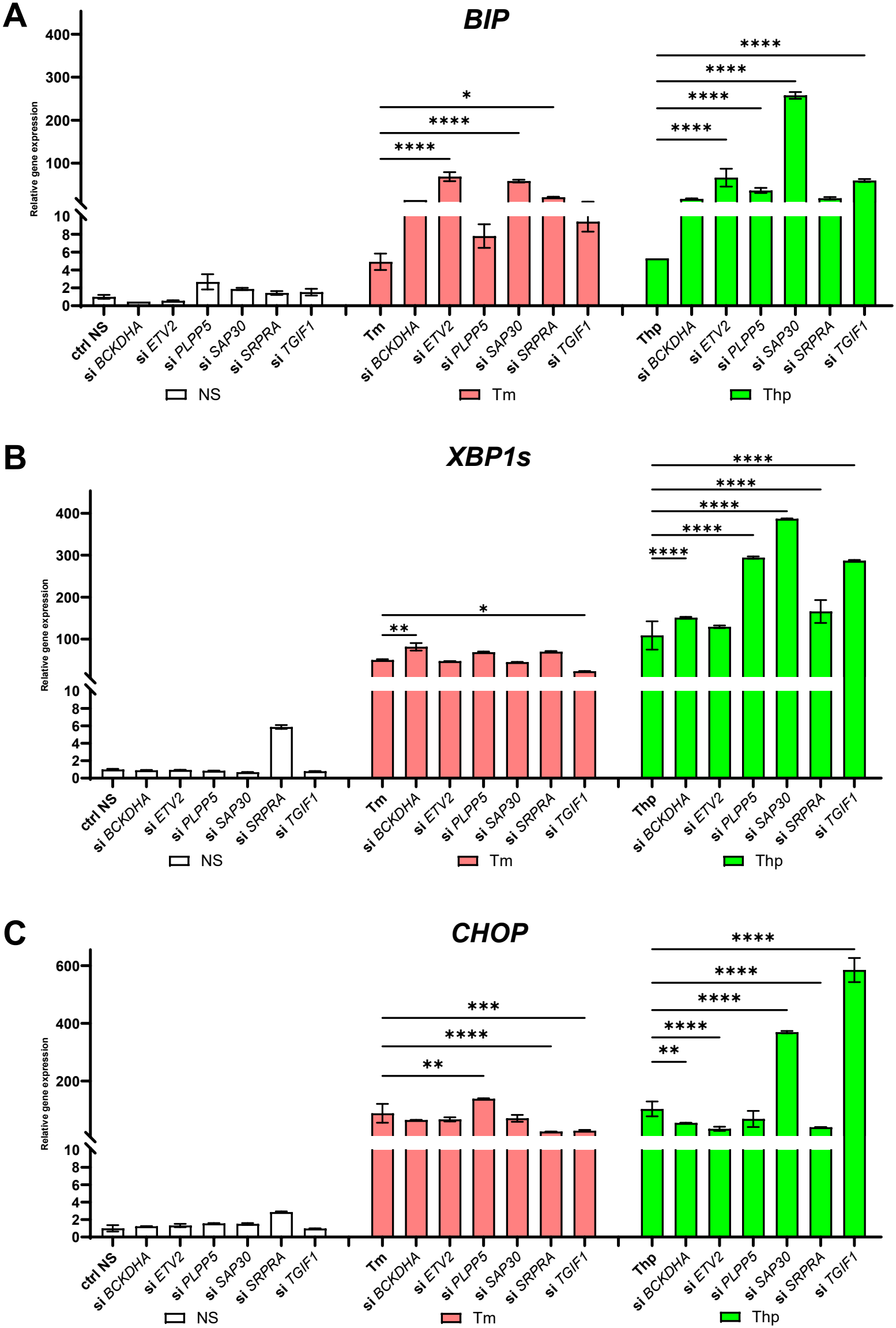
Silencing of adaptation-associated candidate genes alters canonical UPR responses during ER stress. (**A-C**) Relative mRNA expression of *HSPA5* (*BiP*) (**A**), *XBP1s* (**B**), and *DDIT3* (*CHOP*) (**C**) following siRNA-mediated knockdown of the indicated adaptation-associated candidate genes in HeLa cells under non-stressed (NS) conditions or after 16 h exposure to high-dose tunicamycin (Tm; 2.5 µg/mL) or thapsigargin (Thp; 50 nM). Expression levels are shown relative to the corresponding NS control. Data are presented as mean ± SD (N=2). Statistical analyses were performed using one-way ANOVA followed by Fisher’s least significant difference (LSD) post hoc test. Statistical significance (*, **, ***, ****) is indicated as *P* < 0.05, *P* < 0.01, *P* < 0.001, and *P* < 0.0001 respectively.

Because adaptation develops through repeated cycles of stress exposure and recovery, we next examined whether expression of these genes was preferentially associated with active ER stress, recovery, or both. Using the recovery-based version of the preconditioning model (**Figure 8A**), we monitored candidate-gene expression throughout the six-day protocol. Among the analyzed transcripts, *BCKDHA*, *SAP30*, and *SRPRA* displayed the most distinctive recovery-associated expression dynamics (**Figure 8B** and **Supplementary Figure 7**). Whereas their expression remained relatively stable during active low-dose ER stress, all three genes displayed increasing expression during successive recovery phases, although the kinetics differed between individual transcripts. In multiple instances, expression levels exceeded those observed in both non-stressed and actively stressed cells. Importantly, these patterns were observed following both Tm- and Thp-based adaptation protocols (**Supplementary Figure 7**).

**Figure 8.**
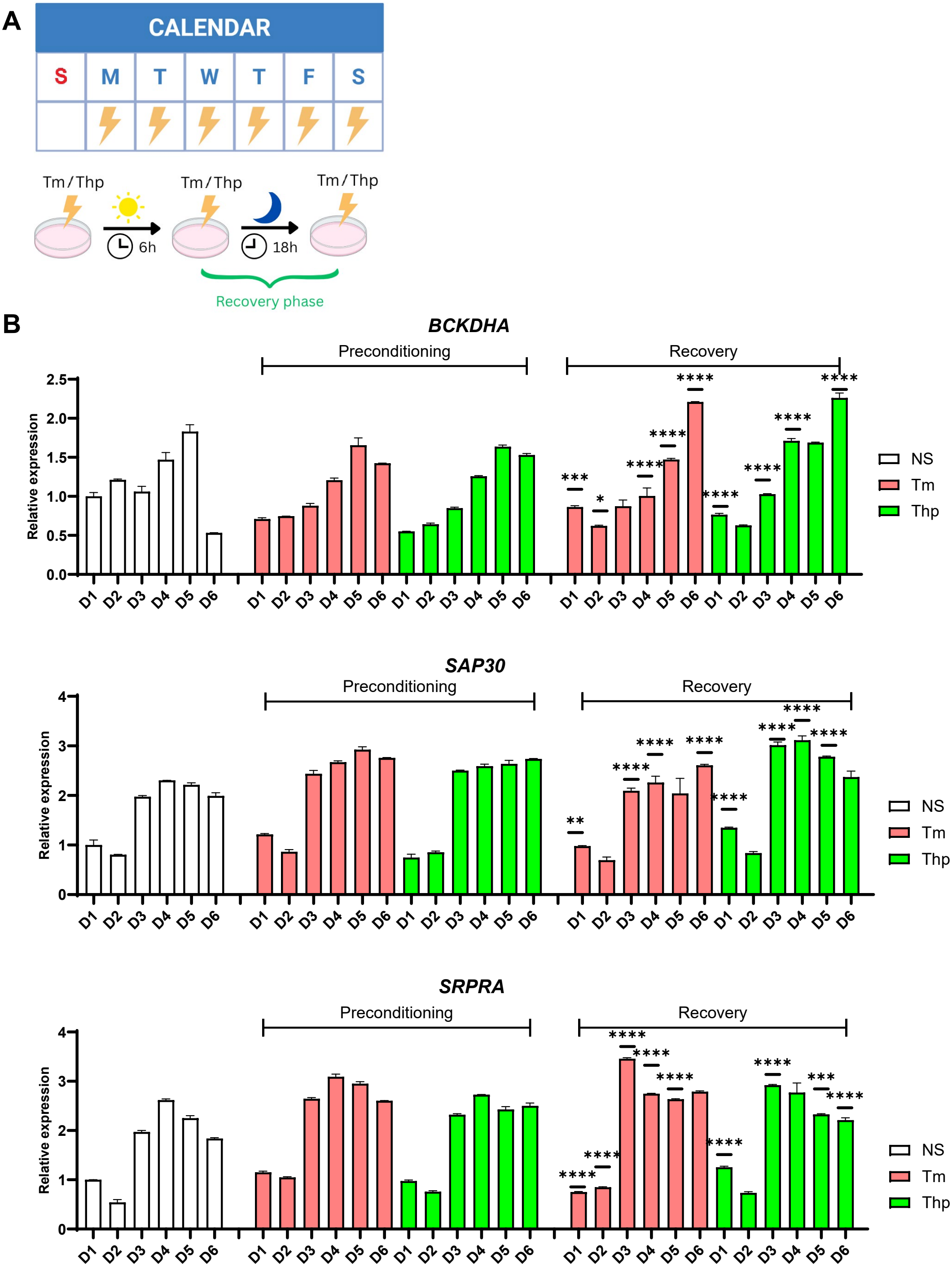
Selected adaptation-associated genes accumulate during recovery from recurrent mild ER stress. (**A**) Schematic representation of the recurrent mild ER stress-recovery protocol. HeLa cells underwent six consecutive daily exposures to low-dose tunicamycin (Tm; 0.5 µg/mL) or thapsigargin (Thp; 2.5 nM) for 6 h, each followed by an 18-h recovery period. Samples were collected immediately after each stress exposure (Prec.) and after the corresponding recovery period (REC.) on days 1–6 (D1–D6). (**B**) Relative mRNA expression of the adaptation-associated candidate genes *BCKDHA, SAP30*, and *SRPRA* in non-stressed (NS), Prec., and REC. cells throughout consecutive mild ER stress-recovery cycles. Expression levels are shown relative to NS controls. Data are presented as mean ± SD (n=3). Statistical analyses were performed using one-way ANOVA followed by Fisher’s least significant difference (LSD) post hoc test. Statistical significance (*, **, ***, ****) for the indicated comparisons is denoted as *P* < 0.05, *P* < 0.01, *P* < 0.001, and *P* < 0.0001 respectively.

Taken together, these findings indicate that a subset of adaptation-associated genes is linked to canonical UPR signaling while simultaneously exhibiting distinct expression dynamics during recovery from ER stress. In particular, *BCKDHA*, *SAP30*, and *SRPRA* emerge as prominent recovery-associated candidates whose expression accumulates despite attenuation of canonical UPR responses. These observations indicate that recovery phases are accompanied by molecular changes not captured by classical UPR markers and identify candidate genes for subsequent functional characterization

### Functional characterization of the recovery-associated candidate BCKDH eIF2α signaling and cellular metabolism

Among the recovery-associated candidate genes identified above, *BCKDHA* emerged as one of the most consistently accumulated transcripts during recovery. In addition to displaying progressive accumulation during recovery phases, *BCKDHA* was reproducibly identified across independent transcriptomic analyses and exhibited preferential dependence on PERK signaling. We therefore selected *BCKDHA* for further functional characterization (**Figure 9A-F**). The protein encoded by *BCKDHA* constitutes the catalytic E1α subunit of the mitochondrial branched-chain α-ketoacid dehydrogenase (BCKDH) complex (31, 32). Because the enzymatic activity of the complex is regulated not only by expression of *BCKDHA* but also by phosphorylation-dependent control mediated by the mitochondrial phosphatase PPM1K (33), we analyzed both direct *BCKDHA* silencing and functional inhibition of the pathway through *PPM1K* knockdown. This strategy allowed us to distinguish effects associated with reduced *BCKDHA* expression from those resulting from impaired BCKDH activity.

**Figure 9.**
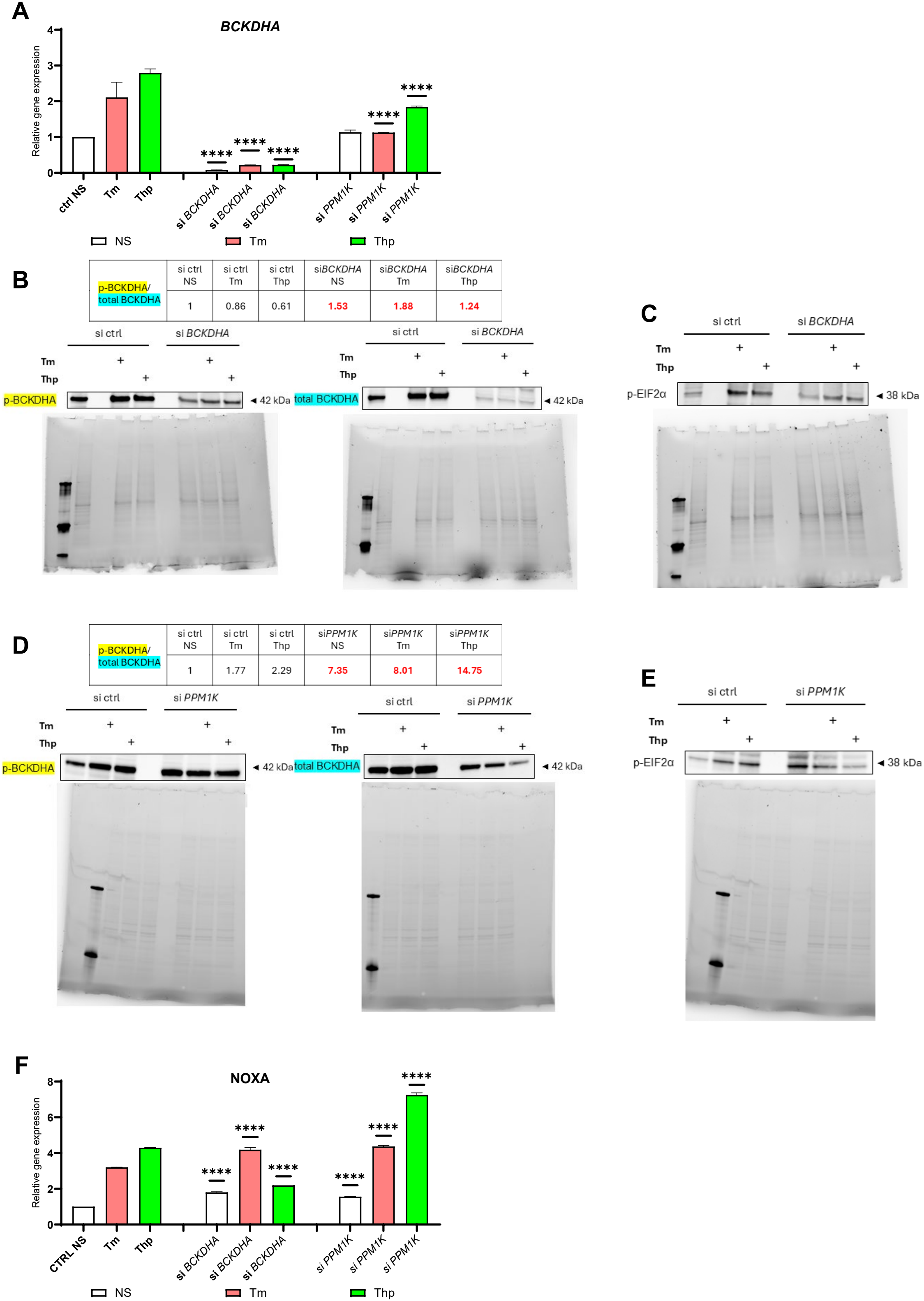
**Perturbation of the PPM1K–BCKDH pathway alters BCKDHA phosphorylation and eIF2**α**-associated stress signaling.** (**A**) Relative *BCKDHA* mRNA expression in HeLa cells following siRNA-mediated knockdown of *BCKDHA* or *PPM1K* under non-stressed (NS) conditions or after 16 h exposure to high-dose tunicamycin (Tm; 2.5 µg/mL) or thapsigargin (Thp; 50 nM) (n=3). (**B, D**) Representative Western blots showing phosphorylated BCKDHA (p-BCKDHA) and total BCKDHA following *BCKDHA* (**B**) or *PPM1K* (**D**) knockdown under NS, Tm, or Thp conditions. Stain-free total-protein images are shown as loading controls. Values above the blots indicate the calculated p-BCKDHA/total BCKDHA ratio. (**C**, **E**) Representative Western blots showing phosphorylated eIF2α (p-eIF2α) following *BCKDHA* (**C**) or *PPM1K* (**E**) knockdown under the corresponding NS, Tm, and Thp conditions. Stain-free total-protein images are shown as loading controls (N=2). (**F**) Relative *PMAIP1 (NOXA)* mRNA expression following *BCKDHA* or *PPM1K* knockdown under NS conditions or after 16 h exposure to high-dose Tm or Thp (n=3). Gene-expression data are shown relative to the corresponding non-stressed control. Data are presented as mean ± SD. Statistical analyses were performed using one-way ANOVA followed by Fisher’s least significant difference (LSD) post hoc test. Statistical significance (*, **, ***, ****) for the indicated comparisons is denoted as *P* < 0.05, *P* < 0.01, *P* < 0.001, and *P* < 0.0001 respectively.

As expected, *BCKDHA* silencing resulted in a marked reduction of *BCKDHA* transcript abundance, whereas *PPM1K* knockdown had only limited effects on *BCKDHA* expression itself (**Figure 9A**). Analysis of total and phosphorylated BCKDHA protein further demonstrated distinct consequences of the two perturbations. Whereas *BCKDHA* knockdown reduced both total and phosphorylated protein abundance, *PPM1K* depletion increased accumulation of phosphorylated BCKDHA without substantially affecting total protein levels, resulting in an elevated phospho-BCKDHA/total BCKDHA ratio consistent with reduced BCKDH activity (**Figure 9B-C**). We next examined whether perturbation of the PPM1K-BCKDH axis influenced canonical ER stress signaling. Neither *BCKDHA* nor *PPM1K* silencing produced major changes in expression of classical UPR markers (**Supplementary Figure 8**). However, both perturbations affected phosphorylation of eIF2α on Ser51, with the strongest effects observed following *PPM1K* depletion (**Figure 9D-E**). Consistent with these findings, *PPM1K* knockdown also altered expression of the ATF4-responsive gene *NOXA*, consistent with a functional association between BCKDH activity and signaling pathways downstream of eIF2α phosphorylation (**Figure 9F**).

Because RNAseq analyses implicated metabolic remodeling as a prominent feature of adaptation to recurrent ER stress, we next investigated the metabolic consequences of perturbing the PPM1K-BCKDH axis. Bioenergetic profiling revealed that *PPM1K* silencing induced a reproducible shift in cellular energy metabolism characterized by increased relative reliance on glycolytic ATP production and altered oxygen-consumption profiles under both basal and ER stress conditions (**Figure 10A-B**). In contrast, direct *BCKDHA* silencing produced considerably weaker bioenergetic effects, consistent with its limited impact on overall BCKDH activity (**Supplementary Figure 9**). Importantly, the magnitude of metabolic alterations induced by *PPM1K* depletion exceeded the relatively modest changes in *BCKDHA* expression observed during hormetic adaptation. Thus, these perturbation experiments should be interpreted as functional interrogation of the pathway rather than direct recapitulation of physiological changes occurring during recurrent ER stress. Nevertheless, the convergence of recovery-associated *BCKDHA* expression, PERK dependence, eIF2α signaling, and metabolic phenotypes identifies the PPM1K-BCKDH axis as a candidate component of the broader metabolic remodeling associated with adaptation to recurrent ER stress. Taken together, perturbation of the PPM1K-BCKDH pathway altered both eIF2α-associated signaling and cellular bioenergetic profiles. While the physiological contribution of recovery-associated BCKDHA accumulation to acquisition of the adaptive phenotype remains to be established, these findings identify BCKDHA as a biologically relevant recovery-associated candidate and link BCKDH pathway activity to stress-responsive signaling and cellular metabolism.

**Figure 10.**
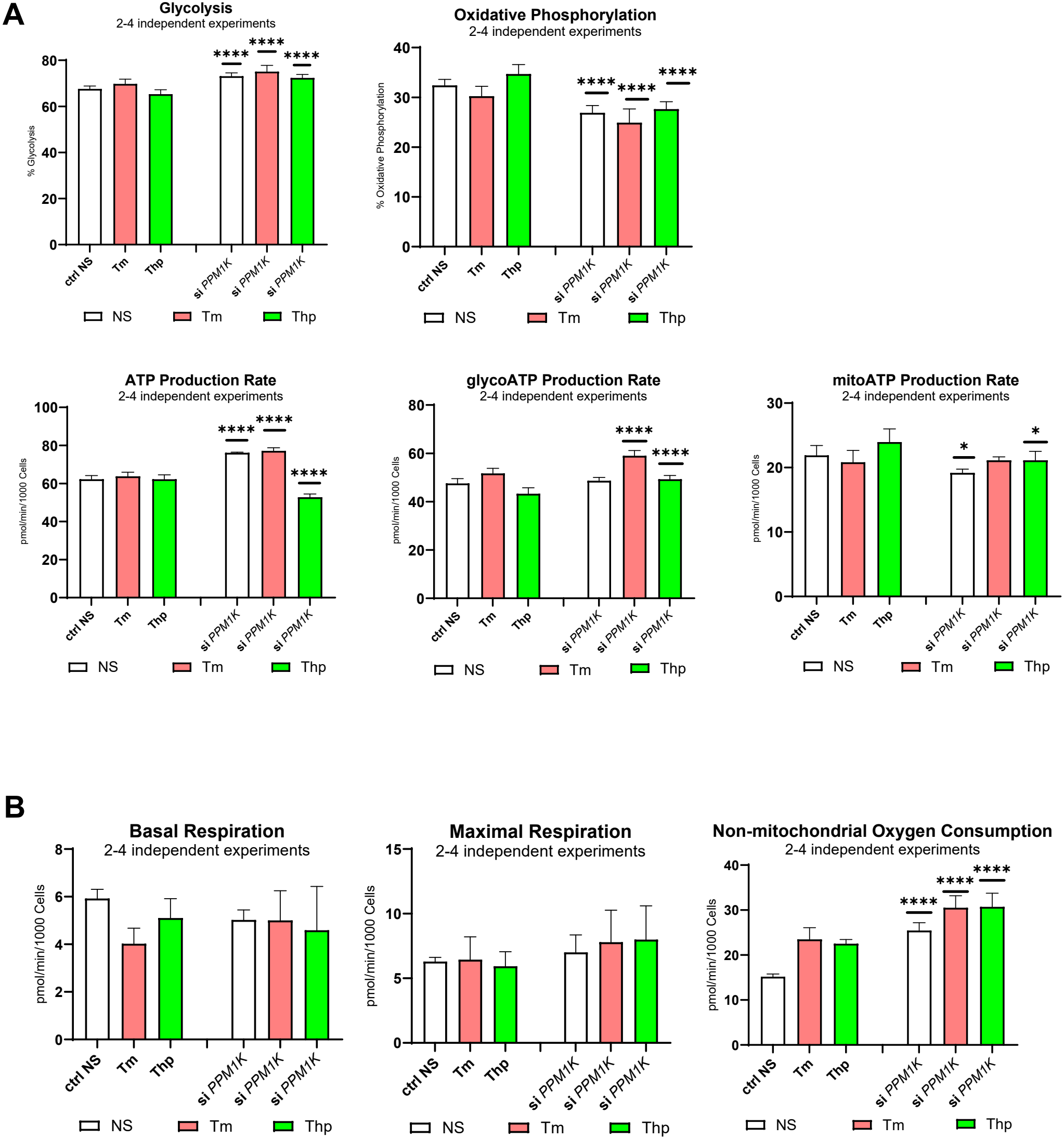
PPM1K depletion alters cellular bioenergetic profiles during ER stress. **(A)** Cellular ATP production following siRNA-mediated *PPM1K* knockdown under non-stressed (NS) conditions or after 16 h exposure to high-dose tunicamycin (Tm; 2.5 µg/mL) or thapsigargin (Thp; 50 nM). Seahorse ATP Rate Assay analysis shows the relative contributions of glycolysis and oxidative phosphorylation to ATP production, total ATP production rate, and glycolytic (glycoATP) and mitochondrial (mitoATP) ATP production rates. (**B**) Mito Stress Test analysis showing basal respiration, maximal respiration, and non-mitochondrial oxygen consumption following *PPM1K* knockdown under the corresponding NS, Tm, and Thp conditions. Measurements were performed using the Seahorse XF Live-Cell Analysis System and normalized to cell number determined using the Cytation 5 Cell Imaging Multimode Reader. Data are presented as mean ± SD (N=2). Statistical analyses were performed using two-way ANOVA followed by Fisher’s least significant difference (LSD) post hoc test. Statistical significance (*, **, ***, ****) for the indicated comparisons is denoted as *P* < 0.05, *P* < 0.01, *P* < 0.001, and *P* < 0.0001, respectively.

## DISCUSSION

The unfolded protein response (UPR) is generally viewed as a signaling network that determines cellular fate through the balance between adaptive and pro-apoptotic outputs (1, 7, 34). Most studies have focused on events occurring during acute ER stress, where activation of the IRE1α, PERK, and ATF6 branches collectively influences whether cells restore proteostasis or undergo cell death (8). In contrast, considerably less attention has been devoted to understanding how cells respond to recurrent episodes of mild ER stress, despite the likelihood that such conditions more closely reflect physiological exposures encountered *in vivo* (9, 10, 35). In the present study, we established a model of recurrent mild ER stress and demonstrate that repeated low-intensity insults progressively alter subsequent responses to severe ER stress. Our findings indicate that acquisition of stress tolerance is accompanied by extensive transcriptional remodeling that develops despite repeated resolution of canonical UPR signaling.

These observations are consistent with the concept of ER stress hormesis, whereby transient activation of stress-response pathways enhances resistance to subsequent challenges (10). Hormetic responses have been reported in multiple experimental systems and have been associated with protection against proteotoxic stress, aging-related dysfunction, and cellular injury (10, 36–38). More recently, Pham et al. demonstrated that prolonged ER stress can also induce adaptive cellular states associated with extensive transcriptional and metabolic remodeling (39). However, whereas that study investigated adaptation to continuous chronic ER stress, our work addresses a distinct biological question by examining adaptation emerging from repeated cycles of mild ER stress and recovery. The molecular basis underlying these adaptive responses remains incompletely understood. By combining repeated low-dose exposure with stressor-independent validation using both tunicamycin and thapsigargin, our study extends previous observations and identifies a conserved adaptive program associated with recurrent ER stress.

The principal finding of this study is that recurrent ER stress adaptation is accompanied by recovery-associated gene-expression remodeling despite repeated attenuation of canonical UPR signaling. Consistent with this interpretation, adaptation-associated transcripts displayed expression dynamics fundamentally distinct from those of canonical UPR markers, accumulating during recovery rather than during active stress exposure. Rather than representing a passive return toward basal stress signaling, recovery is associated with distinct transcriptional changes that persist after stress resolution and may contribute to progressive remodeling of future cellular stress response Expression of *BiP, XBP1s*, and *CHOP* repeatedly returned toward basal levels during recovery despite maintenance of the hormetic phenotype. If chronic activation of canonical stress signaling were sufficient to support adaptation, sustained elevation of these markers would be expected throughout the preconditioning protocol. Instead, adaptive responses persisted despite repeated resolution of canonical UPR activity. These observations suggest that recurrent ER stress engages molecular mechanisms extending beyond prolonged activation of classical stress-response pathways.

An important limitation of the present study is that recovery-associated dynamics were analyzed within the interval separating consecutive stress exposures and therefore do not address the long-term persistence of the adaptive state beyond the experimental protocol. While our data demonstrate that canonical UPR signaling repeatedly attenuates during recovery and that adaptive transcriptional signatures remain detectable throughout recurrent stress–recovery cycles, it remains unknown how long these molecular changes persist after termination of the preconditioning regimen. Future studies will be required to determine whether recovery-associated transcriptional remodeling represents a transient adaptive state or a longer-lasting cellular memory of previous stress exposure.

To identify molecular programs associated with the adaptive phenotype that persists despite attenuation of canonical UPR signaling, we performed transcriptomic analyses of recurrent ER stress adaptation. Transcriptomic analyses support this interpretation. We identified a stressor-independent adaptation-associated transcriptional signature associated with recurrent ER stress that remained detectable despite attenuation of canonical UPR responses. The dominant biological themes emerging from these analyses involved mitochondrial regulation, metabolic remodeling, proteostasis, and RNA metabolism rather than canonical UPR signaling itself. Thus, adaptation to recurrent ER stress appears to involve broad reorganization of cellular functions rather than selective amplification of individual UPR branches. The observation that highly similar transcriptional signatures were identified following both conventional and cross-preconditioning paradigms further supports the existence of a generalized adaptive state that is largely independent of the initiating ER stressor.

A particularly interesting observation was the identification of genes whose expression progressively accumulated during recovery phases. Among these, *BCKDHA*, *SAP30*, and *SRPRA* displayed especially pronounced recovery-associated expression profiles. In contrast to canonical UPR markers, which repeatedly returned toward baseline following stress withdrawal, expression of these genes increased progressively throughout the preconditioning protocol. This distinction suggests that recovery phases are characterized by transcriptional activities that are not simply extensions of the acute ER stress response (5, 14). Although the functional significance of these recovery-associated expression patterns remains to be fully established, their reproducibility across stressors and experimental paradigms identifies them as prominent components of the adaptive transcriptional signature. Silencing experiments further demonstrated that selected adaptation-associated candidates can influence the magnitude of canonical UPR responses during acute ER stress. However, these experiments do not establish that the analyzed genes are required for acquisition or maintenance of the hormetic phenotype. Rather, they identify recovery-associated transcripts as biologically relevant components of the adaptive transcriptional signature whose mechanistic contribution to ER stress adaptation remains to be determined.

Among the recovery-associated candidates, *BCKDHA* emerged as one of the most consistently prioritized genes. In addition to progressive accumulation during recovery, *BCKDHA* displayed preferential dependence on PERK signaling and was retained throughout successive stages of transcriptomic filtering and experimental validation. These characteristics identified the PPM1K-BCKDH pathway as an attractive candidate for further functional investigation. Functional analyses demonstrated that perturbation of this pathway altered eIF2α-associated signaling and modified cellular bioenergetic profiles, particularly following inhibition of BCKDH activity through PPM1K depletion. Notably, PPM1K depletion also increased non-mitochondrial oxygen consumption, suggesting that perturbation of the BCKDH pathway may influence oxygen-utilizing processes beyond mitochondrial respiration. However, the identity of these processes and their potential contribution to cellular redox homeostasis remain to be established. Together with the transcriptomic data, these findings support the possibility that branched-chain amino acid metabolism contributes to broader metabolic remodeling associated with recurrent ER stress (40, 41).

At the same time, the magnitude of signaling and metabolic alterations induced by experimental perturbation of the PPM1K-BCKDH pathway substantially exceeded the relatively modest changes in BCKDHA expression observed during hormetic adaptation. Consequently, these experiments should be interpreted primarily as functional interrogation of the pathway rather than direct recapitulation of physiological adaptation. Although BCKDHA emerged as a robust recovery-associated candidate, the present study does not establish that physiological accumulation of BCKDHA is required for acquisition of the hormetic phenotype. Rather, our findings identify the PPM1K-BCKDH axis as a pathway whose activity influences cellular metabolism and stress-associated signaling, and whose components are consistently associated with recovery-related transcriptional remodeling.

Several limitations should be considered when interpreting the present findings. Recovery-associated dynamics were examined only within the intervals separating recurrent stress episodes and therefore do not establish the long-term persistence of adaptation after completion of the preconditioning protocol. In addition, transcript abundance measurements cannot distinguish between altered transcription and post-transcriptional mechanisms such as changes in RNA stability or turnover. Finally, although perturbation of the PPM1K–BCKDH pathway altered stress-associated signaling and cellular bioenergetics, these experiments do not establish that physiological BCKDHA accumulation is required for acquisition or maintenance of the hormetic phenotype.

Taken together, our findings support a model in which repeated cycles of mild ER stress and recovery progressively reshape cellular responses through extensive gene-expression remodeling. Rather than being maintained through persistent activation of canonical UPR signaling, the adaptive state emerges despite repeated resolution of canonical UPR outputs. Within this framework, recovery represents an active regulatory phase associated with coordinated transcriptional and metabolic reprogramming. The identification of shared recovery-associated transcriptional signatures, together with evidence linking adaptation to metabolic remodeling, suggests that recurrent ER stress promotes the establishment of alternative adaptive programs that operate beyond the period of active UPR signaling. Repeated attenuation of canonical UPR outputs during successive stress–recovery cycles may further indicate a progressive shift away from immediate stress signaling, potentially resembling a form of functional exhaustion or reduced reliance on canonical UPR pathways. More broadly, these findings identify recovery-associated remodeling as a previously underappreciated component of ER stress hormesis (10) and provide a framework for understanding how recurrent proteostatic challenges shape future cellular stress responses. Together, these observations raise the possibility that repeated cycles of stress and recovery progressively shift cellular adaptation from transient UPR signaling toward more persistent recovery-associated gene-expression programs linked to proteostasis, metabolism, and RNA homeostasis.

## Supporting information

Supplementary Figures, Data sets, Tables and Materials

## Supplementary materials list

**Supplementary Data Set 1.** Integrated transcriptomic analysis identifies a stressor-independent transcriptional signature associated with recurrent ER stress adaptation. **A.** Schematic representation of the stepwise candidate-selection strategy. Differentially expressed genes were progressively filtered according to fold-change criteria, concordant regulation between tunicamycin (Tm)- and thapsigargin (Thp)-based paradigms, removal of non-protein-coding transcripts, expression across the experimental time course, sequencing depth, and consistency of expression trends, yielding a final set of 92 candidate genes for further analysis. The most stringent initial selection identified five genes fulfilling the criteria at both 8 and 16 h (*ANP32E, GTF2A1, TRABD2A, HDDC3,* and *BCAR3-AS1*). **B. V**enn diagrams showing the overlap of genes identified in non-preconditioned and preconditioned HeLa cells following tunicamycin (Tm) or thapsigargin (Thp) challenge for 8 h (left) and 16 h (right). The analysis was used to identify genes displaying common transcriptional responses across the two mechanistically distinct ER stress paradigms. The highlighted intersections indicate the subsets of 244 genes at 8 h and 218 genes at 16 h retained for subsequent candidate selection and filtering. **C.** Heatmap of the 92 genes retained after the selection procedure, showing expression across non-stressed controls and non-preconditioned and preconditioned cells challenged with Tm or Thp for 8 or 16 h. Genes were organized into three expression clusters for subsequent functional analysis. Expression values are presented as FPKM. **D.** Functional enrichment analysis of the three gene clusters identified within the 92-gene dataset. Enriched terms encompassed mitochondrial and oxidative phosphorylation-related processes, RNA metabolism and proteostasis, cellular stress responses, lipid and protein metabolism, autophagy, and other stress-associated pathways. Enrichment results shown in the dataset were obtained using Enrichr and include pathway and Gene Ontology resources. **E.** Heatmap showing expression profiles of the candidate-gene subset analyzed under cross-preconditioning conditions, in which cells preconditioned with one ER stressor were subsequently challenged with the alternative stressor. Expression profiles are shown for non-preconditioned and cross-preconditioned cells following Tm or Thp challenge at 8 and 16 h. Candidate genes segregated into two major expression clusters. Values are expressed relative to the non-stressed control. **F.** Functional enrichment analysis of the two gene clusters identified under cross-preconditioning conditions. Enriched biological processes included mitochondrial regulation and oxidative phosphorylation, cell-cycle-related processes, lipid metabolism, glycolysis/gluconeogenesis, mitochondrial translation, and protein export. **G.** Gene-expression data across all RNA-seq samples and experimental conditions included in the NGS analysis, comprising non-stressed controls and non-preconditioned and preconditioned cells challenged with Tm or Thp for 8 or 16 h.

**Supplementary Table 1.** Layout of the custom 96-well TaqMan expression array used for the first-stage validation of RNA-seq results (Thermo Fisher Scientific/Life Technologies, Warsaw, Poland).

**Supplementary Table 2.** (**A**). Layout of the custom 96-well TaqMan expression array used for the second-stage validation of RNA-seq results, part 1 (Thermo Fisher Scientific/Life Technologies, Warsaw, Poland). (**B**). Layout of the custom 96-well TaqMan expression array used for the second-stage validation of RNA-seq results, part 2 (Thermo Fisher Scientific/Life Technologies, Warsaw, Poland).

**Supplementary Figure 1.** Second biological replication of the experiment presented **in Figure 3B-D**; Relative mRNA expression of the canonical UPR markers *HSPA5* (*BiP*) (**A**), *XBP1s* (**B**), and *DDIT3* (*CHOP*) (**C**) during consecutive cycles of mild ER stress and recovery. Non-stressed (NS) cells were analyzed in parallel across the six-day protocol. Expression levels were normalized to the corresponding non-stressed control. Statistical comparisons were performed between matched Prec. and REC. samples for each day and separately for Tm- and Thp-treated cells. Data are presented as mean ± SD (n=3). Statistical significance (*, **, ***, ****) for the indicated Prec. versus REC. comparisons is shown as *P* < 0.05, *P* < 0.01, *P* < 0.001, and *P* < 0.0001 respectively.

**Supplementary Figure 2.** Independent qRT-PCR validation of the full list of 72 candidate genes Relative mRNA expression was determined in non-Prec. and Prec. cells following high-dose Tm or Thp challenge for 8 or 16 h. Expression levels are shown relative to non-stressed (NS) controls. Data are presented as mean ± SD from two independent biological experiments (N=2). Data in quantitative panels are presented as mean ± SD. Statistical analyses were performed using one-way ANOVA followed by Fisher’s least significant difference (LSD) post hoc test. Statistical significance (*, **, ***, ****) for the indicated comparisons between non-Prec. and Prec. cells is denoted *P* < 0.05, *P* < 0.01, *P* < 0.001, and *P* < 0.0001 respectively. For the remaining genes from 92 candidates list no reliable expression was measured.

**Supplementary Figure 3.** Representative Western blots showing protein levels of BIP (**A**), XBP1s (**B**) and CHOP (**C**) under conditions of non-stress (NS), non-preconditioning, preconditioning and cross-preconditioning followed by 8 and 6h of high concentration Tm or Thp stress. Stain-free total-protein images are shown as loading controls.

**Supplementary Figure 4.** Independent qRT-PCR validation of the full list of 31 candidate genes Relative mRNA expression was determined in non-Prec. and cross-Prec. cells following high-dose Tm or Thp challenge for 8 or 16 h. Expression levels are shown relative to non-stressed (NS) controls. Data comes from two independent biological experiments (separately) and are presented as mean ± SD from (n=3). Data in quantitative panels are presented as mean ± SD. Statistical analyses were performed using one-way ANOVA followed by Fisher’s least significant difference (LSD) post hoc test. Statistical significance (*, **, ***, ****) for the indicated comparisons between non-Prec. and Prec. cells is denoted *P* < 0.05, *P* < 0.01, *P* < 0.001, and *P* < 0.0001 respectively. For the remaining genes from 92 candidates list no reliable expression was measured.

**Supplementary Figure 5.** Relative mRNA expression of six adaptation-associated candidate genes displaying differential sensitivity to pathway modulation. *ETV2, PLPP5*, and *SRPRA* showed preferential responses to IRE1α inhibition, whereas *BCKDHA, SAP30*, and *TGIF1* were preferentially affected by ISRIB, consistent with an association with eIF2α–ISR signaling (N=2). No clear association with ATF6 modulation was identified among the analyzed candidates (N=1). Expression levels are shown relative to non-stressed (NS) controls. Data are presented as mean ± SD (n=2). Statistical significance (*, **, ***, ****) for the indicated comparisons is denoted as *P* < 0.05, *P* < 0.01, *P* < 0.001, and *P* < 0.0001 respectively.

**Supplementary Figure 6. A.** Second biological experiment representing relative mRNA expression of *HSPA5 (BiP)*, *XBP1s*, and *DDIT3* (*CHOP*) following siRNA-mediated knockdown of the indicated adaptation-associated candidate genes in HeLa cells under non-stressed (NS) conditions or after 16 h exposure to high-dose tunicamycin (Tm; 2.5 µg/mL) or thapsigargin (Thp; 50 nM). Analogues experiments regarding HPNE and MDA-MB-231 cell lines are present on panels **B** and **C**, respectively. Expression levels are shown relative to the corresponding NS control. Data are presented as mean ± SD (n=3). Statistical analyses were performed using one-way ANOVA followed by Fisher’s least significant difference (LSD) post hoc test. Statistical significance (*, **, ***, ****) is indicated as *P* < 0.05, *P* < 0.01, *P* < 0.001, and *P* < 0.0001 respectively.

**Supplementary Figure 7.** Relative mRNA expression of the adaptation-associated candidate genes *BCKDHA, ETV2, PLPP5, SAP30, SRPRA* and *TGIF1* in non-stressed (NS), Preconditioned, and Recovery cells throughout consecutive mild ER stress-recovery cycles. Expression levels are shown relative to NS controls. Data are presented as mean ± SD (N=2). Statistical analyses were performed using one-way ANOVA followed by Fisher’s least significant difference (LSD) post hoc test. Statistical significance (*, **, ***, ****) for the indicated comparisons is denoted as *P* < 0.05, *P* < 0.01, *P* < 0.001, and *P* < 0.0001 respectively.

**Supplementary Figure 8.** Relative mRNA expression: *BiP, XBP1s, CHOP (DDIT3), ATF4, ATF5* and *PUMA (BBC3)* following *BCKDHA* or *PPM1K* knockdown under NS conditions or after 16 h exposure to high-dose Tm or Thp (n=3). Gene-expression data are shown relative to the corresponding non-stressed control. Data are presented as mean ± SD. Statistical analyses were performed using one-way ANOVA followed by Fisher’s least significant difference (LSD) post hoc test. Statistical significance (*, **, ***, ****) for the indicated comparisons is denoted as *P* < 0.05, *P* < 0.01, *P* < 0.001, and *P* < 0.0001 respectively.

**Supplementary Figure 9.** Cellular ATP production following siRNA-mediated *BCKDHA* and *PPM1K* knockdown under non-stressed (NS) conditions or after 16 h exposure to high-dose tunicamycin (Tm; 2.5 µg/mL) or thapsigargin (Thp; 50 nM). Seahorse ATP Rate Assay analysis shows the relative contributions of glycolysis and oxidative phosphorylation to ATP production, total ATP production rate, and glycolytic (glycoATP) and mitochondrial (mitoATP) ATP production rates. Measurements were performed using the Seahorse XF Live-Cell Analysis System and normalized to cell number determined using the Cytation 5 Cell Imaging Multimode Reader. Data are presented as mean ± SD (N=2). Statistical analyses were performed using two-way ANOVA followed by Fisher’s least significant difference (LSD) post hoc test. Statistical significance (*, **, ***, ****) for the indicated comparisons is denoted as *P* < 0.05, *P* < 0.01, *P* < 0.001, and *P* < 0.0001 respectively.

**Supplementary Material 1.** Raw images of all Western blots, together with corresponding post-transfer membrane photographs and stain-free gel images.

**Supplementary Material 2.** Relative mRNA expression of *BCKDHA, ETV2, PLPP5, SAP30, SRPRA* and *TGIF1* following those genes siRNA-mediated knockdown, respectively in three cell lines: HeLa, HPNE and MDA-MB-231 as well as *PPM1K* expression following its knockdown in HeLa cell line. Silencer Select Negative Control siRNA was used as a control (ctrl NS).

## DECLARATIONS

### Materials availability

Further information and requests for resources and reagents may be directed to and will be fulfilled by the corresponding authors.

### Data and code availability

Next-generation sequencing data generated in this study have been deposited in the NCBI Gene Expression Omnibus (GEO) under accession number GSE353713. All primary data supporting the findings of this study are provided within the article, Supplementary Information, and the associated GEO repository. Additional materials are available from the corresponding author upon reasonable request.

## Acknowledgments

This work was funded by the National Science Centre, Poland (OPUS UMO-2020/37/B/NZ3/00861 to R.B.), the Fondation pour la Recherche Médicale (FRM EQU202403018041 to E.C.), the Deutsche Forschungsgemeinschaft through SFB 1177 (Project F11; Project No. 259130777 to L.S.), and the Cardio-Pulmonary Institute (EXC 2026; Project ID 39064989 to L.S.). L.K was supported by Polish Ministry of Science and Higher Education, grant no. 4/SPUB/SP/0133/2026.

## Author contributions

Conceived and designed the experiments: P.C., M.G., R.B. Performed the experiments, P.C., M.G., J.S., A.W.W., M.C., S.K., A.B., S.B. Analyzed the data: P.C., D.F.C., M.G., R.B.

Contributed reagents/materials/analysis tools: R.B., L.K., Wrote the manuscript: R.B., P.C. Revised the manuscript: D.F.C., L.S., J.F.C. and E.C.

## Declaration of generative AI and AI-assisted technologies

Generative AI language tools (Microsoft Copilot) were used to assist in correcting language and grammar in this document. No content was generated beyond linguistic refinement.

