## Supplementary Figures, Data sets, Tables and Materials for "ER Stress Hormesis Is Associated with Adaptive Gene Expression Signatures That Persist Despite Resolution of Canonical UPR Signaling": Supplementary Figure 2.pdf

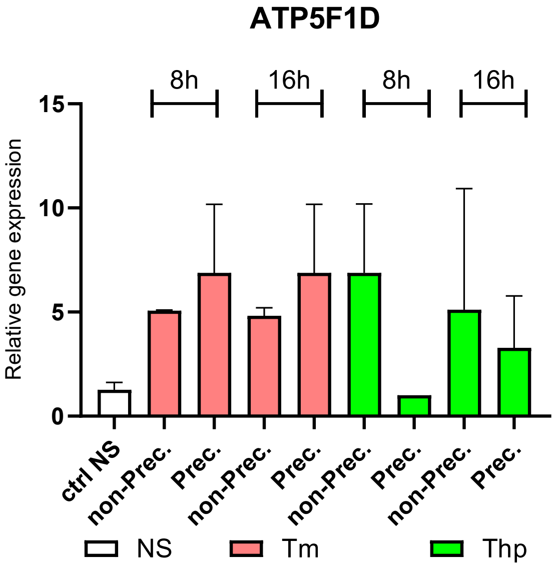


ATP5F1D
8h
16h
8h
16h
Relative gene expression
15
10
5
0
ctrl NS
non-Prec.
Prec.
non-Prec.
Prec.
non-Prec.
Prec.
non-Prec.
Prec.
NS
Tm
Thp


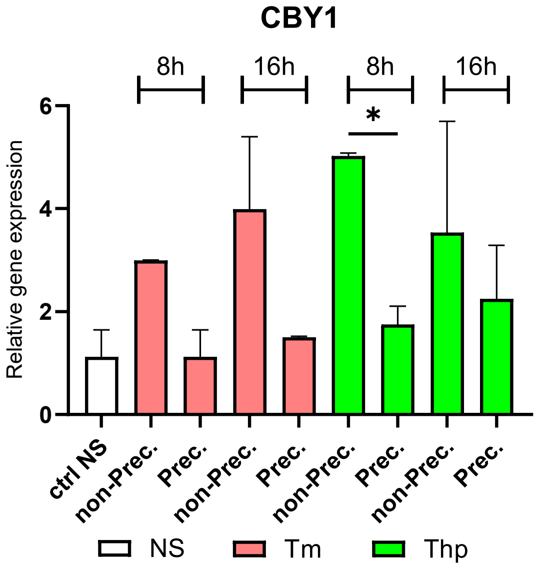


CBY1
8h
16h
8h
16h
*
Relative gene expression
6
4
2
0
ctrl NS
non-Prec.
Prec.
non-Prec.
Prec.
non-Prec.
Prec.
non-Prec.
Prec.
NS
Tm
Thp


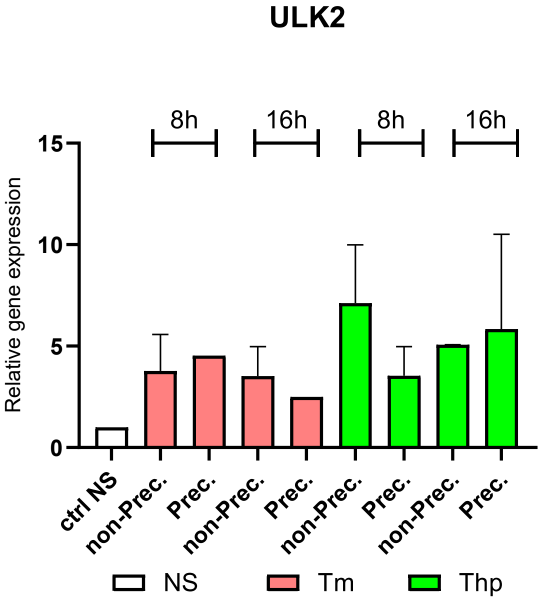


ULK2
8h
16h
8h
16h
Relative gene expression
15
10
5
0
ctrl NS
non-Prec.
Prec.
non-Prec.
Prec.
non-Prec.
Prec.
non-Prec.
Prec.
NS
Tm
Thp


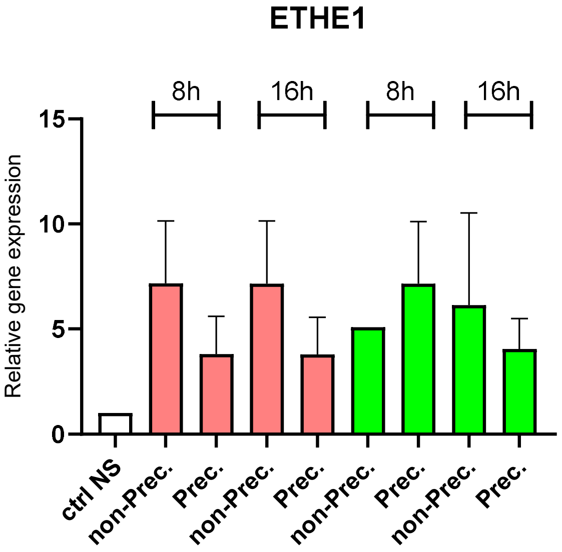


ETHE1
8h
16h
8h
16h
Relative gene expression
15
10
5
0
ctrl NS
non-Prec.
Prec.
non-Prec.
Prec.
non-Prec.
Prec.
non-Prec.
Prec.


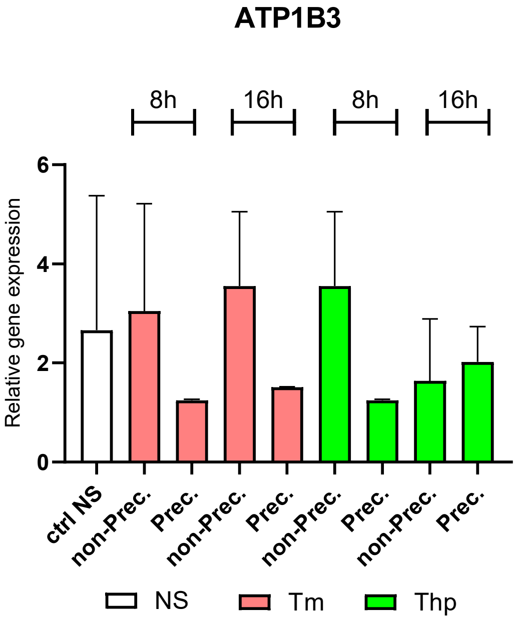


ATP1B3
8h
16h
8h
16h
Relative gene expression
6
4
2
0
ctrl NS
non-Prec.
Prec.
non-Prec.
Prec.
non-Prec.
Prec.
non-Prec.
Prec.
NS
Tm
Thp


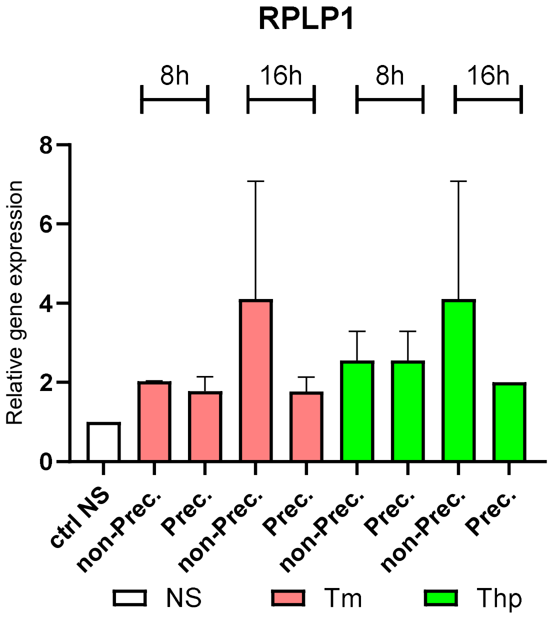


RPLP1
8h
16h
8h
16h
Relative gene expression
8
6
4
2
0
ctrl NS
non-Prec.
Prec.
non-Prec.
Prec.
non-Prec.
Prec.
non-Prec.
Prec.
NS
Tm
Thp

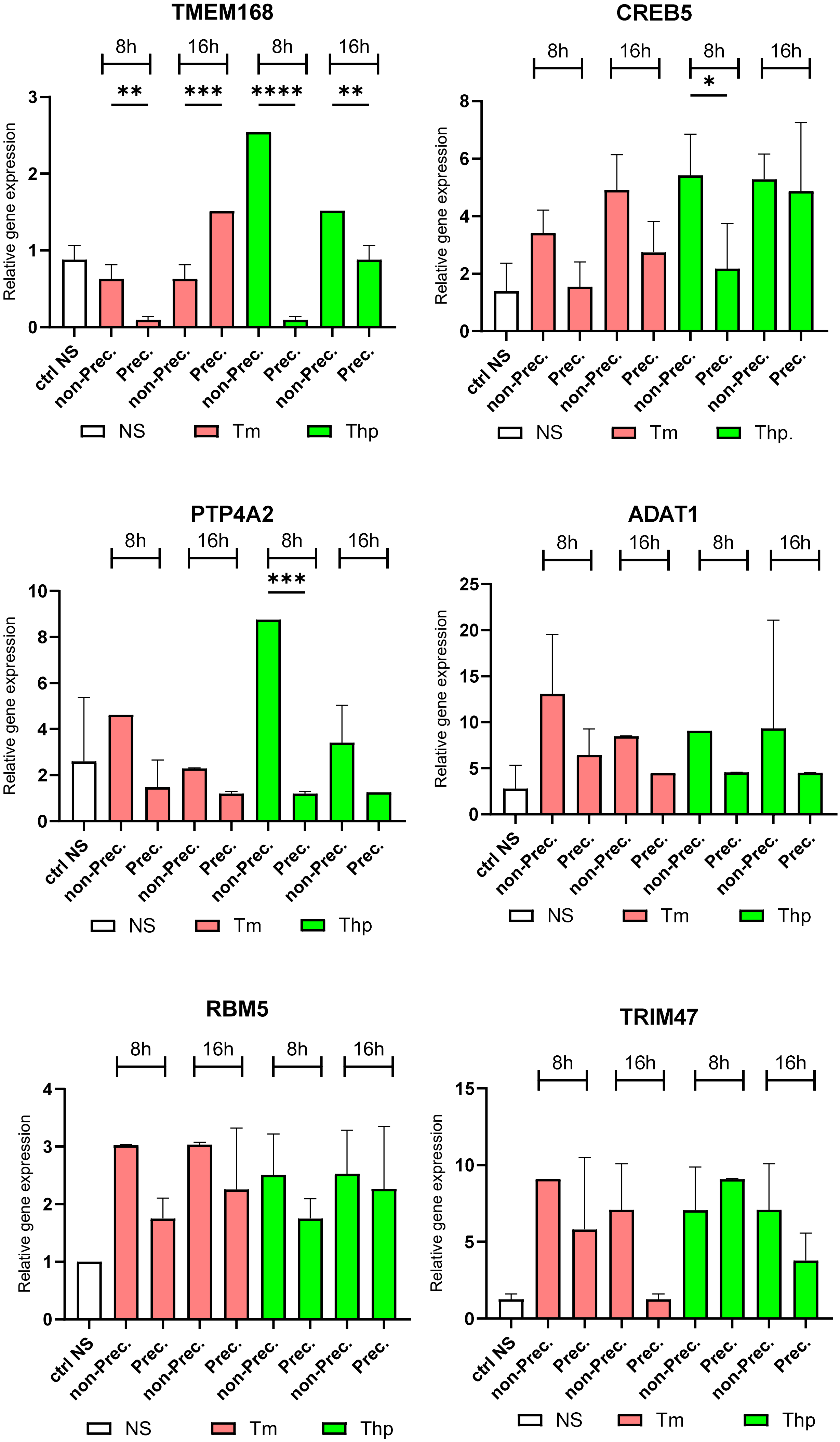

TMEM168
8h
16h
8h
16h
**
***
****
**
Relative gene expression
3
2
1
0
ctrl NS
non-Prec.
Prec.
non-Prec.
Prec.
non-Prec.
Prec.
non-Prec.
Prec.
NS
Tm
Thp

CREB5
8h
16h
8h
16h
*
Relative gene expression
8
6
4
2
0
ctrl NS
non-Prec.
Prec.
non-Prec.
Prec.
non-Prec.
Prec.
non-Prec.
Prec.
NS
Tm
Thp.

PTP4A2
8h
16h
8h
16h
***
Relative gene expression
10
8
6
4
2
0
ctrl NS
non-Prec.
Prec.
non-Prec.
Prec.
non-Prec.
Prec.
non-Prec.
Prec.
NS
Tm
Thp

ADAT1
8h
16h
8h
16h
Relative gene expression
25
20
15
10
5
0
ctrl NS
non-Prec.
Prec.
non-Prec.
Prec.
non-Prec.
Prec.
non-Prec.
Prec.
NS
Tm
Thp

RBM5
8h
16h
8h
16h
Relative gene expression
4
3
2
1
0
ctrl NS
non-Prec.
Prec.
non-Prec.
Prec.
non-Prec.
Prec.
non-Prec.
Prec.
NS
Tm
Thp

TRIM47
8h
16h
8h
16h
Relative gene expression
15
10
5
0
ctrl NS
non-Prec.
Prec.
non-Prec.
Prec.
non-Prec.
Prec.
non-Prec.
Prec.
NS
Tm
Thp

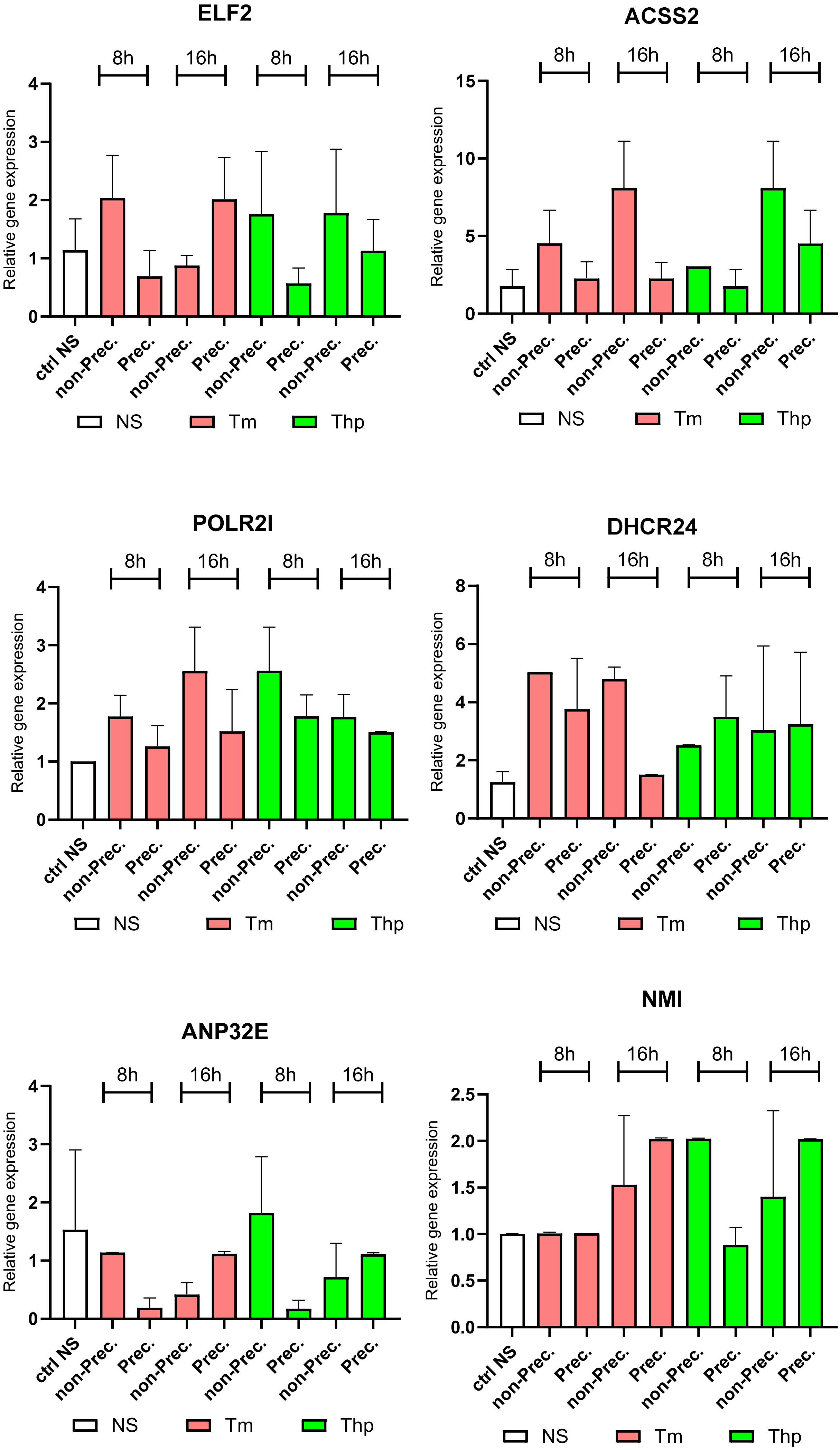

ELF2
8h
16h
8h
16h
Relative gene expression
4
3
2
1
0
ctrl NS
non-Prec.
Prec.
non-Prec.
Prec.
non-Prec.
Prec.
non-Prec.
Prec.
NS
Tm
Thp
ACSS2
8h
16h
8h
16h
Relative gene expression
15
10
5
0
ctrl NS
non-Prec.
Prec.
non-Prec.
Prec.
non-Prec.
Prec.
non-Prec.
Prec.
NS
Tm
Thp
POLR2I
8h
16h
8h
16h
Relative gene expression
4
3
2
1
0
ctrl NS
non-Prec.
Prec.
non-Prec.
Prec.
non-Prec.
Prec.
non-Prec.
Prec.
NS
Tm
Thp
DHCR24
8h
16h
8h
16h
Relative gene expression
8
6
4
2
0
ctrl NS
non-Prec.
Prec.
non-Prec.
Prec.
non-Prec.
Prec.
non-Prec.
Prec.
NS
Tm
Thp
ANP32E
8h
16h
8h
16h
Relative gene expression
4
3
2
1
0
ctrl NS
non-Prec.
Prec.
non-Prec.
Prec.
non-Prec.
Prec.
non-Prec.
Prec.
NS
Tm
Thp
NMI
8h
16h
8h
16h
Relative gene expression
2.5
2.0
1.5
1.0
0.5
0.0
ctrl NS
non-Prec.
Prec.
non-Prec.
Prec.
non-Prec.
Prec.
non-Prec.
Prec.
NS
Tm
Thp

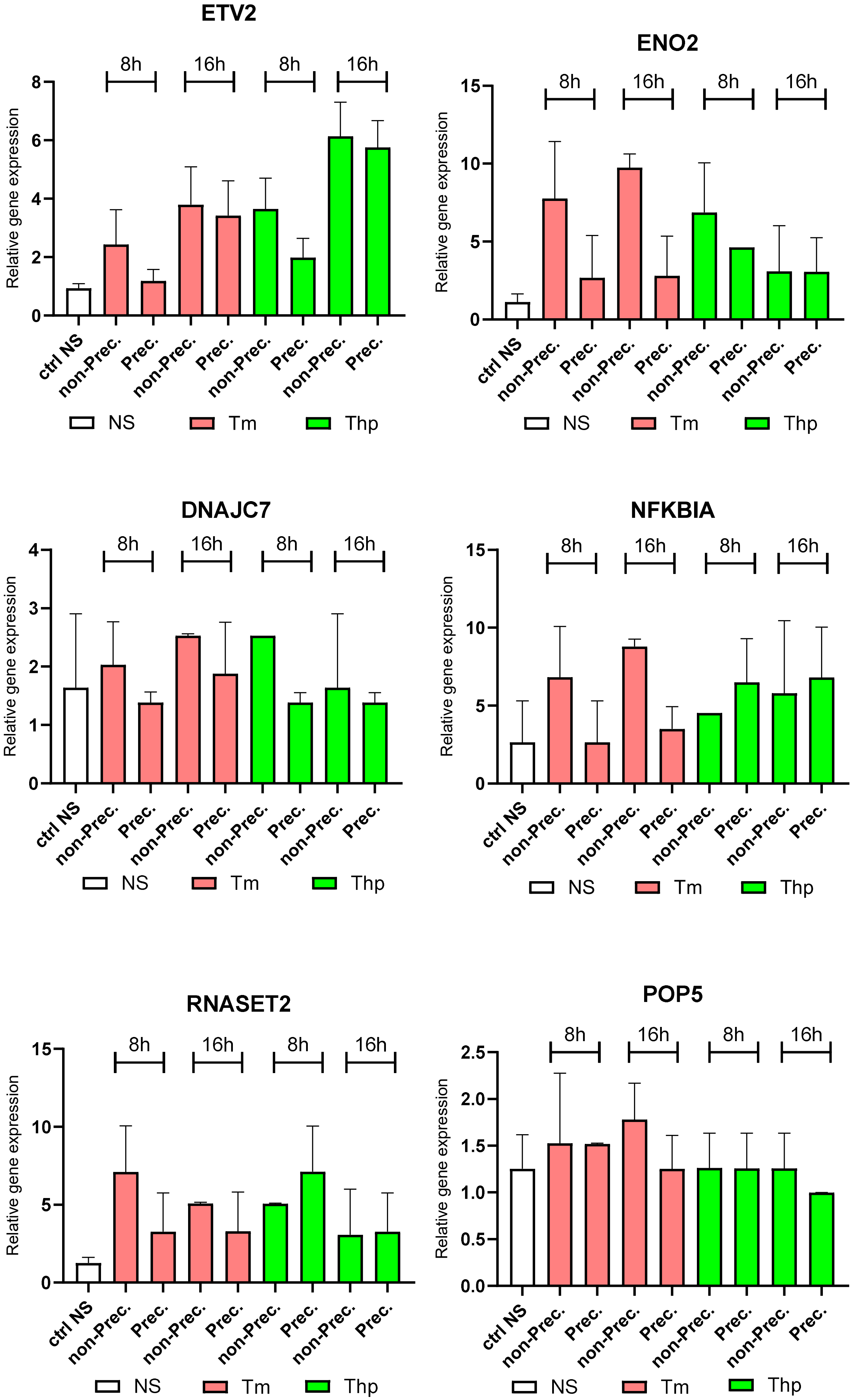

ETV2
Relative gene expression
8
6
4
2
0
8h
16h
8h
16h
ctrl NS
non-Prec.
Prec.
non-Prec.
Prec.
non-Prec.
Prec.
non-Prec.
Prec.
NS
Tm
Thp
ENO2
Relative gene expression
15
10
5
0
8h
16h
8h
16h
ctrl NS
non-Prec.
Prec.
non-Prec.
Prec.
non-Prec.
Prec.
non-Prec.
Prec.
NS
Tm
Thp
DNAJC7
Relative gene expression
4
3
2
1
0
8h
16h
8h
16h
ctrl NS
non-Prec.
Prec.
non-Prec.
Prec.
non-Prec.
Prec.
non-Prec.
Prec.
NS
Tm
Thp
NFKBIA
Relative gene expression
15
10
5
0
8h
16h
8h
16h
ctrl NS
non-Prec.
Prec.
non-Prec.
Prec.
non-Prec.
Prec.
non-Prec.
Prec.
NS
Tm
Thp
RNASET2
Relative gene expression
15
10
5
0
8h
16h
8h
16h
ctrl NS
non-Prec.
Prec.
non-Prec.
Prec.
non-Prec.
Prec.
non-Prec.
Prec.
NS
Tm
Thp
POP5
Relative gene expression
2.5
2.0
1.5
1.0
0.5
0.0
8h
16h
8h
16h
ctrl NS
non-Prec.
Prec.
non-Prec.
Prec.
non-Prec.
Prec.
non-Prec.
Prec.
NS
Tm
Thp

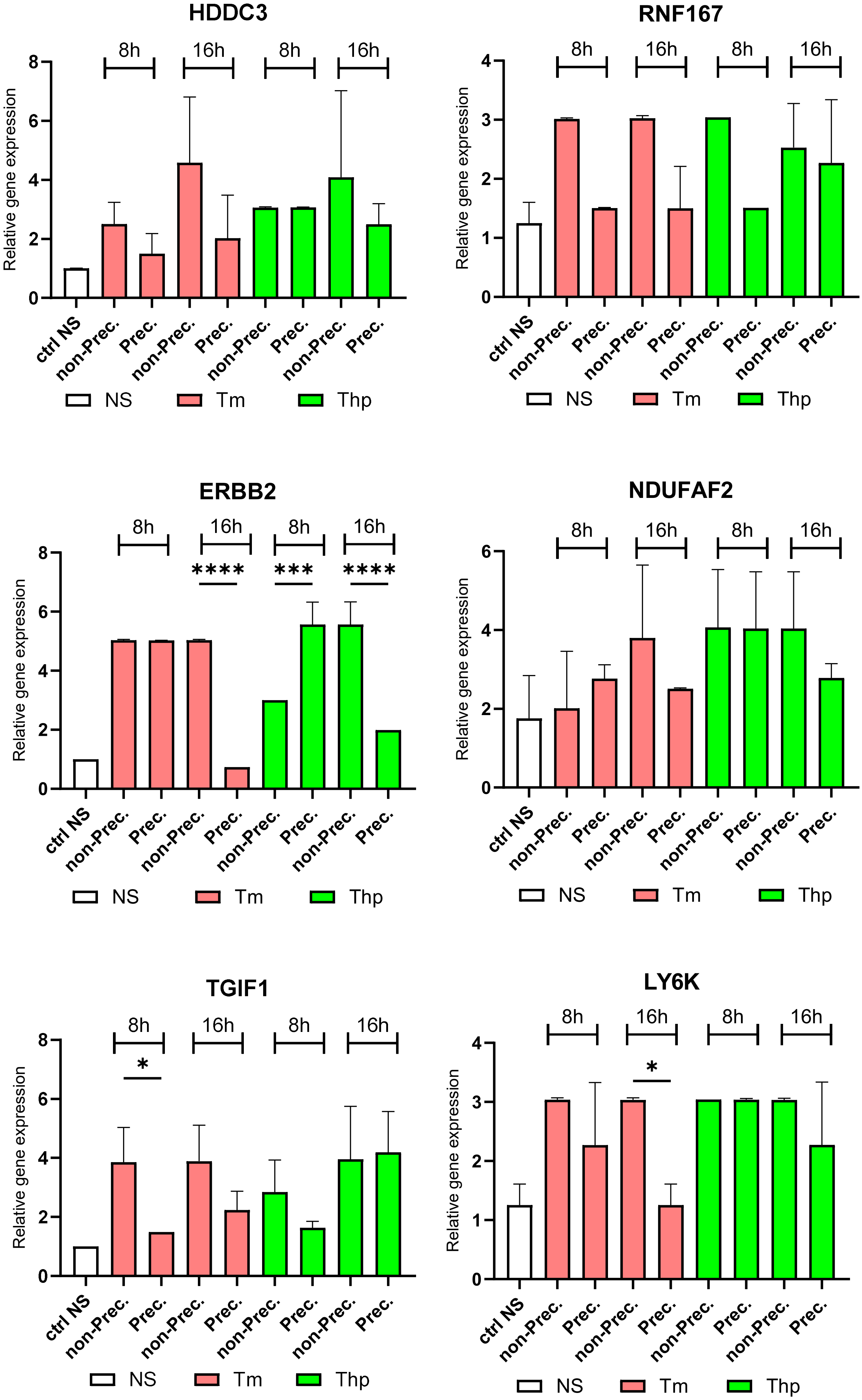

HDDC3
8h
16h
8h
16h
Relative gene expression
8
6
4
2
0
ctrl NS
non-Prec.
Prec.
non-Prec.
Prec.
non-Prec.
Prec.
non-Prec.
Prec.
NS
Tm
Thp
RNF167
8h
16h
8h
16h
Relative gene expression
4
3
2
1
0
ctrl NS
non-Prec.
Prec.
non-Prec.
Prec.
non-Prec.
Prec.
non-Prec.
Prec.
NS
Tm
Thp
ERBB2
8h
16h
8h
16h
****
***
****
Relative gene expression
8
6
4
2
0
ctrl NS
non-Prec.
Prec.
non-Prec.
Prec.
non-Prec.
Prec.
non-Prec.
Prec.
NS
Tm
Thp
NDUFAF2
8h
16h
8h
16h
Relative gene expression
6
4
2
0
ctrl NS
non-Prec.
Prec.
non-Prec.
Prec.
non-Prec.
Prec.
non-Prec.
Prec.
NS
Tm
Thp
TGIF1
8h
16h
8h
16h
*
Relative gene expression
8
6
4
2
0
ctrl NS
non-Prec.
Prec.
non-Prec.
Prec.
non-Prec.
Prec.
non-Prec.
Prec.
NS
Tm
Thp
LY6K
8h
16h
8h
16h
*
Relative gene expression
4
3
2
1
0
ctrl NS
non-Prec.
Prec.
non-Prec.
Prec.
non-Prec.
Prec.
non-Prec.
Prec.
NS
Tm
Thp

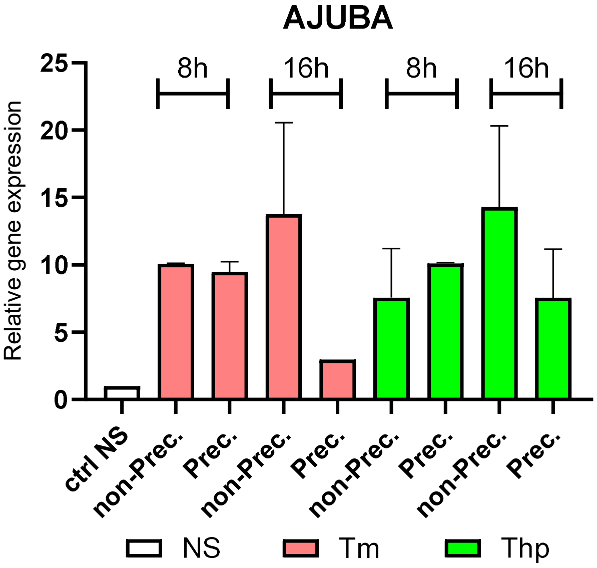

AJUBA
Relative gene expression
0 5 10 15 20 25
8h 16h 8h 16h
ctrl NS
non-Prec.
Prec.
non-Prec.
Prec.
non-Prec.
Prec.
non-Prec.
Prec.
NS Tm Thp


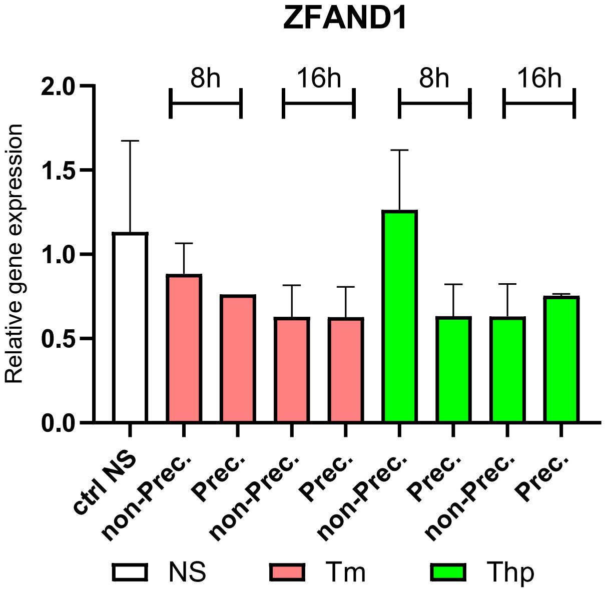

ZFAND1
Relative gene expression
0.0 0.5 1.0 1.5 2.0
8h 16h 8h 16h
ctrl NS
non-Prec.
Prec.
non-Prec.
Prec.
non-Prec.
Prec.
non-Prec.
Prec.
NS Tm Thp


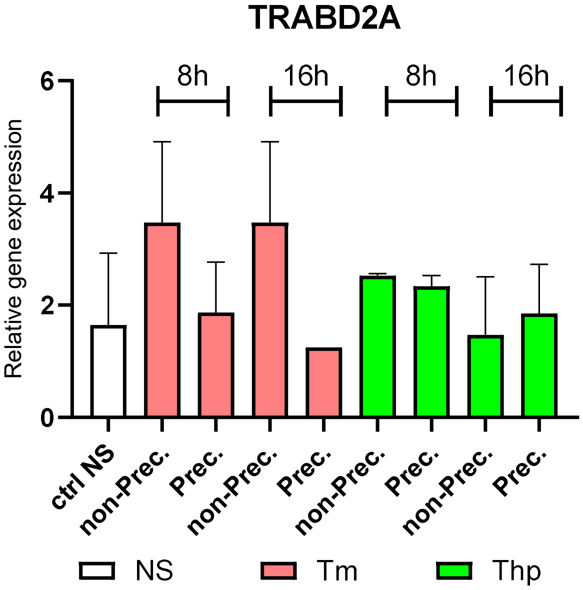

TRABD2A
Relative gene expression
0 2 4 6
8h 16h 8h 16h
ctrl NS
non-Prec.
Prec.
non-Prec.
Prec.
non-Prec.
Prec.
non-Prec.
Prec.
NS Tm Thp


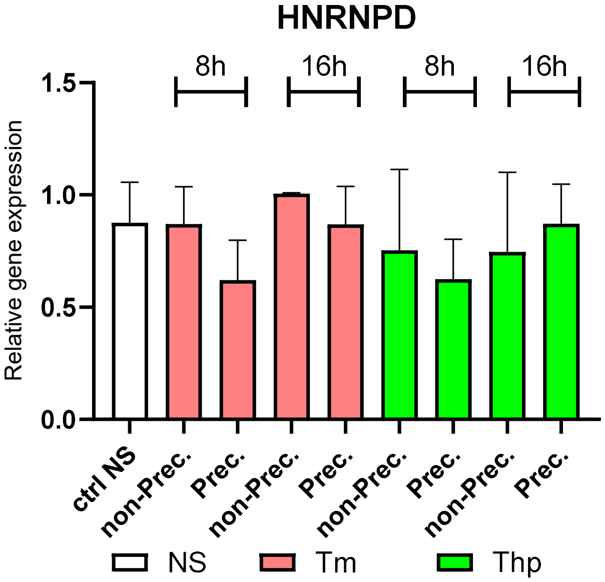

HNRNPD
Relative gene expression
0.0 0.5 1.0 1.5
8h 16h 8h 16h
ctrl NS
non-Prec.
Prec.
non-Prec.
Prec.
non-Prec.
Prec.
non-Prec.
Prec.
NS Tm Thp


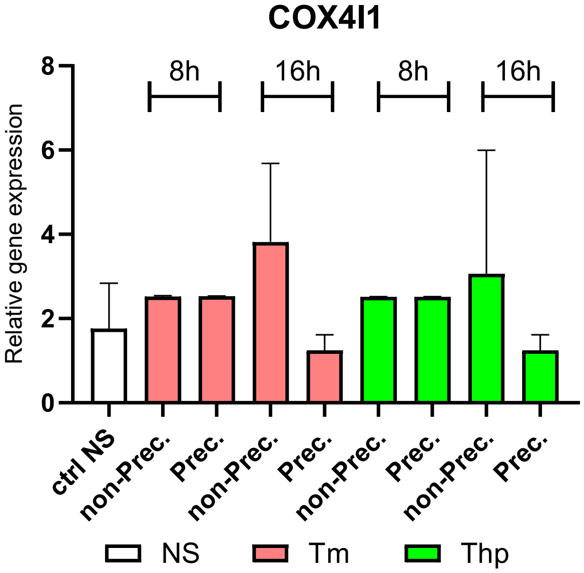

COX4I1
Relative gene expression
0 2 4 6 8
8h 16h 8h 16h
ctrl NS
non-Prec.
Prec.
non-Prec.
Prec.
non-Prec.
Prec.
non-Prec.
Prec.
NS Tm Thp


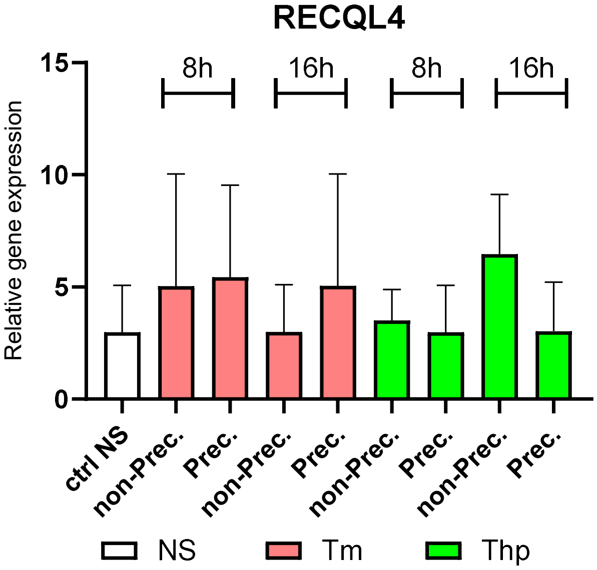

RECQL4
Relative gene expression
0 5 10 15
8h 16h 8h 16h
ctrl NS
non-Prec.
Prec.
non-Prec.
Prec.
non-Prec.
Prec.
non-Prec.
Prec.
NS Tm Thp

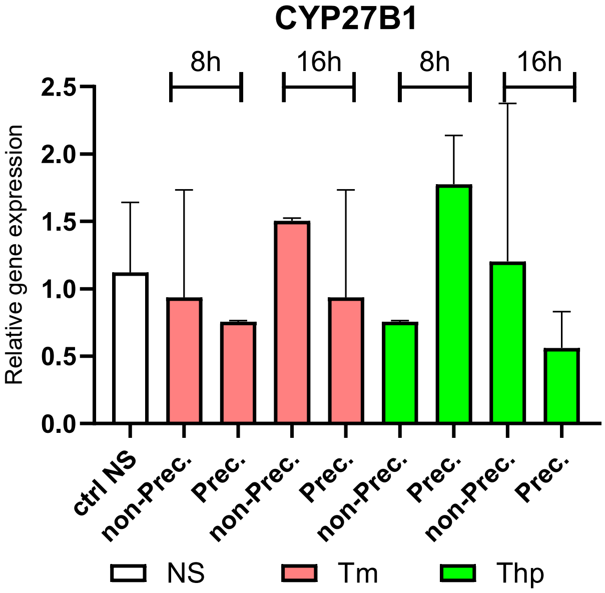

CYP27B1
8h
16h
8h
16h
Relative gene expression
2.5
2.0
1.5
1.0
0.5
0.0
ctrl NS
non-Prec.
Prec.
non-Prec.
Prec.
non-Prec.
Prec.
non-Prec.
Prec.
NS
Tm
Thp


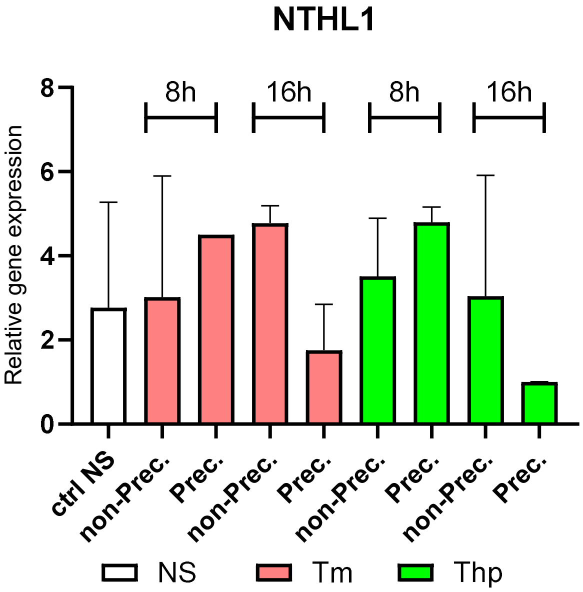

NTHL1
8h
16h
8h
16h
Relative gene expression
8
6
4
2
0
ctrl NS
non-Prec.
Prec.
non-Prec.
Prec.
non-Prec.
Prec.
non-Prec.
Prec.
NS
Tm
Thp


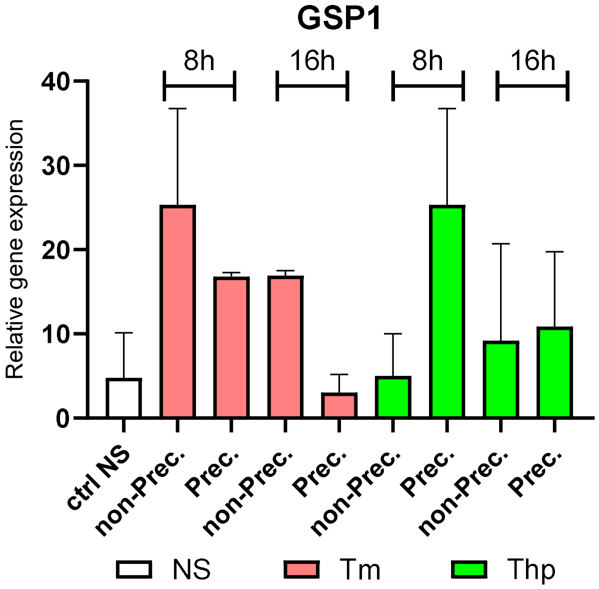

GSP1
8h
16h
8h
16h
Relative gene expression
40
30
20
10
0
ctrl NS
non-Prec.
Prec.
non-Prec.
Prec.
non-Prec.
Prec.
non-Prec.
Prec.
NS
Tm
Thp


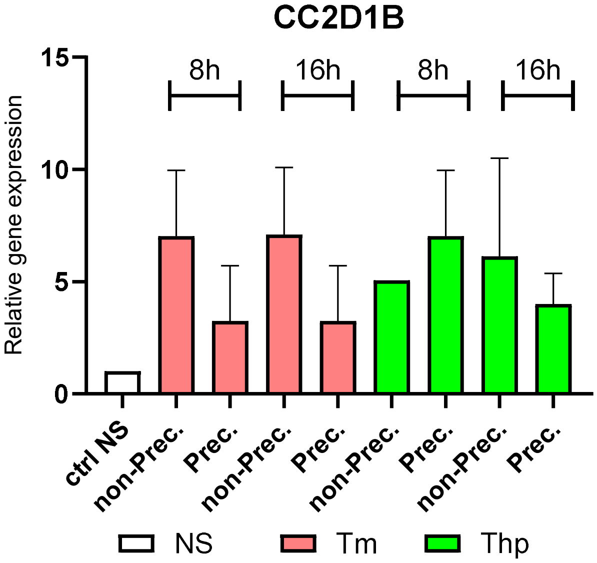

CC2D1B
8h
16h
8h
16h
Relative gene expression
15
10
5
0
ctrl NS
non-Prec.
Prec.
non-Prec.
Prec.
non-Prec.
Prec.
non-Prec.
Prec.
NS
Tm
Thp


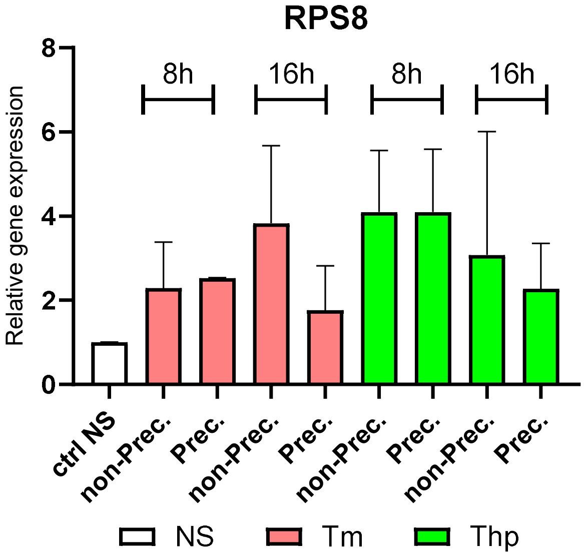

RPS8
8h
16h
8h
16h
Relative gene expression
8
6
4
2
0
ctrl NS
non-Prec.
Prec.
non-Prec.
Prec.
non-Prec.
Prec.
non-Prec.
Prec.
NS
Tm
Thp


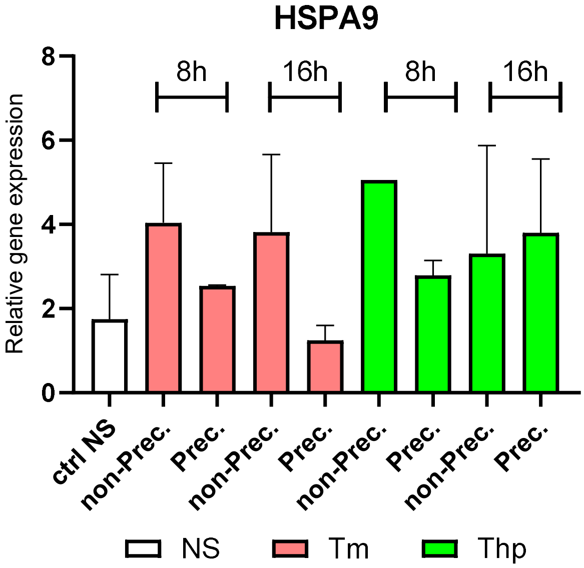

HSPA9
8h
16h
8h
16h
Relative gene expression
8
6
4
2
0
ctrl NS
non-Prec.
Prec.
non-Prec.
Prec.
non-Prec.
Prec.
non-Prec.
Prec.
NS
Tm
Thp

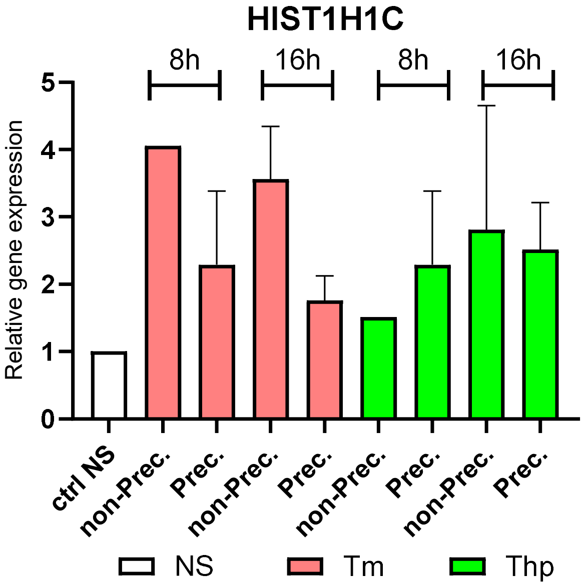

HIST1H1C
Relative gene expression
5
4
3
2
1
0
8h
16h
8h
16h
ctrl NS
non-Prec.
Prec.
non-Prec.
Prec.
non-Prec.
Prec.
non-Prec.
Prec.
NS
Tm
Thp


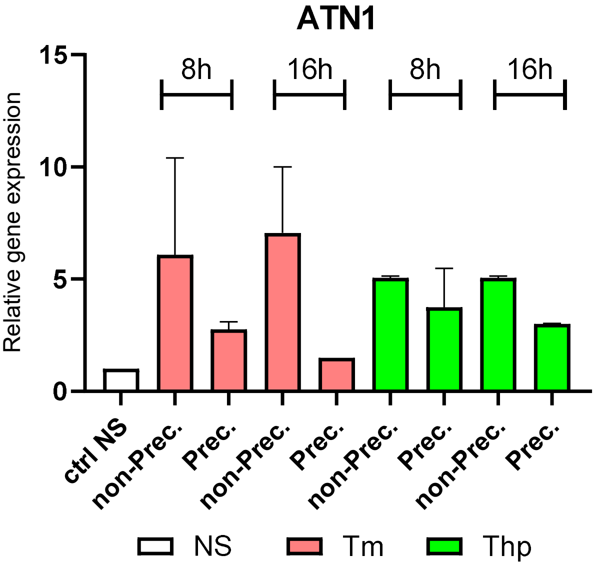

ATN1
Relative gene expression
15
10
5
0
8h
16h
8h
16h
ctrl NS
non-Prec.
Prec.
non-Prec.
Prec.
non-Prec.
Prec.
non-Prec.
Prec.
NS
Tm
Thp


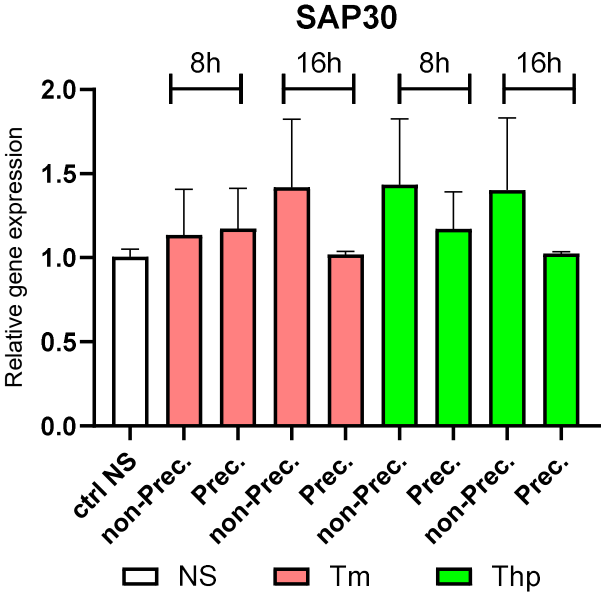

SAP30
Relative gene expression
2.0
1.5
1.0
0.5
0.0
8h
16h
8h
16h
ctrl NS
non-Prec.
Prec.
non-Prec.
Prec.
non-Prec.
Prec.
non-Prec.
Prec.
NS
Tm
Thp


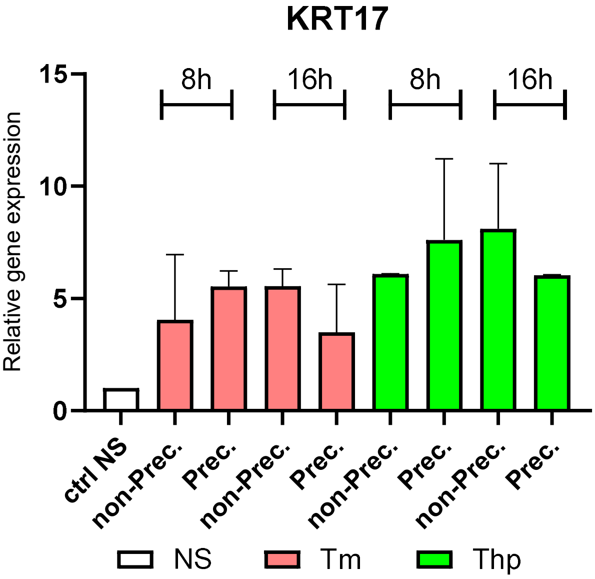

KRT17
Relative gene expression
15
10
5
0
8h
16h
8h
16h
ctrl NS
non-Prec.
Prec.
non-Prec.
Prec.
non-Prec.
Prec.
non-Prec.
Prec.
NS
Tm
Thp


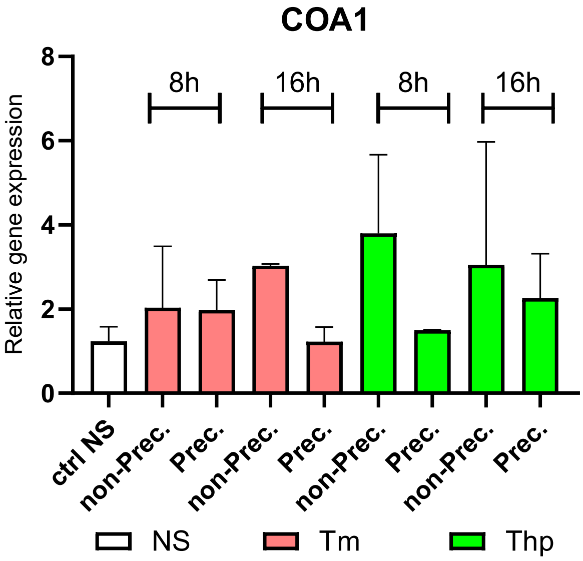

COA1
Relative gene expression
8
6
4
2
0
8h
16h
8h
16h
ctrl NS
non-Prec.
Prec.
non-Prec.
Prec.
non-Prec.
Prec.
non-Prec.
Prec.
NS
Tm
Thp


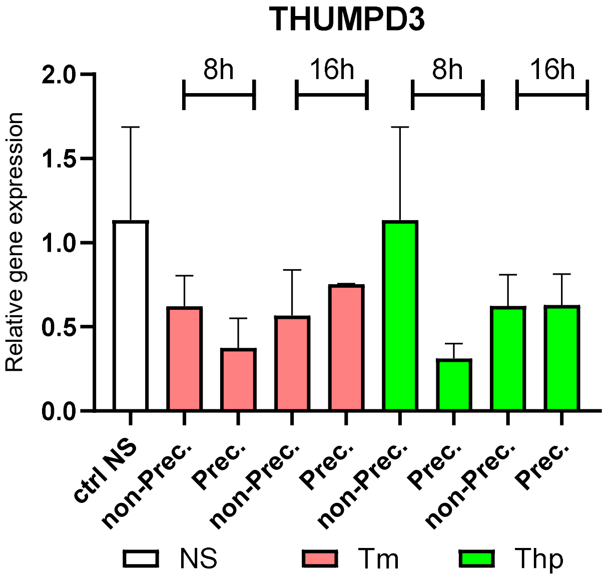

THUMPD3
Relative gene expression
2.0
1.5
1.0
0.5
0.0
8h
16h
8h
16h
ctrl NS
non-Prec.
Prec.
non-Prec.
Prec.
non-Prec.
Prec.
non-Prec.
Prec.
NS
Tm
Thp

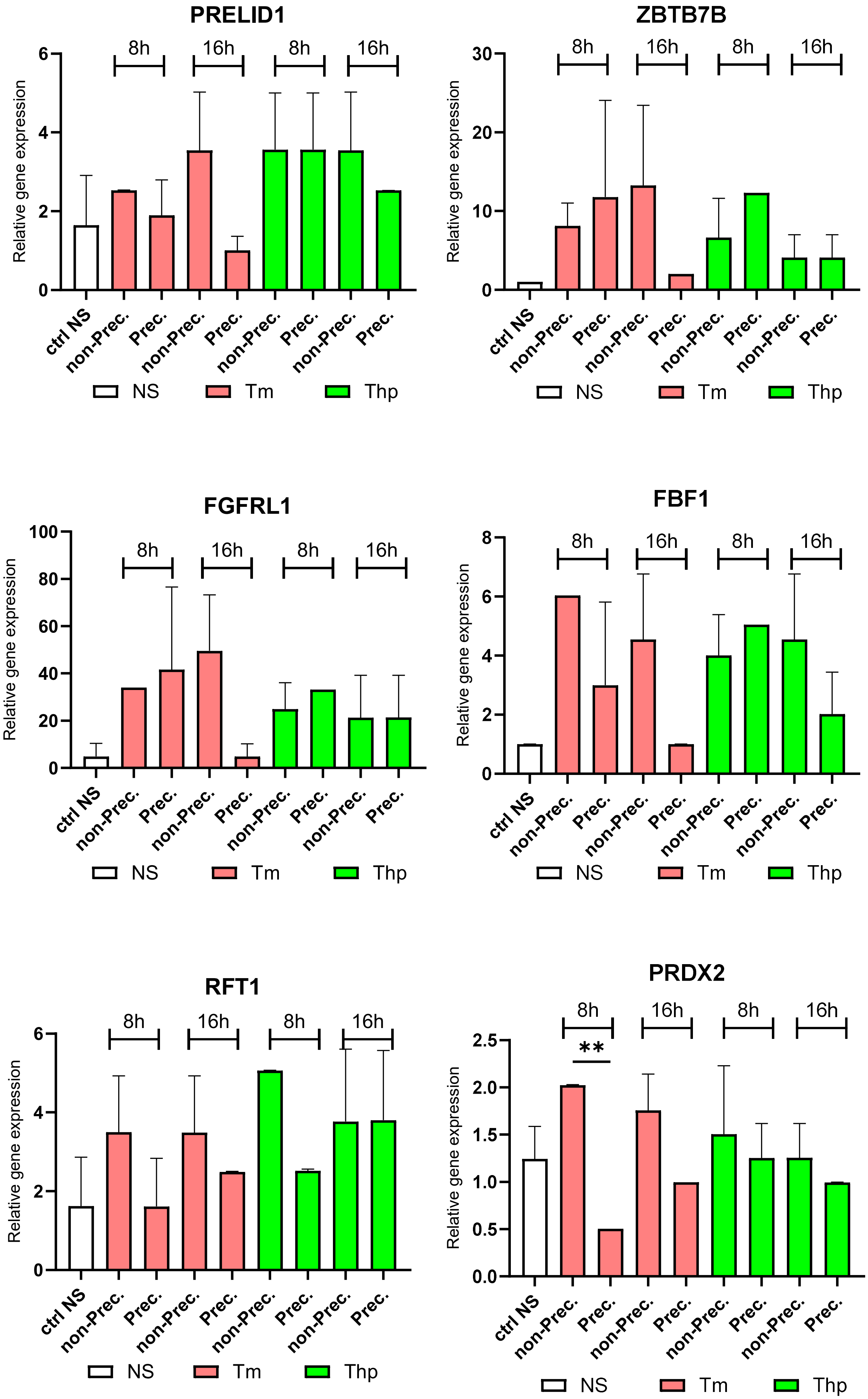

PRELID1
Relative gene expression
0 2 4 6
8h 16h 8h 16h
ctrl NS
non-Prec.
Prec.
non-Prec.
Prec.
non-Prec.
Prec.
non-Prec.
Prec.
NS Tm Thp
ZBTB7B
Relative gene expression
0 10 20 30
8h 16h 8h 16h
ctrl NS
non-Prec.
Prec.
non-Prec.
Prec.
non-Prec.
Prec.
non-Prec.
Prec.
NS Tm Thp
FGFRL1
Relative gene expression
0 20 40 60 80 100
8h 16h 8h 16h
ctrl NS
non-Prec.
Prec.
non-Prec.
Prec.
non-Prec.
Prec.
non-Prec.
Prec.
NS Tm Thp
FBF1
Relative gene expression
0 2 4 6 8
8h 16h 8h 16h
ctrl NS
non-Prec.
Prec.
non-Prec.
Prec.
non-Prec.
Prec.
non-Prec.
Prec.
NS Tm Thp
RFT1
Relative gene expression
0 2 4 6
8h 16h 8h 16h
ctrl NS
non-Prec.
Prec.
non-Prec.
Prec.
non-Prec.
Prec.
non-Prec.
Prec.
NS Tm Thp
PRDX2
Relative gene expression
0.0 0.5 1.0 1.5 2.0 2.5
8h 16h 8h 16h
**
ctrl NS
non-Prec.
Prec.
non-Prec.
Prec.
non-Prec.
Prec.
non-Prec.
Prec.
NS Tm Thp

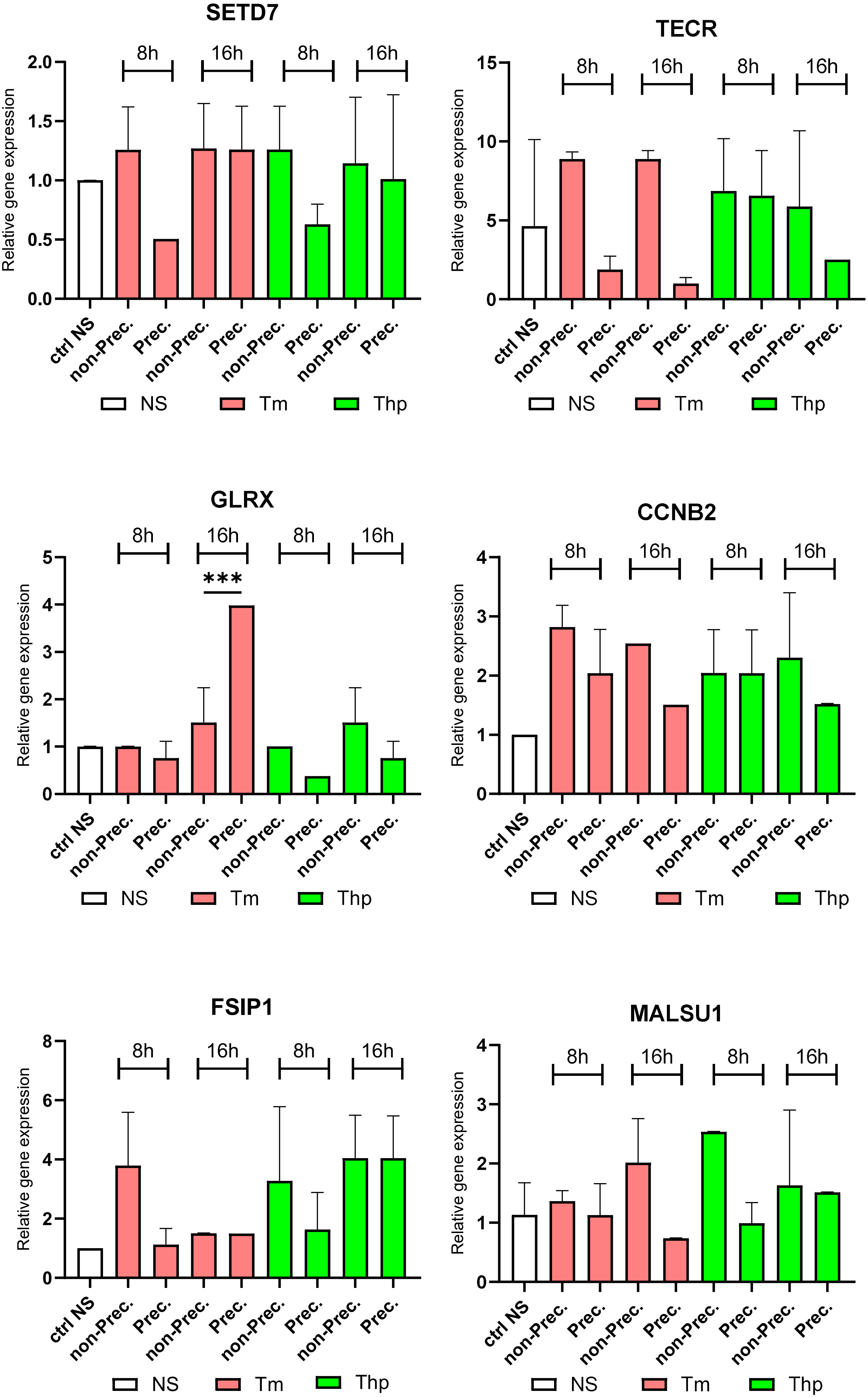

SETD7
Relative gene expression
2.0
1.5
1.0
0.5
0.0
8h
16h
8h
16h
ctrl NS
non-Prec.
Prec.
non-Prec.
Prec.
non-Prec.
Prec.
non-Prec.
Prec.
NS
Tm
Thp

TECR
Relative gene expression
15
10
5
0
8h
16h
8h
16h
ctrl NS
non-Prec.
Prec.
non-Prec.
Prec.
non-Prec.
Prec.
non-Prec.
Prec.
NS
Tm
Thp

GLRX
Relative gene expression
5
4
3
2
1
0
8h
16h
8h
16h
***
ctrl NS
non-Prec.
Prec.
non-Prec.
Prec.
non-Prec.
Prec.
non-Prec.
Prec.
NS
Tm
Thp

CCNB2
Relative gene expression
4
3
2
1
0
8h
16h
8h
16h
ctrl NS
non-Prec.
Prec.
non-Prec.
Prec.
non-Prec.
Prec.
non-Prec.
Prec.
NS
Tm
Thp

FSIP1
Relative gene expression
8
6
4
2
0
8h
16h
8h
16h
ctrl NS
non-Prec.
Prec.
non-Prec.
Prec.
non-Prec.
Prec.
non-Prec.
Prec.
NS
Tm
Thp

MALSU1
Relative gene expression
4
3
2
1
0
8h
16h
8h
16h
ctrl NS
non-Prec.
Prec.
non-Prec.
Prec.
non-Prec.
Prec.
non-Prec.
Prec.
NS
Tm
Thp

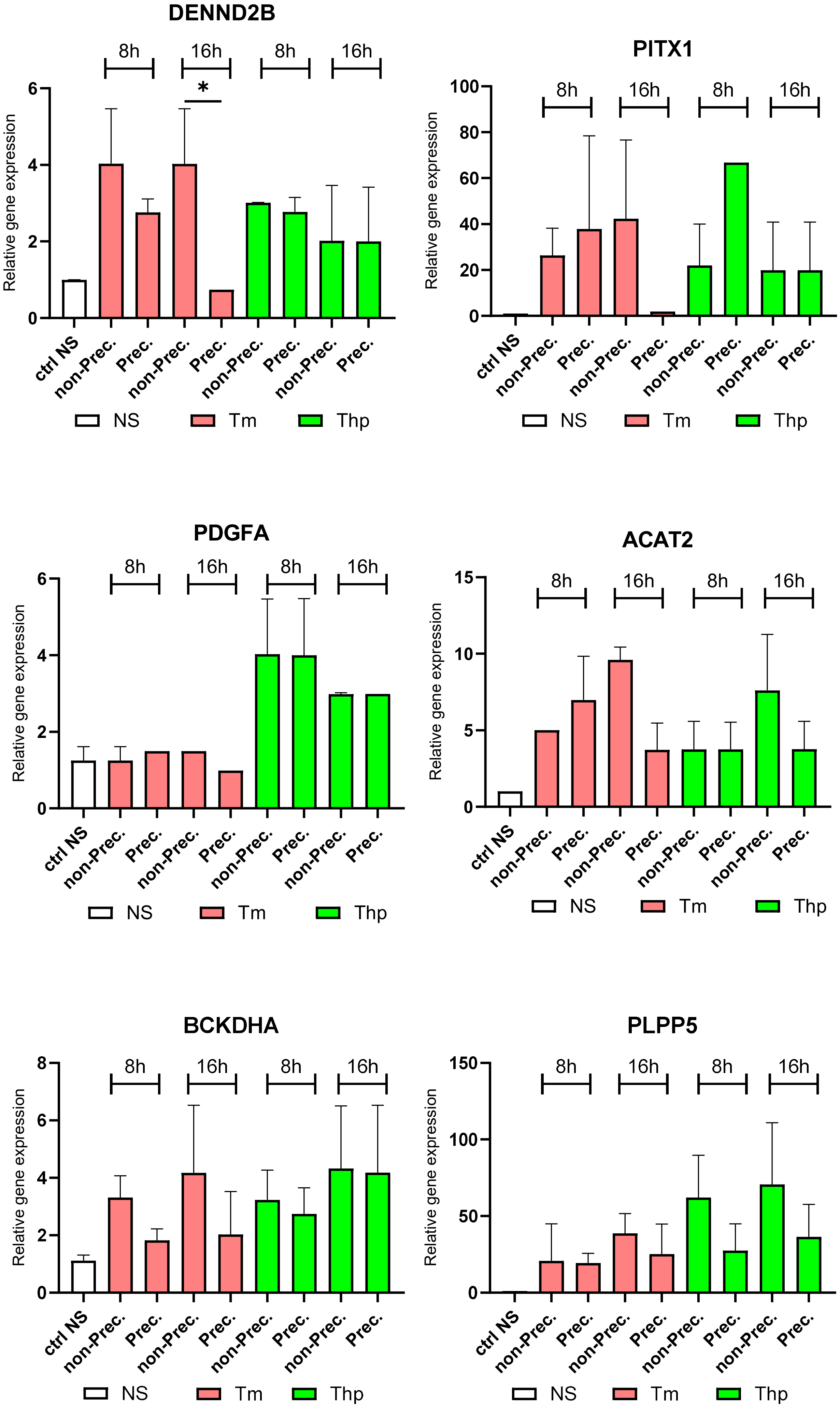

DENND2B
8h
16h
8h
16h
*
Relative gene expression
6
4
2
0
ctrl NS
non-Prec.
Prec.
non-Prec.
Prec.
non-Prec.
Prec.
non-Prec.
Prec.
NS
Tm
Thp
PITX1
8h
16h
8h
16h
Relative gene expression
100
80
60
40
20
0
ctrl NS
non-Prec.
Prec.
non-Prec.
Prec.
non-Prec.
Prec.
non-Prec.
Prec.
NS
Tm
Thp
PDGFA
8h
16h
8h
16h
Relative gene expression
6
4
2
0
ctrl NS
non-Prec.
Prec.
non-Prec.
Prec.
non-Prec.
Prec.
non-Prec.
Prec.
NS
Tm
Thp
ACAT2
8h
16h
8h
16h
Relative gene expression
15
10
5
0
ctrl NS
non-Prec.
Prec.
non-Prec.
Prec.
non-Prec.
Prec.
non-Prec.
Prec.
NS
Tm
Thp
BCKDHA
8h
16h
8h
16h
Relative gene expression
8
6
4
2
0
ctrl NS
non-Prec.
Prec.
non-Prec.
Prec.
non-Prec.
Prec.
non-Prec.
Prec.
NS
Tm
Thp
PLPP5
8h
16h
8h
16h
Relative gene expression
150
100
50
0
ctrl NS
non-Prec.
Prec.
non-Prec.
Prec.
non-Prec.
Prec.
non-Prec.
Prec.
NS
Tm
Thp

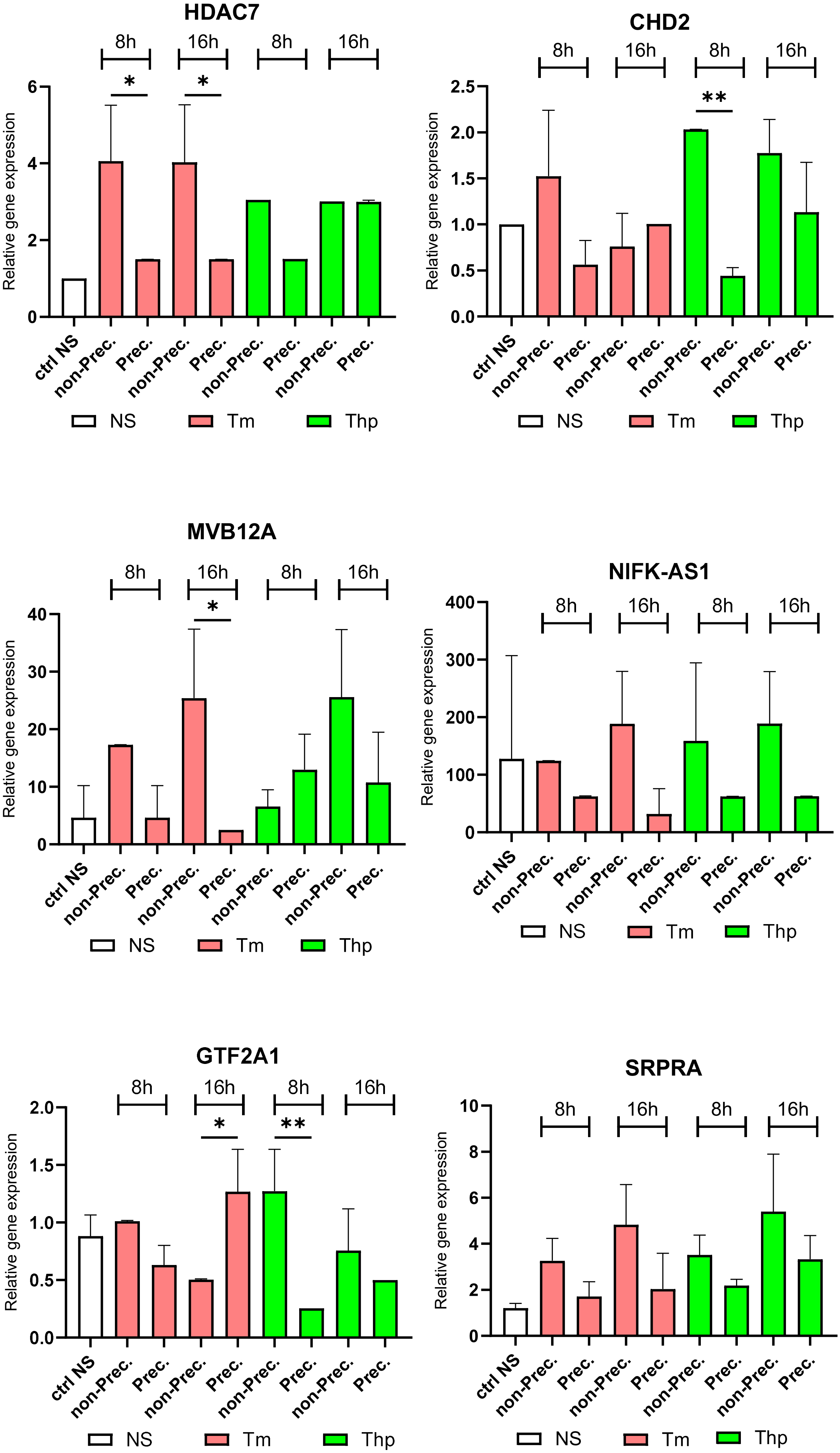

HDAC7
8h
16h
8h
16h
*
*
Relative gene expression
6
4
2
0
ctrl NS
non-Prec.
Prec.
non-Prec.
Prec.
non-Prec.
Prec.
non-Prec.
Prec.
NS
Tm
Thp
CHD2
8h
16h
8h
16h
**
Relative gene expression
2.5
2.0
1.5
1.0
0.5
0.0
ctrl NS
non-Prec.
Prec.
non-Prec.
Prec.
non-Prec.
Prec.
non-Prec.
Prec.
NS
Tm
Thp
MVB12A
8h
16h
8h
16h
*
Relative gene expression
40
30
20
10
0
ctrl NS
non-Prec.
Prec.
non-Prec.
Prec.
non-Prec.
Prec.
non-Prec.
Prec.
NS
Tm
Thp
NIFK-AS1
8h
16h
8h
16h
Relative gene expression
400
300
200
100
0
ctrl NS
non-Prec.
Prec.
non-Prec.
Prec.
non-Prec.
Prec.
non-Prec.
Prec.
NS
Tm
Thp
GTF2A1
8h
16h
8h
16h
*
**
Relative gene expression
2.0
1.5
1.0
0.5
0.0
ctrl NS
non-Prec.
Prec.
non-Prec.
Prec.
non-Prec.
Prec.
non-Prec.
Prec.
NS
Tm
Thp
SRPRA
8h
16h
8h
16h
Relative gene expression
10
8
6
4
2
0
ctrl NS
non-Prec.
Prec.
non-Prec.
Prec.
non-Prec.
Prec.
non-Prec.
Prec.
NS
Tm
Thp
