## Supplementary Figures, Data sets, Tables and Materials for "ER Stress Hormesis Is Associated with Adaptive Gene Expression Signatures That Persist Despite Resolution of Canonical UPR Signaling": Supplementary Figure 4.pdf

1st biological experiment

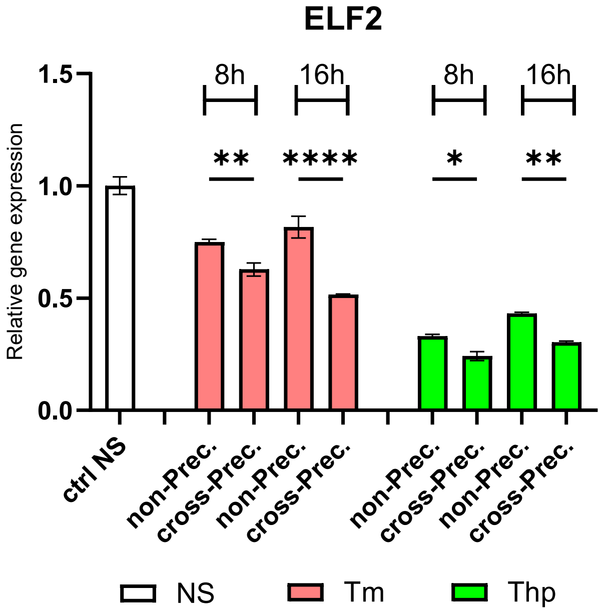


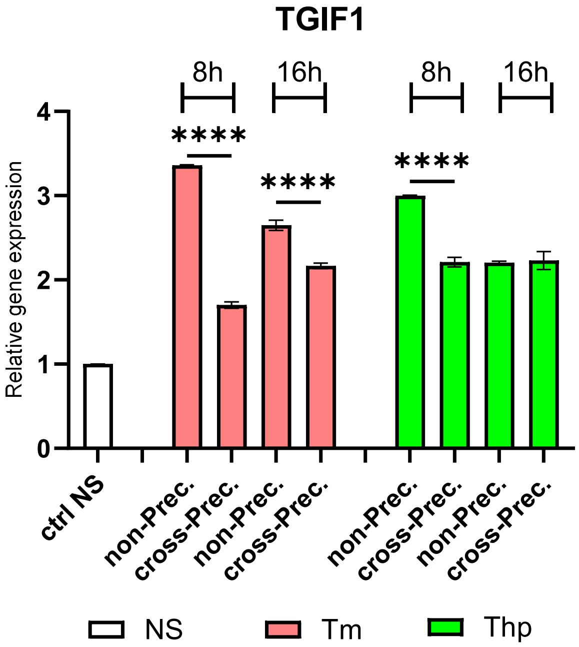


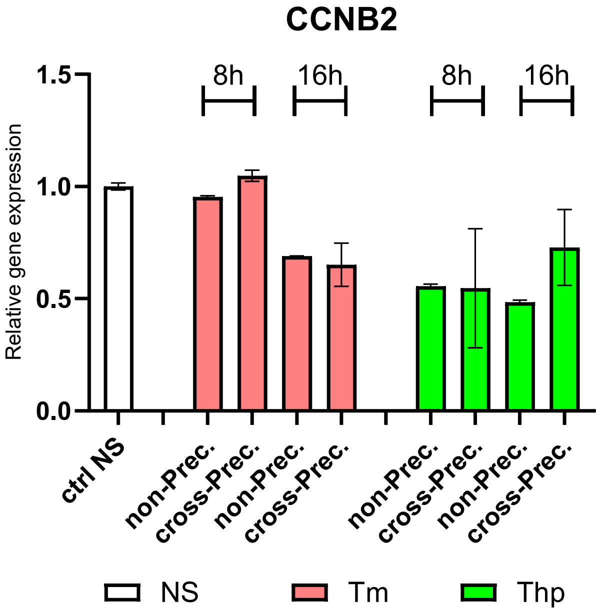


2nd biological experiment

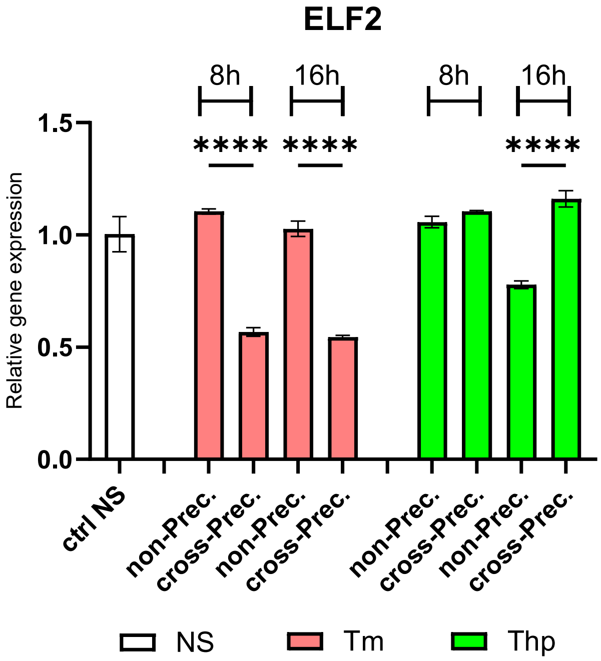


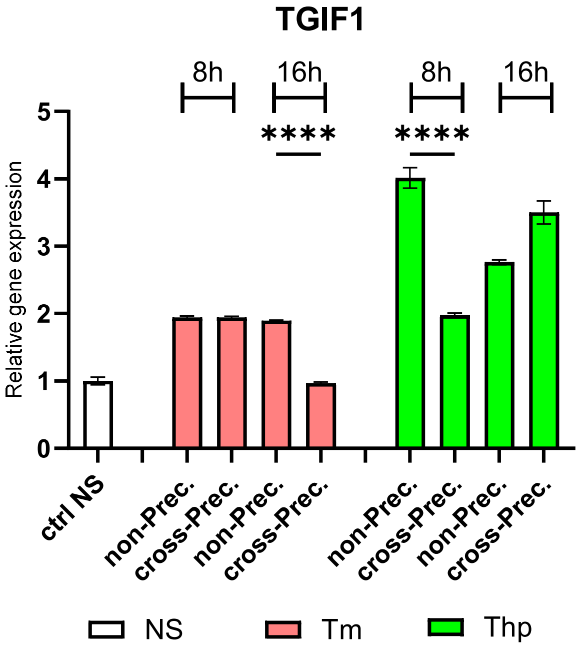


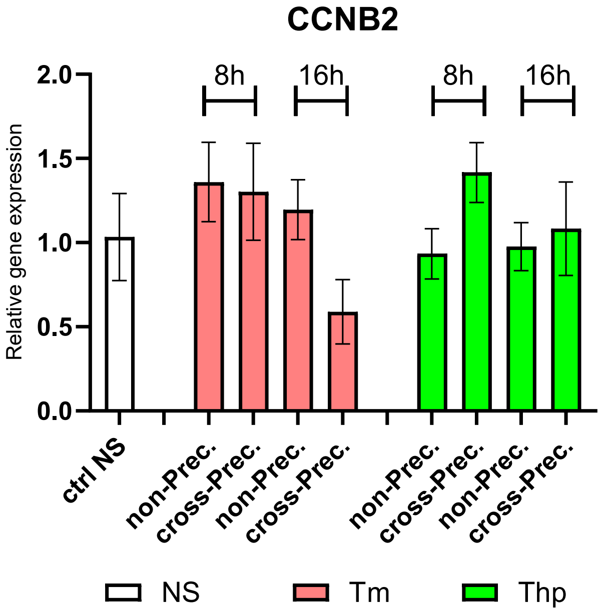

1st biological experiment

2nd biological experiment

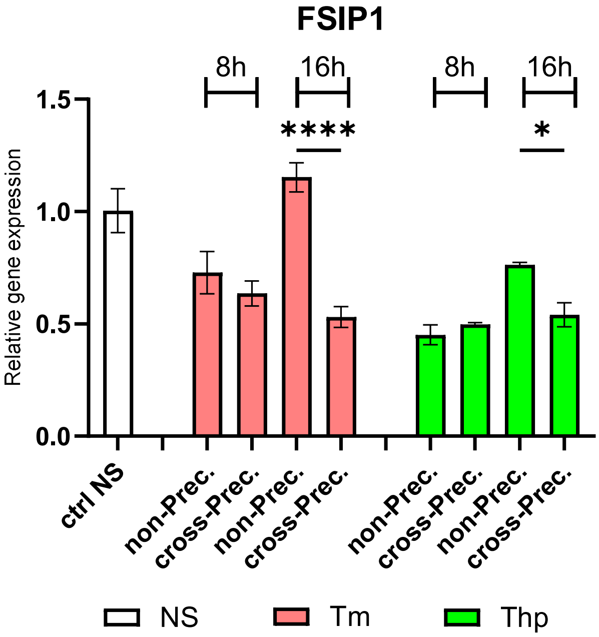


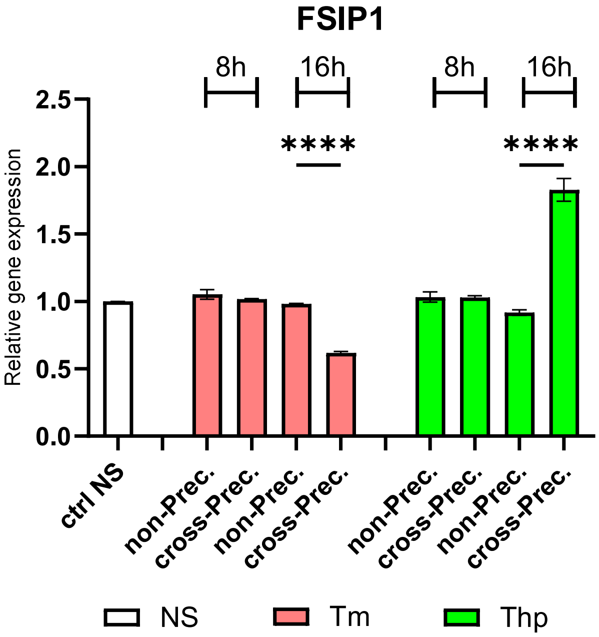


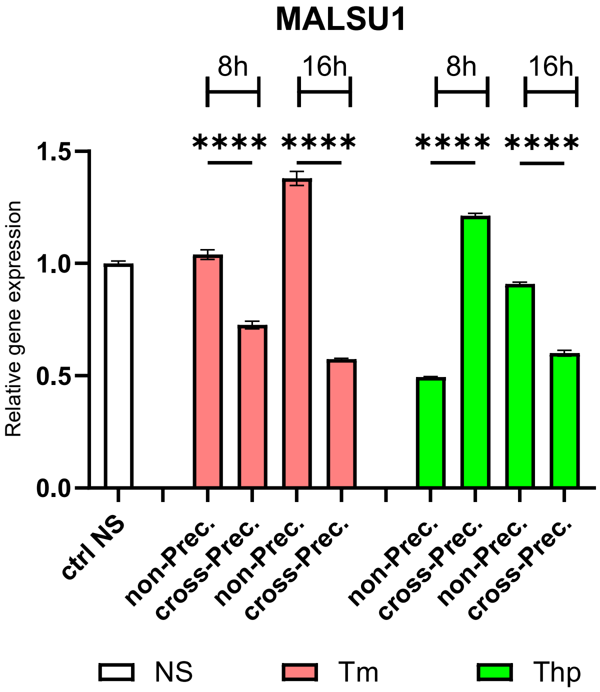


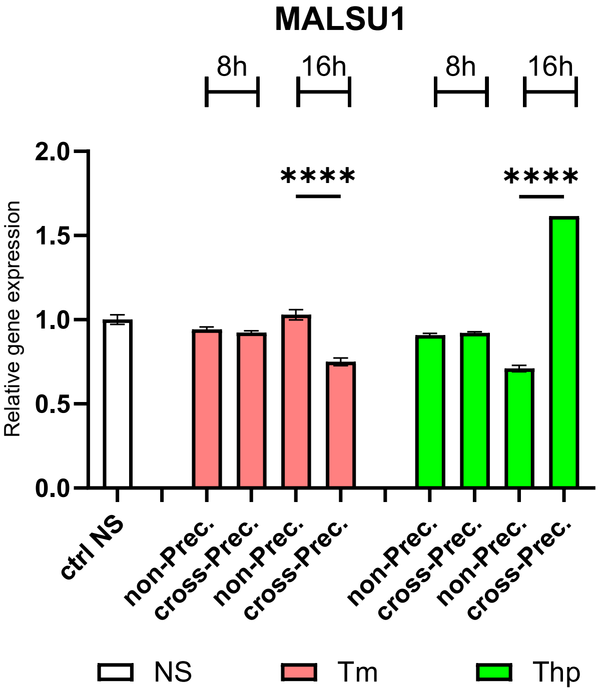


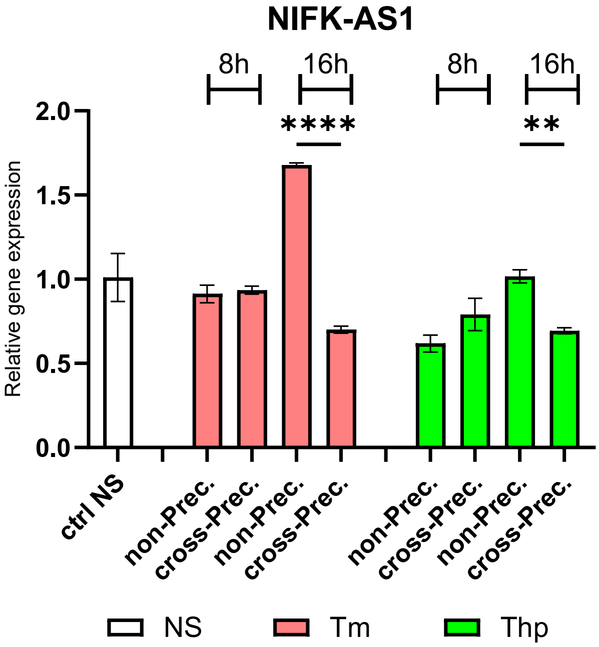


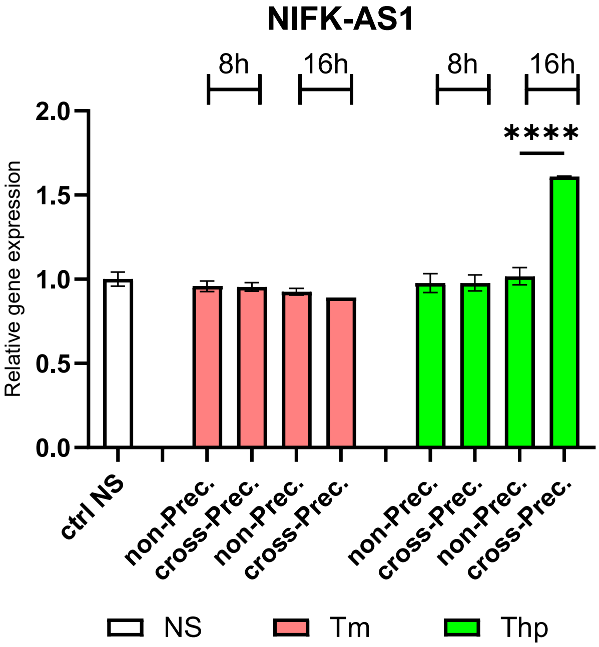

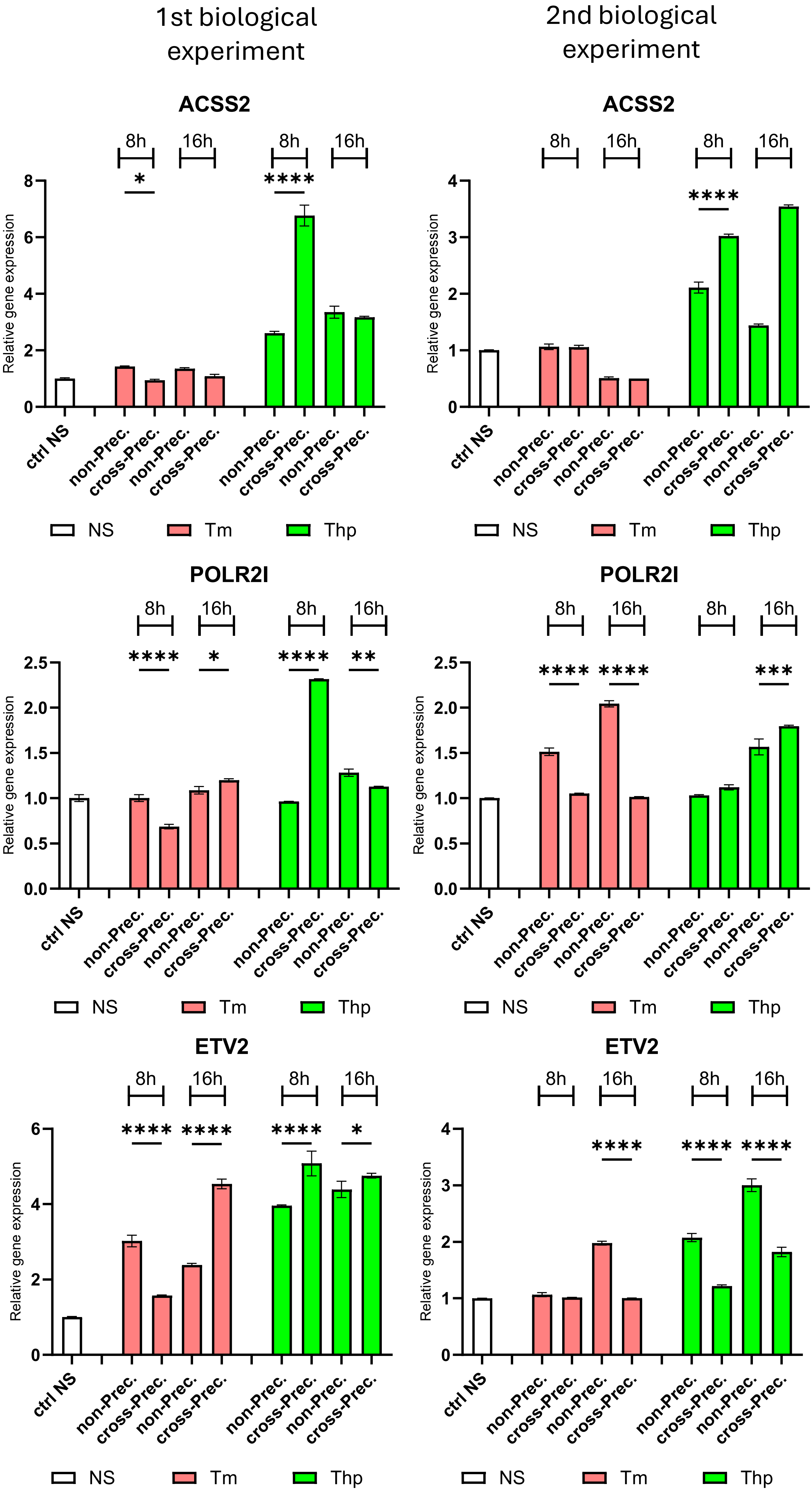


1st biological experiment
2nd biological experiment

ACSS2
8h
16h
8h
16h
*
****
Relative gene expression
8
6
4
2
0
ctrl NS
non-Prec.
cross-Prec.
non-Prec.
cross-Prec.
non-Prec.
cross-Prec.
non-Prec.
cross-Prec.
NS
Tm
Thp

ACSS2
8h
16h
8h
16h
****
Relative gene expression
4
3
2
1
0
ctrl NS
non-Prec.
cross-Prec.
non-Prec.
cross-Prec.
non-Prec.
cross-Prec.
non-Prec.
cross-Prec.
NS
Tm
Thp

POLR2I
8h
16h
8h
16h
****
*
****
**
Relative gene expression
2.5
2.0
1.5
1.0
0.5
0.0
ctrl NS
non-Prec.
cross-Prec.
non-Prec.
cross-Prec.
non-Prec.
cross-Prec.
non-Prec.
cross-Prec.
NS
Tm
Thp

POLR2I
8h
16h
8h
16h
****
****
***
Relative gene expression
2.5
2.0
1.5
1.0
0.5
0.0
ctrl NS
non-Prec.
cross-Prec.
non-Prec.
cross-Prec.
non-Prec.
cross-Prec.
non-Prec.
cross-Prec.
NS
Tm
Thp

ETV2
8h
16h
8h
16h
****
****
****
*
Relative gene expression
6
4
2
0
ctrl NS
non-Prec.
cross-Prec.
non-Prec.
cross-Prec.
non-Prec.
cross-Prec.
non-Prec.
cross-Prec.
NS
Tm
Thp

ETV2
8h
16h
8h
16h
****
****
****
Relative gene expression
4
3
2
1
0
ctrl NS
non-Prec.
cross-Prec.
non-Prec.
cross-Prec.
non-Prec.
cross-Prec.
non-Prec.
cross-Prec.
NS
Tm
Thp

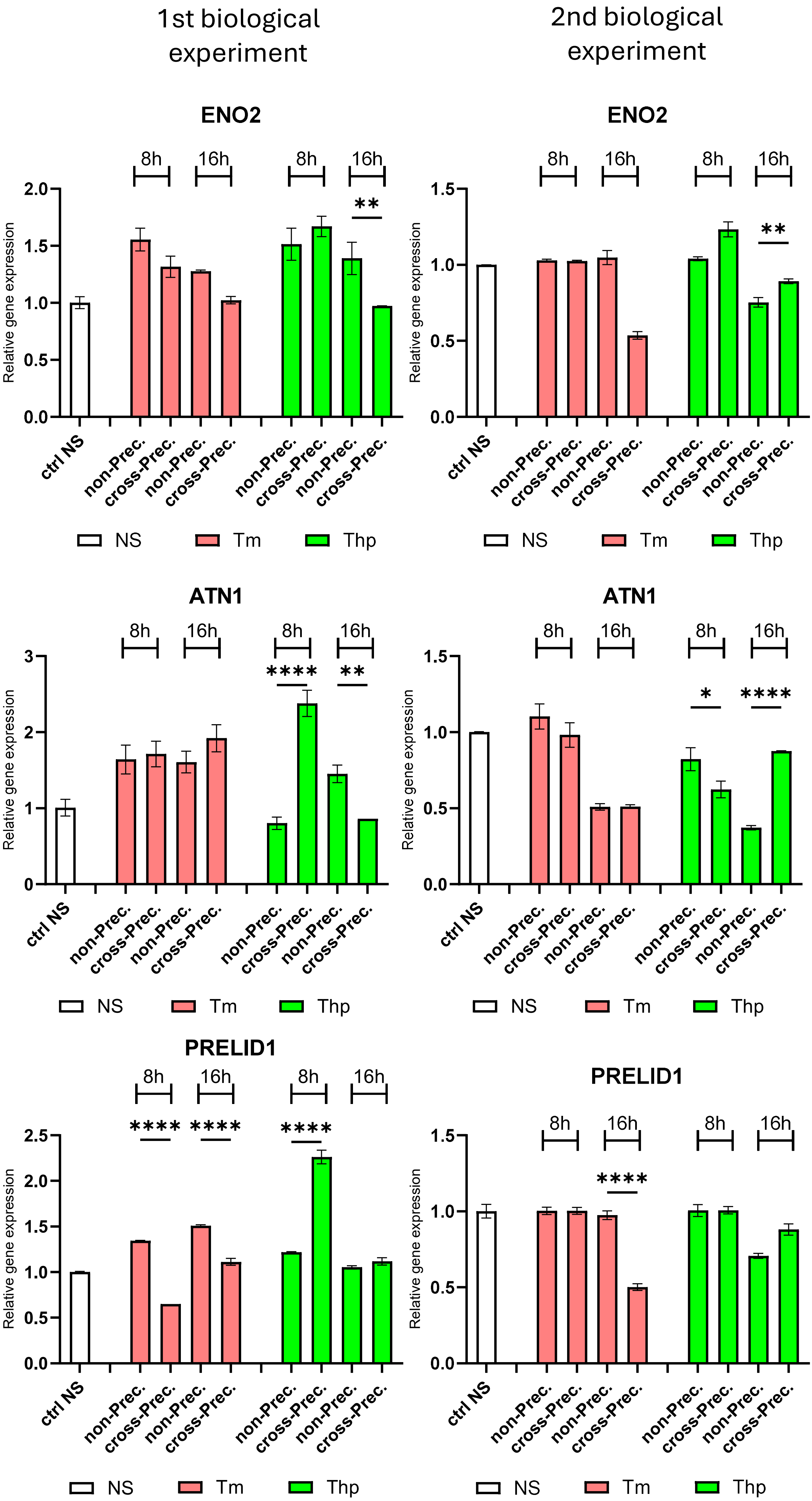

1st biological experiment
2nd biological experiment

ENO2
8h
16h
8h
16h
**
Relative gene expression
2.0
1.5
1.0
0.5
0.0
ctrl NS
non-Prec.
cross-Prec.
non-Prec.
cross-Prec.
non-Prec.
cross-Prec.
non-Prec.
cross-Prec.
NS
Tm
Thp

ENO2
8h
16h
8h
16h
**
Relative gene expression
1.5
1.0
0.5
0.0
ctrl NS
non-Prec.
cross-Prec.
non-Prec.
cross-Prec.
non-Prec.
cross-Prec.
non-Prec.
cross-Prec.
NS
Tm
Thp

ATN1
8h
16h
8h
16h
****
**
Relative gene expression
3
2
1
0
ctrl NS
non-Prec.
cross-Prec.
non-Prec.
cross-Prec.
non-Prec.
cross-Prec.
non-Prec.
cross-Prec.
NS
Tm
Thp

ATN1
8h
16h
8h
16h
*
****
Relative gene expression
1.5
1.0
0.5
0.0
ctrl NS
non-Prec.
cross-Prec.
non-Prec.
cross-Prec.
non-Prec.
cross-Prec.
non-Prec.
cross-Prec.
NS
Tm
Thp

PRELID1
8h
16h
8h
16h
****
****
****
Relative gene expression
2.5
2.0
1.5
1.0
0.5
0.0
ctrl NS
non-Prec.
cross-Prec.
non-Prec.
cross-Prec.
non-Prec.
cross-Prec.
non-Prec.
cross-Prec.
NS
Tm
Thp

PRELID1
8h
16h
8h
16h
****
Relative gene expression
1.5
1.0
0.5
0.0
ctrl NS
non-Prec.
cross-Prec.
non-Prec.
cross-Prec.
non-Prec.
cross-Prec.
non-Prec.
cross-Prec.
NS
Tm
Thp

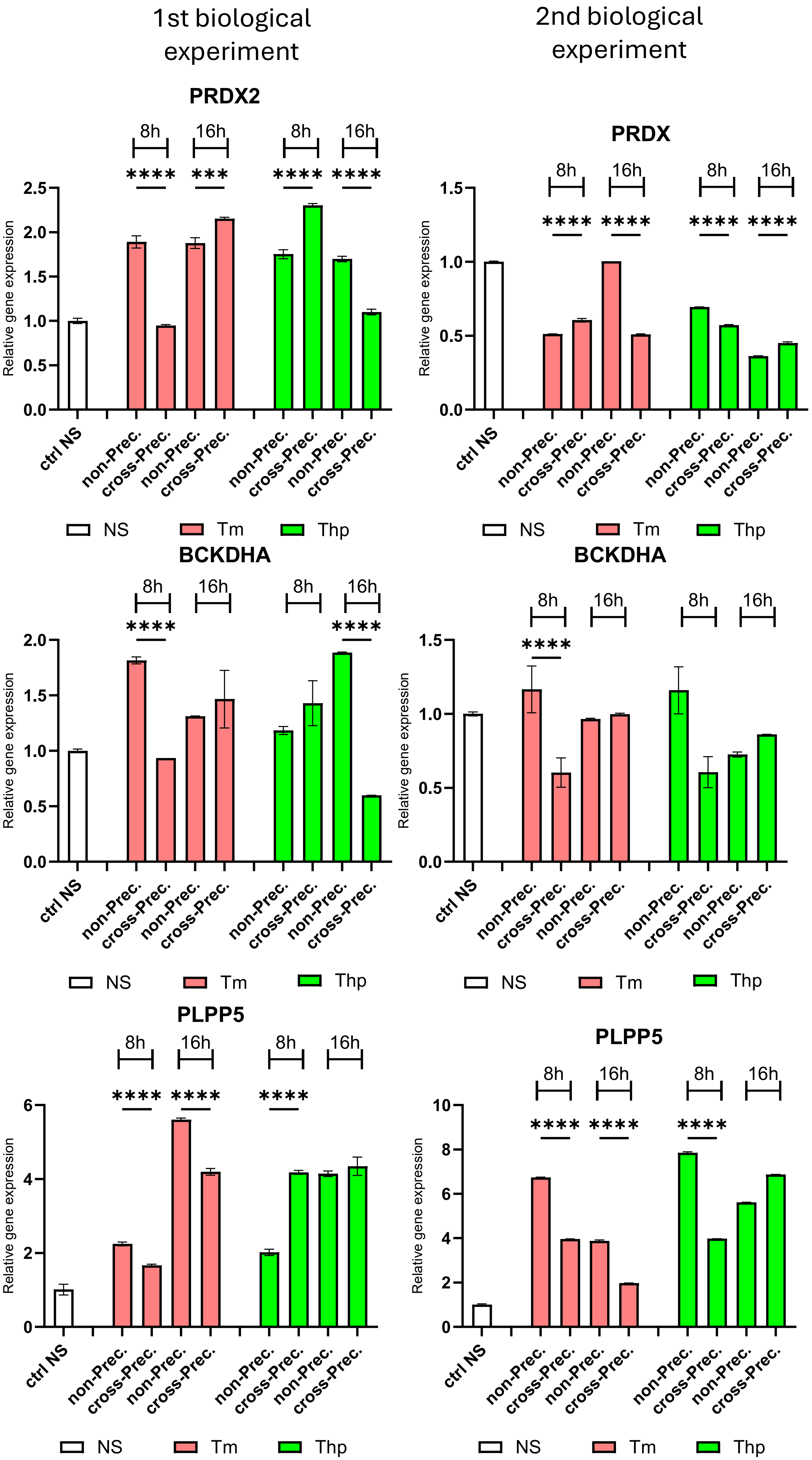


1st biological experiment
2nd biological experiment

PRDX2
8h
16h
8h
16h
****
***
****
****
Relative gene expression
2.5
2.0
1.5
1.0
0.5
0.0
ctrl NS
non-Prec.
cross-Prec.
non-Prec.
cross-Prec.
non-Prec.
cross-Prec.
non-Prec.
cross-Prec.
NS
Tm
Thp

PRDX
8h
16h
8h
16h
****
****
****
****
Relative gene expression
1.5
1.0
0.5
0.0
ctrl NS
non-Prec.
cross-Prec.
non-Prec.
cross-Prec.
non-Prec.
cross-Prec.
non-Prec.
cross-Prec.
NS
Tm
Thp

BCKDHA
8h
16h
8h
16h
****
****
Relative gene expression
2.0
1.5
1.0
0.5
0.0
ctrl NS
non-Prec.
cross-Prec.
non-Prec.
cross-Prec.
non-Prec.
cross-Prec.
non-Prec.
cross-Prec.
NS
Tm
Thp

BCKDHA
8h
16h
8h
16h
****
Relative gene expression
1.5
1.0
0.5
0.0
ctrl NS
non-Prec.
cross-Prec.
non-Prec.
cross-Prec.
non-Prec.
cross-Prec.
non-Prec.
cross-Prec.
NS
Tm
Thp

PLPP5
8h
16h
8h
16h
****
****
****
Relative gene expression
6
4
2
0
ctrl NS
non-Prec.
cross-Prec.
non-Prec.
cross-Prec.
non-Prec.
cross-Prec.
non-Prec.
cross-Prec.
NS
Tm
Thp

PLPP5
8h
16h
8h
16h
****
****
****
Relative gene expression
10
8
6
4
2
0
ctrl NS
non-Prec.
cross-Prec.
non-Prec.
cross-Prec.
non-Prec.
cross-Prec.
non-Prec.
cross-Prec.
NS
Tm
Thp

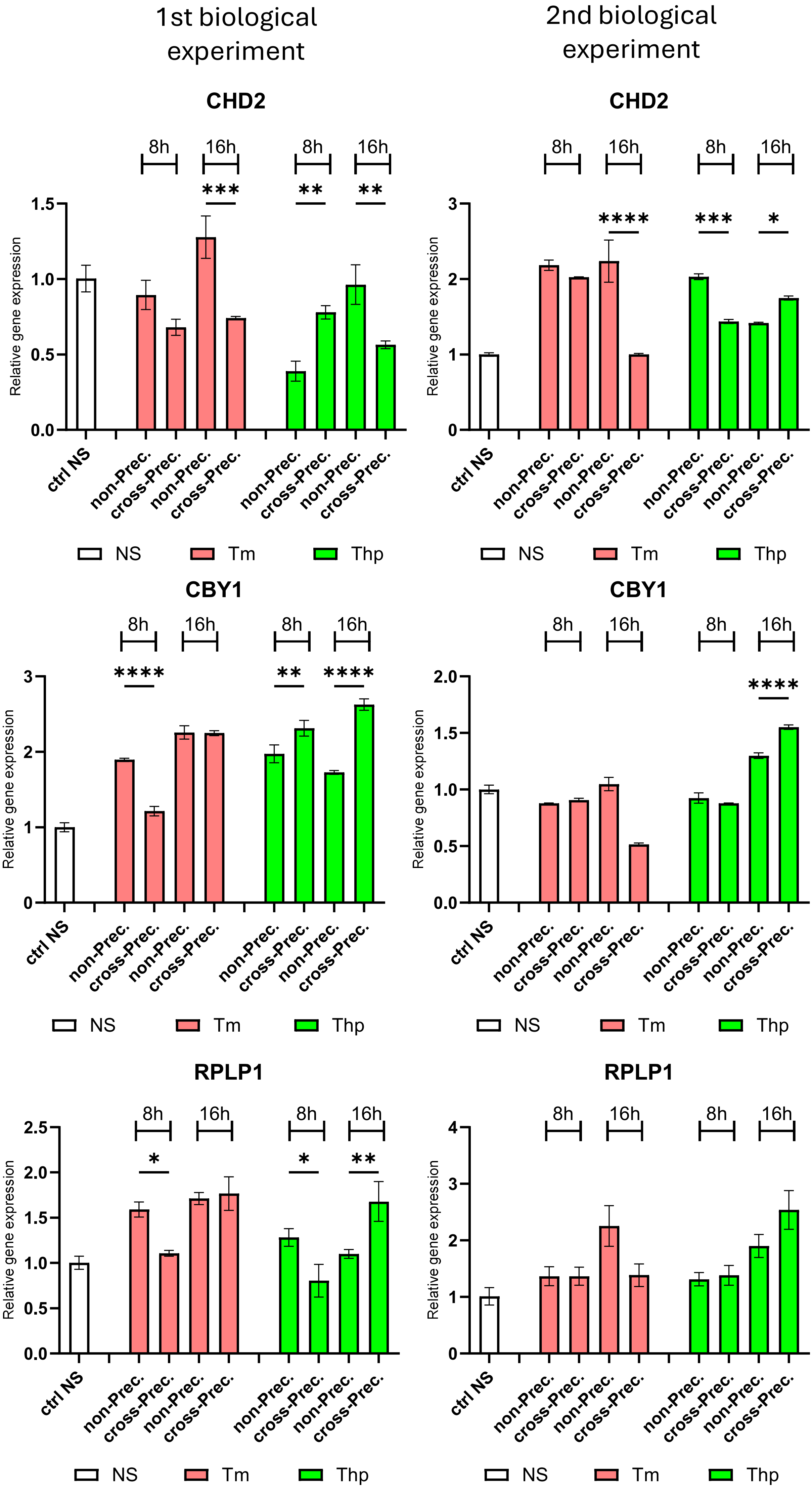

1st biological experiment
2nd biological experiment

CHD2
8h
16h
8h
16h
***
**
**
Relative gene expression
1.5
1.0
0.5
0.0
ctrl NS
non-Prec.
cross-Prec.
non-Prec.
cross-Prec.
non-Prec.
cross-Prec.
non-Prec.
cross-Prec.
NS
Tm
Thp

CHD2
8h
16h
8h
16h
****
***
*
Relative gene expression
3
2
1
0
ctrl NS
non-Prec.
cross-Prec.
non-Prec.
cross-Prec.
non-Prec.
cross-Prec.
non-Prec.
cross-Prec.
NS
Tm
Thp

CBY1
8h
16h
8h
16h
****
**
****
Relative gene expression
3
2
1
0
ctrl NS
non-Prec.
cross-Prec.
non-Prec.
cross-Prec.
non-Prec.
cross-Prec.
non-Prec.
cross-Prec.
NS
Tm
Thp

CBY1
8h
16h
8h
16h
****
Relative gene expression
2.0
1.5
1.0
0.5
0.0
ctrl NS
non-Prec.
cross-Prec.
non-Prec.
cross-Prec.
non-Prec.
cross-Prec.
non-Prec.
cross-Prec.
NS
Tm
Thp

RPLP1
8h
16h
8h
16h
*
*
**
Relative gene expression
2.5
2.0
1.5
1.0
0.5
0.0
ctrl NS
non-Prec.
cross-Prec.
non-Prec.
cross-Prec.
non-Prec.
cross-Prec.
non-Prec.
cross-Prec.
NS
Tm
Thp

RPLP1
8h
16h
8h
16h
Relative gene expression
4
3
2
1
0
ctrl NS
non-Prec.
cross-Prec.
non-Prec.
cross-Prec.
non-Prec.
cross-Prec.
non-Prec.
cross-Prec.
NS
Tm
Thp

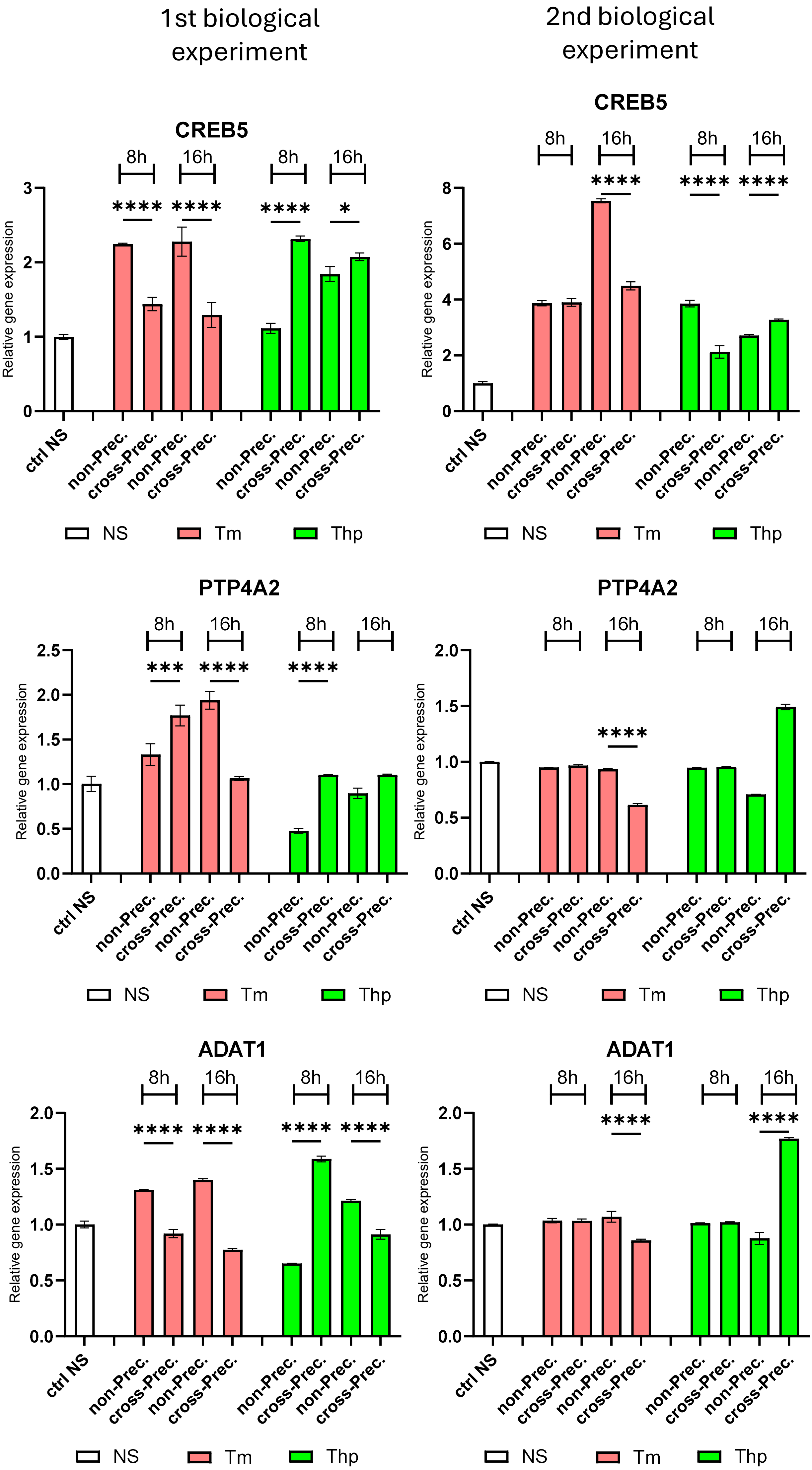


1st biological experiment
2nd biological experiment

CREB5
8h
16h
8h
16h
****
****
****
*
Relative gene expression
3
2
1
0
ctrl NS
non-Prec.
cross-Prec.
non-Prec.
cross-Prec.
non-Prec.
cross-Prec.
non-Prec.
cross-Prec.
NS
Tm
Thp

CREB5
8h
16h
8h
16h
****
****
****
Relative gene expression
8
6
4
2
0
ctrl NS
non-Prec.
cross-Prec.
non-Prec.
cross-Prec.
non-Prec.
cross-Prec.
non-Prec.
cross-Prec.
NS
Tm
Thp

PTP4A2
8h
16h
8h
16h
***
****
****
Relative gene expression
2.5
2.0
1.5
1.0
0.5
0.0
ctrl NS
non-Prec.
cross-Prec.
non-Prec.
cross-Prec.
non-Prec.
cross-Prec.
non-Prec.
cross-Prec.
NS
Tm
Thp

PTP4A2
8h
16h
8h
16h
****
Relative gene expression
2.0
1.5
1.0
0.5
0.0
ctrl NS
non-Prec.
cross-Prec.
non-Prec.
cross-Prec.
non-Prec.
cross-Prec.
non-Prec.
cross-Prec.
NS
Tm
Thp

ADAT1
8h
16h
8h
16h
****
****
****
****
Relative gene expression
2.0
1.5
1.0
0.5
0.0
ctrl NS
non-Prec.
cross-Prec.
non-Prec.
cross-Prec.
non-Prec.
cross-Prec.
non-Prec.
cross-Prec.
NS
Tm
Thp

ADAT1
8h
16h
8h
16h
****
****
Relative gene expression
2.0
1.5
1.0
0.5
0.0
ctrl NS
non-Prec.
cross-Prec.
non-Prec.
cross-Prec.
non-Prec.
cross-Prec.
non-Prec.
cross-Prec.
NS
Tm
Thp

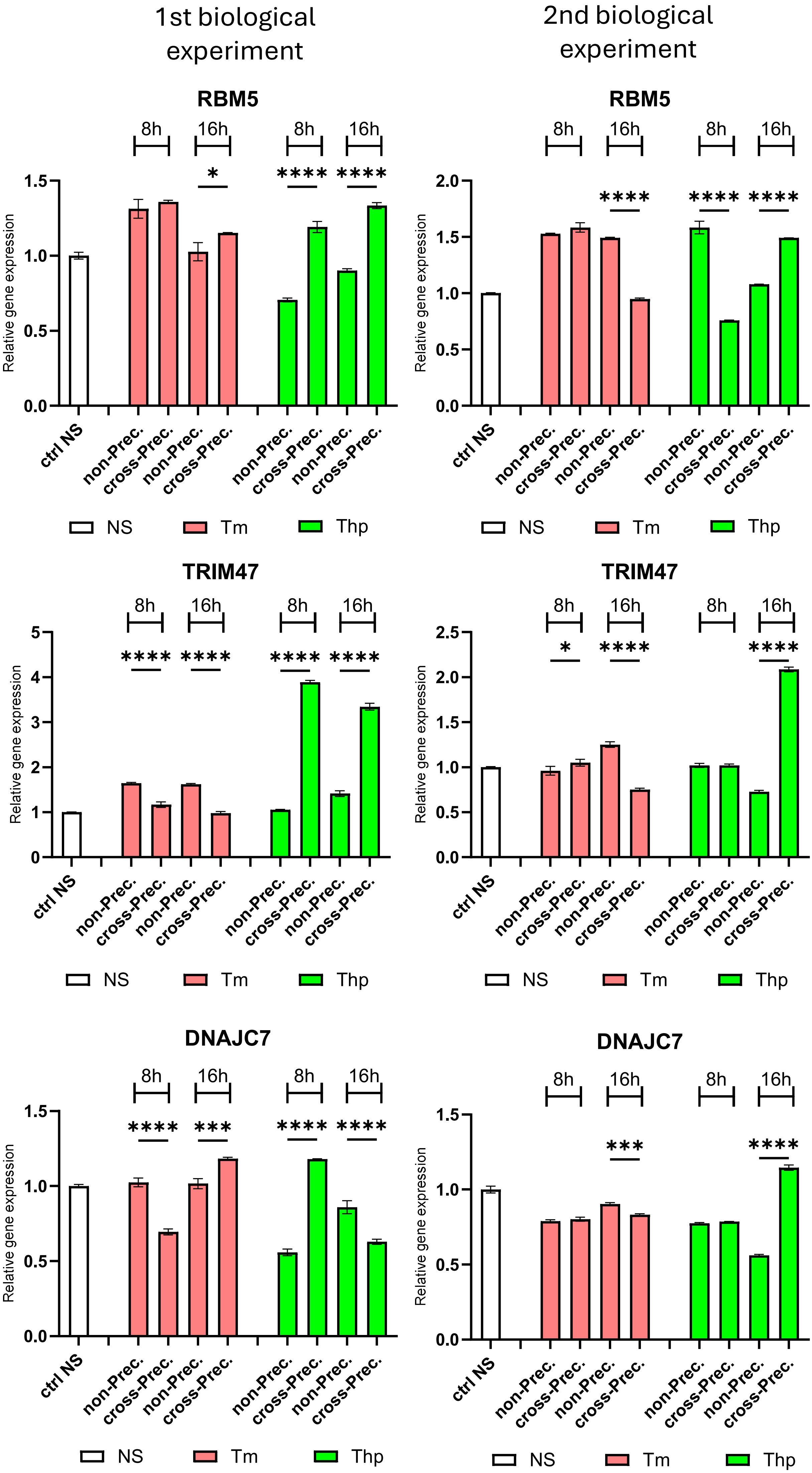

1st biological experiment
2nd biological experiment

RBM5
8h
16h
8h
16h
*
****
****
Relative gene expression
1.5
1.0
0.5
0.0
ctrl NS
non-Prec.
cross-Prec.
non-Prec.
cross-Prec.
non-Prec.
cross-Prec.
non-Prec.
cross-Prec.
NS
Tm
Thp

RBM5
8h
16h
8h
16h
****
****
****
Relative gene expression
2.0
1.5
1.0
0.5
0.0
ctrl NS
non-Prec.
cross-Prec.
non-Prec.
cross-Prec.
non-Prec.
cross-Prec.
non-Prec.
cross-Prec.
NS
Tm
Thp

TRIM47
8h
16h
8h
16h
****
****
****
****
Relative gene expression
5
4
3
2
1
0
ctrl NS
non-Prec.
cross-Prec.
non-Prec.
cross-Prec.
non-Prec.
cross-Prec.
non-Prec.
cross-Prec.
NS
Tm
Thp

TRIM47
8h
16h
8h
16h
*
****
****
Relative gene expression
2.5
2.0
1.5
1.0
0.5
0.0
ctrl NS
non-Prec.
cross-Prec.
non-Prec.
cross-Prec.
non-Prec.
cross-Prec.
non-Prec.
cross-Prec.
NS
Tm
Thp

DNAJC7
8h
16h
8h
16h
****
***
****
****
Relative gene expression
1.5
1.0
0.5
0.0
ctrl NS
non-Prec.
cross-Prec.
non-Prec.
cross-Prec.
non-Prec.
cross-Prec.
non-Prec.
cross-Prec.
NS
Tm
Thp

DNAJC7
8h
16h
8h
16h
***
****
Relative gene expression
1.5
1.0
0.5
0.0
ctrl NS
non-Prec.
cross-Prec.
non-Prec.
cross-Prec.
non-Prec.
cross-Prec.
non-Prec.
cross-Prec.
NS
Tm
Thp

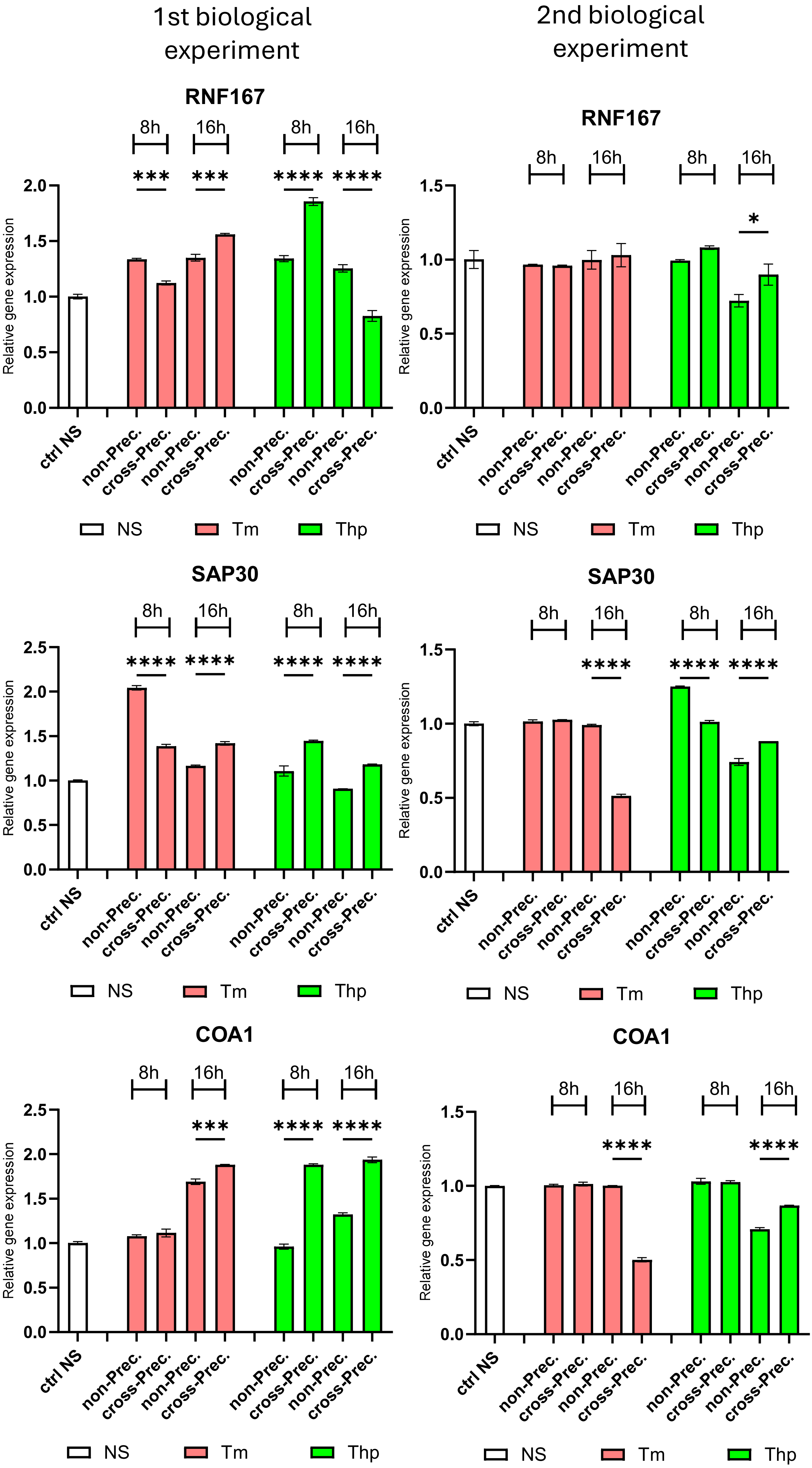

1st biological experiment
RNF167
8h
16h
8h
16h
***
***
****
****
Relative gene expression
2.0
1.5
1.0
0.5
0.0
ctrl NS
non-Prec.
cross-Prec.
non-Prec.
cross-Prec.
non-Prec.
cross-Prec.
non-Prec.
cross-Prec.
NS
Tm
Thp
SAP30
8h
16h
8h
16h
****
****
****
****
Relative gene expression
2.5
2.0
1.5
1.0
0.5
0.0
ctrl NS
non-Prec.
cross-Prec.
non-Prec.
cross-Prec.
non-Prec.
cross-Prec.
non-Prec.
cross-Prec.
NS
Tm
Thp
COA1
8h
16h
8h
16h
***
****
****
Relative gene expression
2.5
2.0
1.5
1.0
0.5
0.0
ctrl NS
non-Prec.
cross-Prec.
non-Prec.
cross-Prec.
non-Prec.
cross-Prec.
non-Prec.
cross-Prec.
NS
Tm
Thp
2nd biological experiment
RNF167
8h
16h
8h
16h
*
Relative gene expression
1.5
1.0
0.5
0.0
ctrl NS
non-Prec.
cross-Prec.
non-Prec.
cross-Prec.
non-Prec.
cross-Prec.
non-Prec.
cross-Prec.
NS
Tm
Thp
SAP30
8h
16h
8h
16h
****
****
****
Relative gene expression
1.5
1.0
0.5
0.0
ctrl NS
non-Prec.
cross-Prec.
non-Prec.
cross-Prec.
non-Prec.
cross-Prec.
non-Prec.
cross-Prec.
NS
Tm
Thp
COA1
8h
16h
8h
16h
****
****
Relative gene expression
1.5
1.0
0.5
0.0
ctrl NS
non-Prec.
cross-Prec.
non-Prec.
cross-Prec.
non-Prec.
cross-Prec.
non-Prec.
cross-Prec.
NS
Tm
Thp

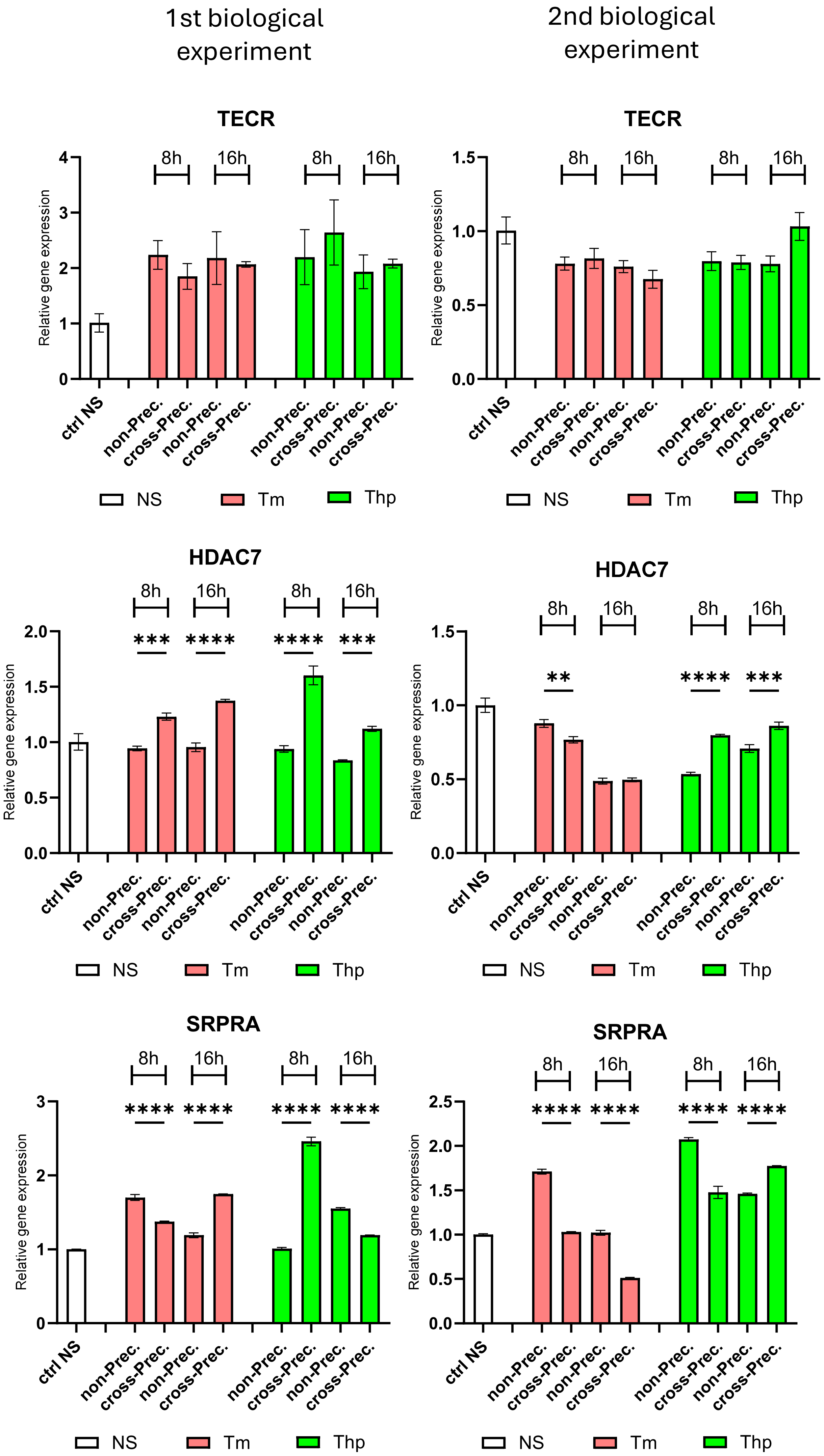

1st biological experiment
2nd biological experiment

TECR
Relative gene expression
0 1 2 3 4
8h
16h
8h
16h
ctrl NS
non-Prec.
cross-Prec.
non-Prec.
cross-Prec.
non-Prec.
cross-Prec.
non-Prec.
cross-Prec.
NS
Tm
Thp

TECR
Relative gene expression
0.0 0.5 1.0 1.5
8h
16h
8h
16h
ctrl NS
non-Prec.
cross-Prec.
non-Prec.
cross-Prec.
non-Prec.
cross-Prec.
non-Prec.
cross-Prec.
NS
Tm
Thp

HDAC7
Relative gene expression
0.0 0.5 1.0 1.5 2.0
8h
16h
8h
16h
***
****
****
***
ctrl NS
non-Prec.
cross-Prec.
non-Prec.
cross-Prec.
non-Prec.
cross-Prec.
non-Prec.
cross-Prec.
NS
Tm
Thp

HDAC7
Relative gene expression
0.0 0.5 1.0 1.5
8h
16h
8h
16h
**
****
***
ctrl NS
non-Prec.
cross-Prec.
non-Prec.
cross-Prec.
non-Prec.
cross-Prec.
non-Prec.
cross-Prec.
NS
Tm
Thp

SRPRA
Relative gene expression
0 1 2 3
8h
16h
8h
16h
****
****
****
****
ctrl NS
non-Prec.
cross-Prec.
non-Prec.
cross-Prec.
non-Prec.
cross-Prec.
non-Prec.
cross-Prec.
NS
Tm
Thp

SRPRA
Relative gene expression
0.0 0.5 1.0 1.5 2.0 2.5
8h
16h
8h
16h
****
****
****
****
ctrl NS
non-Prec.
cross-Prec.
non-Prec.
cross-Prec.
non-Prec.
cross-Prec.
non-Prec.
cross-Prec.
NS
Tm
Thp
