## Supplementary Figures, Data sets, Tables and Materials for "ER Stress Hormesis Is Associated with Adaptive Gene Expression Signatures That Persist Despite Resolution of Canonical UPR Signaling": Supplementary Figure 5.pdf

### 1st biological experiment

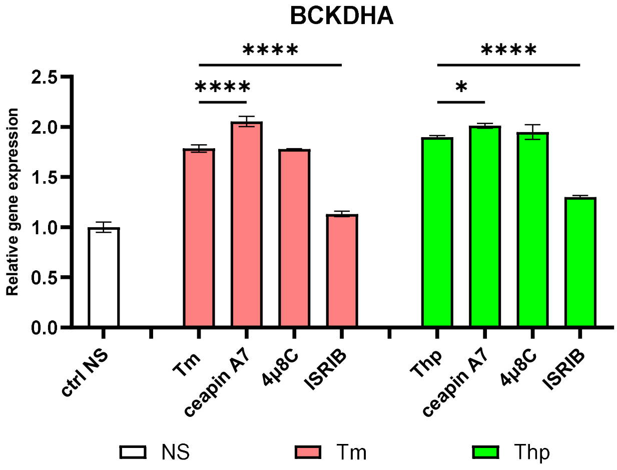


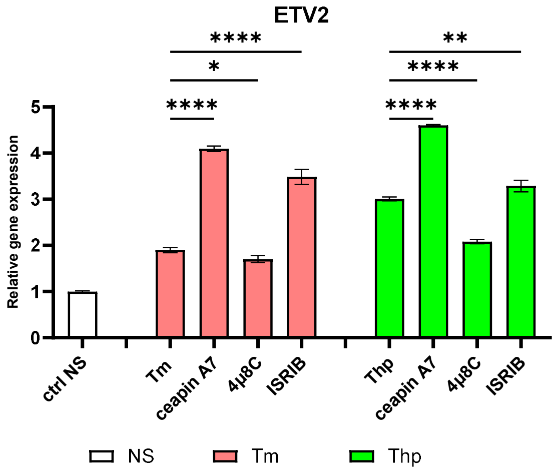


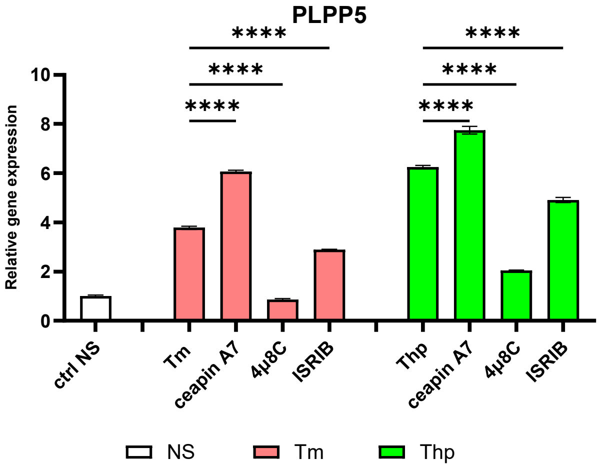


### 2nd biological experiment

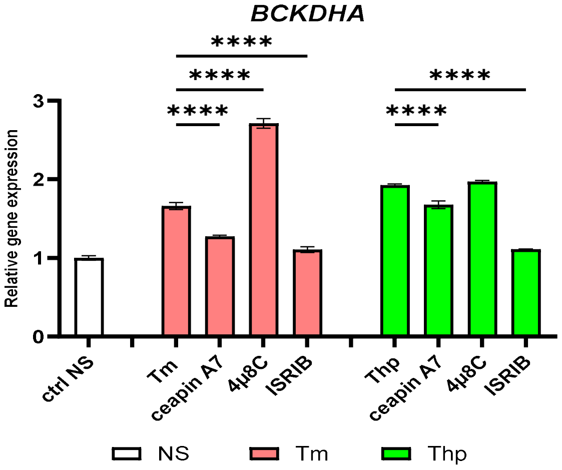


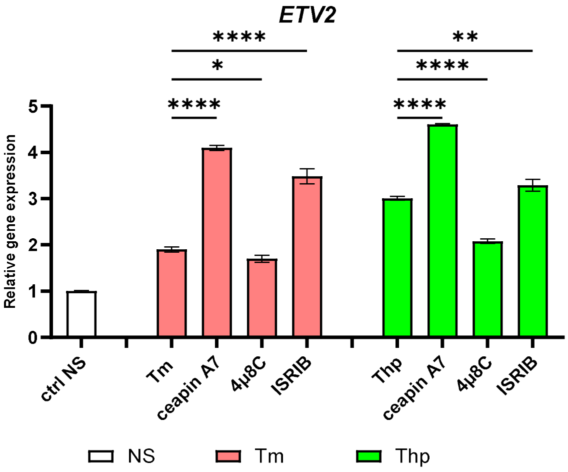


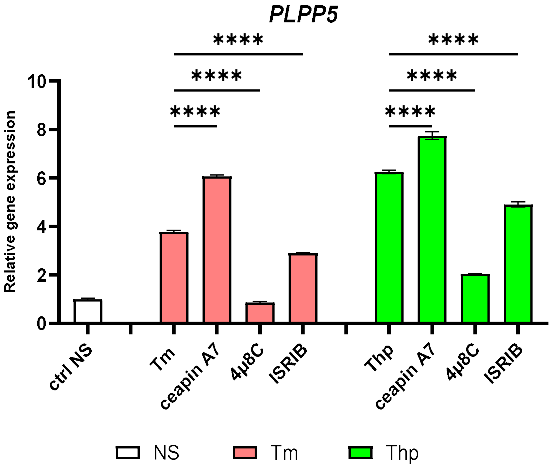

### 1st biological experiment

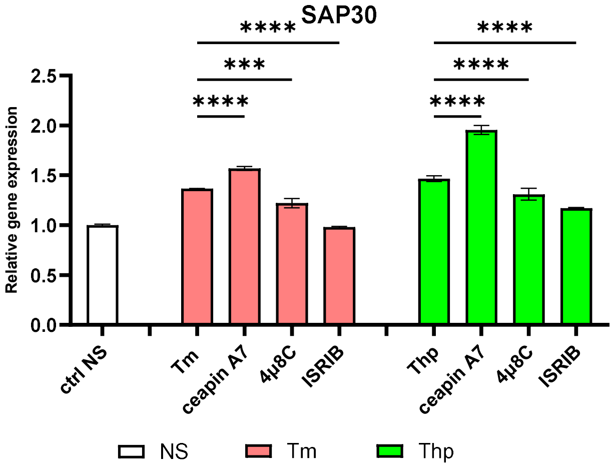


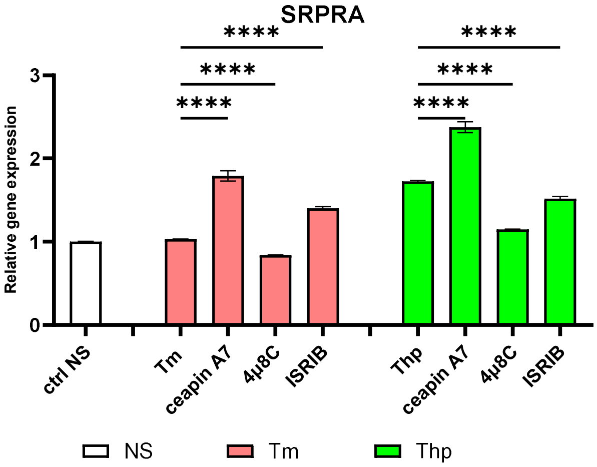


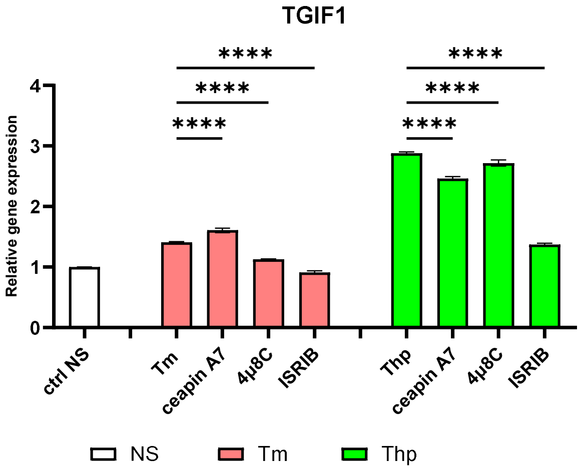


### 2nd biological experiment

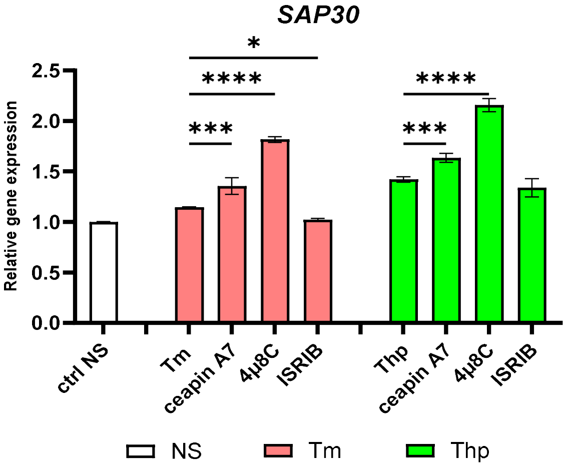


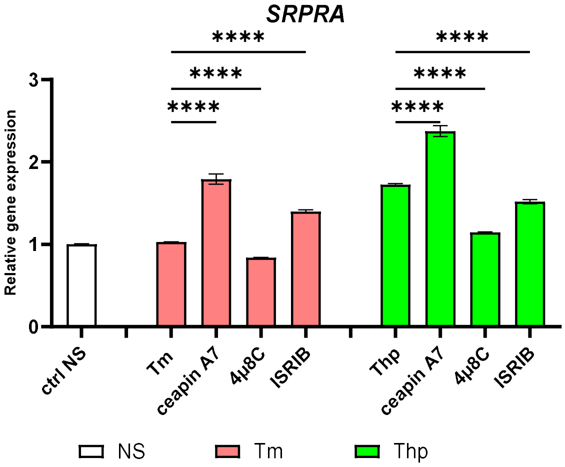


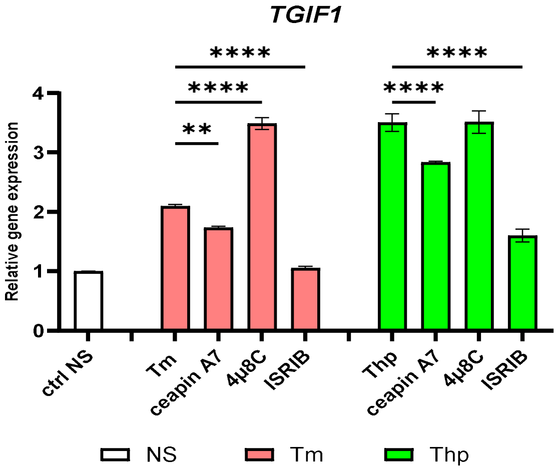

1st biological experiment

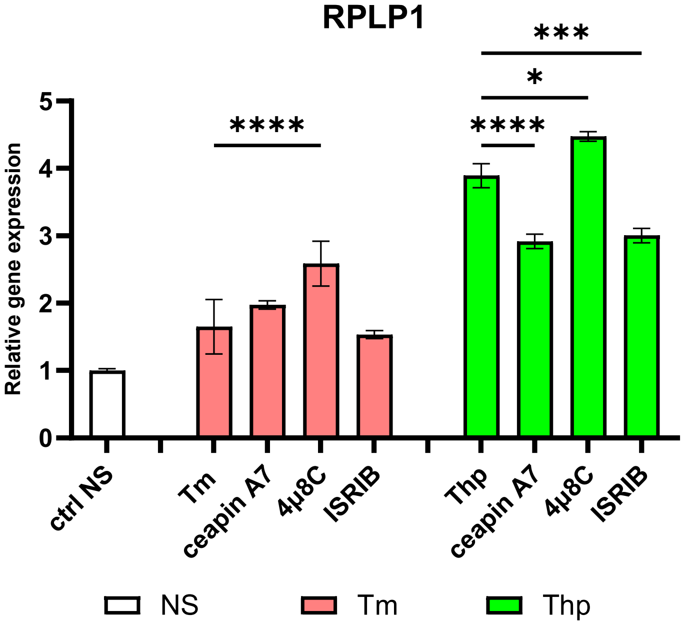



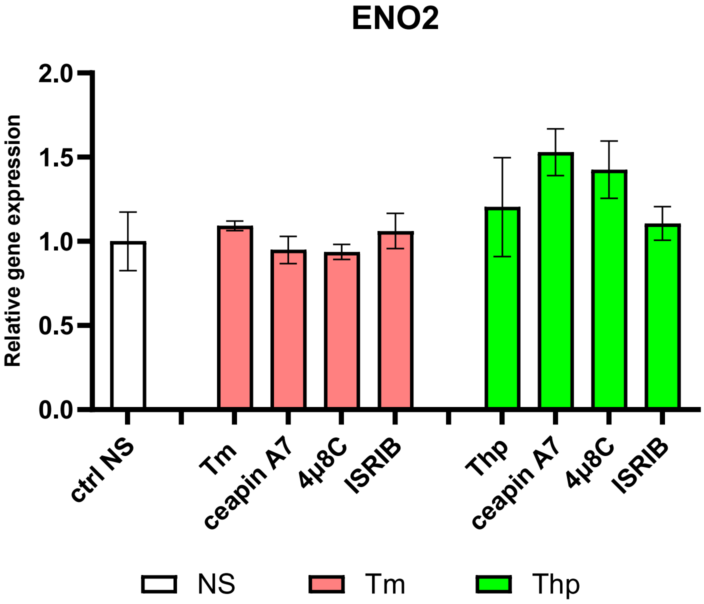



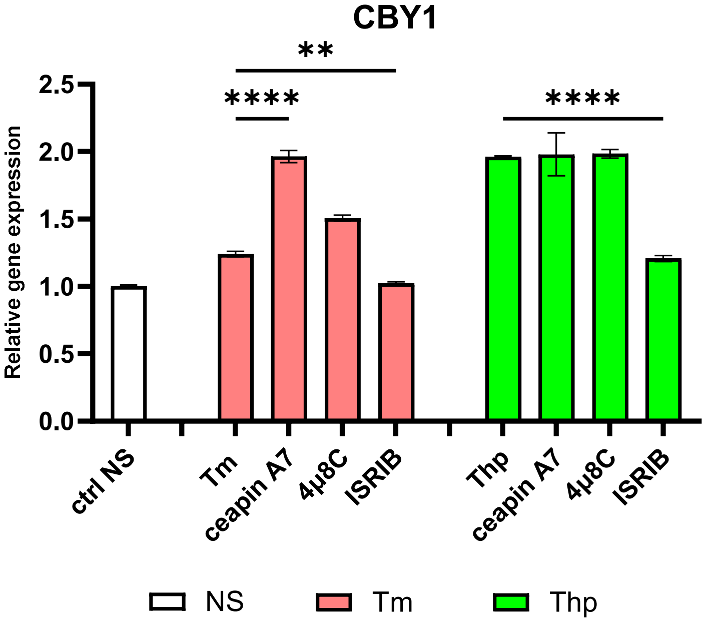

### 1st biological experiment

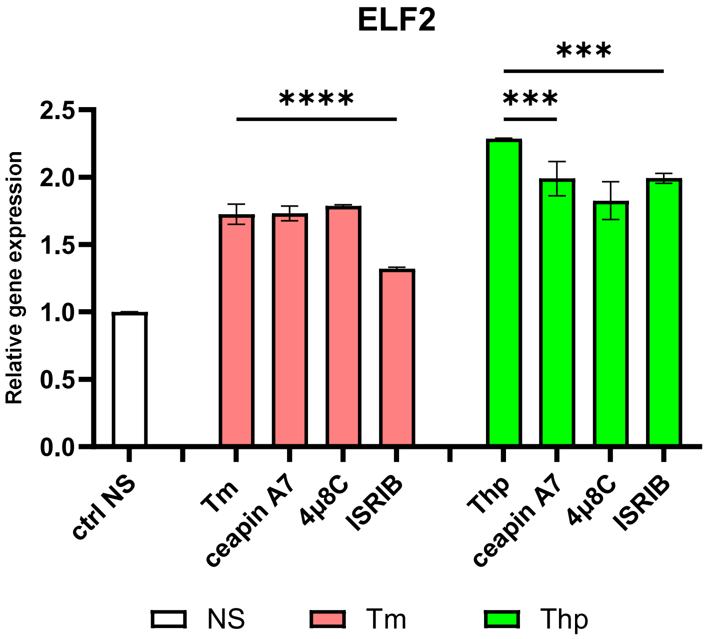



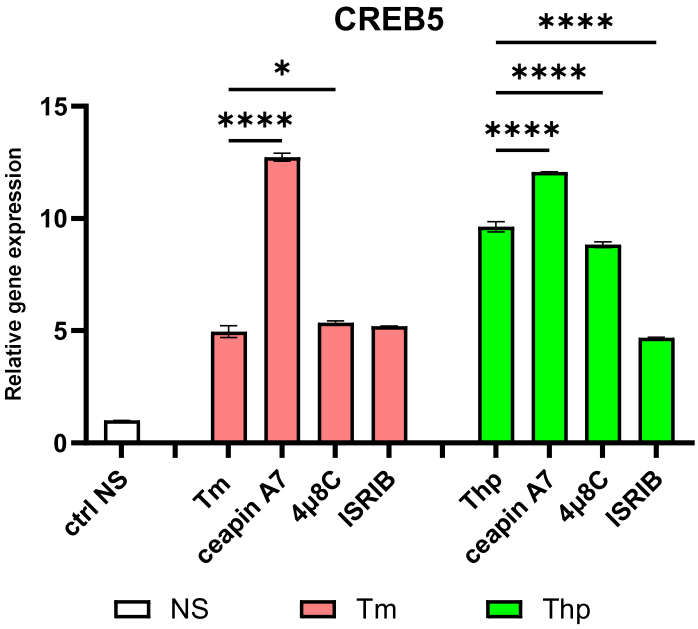



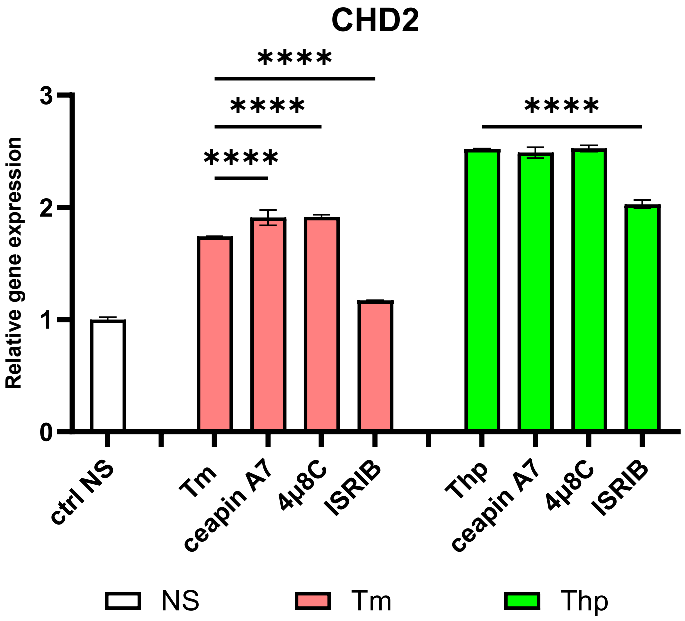
