## Supplementary Figures, Data sets, Tables and Materials for "ER Stress Hormesis Is Associated with Adaptive Gene Expression Signatures That Persist Despite Resolution of Canonical UPR Signaling": Supplementary Figure 7.pdf

1st biological experiment

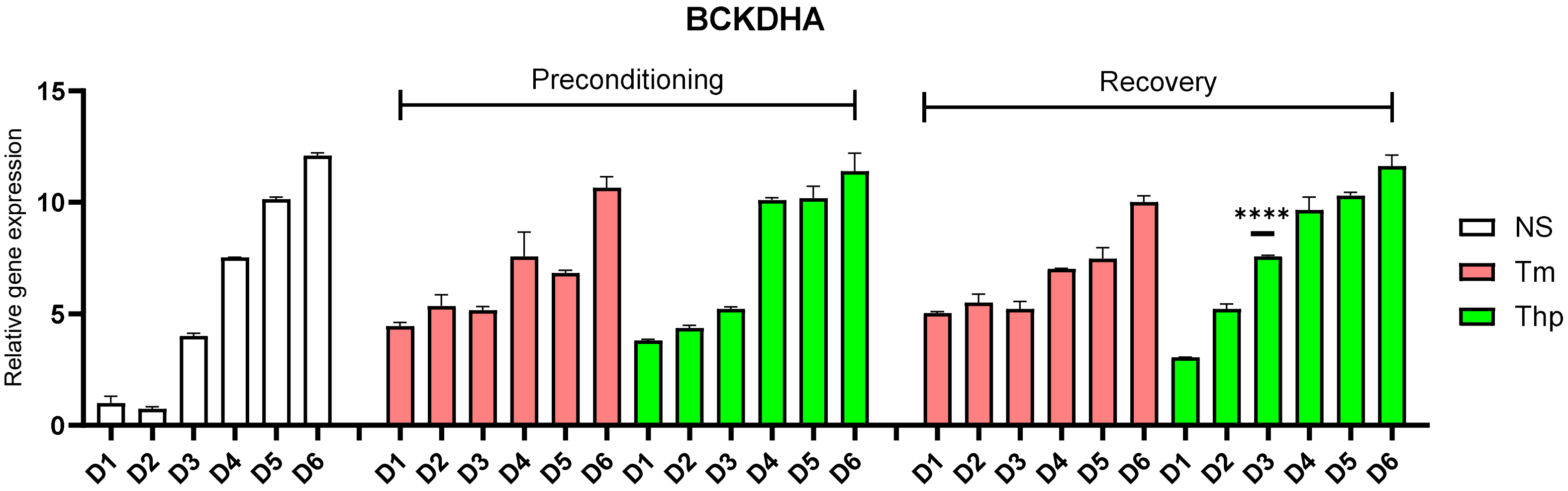


2nd biological experiment

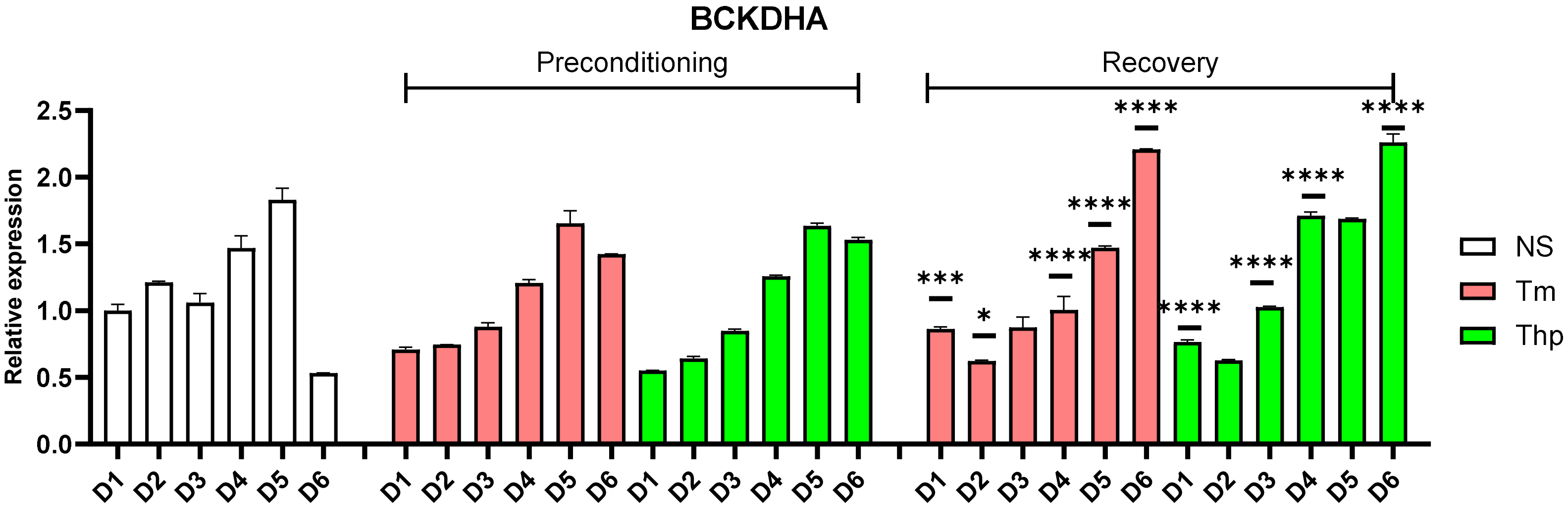

1st biological experiment

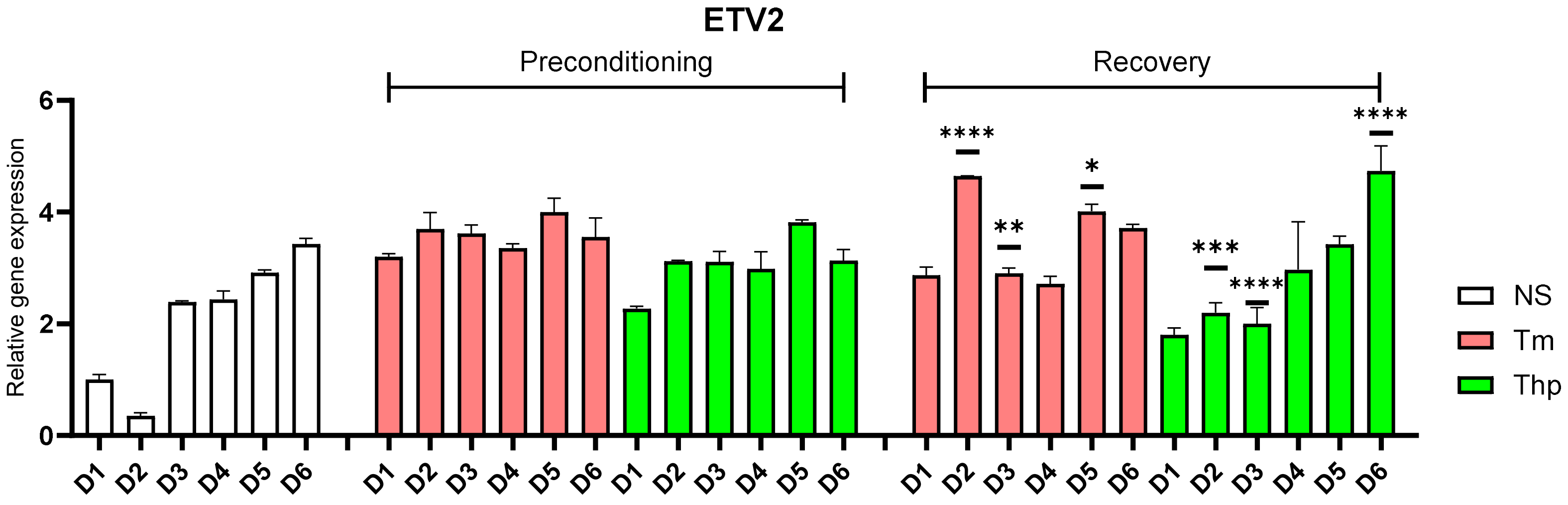


2nd biological experiment

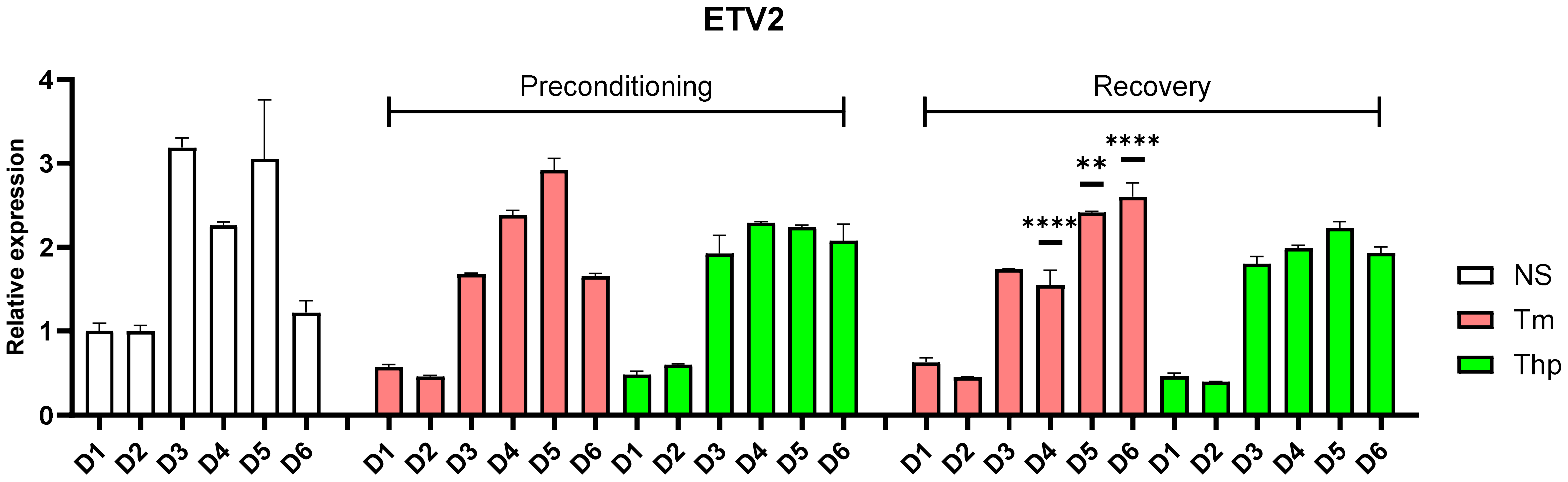

1st biological experiment

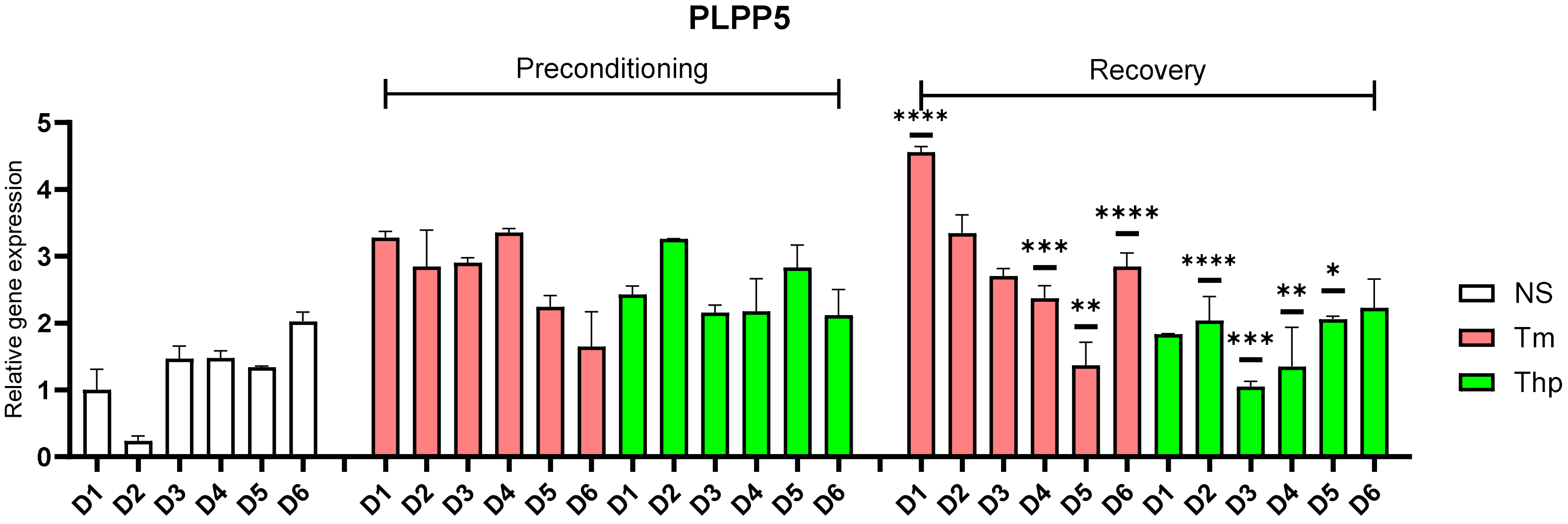


2nd biological experiment

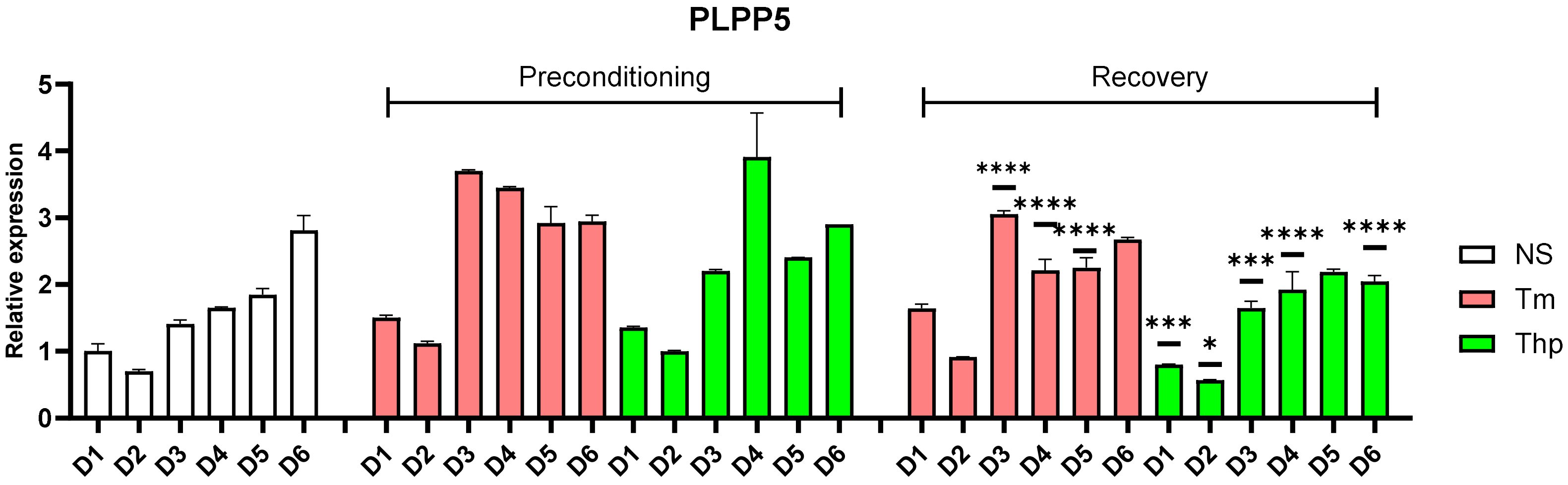

1st biological experiment

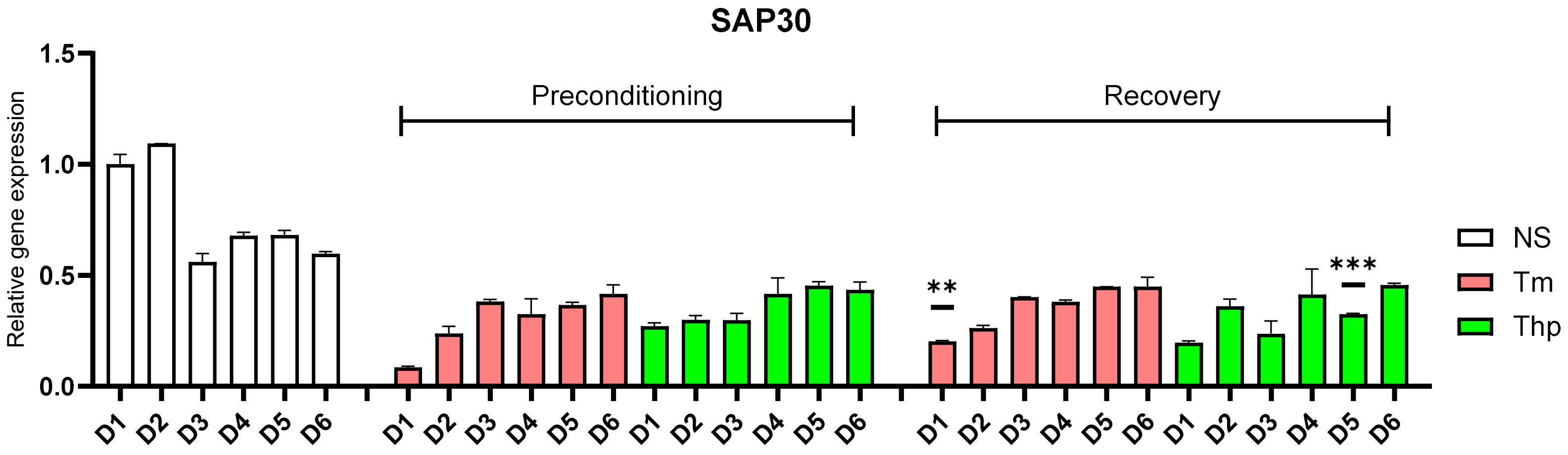


2nd biological experiment

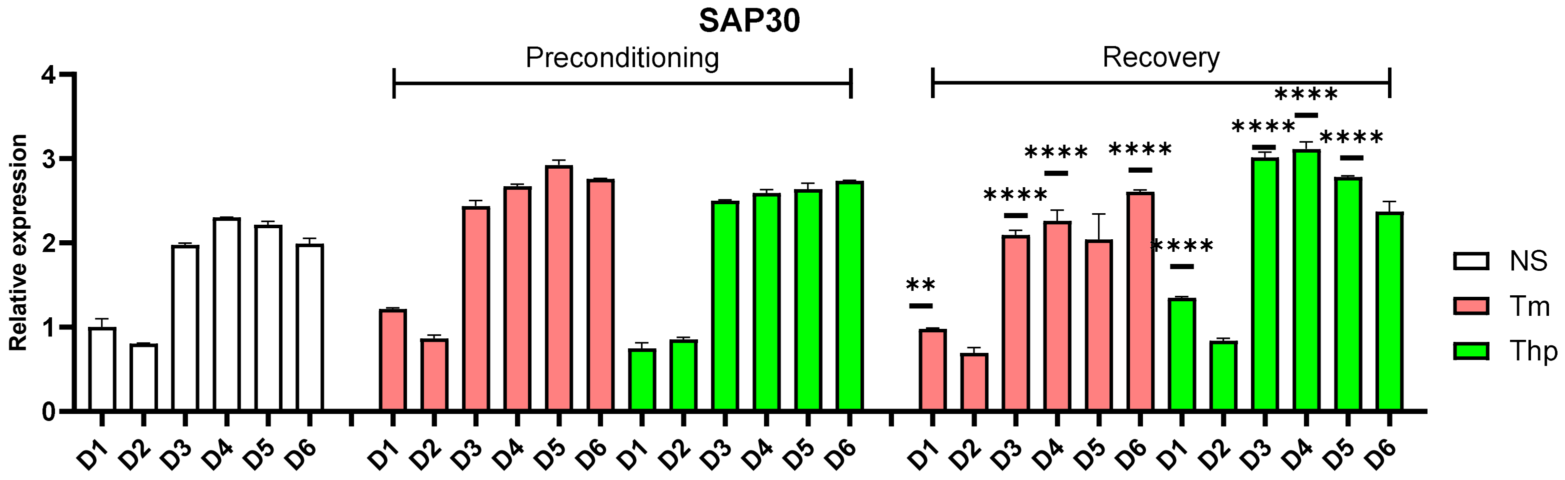

1st biological experiment

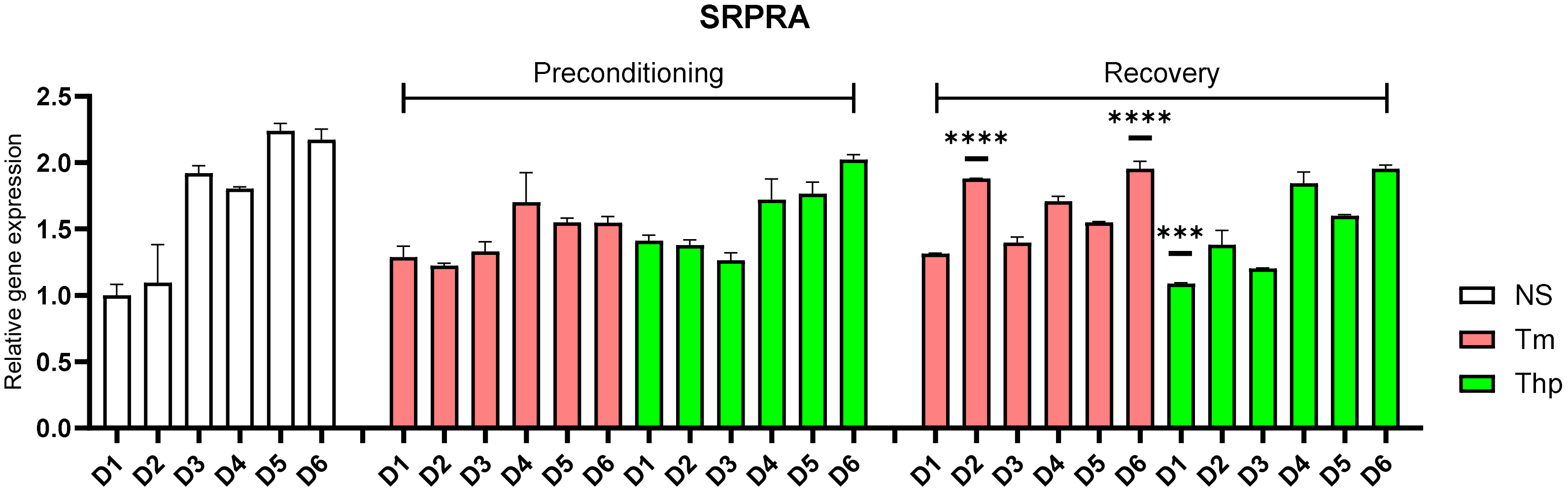


2nd biological experiment

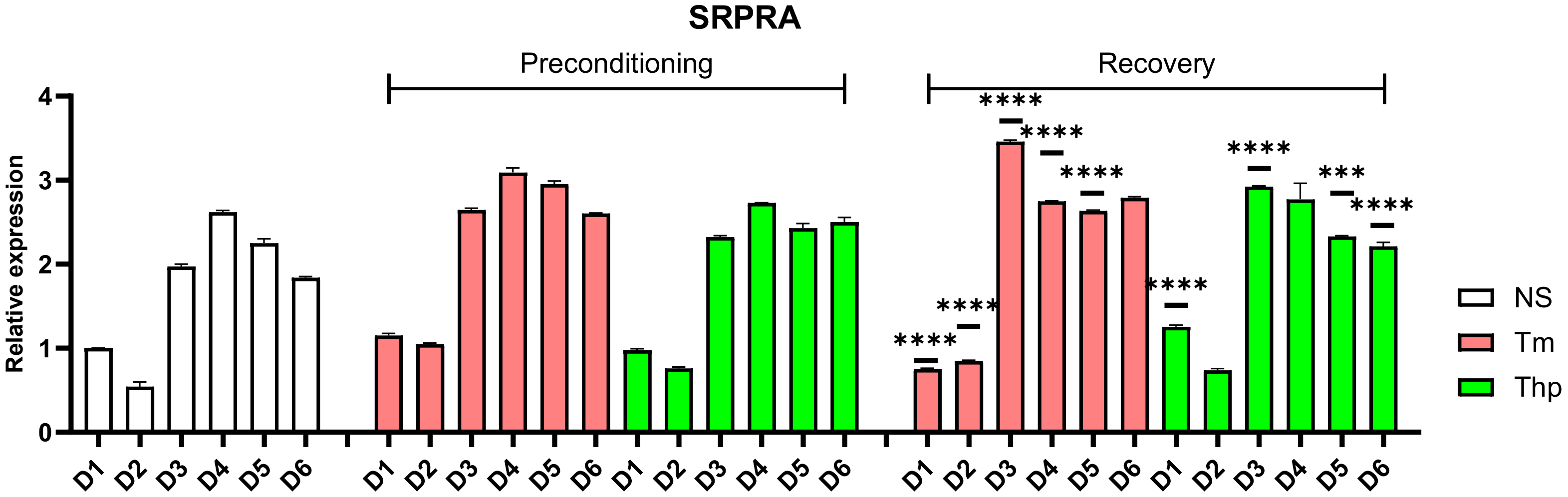

1st biological experiment

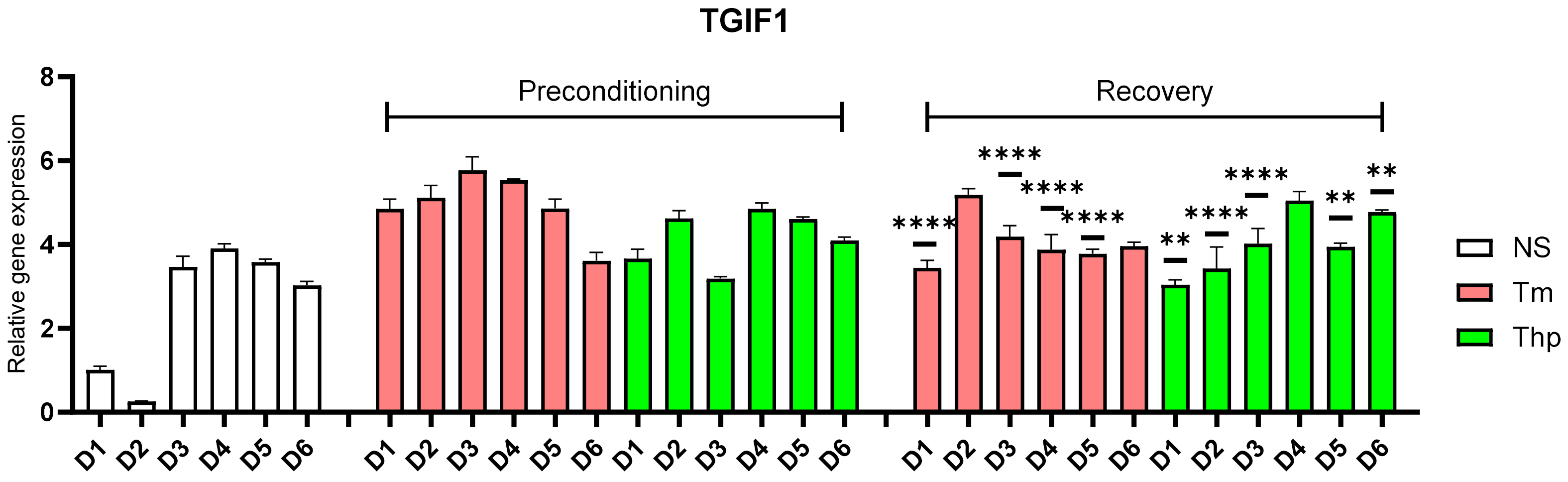


2nd biological experiment

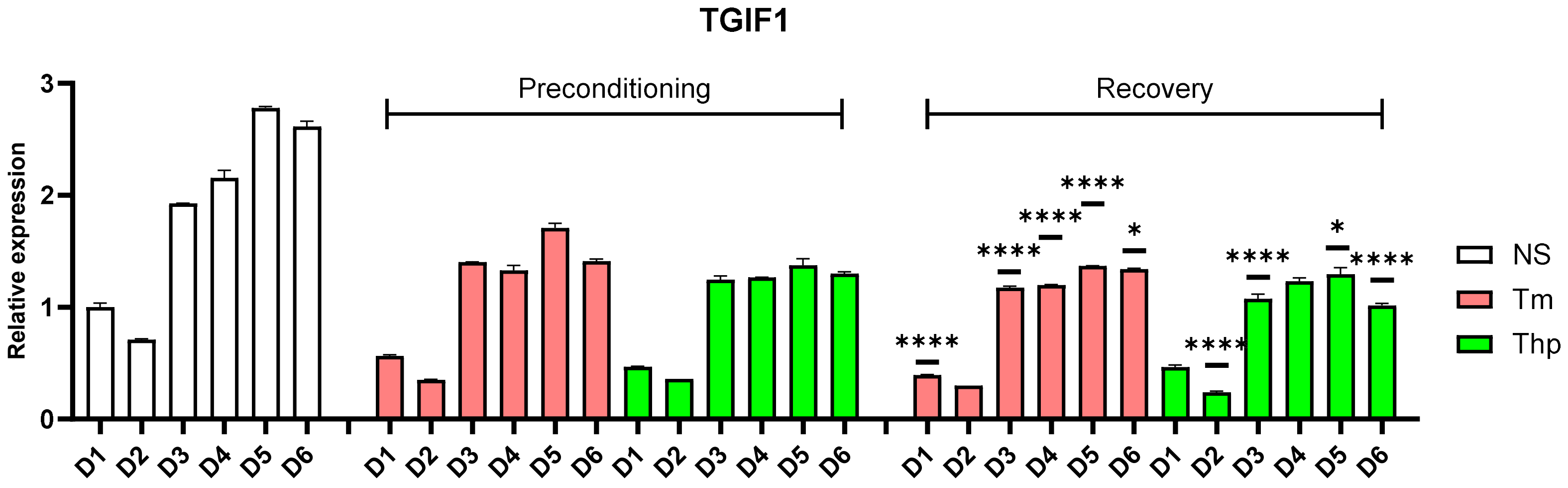
