## Supplementary Figures, Data sets, Tables and Materials for "ER Stress Hormesis Is Associated with Adaptive Gene Expression Signatures That Persist Despite Resolution of Canonical UPR Signaling": Supplementary Material 1.pdf

### Ad. Figure 2-4.

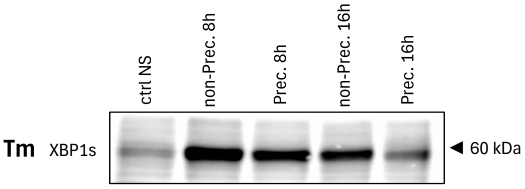

ctrl NS
non-Prec. 8h
Prec. 8h
non-Prec. 16h
Prec. 16h
Tm XBP1s
◄ 60 kDa


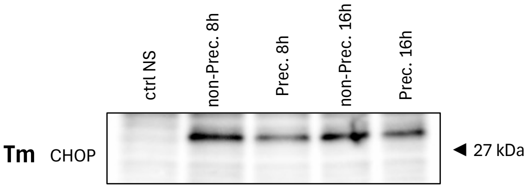

ctrl NS
non-Prec. 8h
Prec. 8h
non-Prec. 16h
Prec. 16h
Tm CHOP
◄ 27 kDa


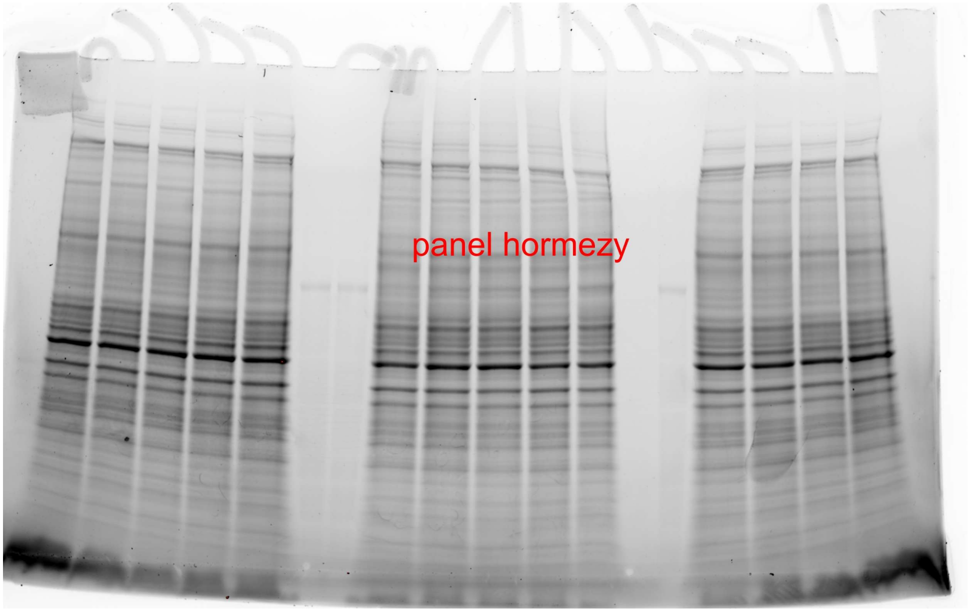

panel hormezy

### Ad. Figure 2-4.

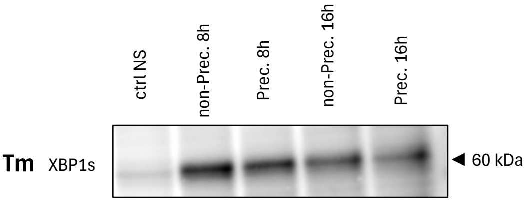


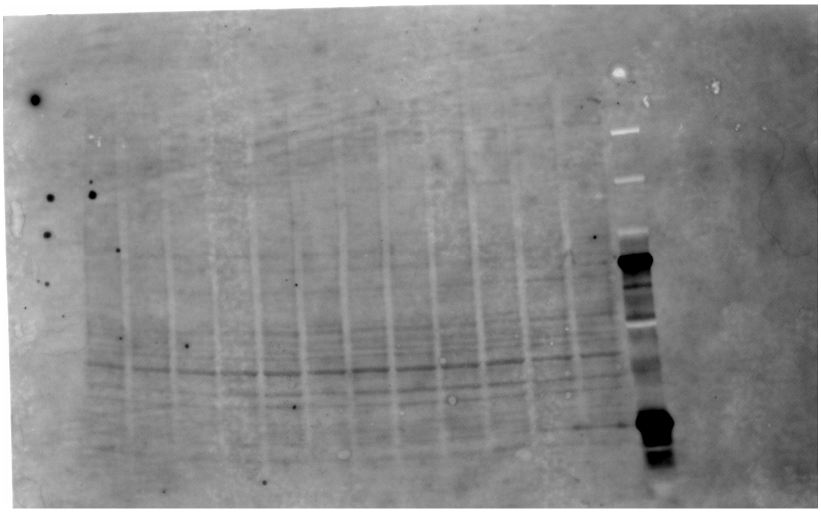

Membrane after transfer

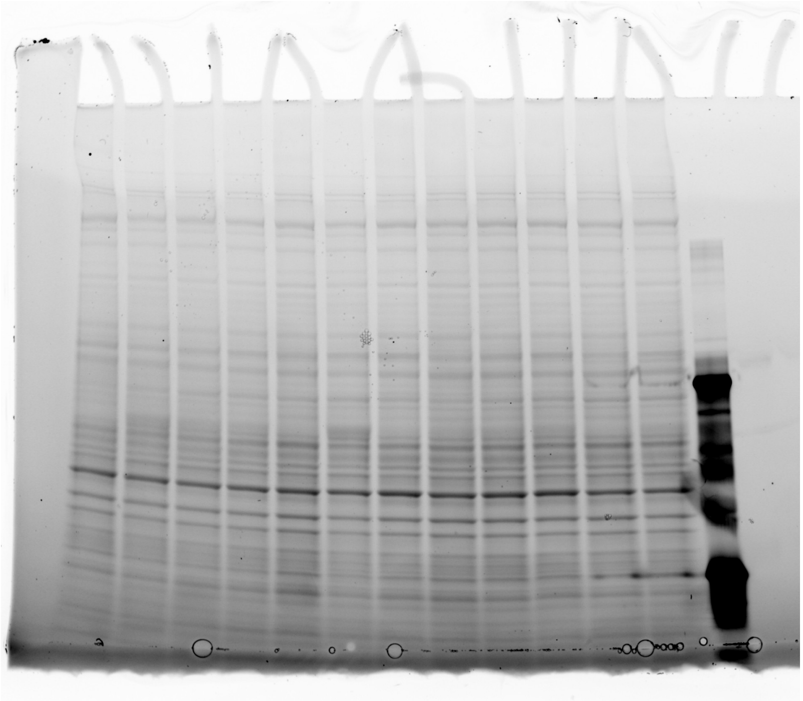

SDS-Page gel

### Ad. Figure 2-4.

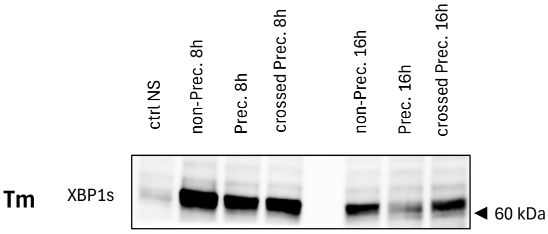


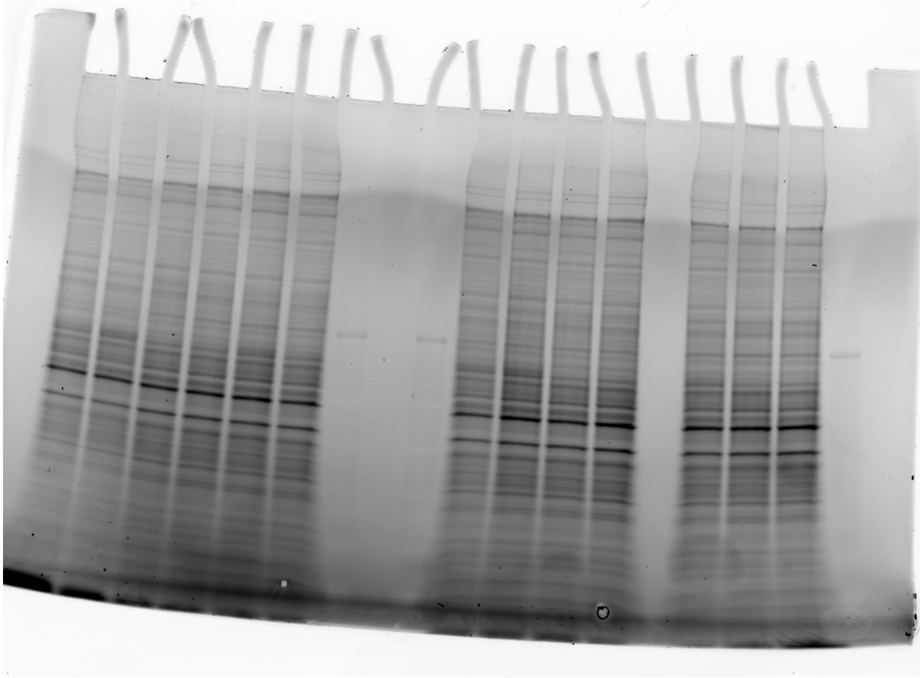

SDS-Page gel

### Ad. Figure 2-4.

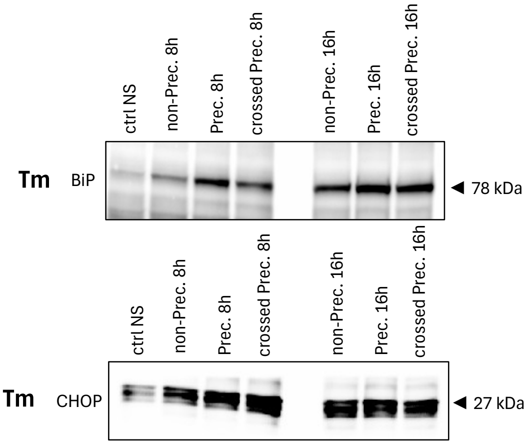



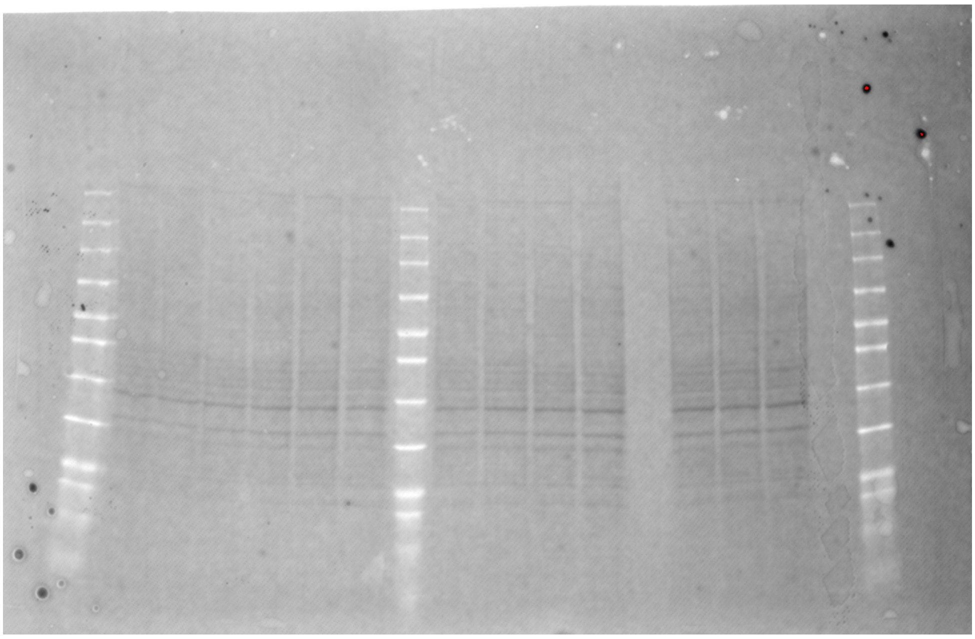

Membrane after transfer

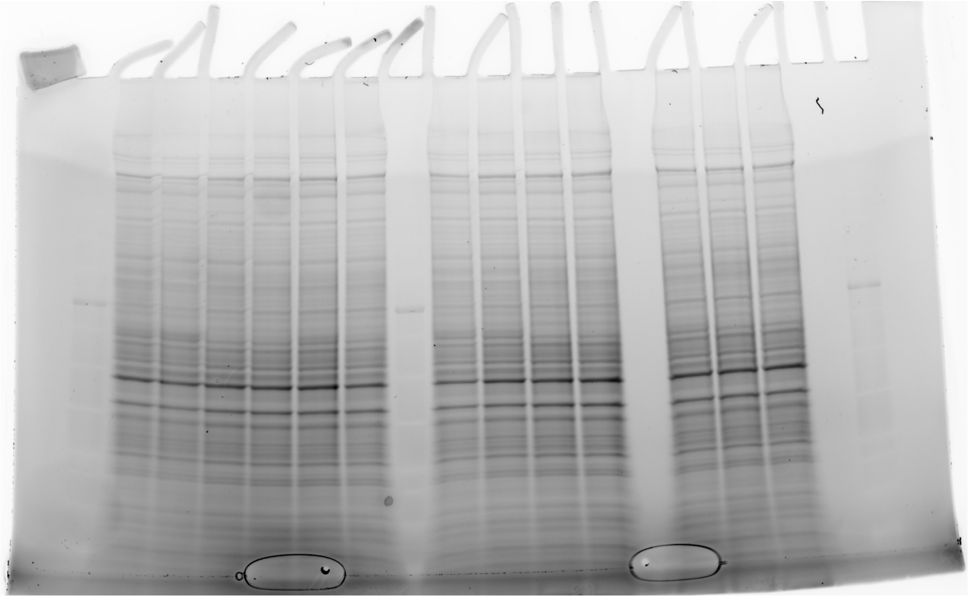

SDS-Page gel

### Ad. Figure 2-4.

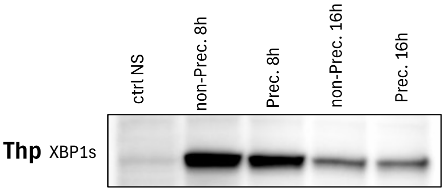


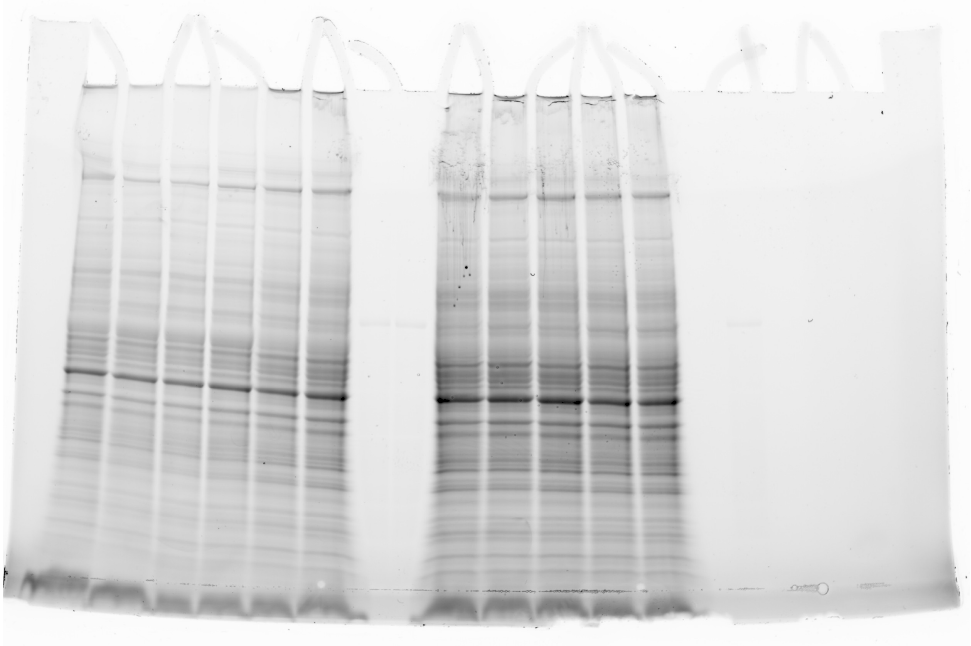

SDS-Page gel

### Ad. Figure 2-4.

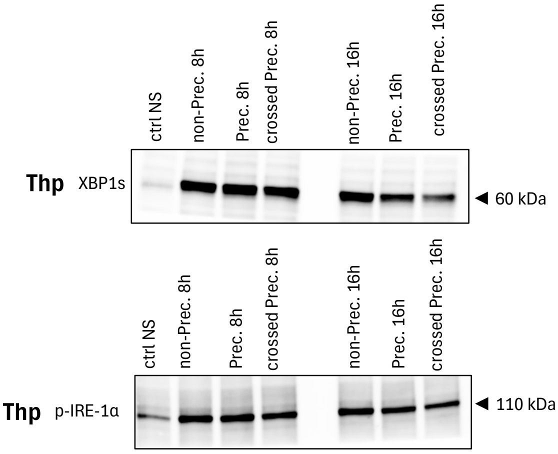


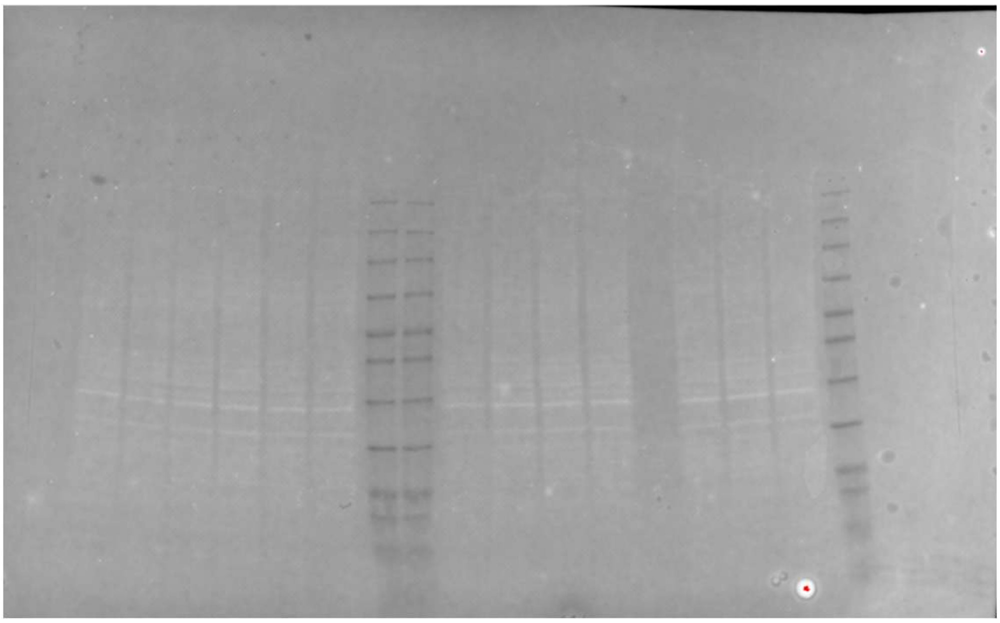

Membrane after transfer

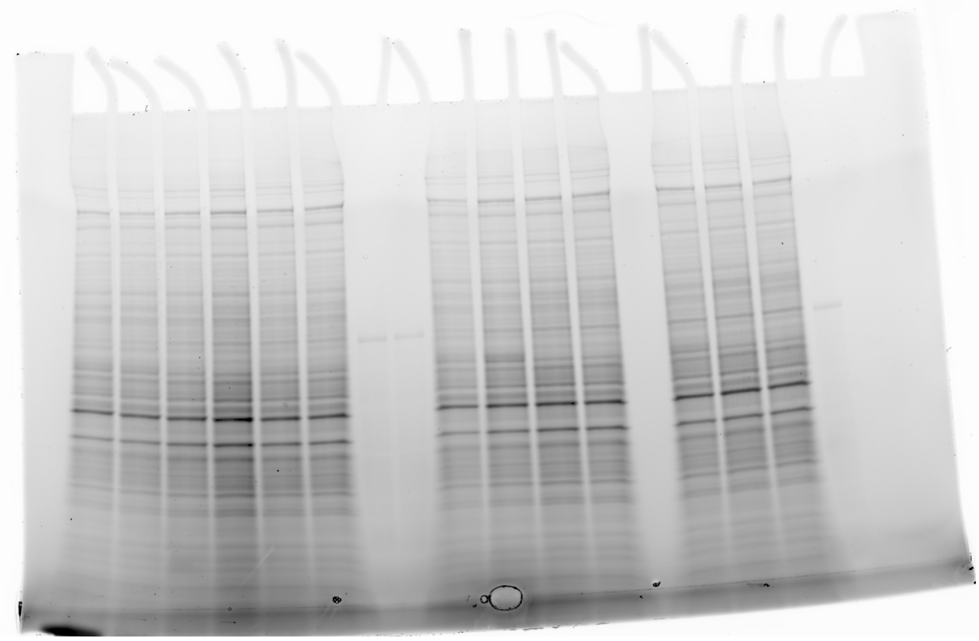

SDS-Page gel

### Ad. Figure 2-4.

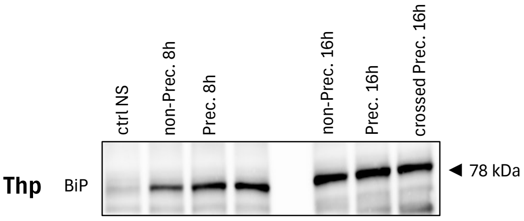


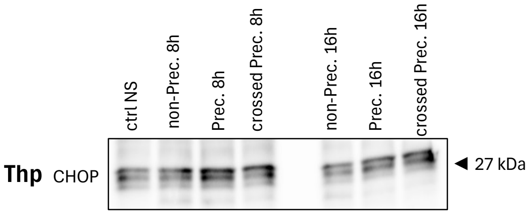


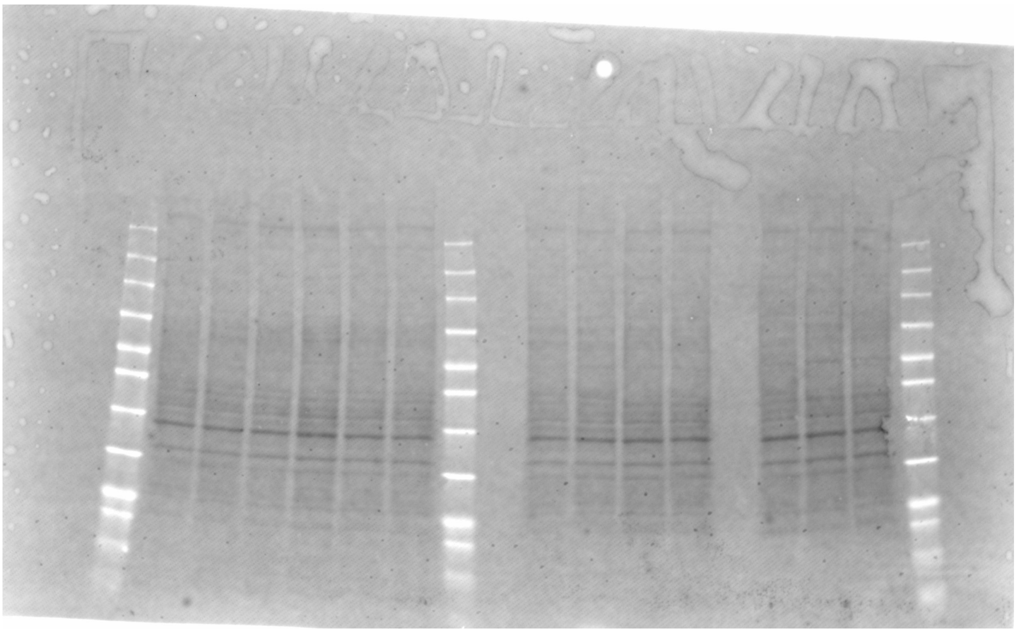

Membrane after transfer

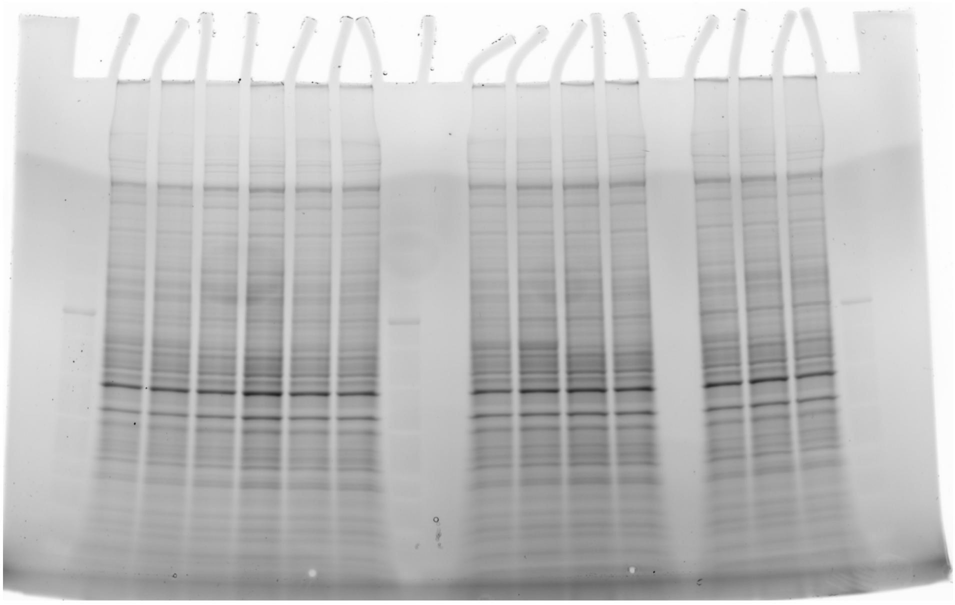

SDS-Page gel

### Ad. Figure 9.

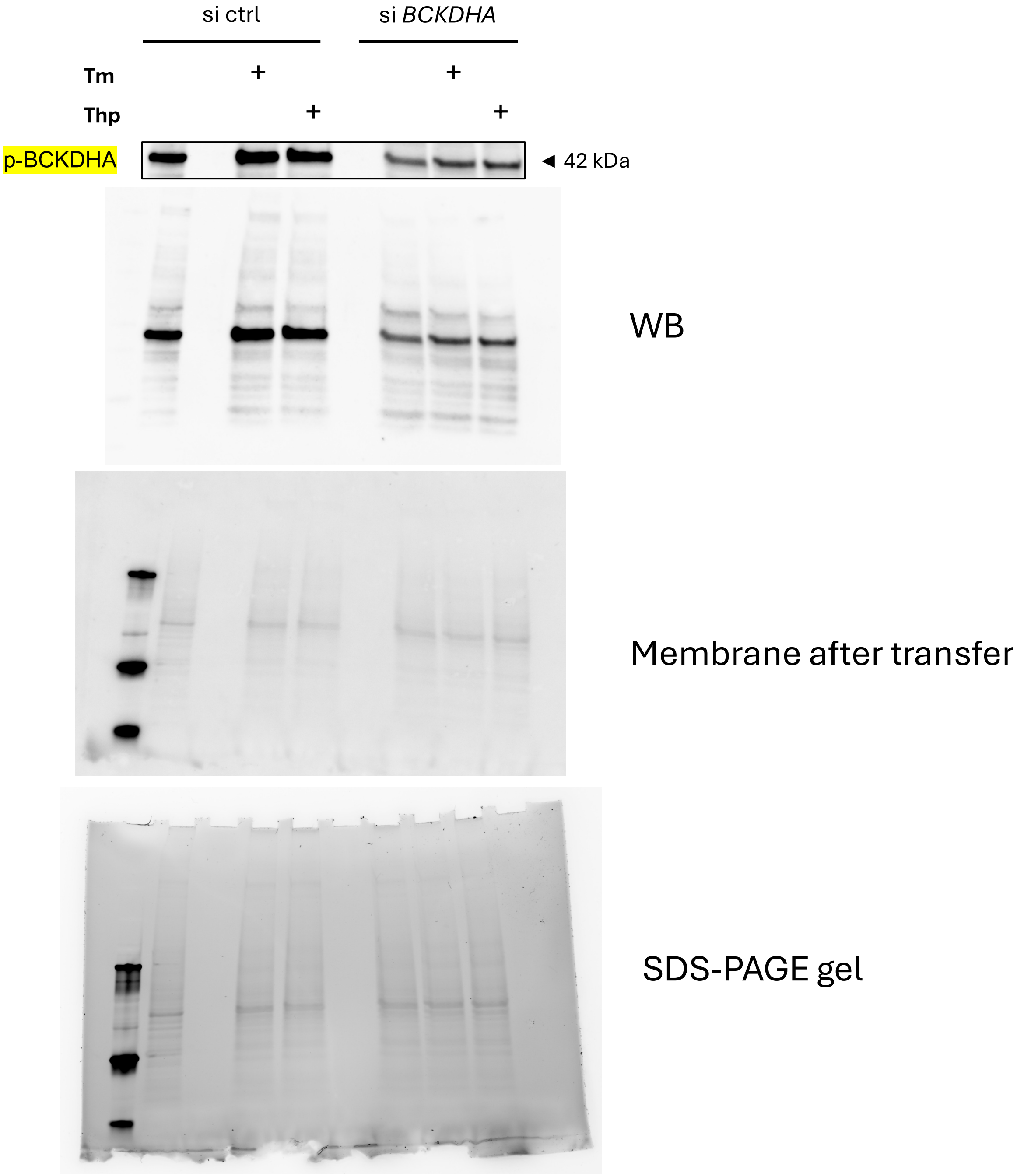


si ctrl
si *BCKDHA*
Tm + +
Thp + +
p-BCKDHA
◄ 42 kDa
WB
Membrane after transfer
SDS-PAGE gel

### Ad. Figure 9.

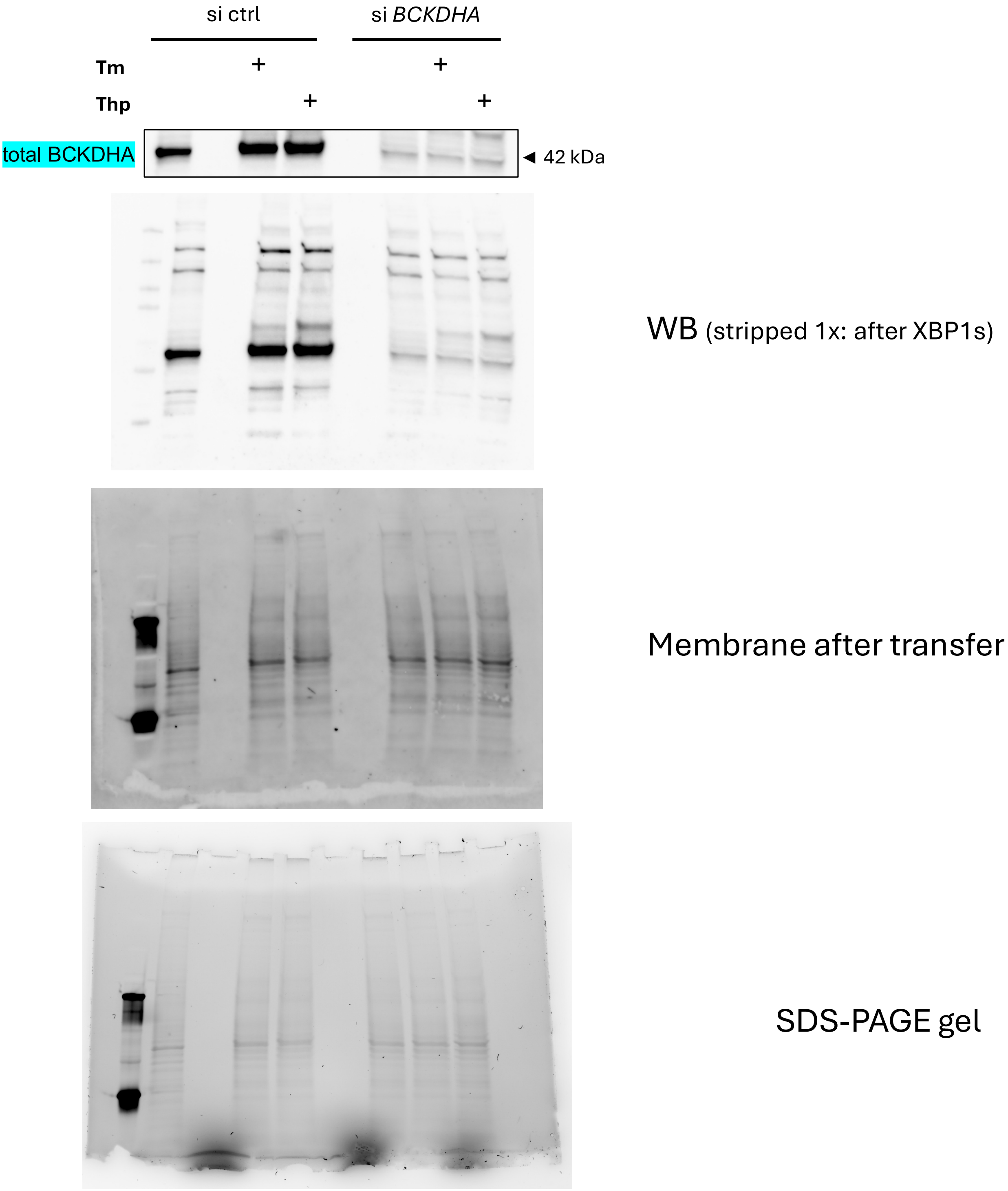


| | si ctrl<br>NS | si ctrl<br>Tm | si ctrl<br>Thp | si*BCKDHA*<br>NS | si*BCKDHA*<br>Tm | si*BCKDHA*<br>Thp |
|---|---|---|---|---|---|---|
| p-BCKDHA/<br>total BCKDHA | 1 | 0.86 | 0.61 | **1.53** | **1.88** | **1.24** |

### Ad. Figure 9.

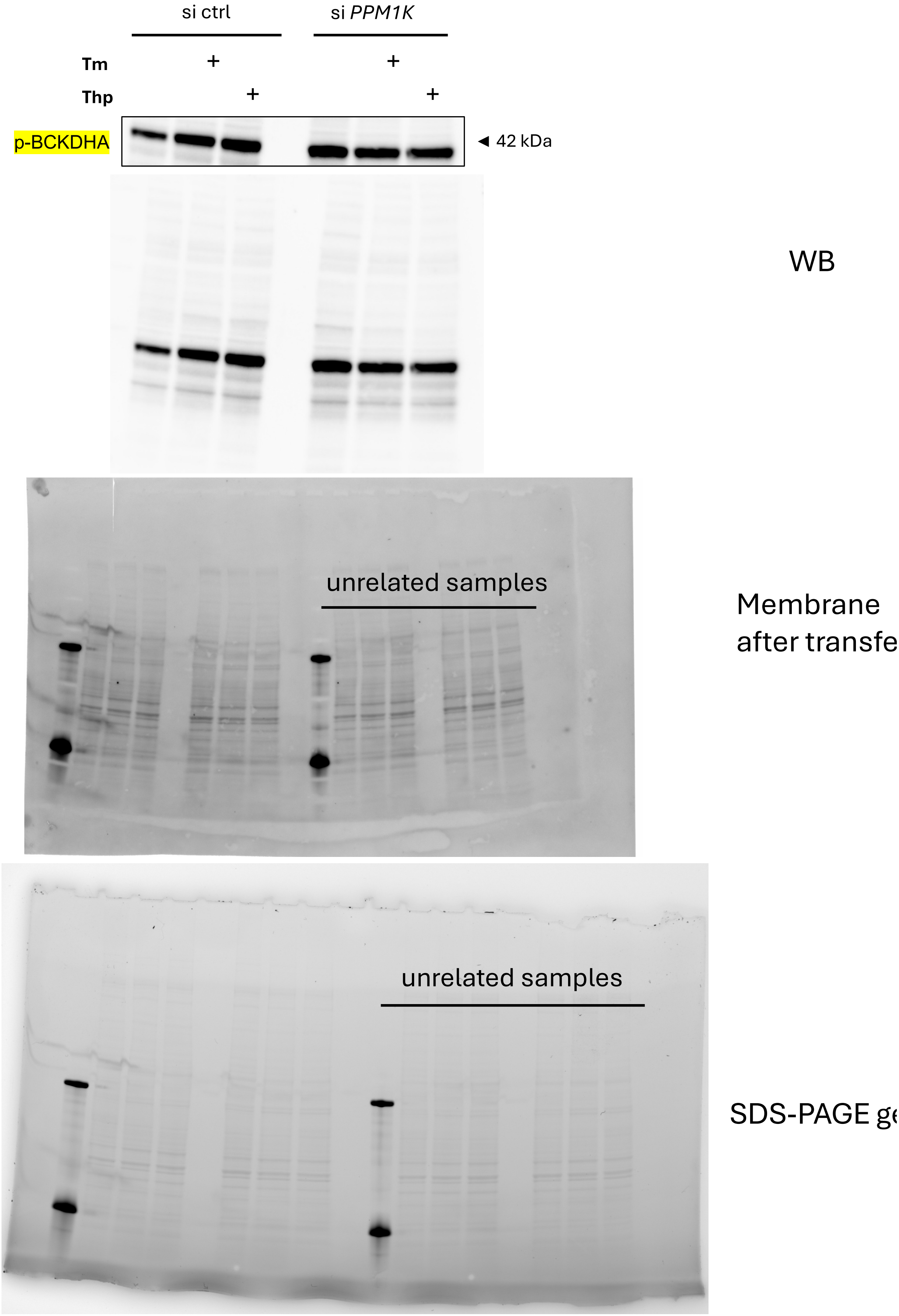

si ctrl
si *PPM1K*
Tm + +
Thp + +
p-BCKDHA
◄ 42 kDa
WB
unrelated samples
Membrane after transfe[illegible]
unrelated samples
SDS-PAGE g[illegible]

### Ad. Figure 9.

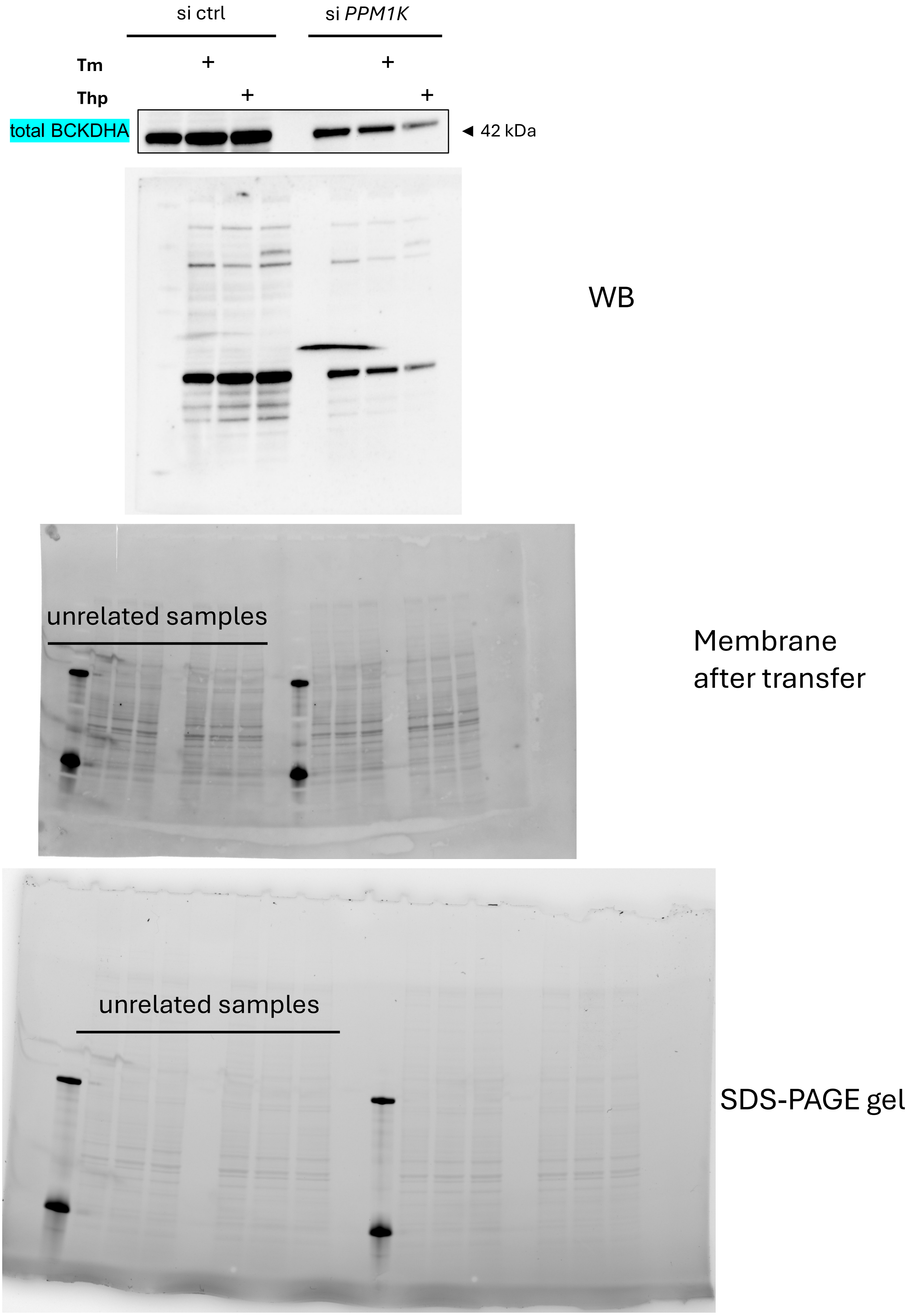


| | si ctrl NS | si ctrl Tm | si ctrl Thp | si*PPM1K* NS | si*PPM1K* Tm | si*PPM1K* Thp |
|---|---|---|---|---|---|---|
| p-BCKDHA/ total BCKDHA | 1 | 1.77 | 2.29 | **7.35** | **8.01** | **14.75** |

### Ad. Figure 9.

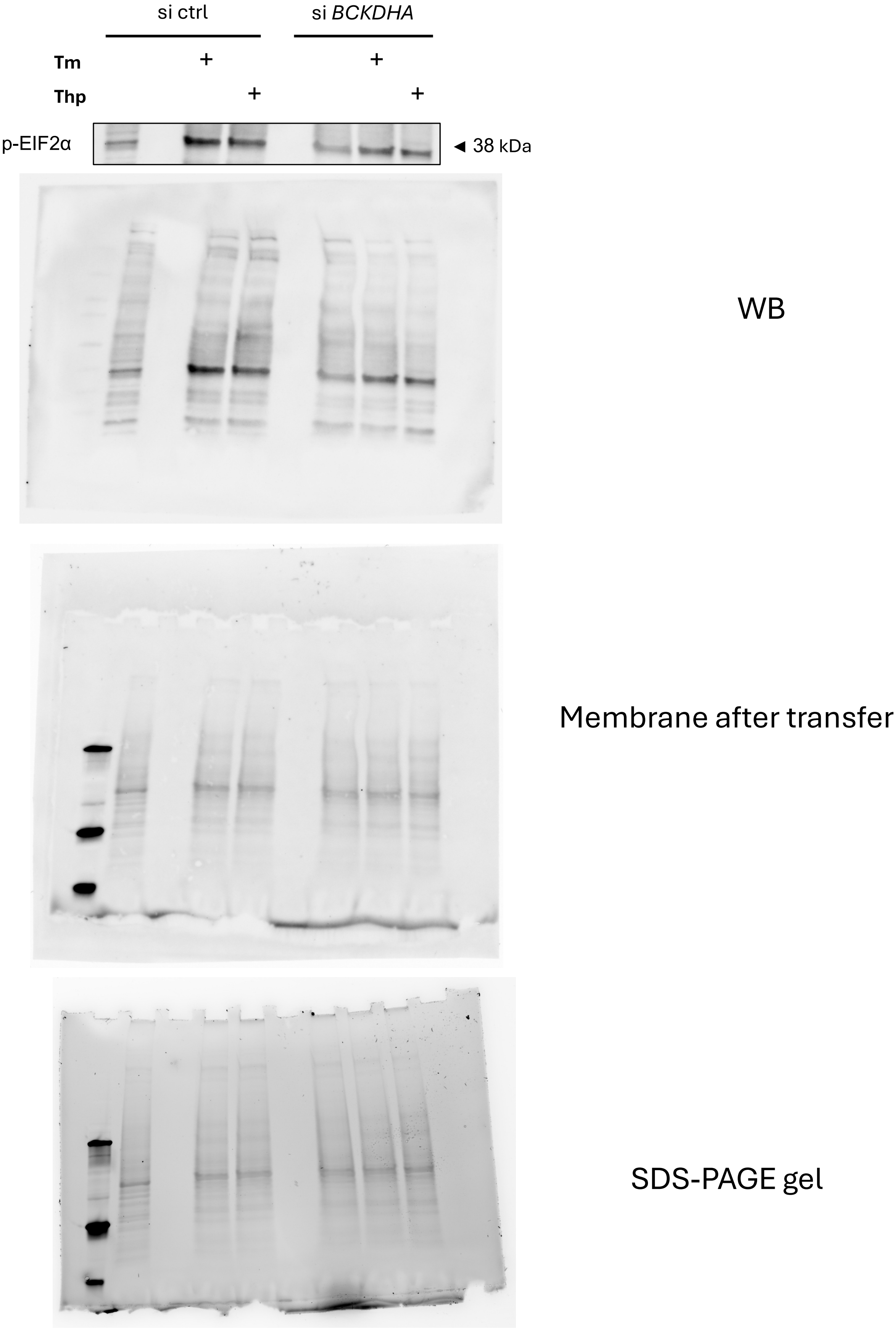


si ctrl
si *BCKDHA*
Tm + +
Thp + +
p-EIF2α
◄ 38 kDa
WB
Membrane after transfer
SDS-PAGE gel

### Ad. Figure 9.

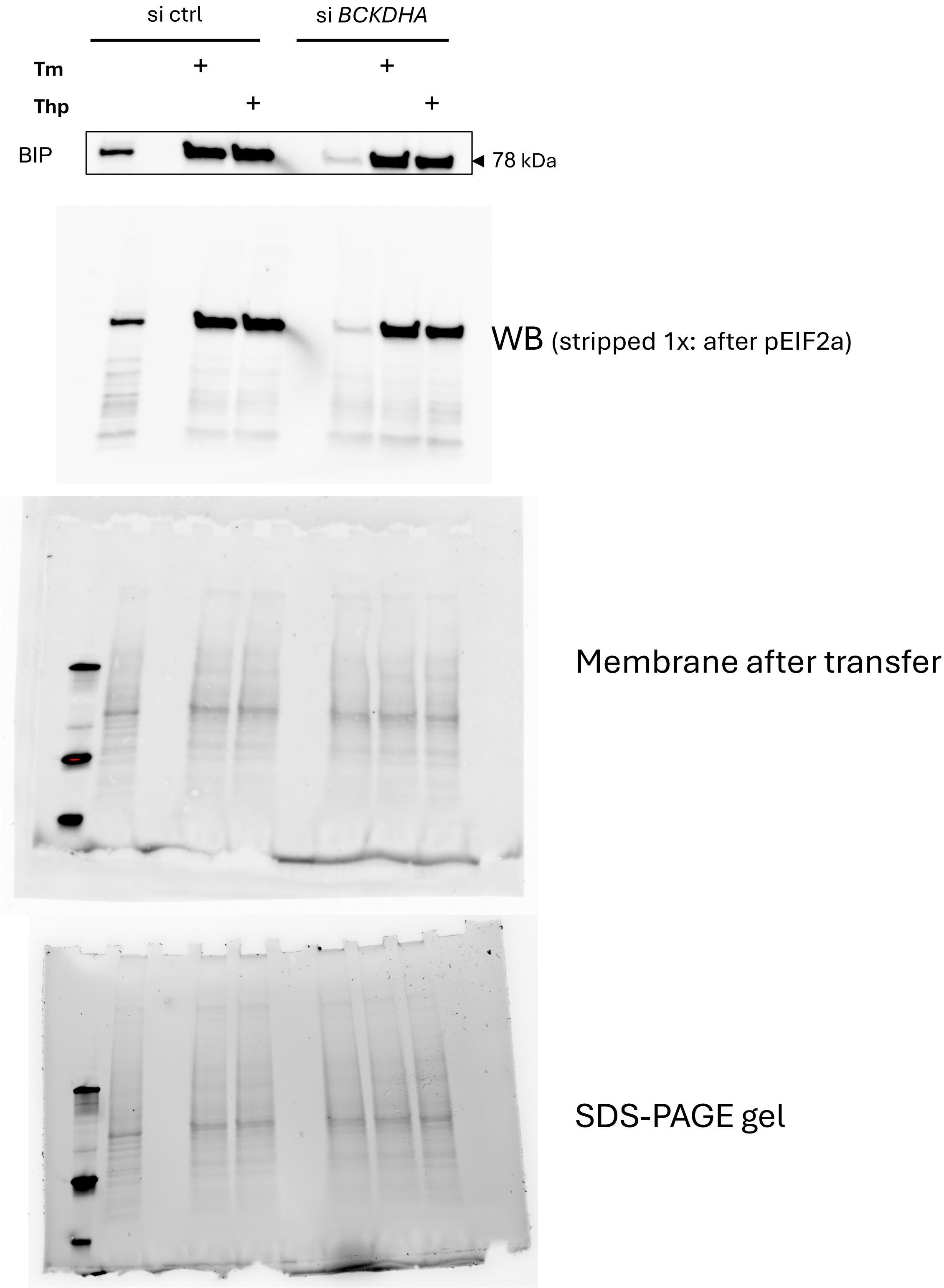

si ctrl
si *BCKDHA*
Tm + +
Thp + +
BIP
◄ 78 kDa
WB (stripped 1x: after pEIF2a)
Membrane after transfer
SDS-PAGE gel

### Ad. Figure 9.

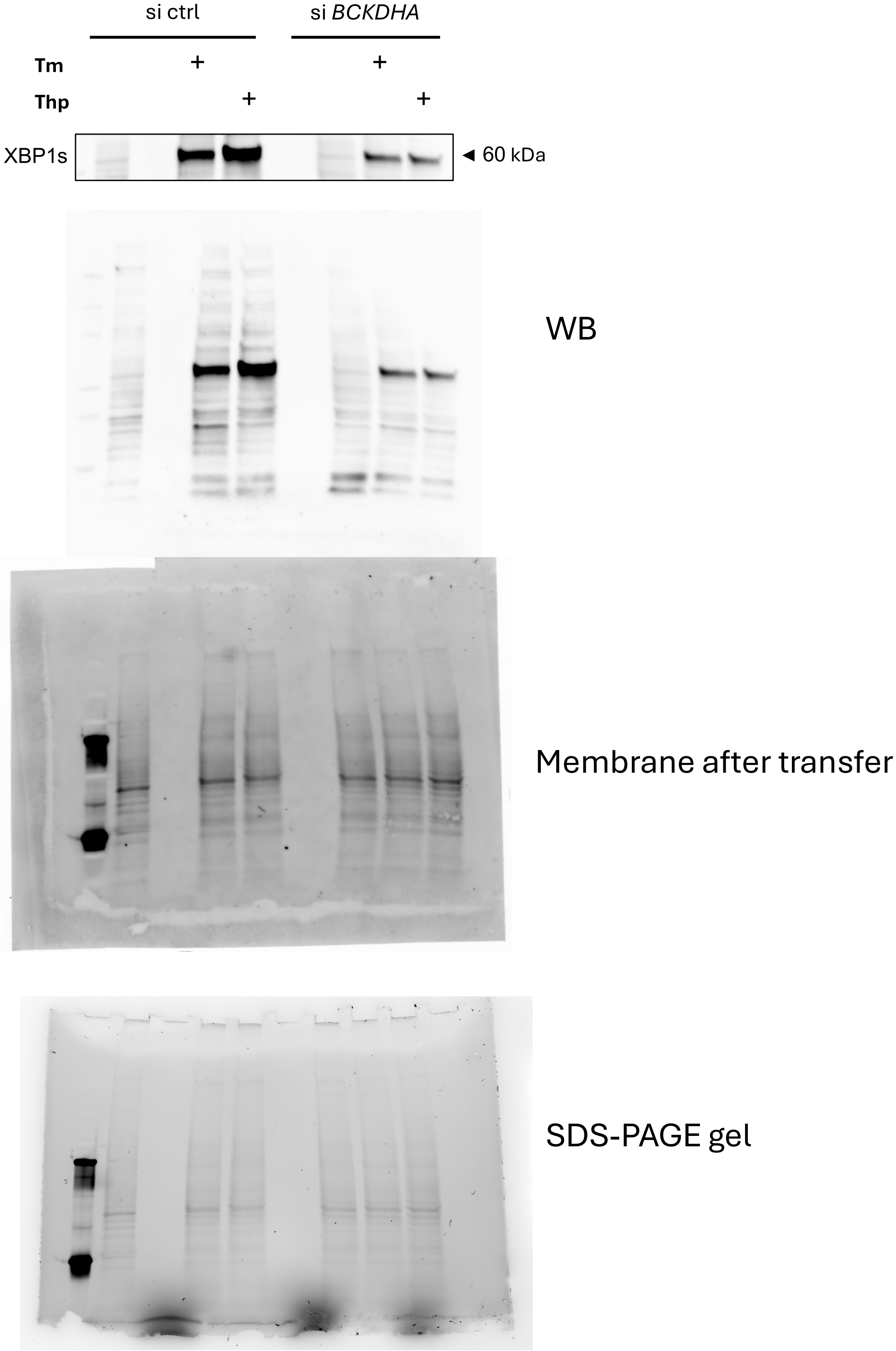

si ctrl
si *BCKDHA*
Tm + +
Thp + +
XBP1s
◄ 60 kDa
WB
Membrane after transfer
SDS-PAGE gel

### Ad. Figure 9.

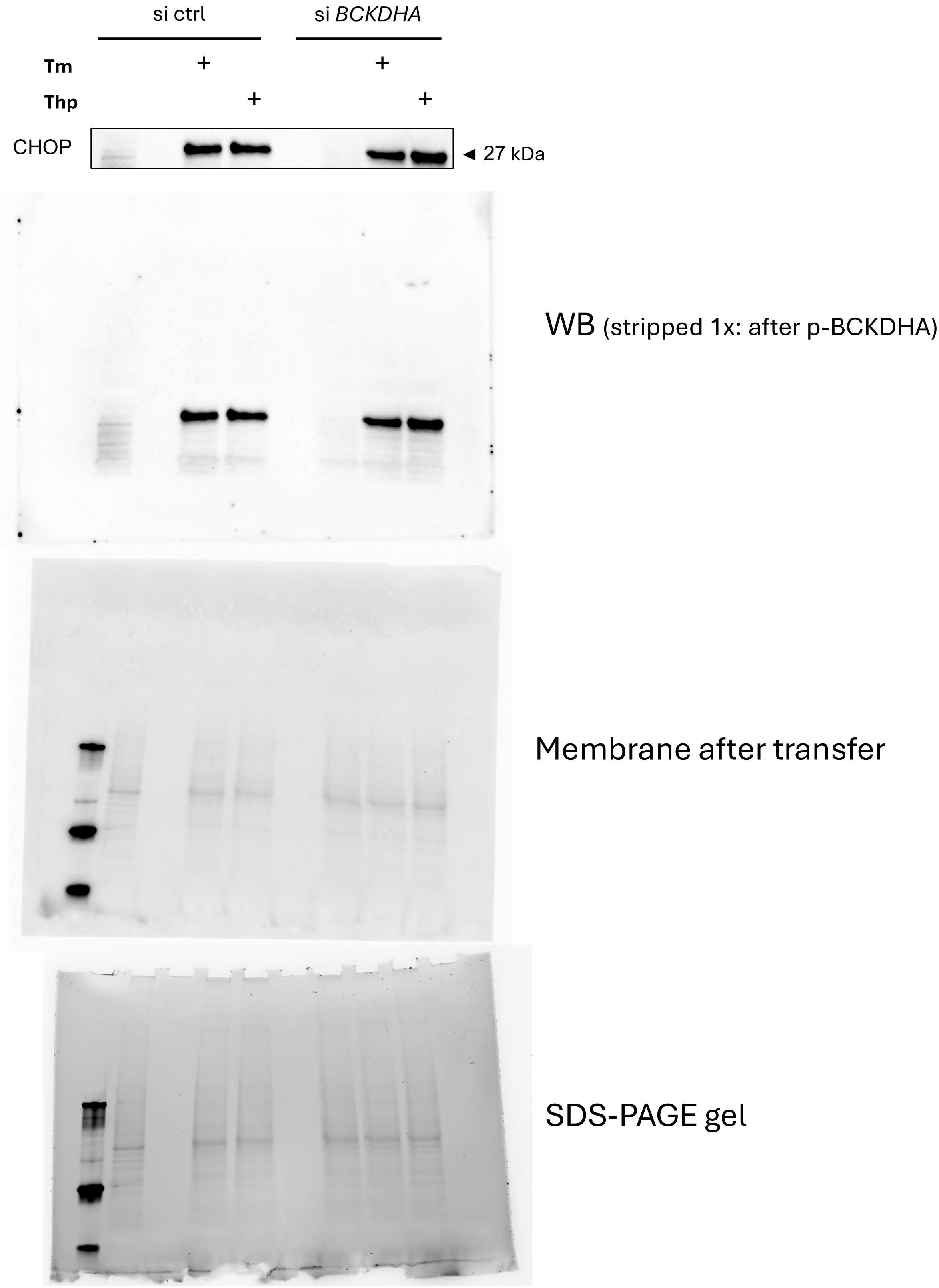

si ctrl
si *BCKDHA*
**Tm** + +
**Thp** + +
CHOP
◄ 27 kDa
WB (stripped 1x: after p-BCKDHA)
Membrane after transfer
SDS-PAGE gel

### Ad. Figure 9.

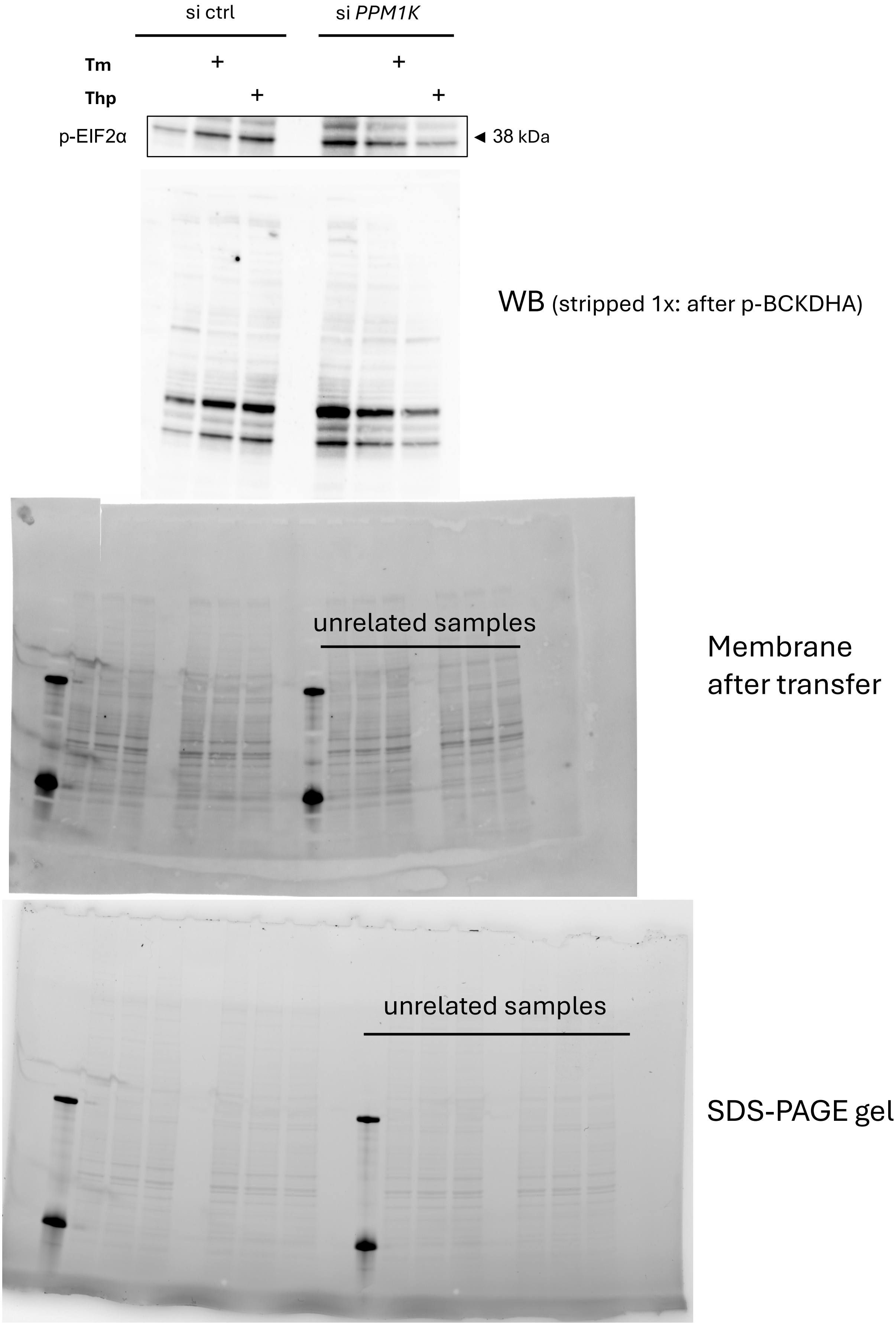


si ctrl
si *PPM1K*
Tm + +
Thp + +
p-EIF2α
◄ 38 kDa
WB (stripped 1x: after p-BCKDHA)
unrelated samples
Membrane after transfer
unrelated samples
SDS-PAGE gel

### Ad. Figure 9.

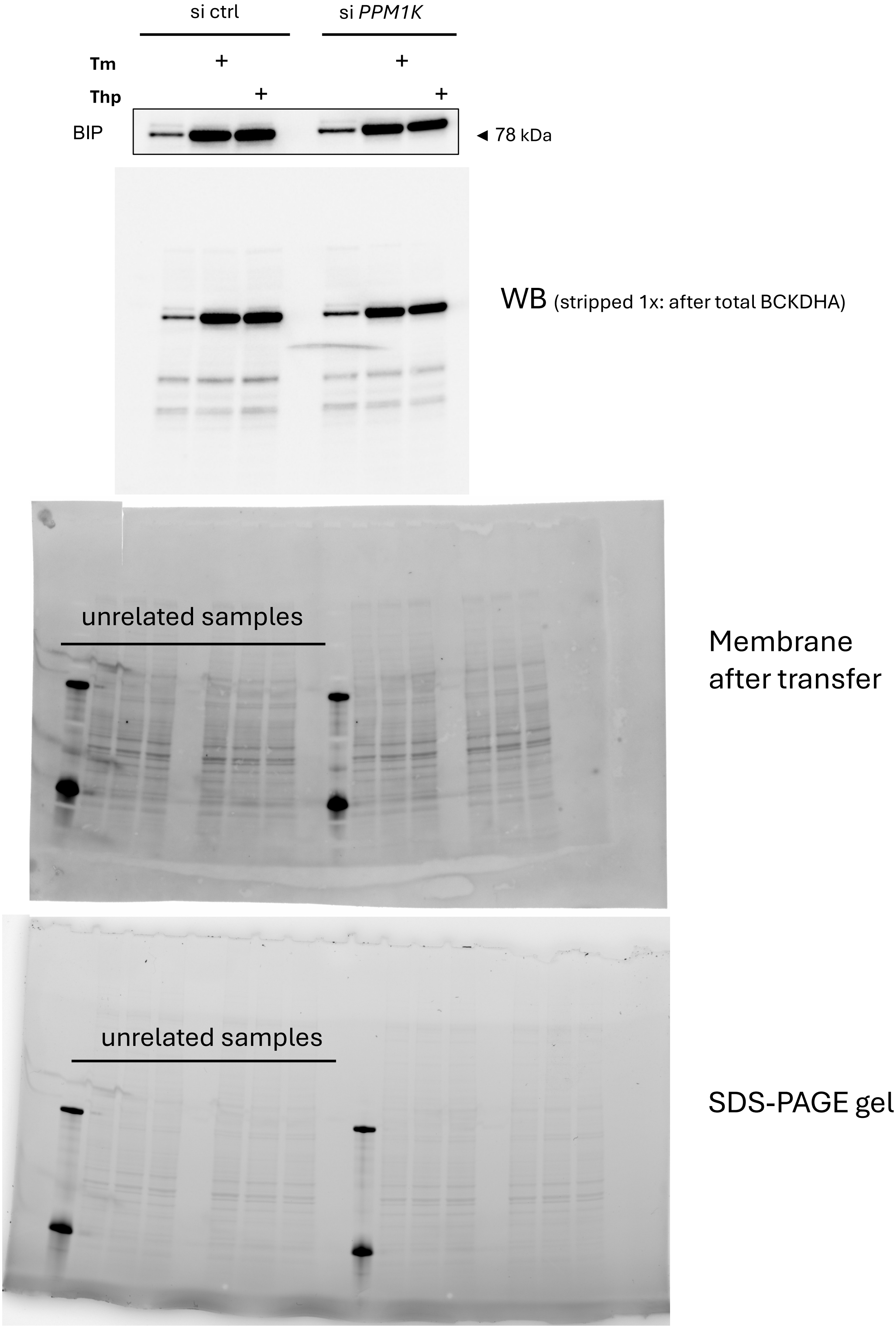


si ctrl
si *PPM1K*
Tm + +
Thp + +
BIP
◄ 78 kDa
WB (stripped 1x: after total BCKDHA)
unrelated samples
Membrane after transfer
unrelated samples
SDS-PAGE gel

### Ad. Figure 9.

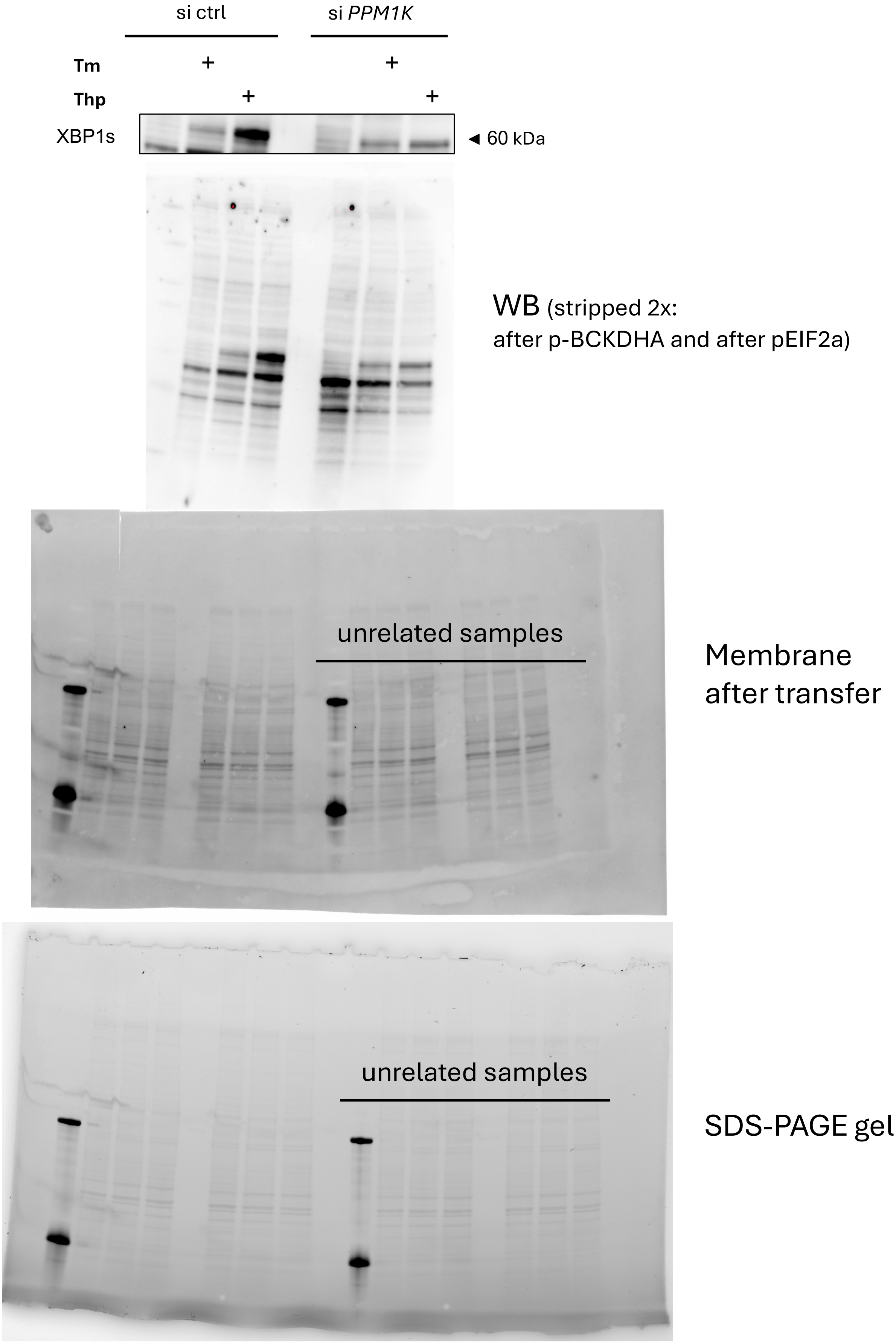


si ctrl
si *PPM1K*
Tm + +
Thp + +
XBP1s
◄ 60 kDa
WB (stripped 2x: after p-BCKDHA and after pEIF2a)
unrelated samples
Membrane after transfer
unrelated samples
SDS-PAGE gel

### Ad. Figure 9.

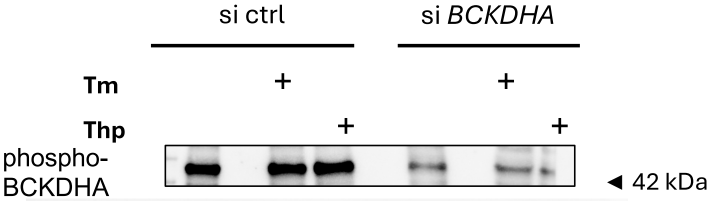


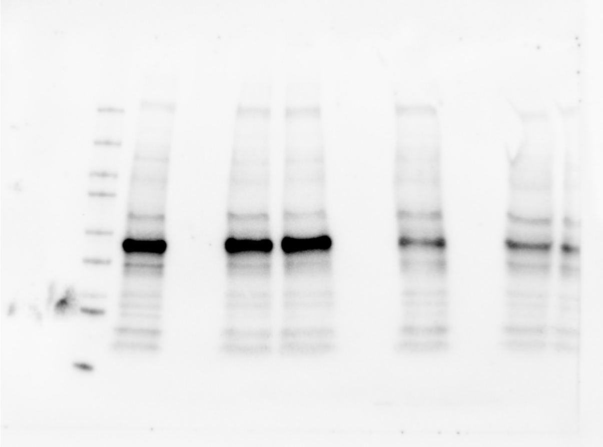

WB

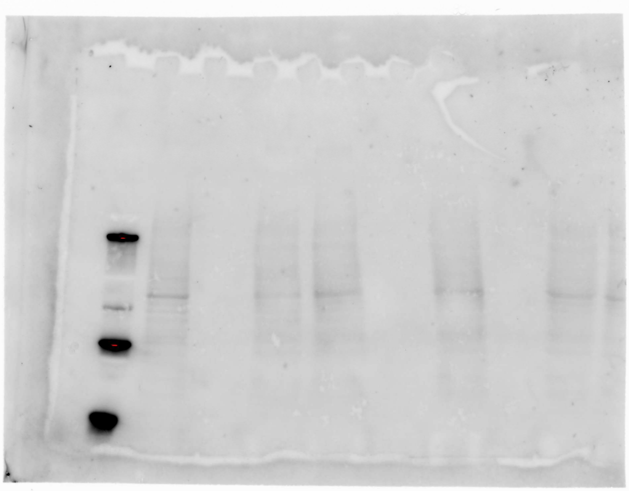

Membrane after transfer

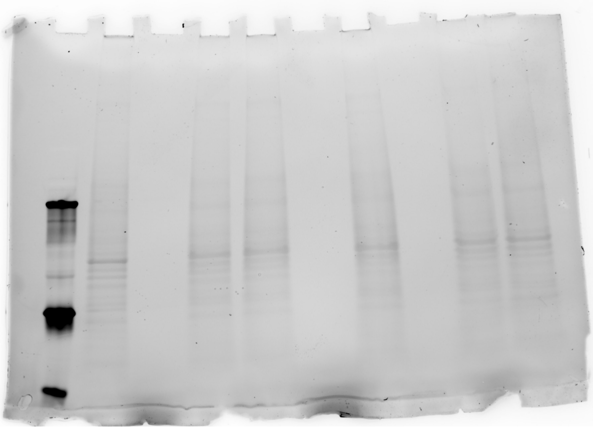

SDS-PAGE gel

### Ad. Figure 9.

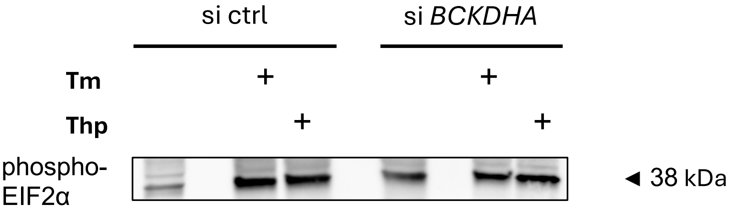


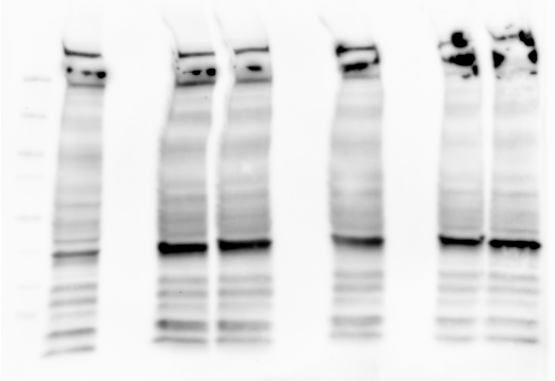

WB

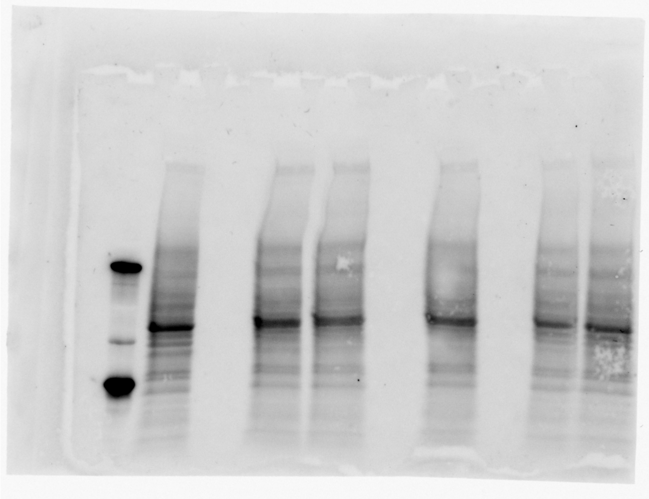

Membrane after transfer

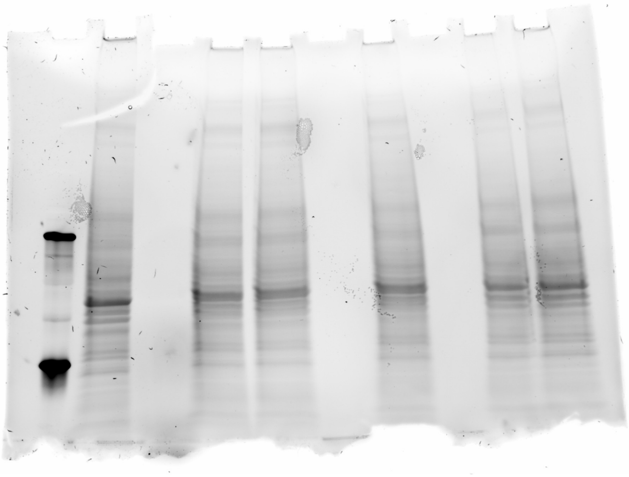

SDS-PAGE gel

### Ad. Figure 9.

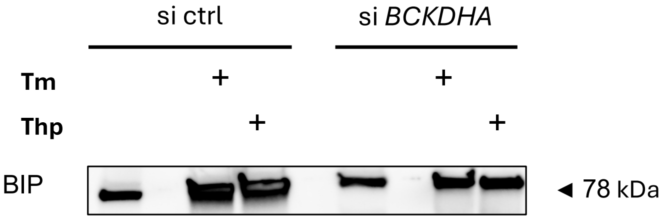


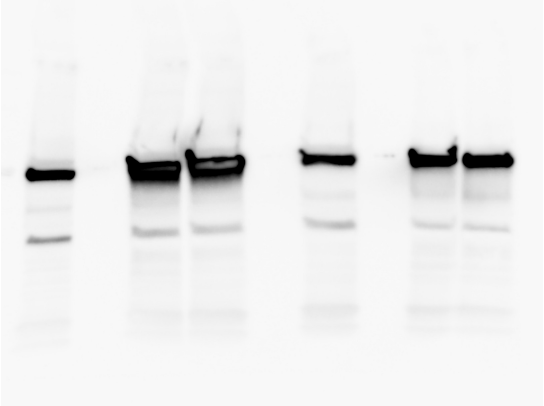

WB (stripped 1x: after pEIF2a)

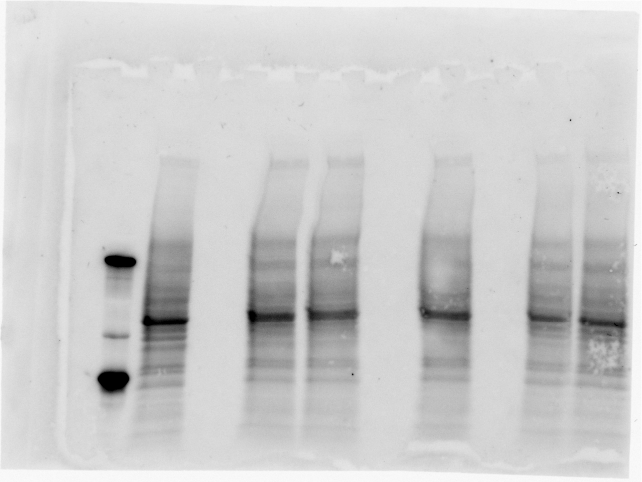

Membrane after transfer

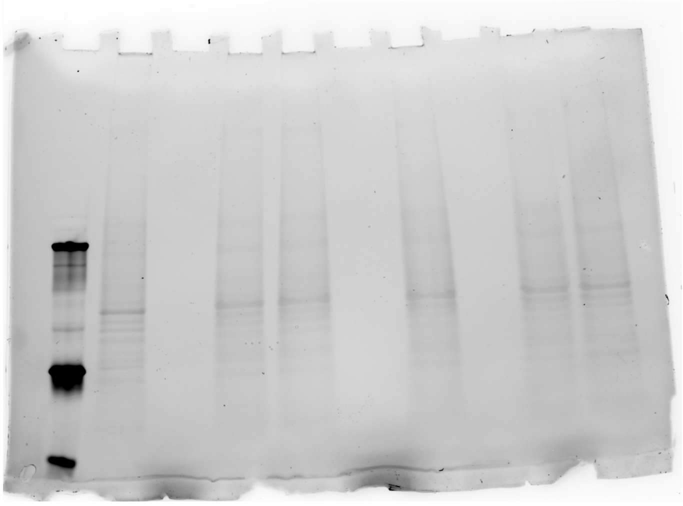

SDS-PAGE gel

### Ad. Figure 9.

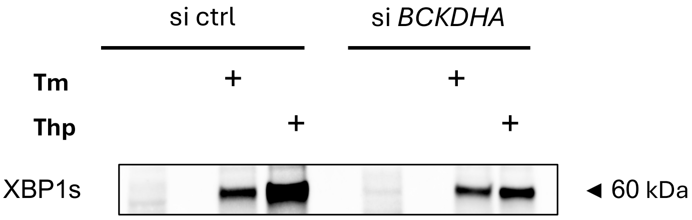


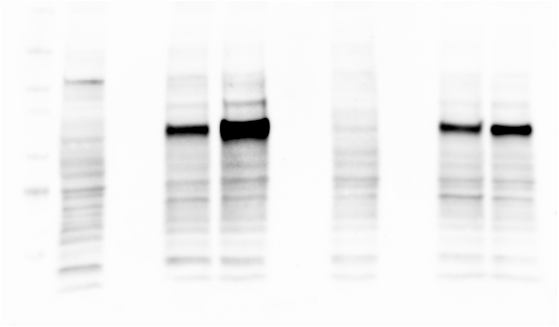

WB

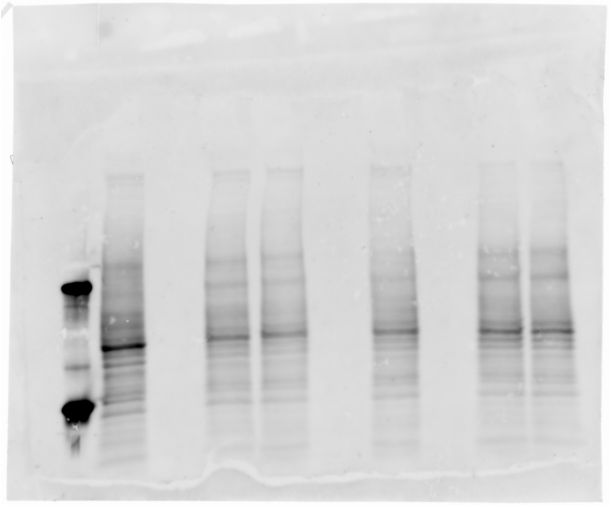

Membrane after transfer

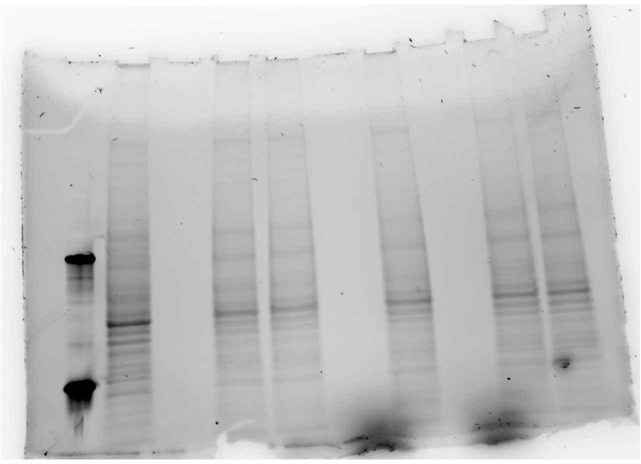

SDS-PAGE gel

### Ad. Figure 9.

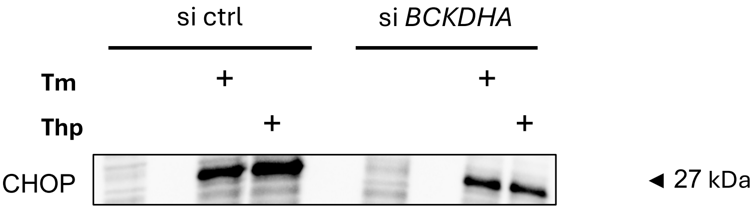


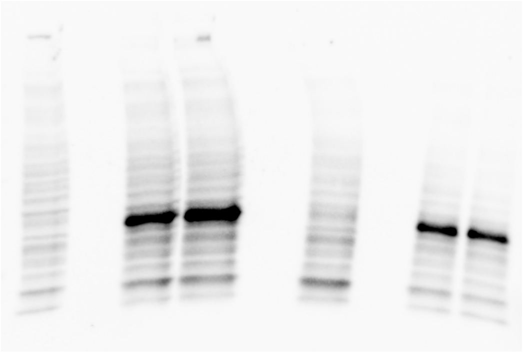

WB

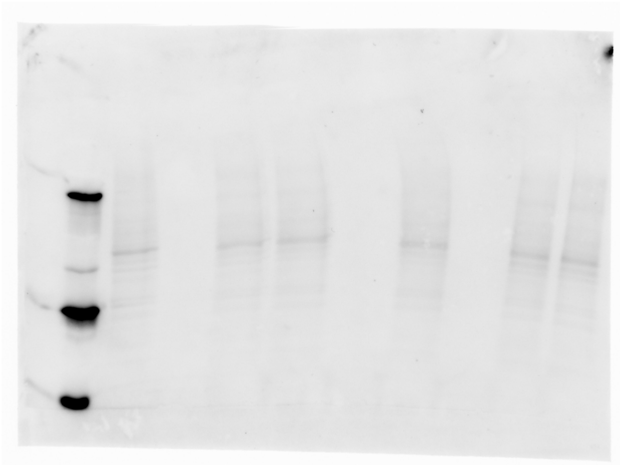

Membrane after transfer

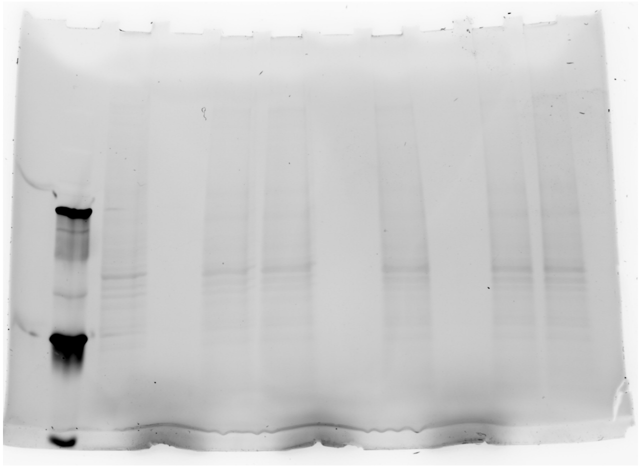

SDS-PAGE gel

### Ad. Figure 9.

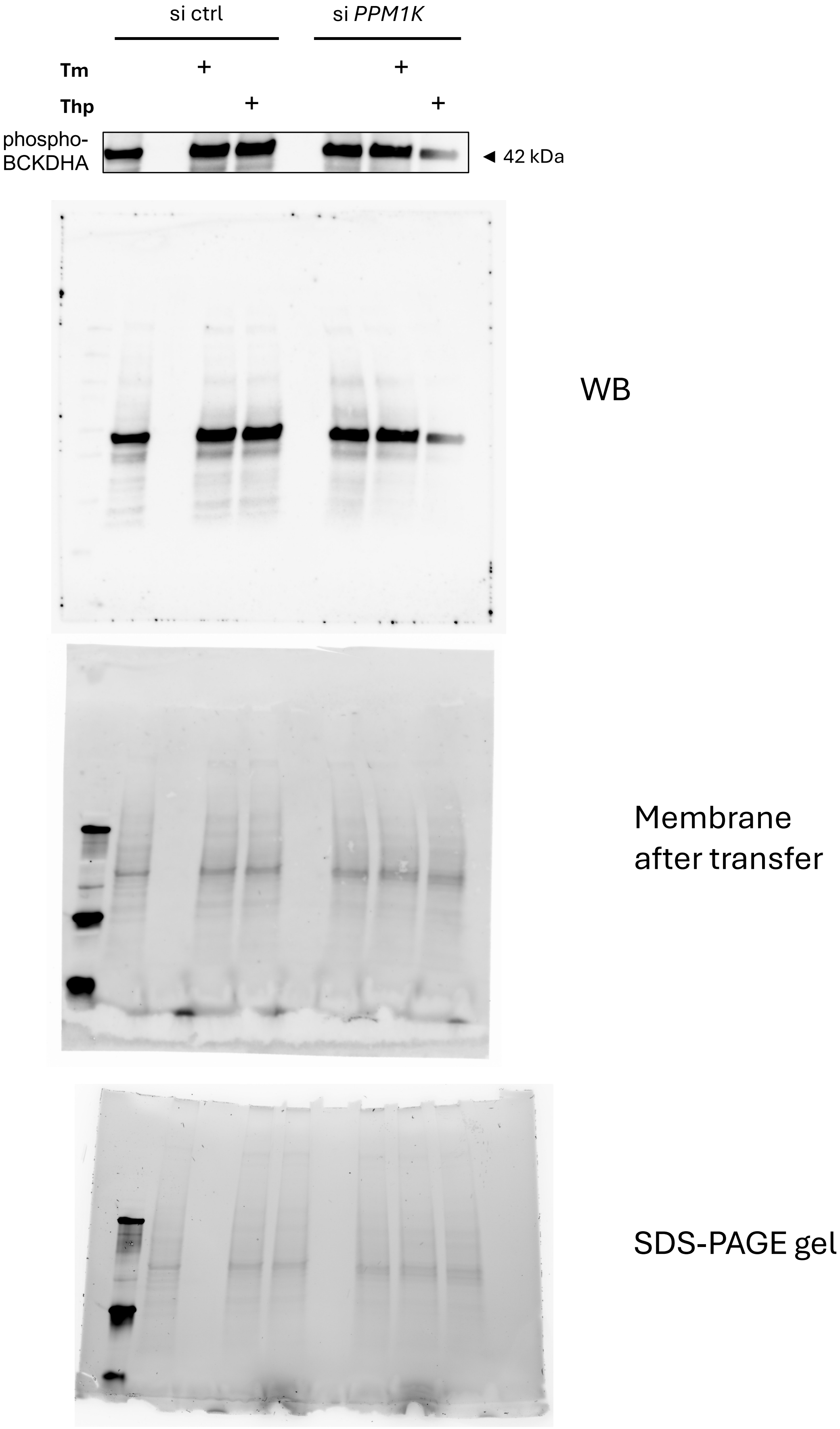

si ctrl
si *PPM1K*
Tm + +
Thp + +
phospho-BCKDHA
◄ 42 kDa
WB
Membrane after transfer
SDS-PAGE gel

### Ad. Figure 9.

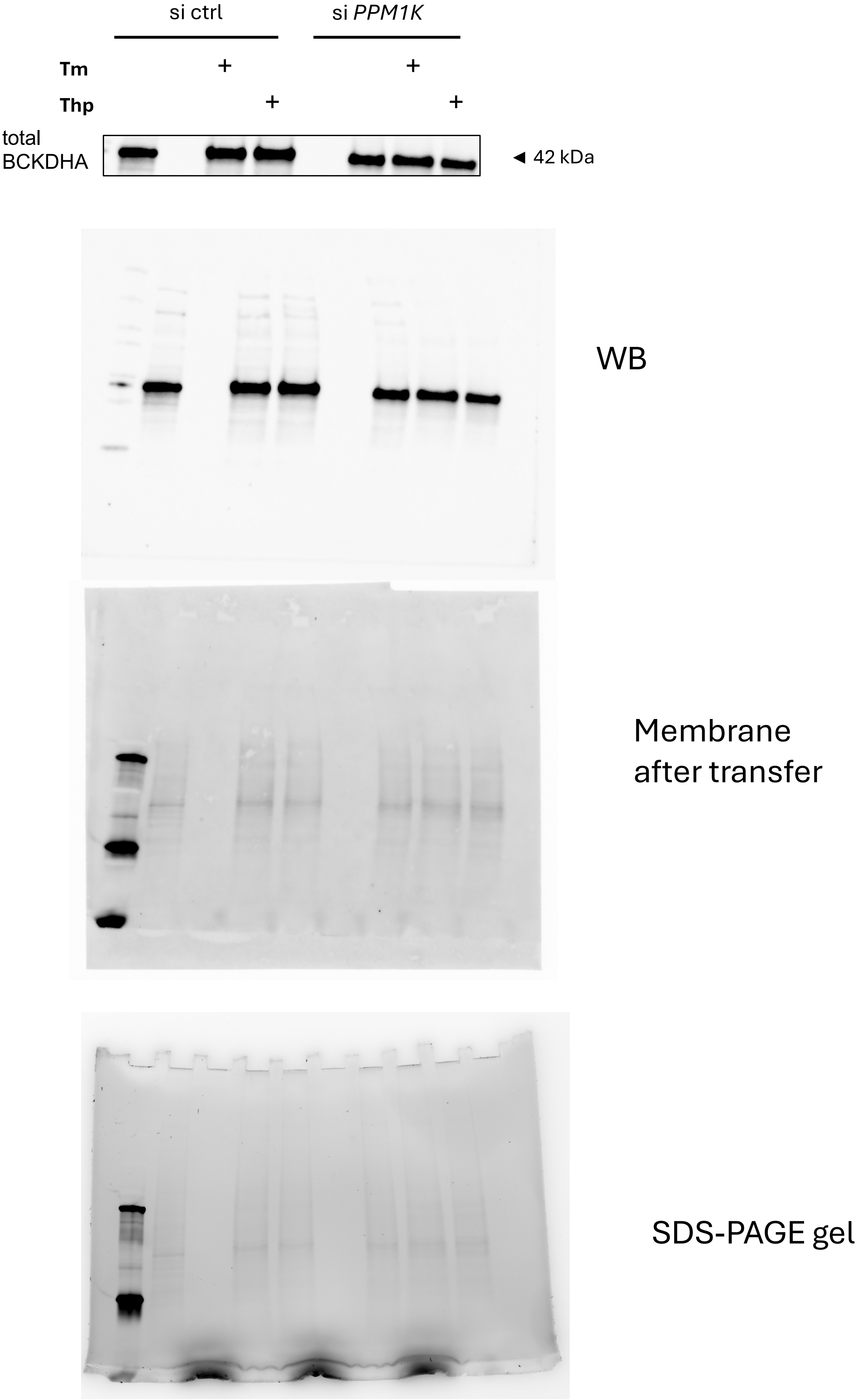


si ctrl
si *PPM1K*
Tm + +
Thp + +
total BCKDHA
◄ 42 kDa
WB
Membrane after transfer
SDS-PAGE gel

### Ad. Figure 9.

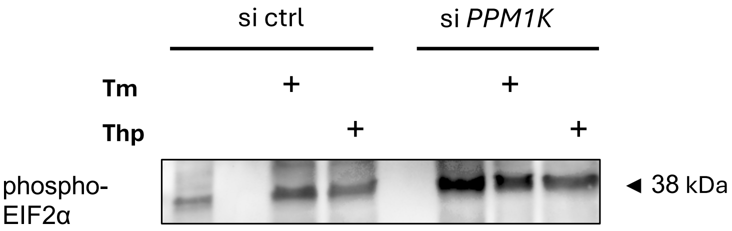


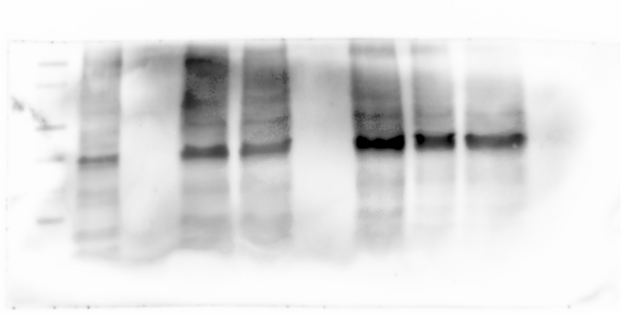

WB

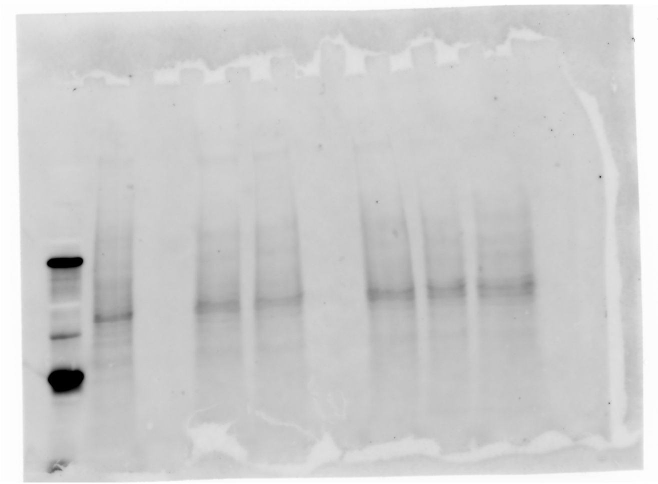

Membrane after transfer

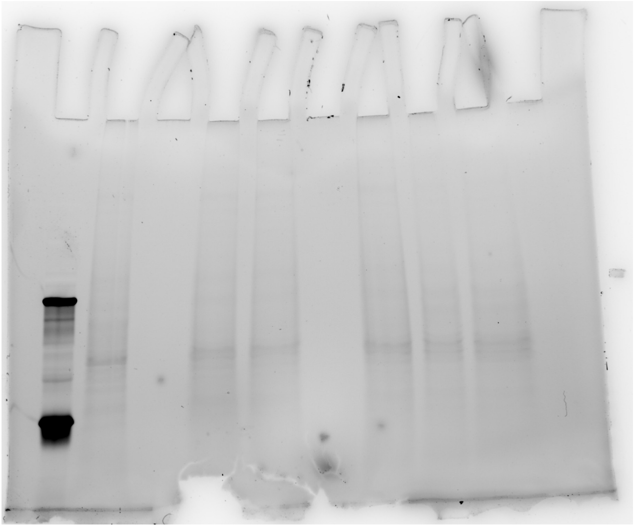

SDS-PAGE gel

### Ad. Figure 9.

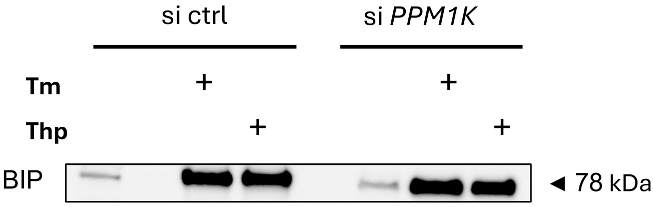


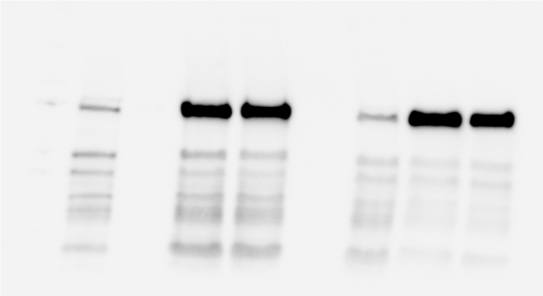

WB (stripped 1x: after total BCKDHA)

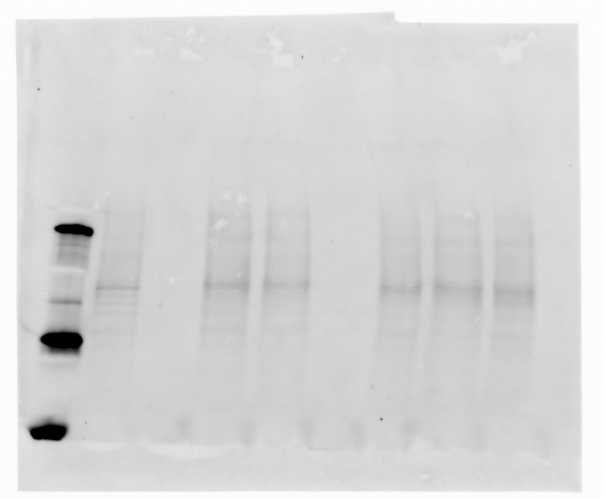

Membrane after transfer

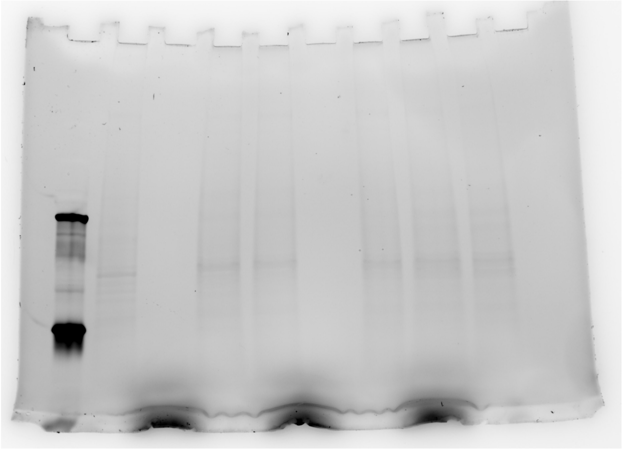

SDS-PAGE gel

### Ad. Figure 9.

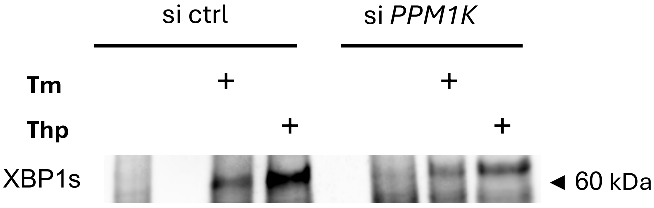


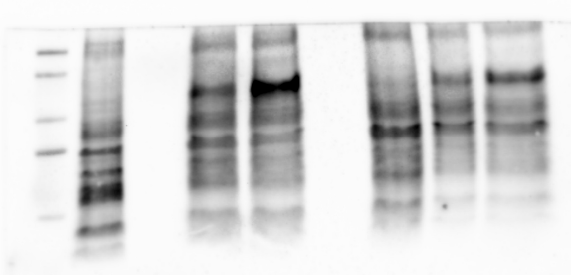

WB (stripped 1x: after pEIF2a)

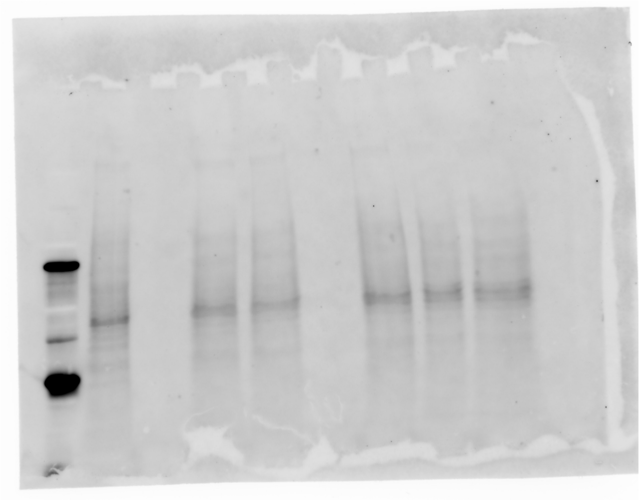

Membrane after transfer

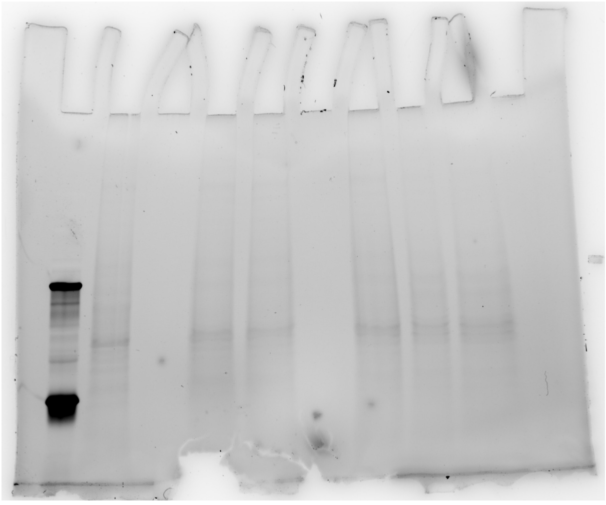

SDS-PAGE gel
