## Supplementary Figures, Data sets, Tables and Materials for "ER Stress Hormesis Is Associated with Adaptive Gene Expression Signatures That Persist Despite Resolution of Canonical UPR Signaling": Supplementary Tables.docx

**Supplementary Table 1.** Layout of the custom 96-well TaqMan expression array used for the first-stage validation of RNA-seq results (Thermo Fisher Scientific/Life Technologies, Warsaw, Poland).

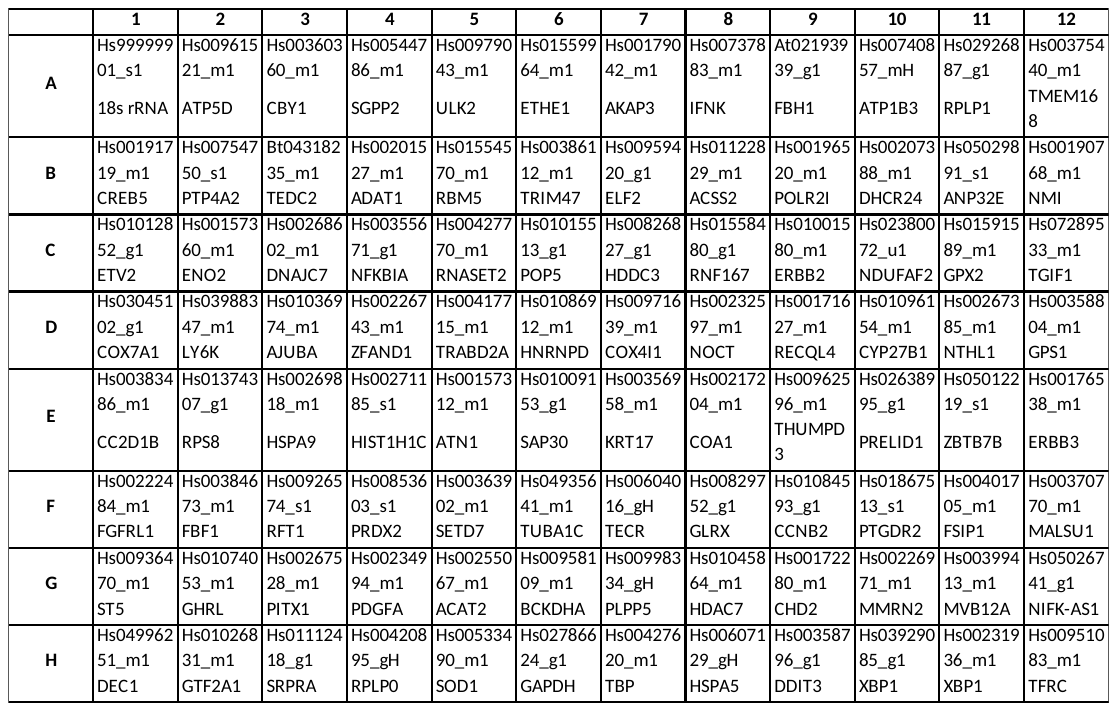

**Supplementary Table 2A.** Layout of the custom 96-well TaqMan expression array used for the second-stage validation of RNA-seq results, part 1 (Thermo Fisher Scientific/Life Technologies, Warsaw, Poland).

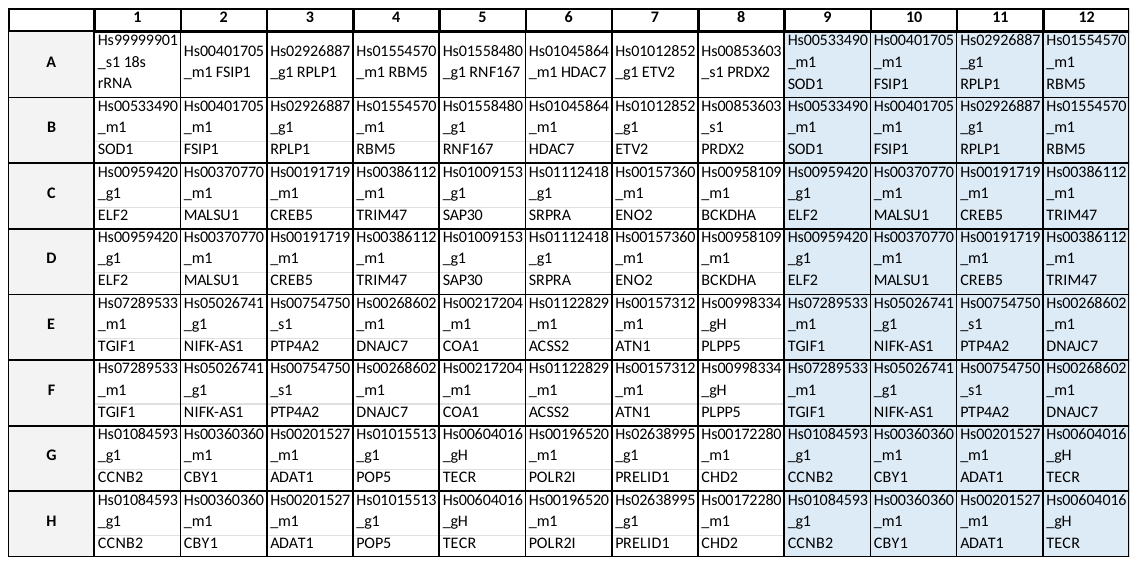

**Supplementary Table 2B.** Layout of the custom 96-well TaqMan expression array used for the second-stage validation of RNA-seq results, part 2 (Thermo Fisher Scientific/Life Technologies, Warsaw, Poland).

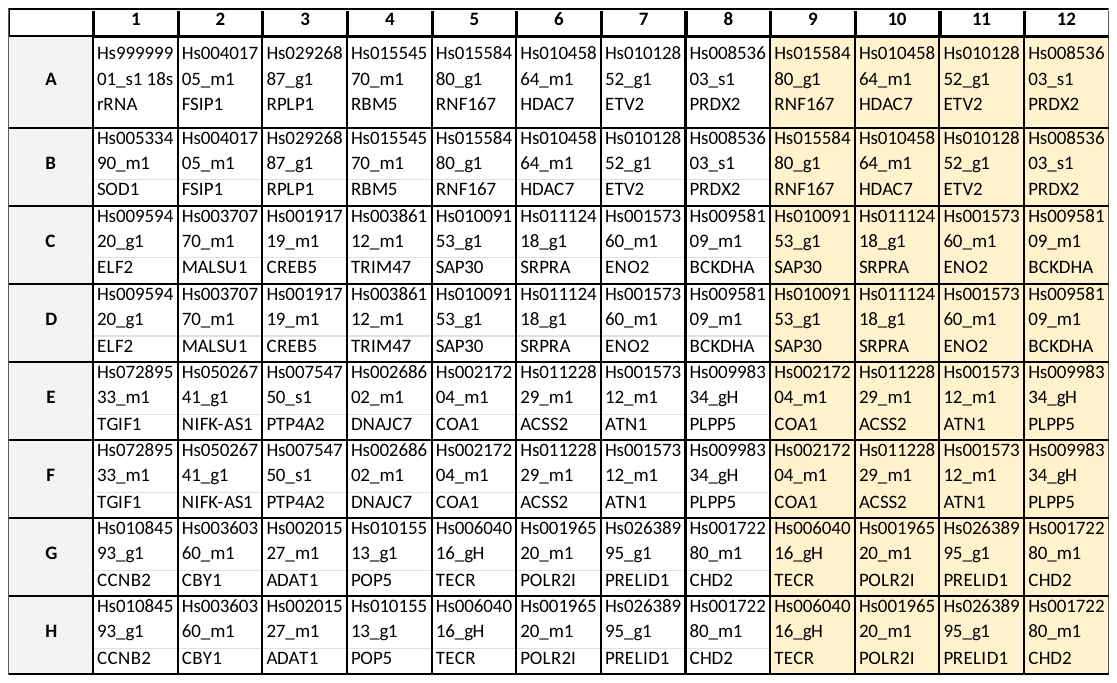
