## Supplementary figures and images for "ER Stress Hormesis Is Associated with Adaptive Gene Expression Signatures That Persist Despite Resolution of Canonical UPR Signaling"

### Supplementary Figure 1.pdf

# A

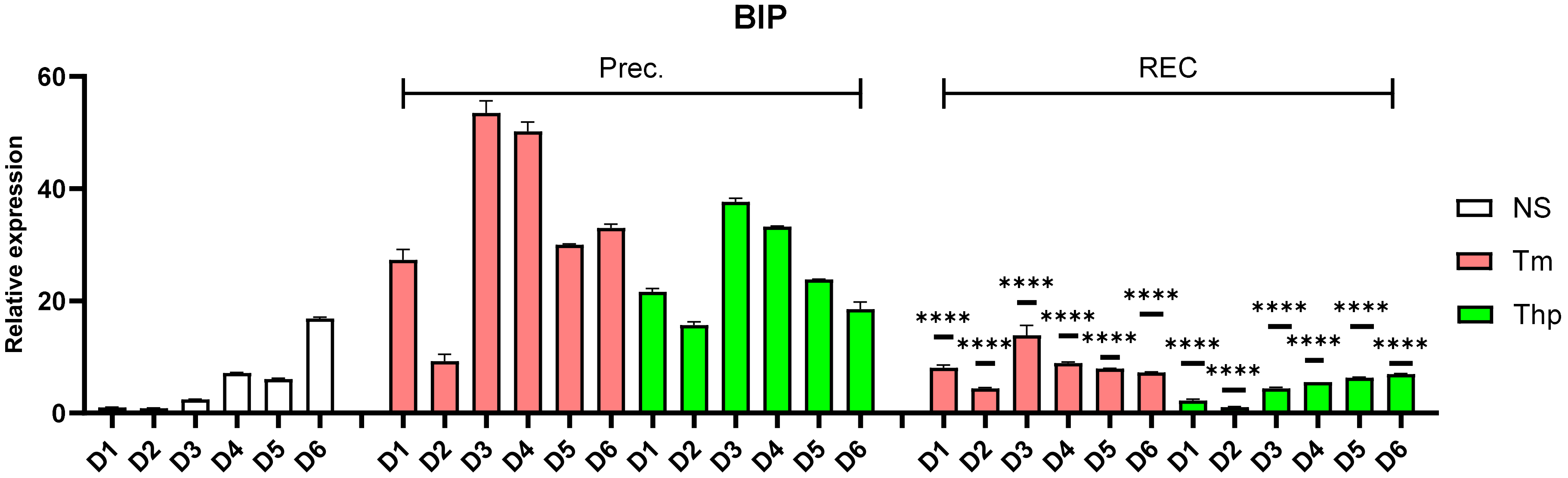


BIP
Prec.
REC
Relative expression
60
40
20
0
D1 D2 D3 D4 D5 D6
D1 D2 D3 D4 D5 D6 D1 D2 D3 D4 D5 D6
D1 D2 D3 D4 D5 D6 D1 D2 D3 D4 D5 D6
**** **** **** **** **** **** **** **** **** **** **** ****
NS
Tm
Thp

**B**

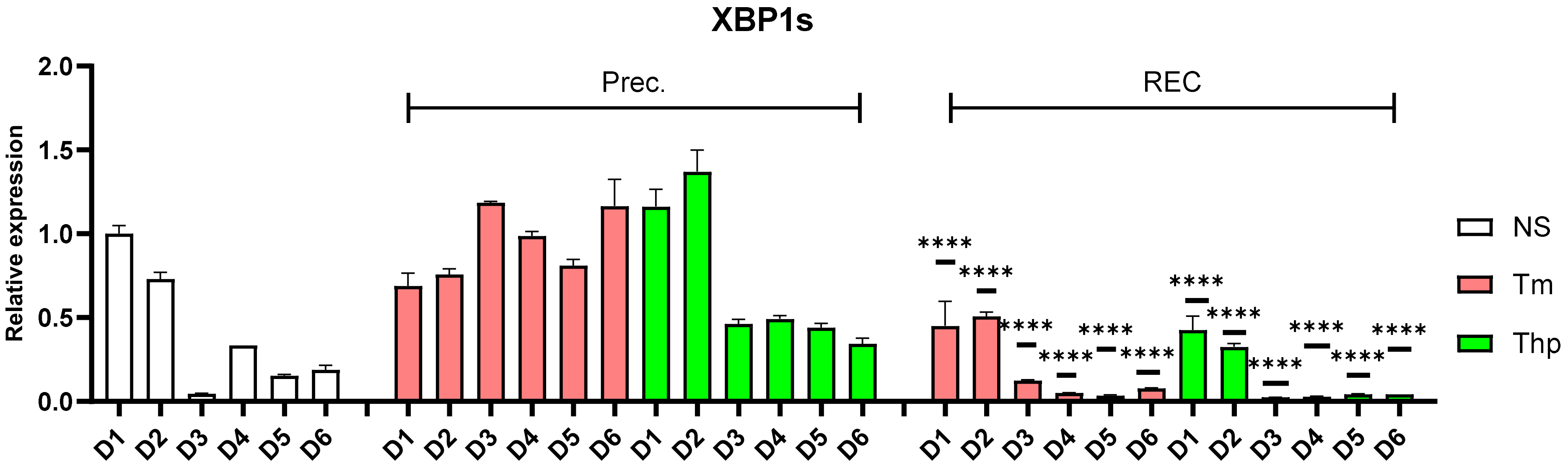

XBP1s
Relative expression
2.0
1.5
1.0
0.5
0.0
Prec.
REC
****
****
****
****
****
****
****
****
****
****
****
****
D1 D2 D3 D4 D5 D6
D1 D2 D3 D4 D5 D6 D1 D2 D3 D4 D5 D6
D1 D2 D3 D4 D5 D6 D1 D2 D3 D4 D5 D6
NS
Tm
Thp

# C

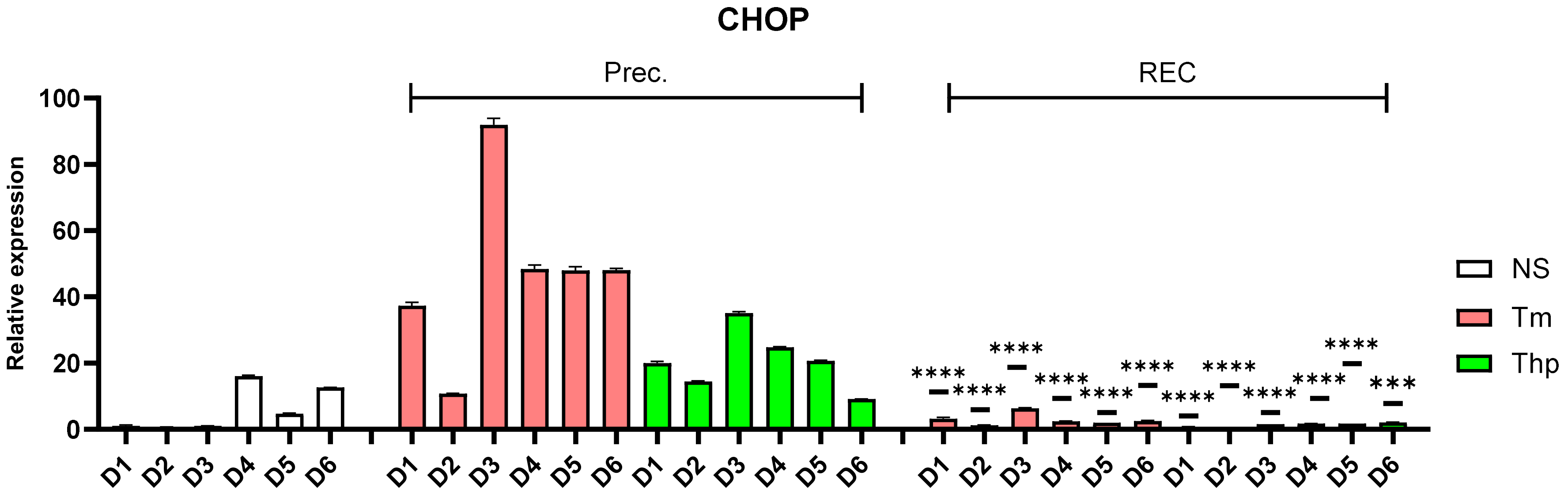


CHOP
Prec.
REC
Relative expression
100
80
60
40
20
0
D1 D2 D3 D4 D5 D6
D1 D2 D3 D4 D5 D6 D1 D2 D3 D4 D5 D6
D1 D2 D3 D4 D5 D6 D1 D2 D3 D4 D5 D6
**** **** **** **** **** **** **** **** **** **** **** ***
NS
Tm
Thp

### Supplementary Figure 3.pdf

#### Supplementary Figure 3.

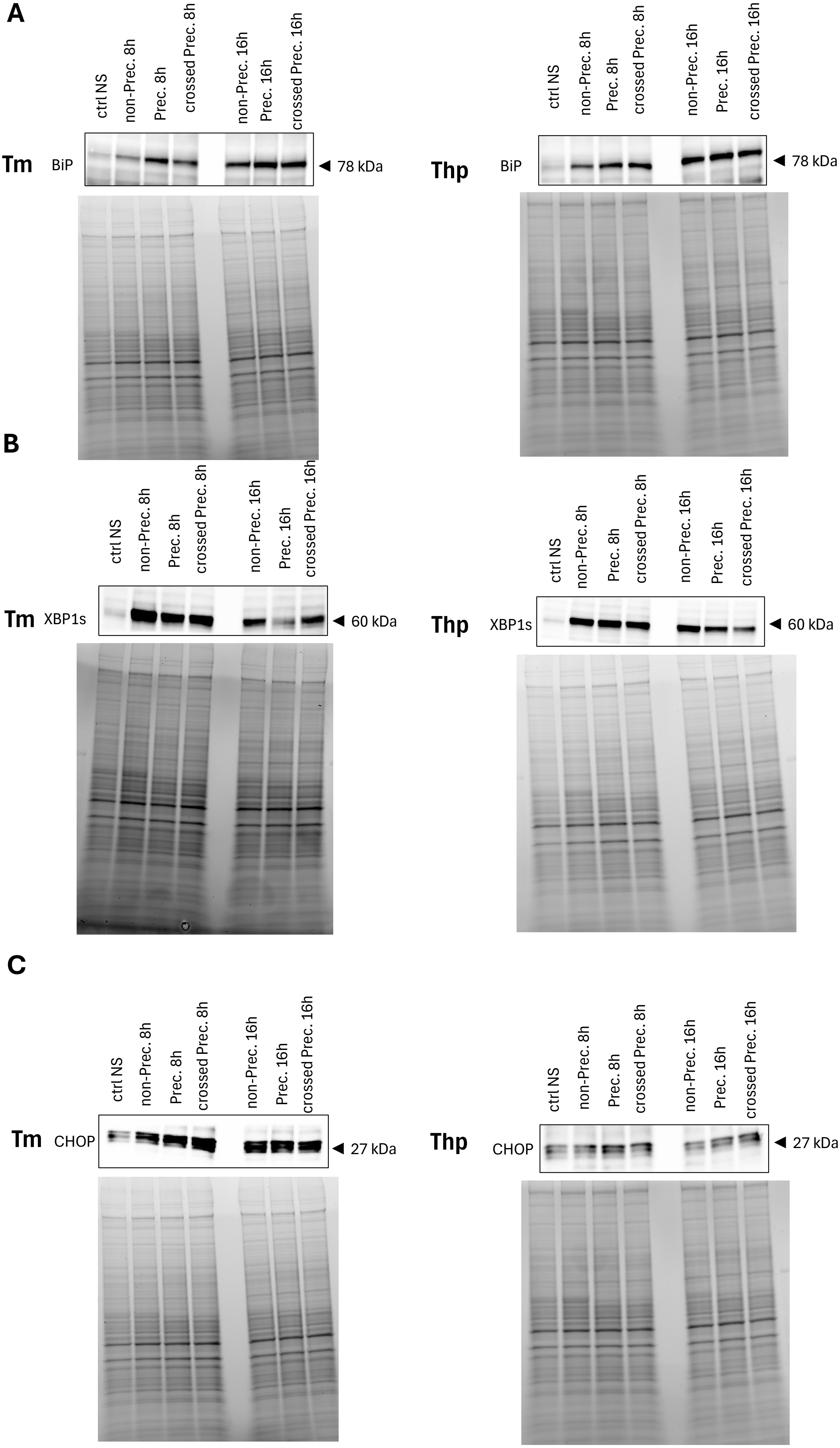

### Supplementary Figure 6.pdf

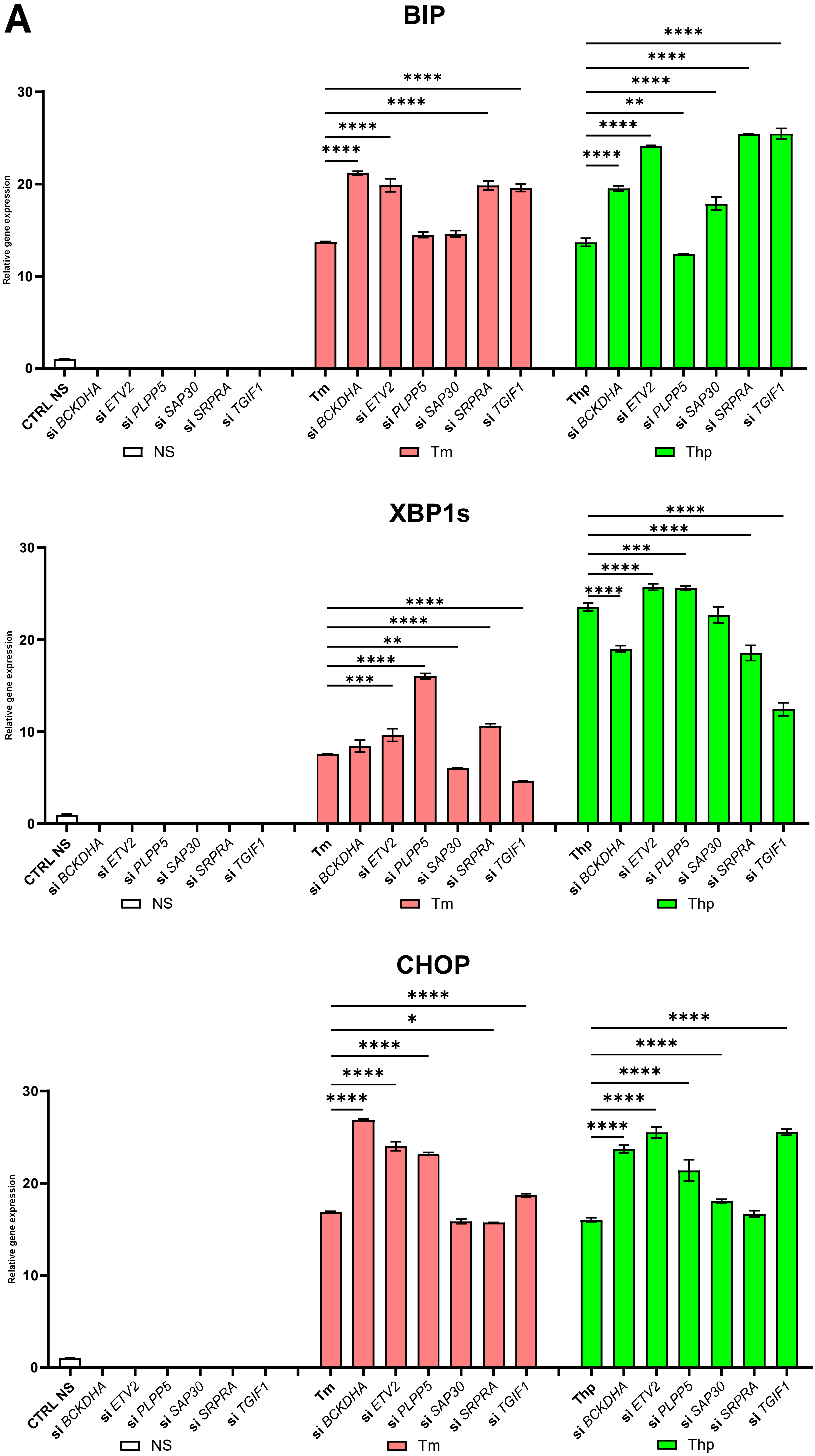

A
BIP
Relative gene expression
30
20
10
0
****
****
****
****
****
****
****
**
****
****
CTRL NS
si BCKDHA
si ETV2
si PLPP5
si SAP30
si SRPRA
si TGIF1
Tm
si BCKDHA
si ETV2
si PLPP5
si SAP30
si SRPRA
si TGIF1
Thp
si BCKDHA
si ETV2
si PLPP5
si SAP30
si SRPRA
si TGIF1
NS
Tm
Thp
XBP1s
Relative gene expression
30
20
10
0
****
****
**
****
***
****
****
***
****
****
CTRL NS
si BCKDHA
si ETV2
si PLPP5
si SAP30
si SRPRA
si TGIF1
Tm
si BCKDHA
si ETV2
si PLPP5
si SAP30
si SRPRA
si TGIF1
Thp
si BCKDHA
si ETV2
si PLPP5
si SAP30
si SRPRA
si TGIF1
NS
Tm
Thp
CHOP
Relative gene expression
30
20
10
0
****
*
****
****
****
****
****
****
****
****
CTRL NS
si BCKDHA
si ETV2
si PLPP5
si SAP30
si SRPRA
si TGIF1
Tm
si BCKDHA
si ETV2
si PLPP5
si SAP30
si SRPRA
si TGIF1
Thp
si BCKDHA
si ETV2
si PLPP5
si SAP30
si SRPRA
si TGIF1
NS
Tm
Thp

**B**

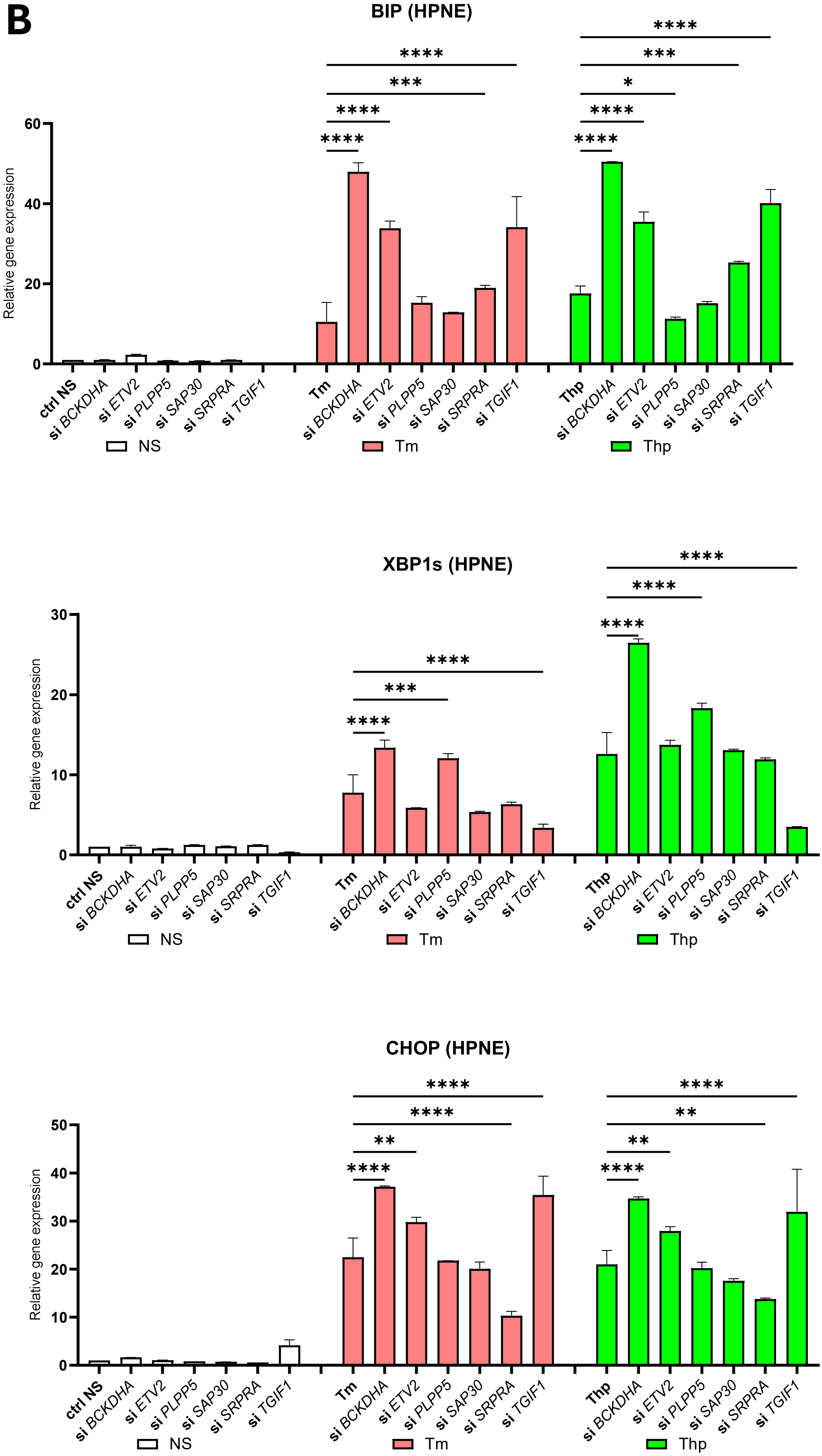

BIP (HPNE)
Relative gene expression
60
40
20
0
****
***
****
****
****
***
*
****
****
ctrl NS
si BCKDHA
si ETV2
si PLPP5
si SAP30
si SRPRA
si TGIF1
Tm
si BCKDHA
si ETV2
si PLPP5
si SAP30
si SRPRA
si TGIF1
Thp
si BCKDHA
si ETV2
si PLPP5
si SAP30
si SRPRA
si TGIF1
NS
Tm
Thp
XBP1s (HPNE)
Relative gene expression
30
20
10
0
****
***
****
****
****
****
ctrl NS
si BCKDHA
si ETV2
si PLPP5
si SAP30
si SRPRA
si TGIF1
Tm
si BCKDHA
si ETV2
si PLPP5
si SAP30
si SRPRA
si TGIF1
Thp
si BCKDHA
si ETV2
si PLPP5
si SAP30
si SRPRA
si TGIF1
NS
Tm
Thp
CHOP (HPNE)
Relative gene expression
50
40
30
20
10
0
****
****
**
****
****
**
**
****
ctrl NS
si BCKDHA
si ETV2
si PLPP5
si SAP30
si SRPRA
si TGIF1
Tm
si BCKDHA
si ETV2
si PLPP5
si SAP30
si SRPRA
si TGIF1
Thp
si BCKDHA
si ETV2
si PLPP5
si SAP30
si SRPRA
si TGIF1
NS
Tm
Thp

**C**

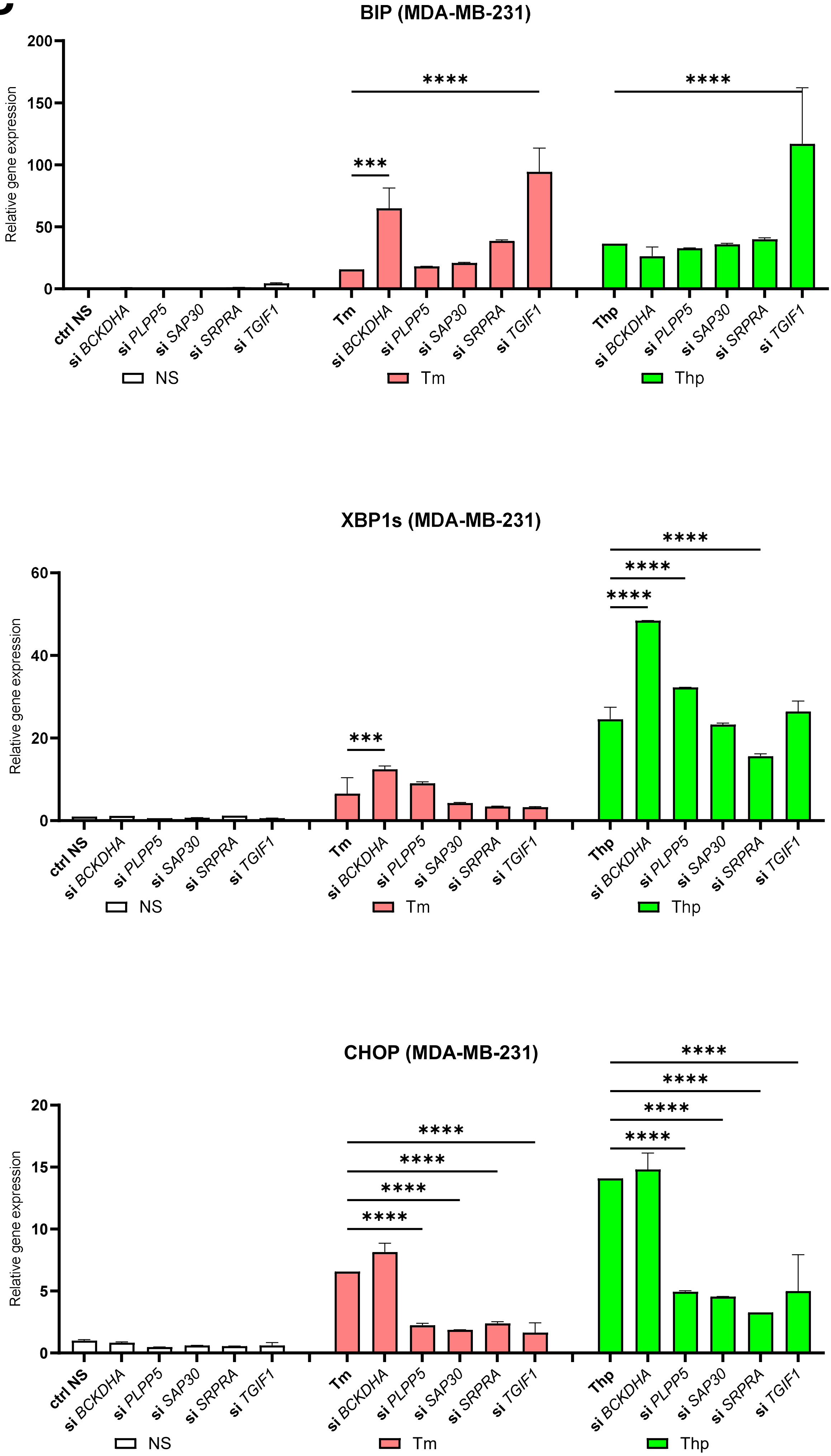

BIP (MDA-MB-231)
Relative gene expression
200
150
100
50
0
***
****
****
ctrl NS
si BCKDHA
si PLPP5
si SAP30
si SRPRA
si TGIF1
Tm
si BCKDHA
si PLPP5
si SAP30
si SRPRA
si TGIF1
Thp
si BCKDHA
si PLPP5
si SAP30
si SRPRA
si TGIF1
NS
Tm
Thp
XBP1s (MDA-MB-231)
Relative gene expression
60
40
20
0
***
****
****
****
ctrl NS
si BCKDHA
si PLPP5
si SAP30
si SRPRA
si TGIF1
Tm
si BCKDHA
si PLPP5
si SAP30
si SRPRA
si TGIF1
Thp
si BCKDHA
si PLPP5
si SAP30
si SRPRA
si TGIF1
NS
Tm
Thp
CHOP (MDA-MB-231)
Relative gene expression
20
15
10
5
0
****
****
****
****
****
****
****
****
ctrl NS
si BCKDHA
si PLPP5
si SAP30
si SRPRA
si TGIF1
Tm
si BCKDHA
si PLPP5
si SAP30
si SRPRA
si TGIF1
Thp
si BCKDHA
si PLPP5
si SAP30
si SRPRA
si TGIF1
NS
Tm
Thp

### Supplementary Figure 8.pdf

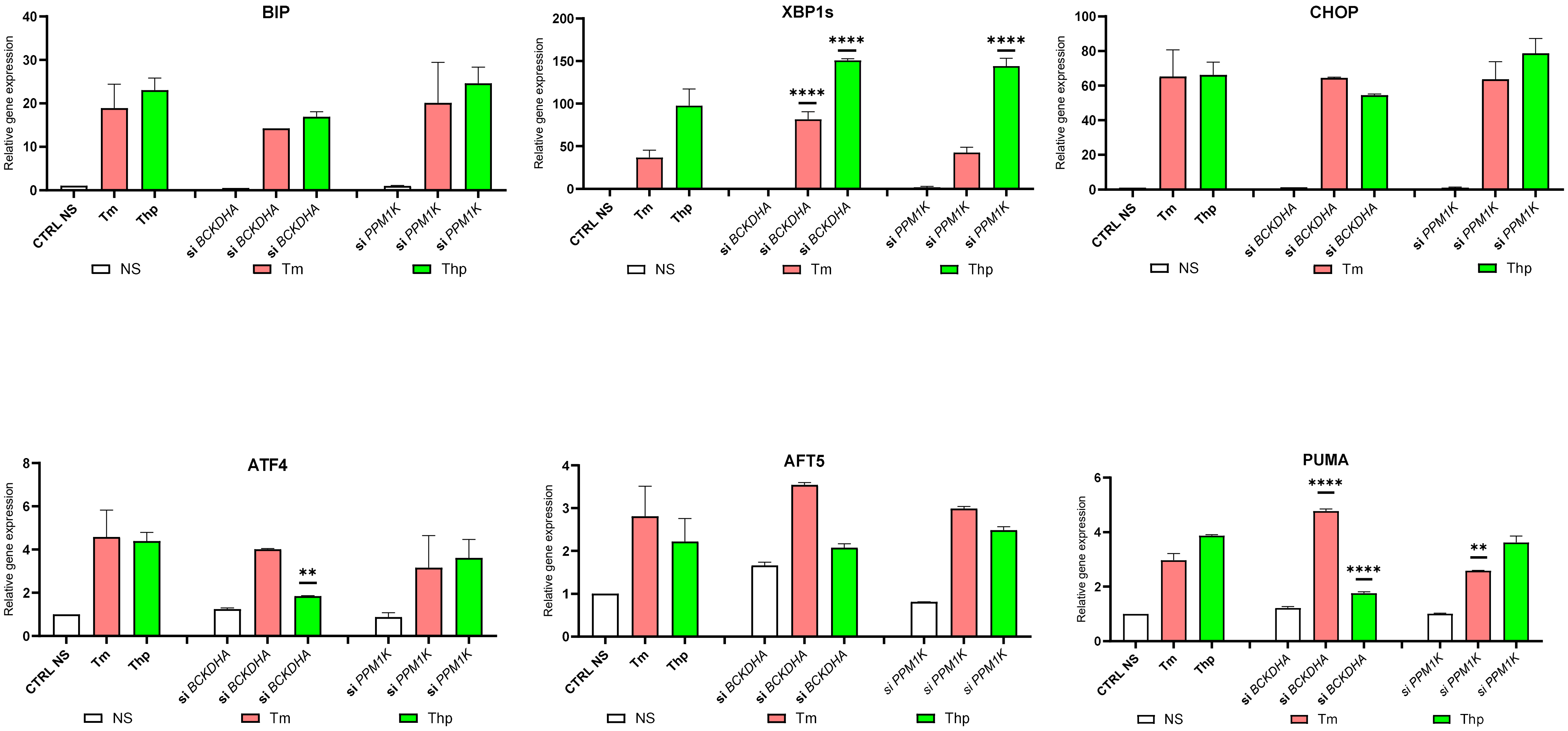

BIP
Relative gene expression
40
30
20
10
0
CTRL NS
Tm
Thp
si BCKDHA
si BCKDHA
si BCKDHA
si PPM1K
si PPM1K
si PPM1K
NS
Tm
Thp

XBP1s
Relative gene expression
200
150
100
50
0
****
****
****
CTRL NS
Tm
Thp
si BCKDHA
si BCKDHA
si BCKDHA
si PPM1K
si PPM1K
si PPM1K
NS
Tm
Thp

CHOP
Relative gene expression
100
80
60
40
20
0
CTRL NS
Tm
Thp
si BCKDHA
si BCKDHA
si BCKDHA
si PPM1K
si PPM1K
si PPM1K
NS
Tm
Thp

ATF4
Relative gene expression
8
6
4
2
0
**
CTRL NS
Tm
Thp
si BCKDHA
si BCKDHA
si BCKDHA
si PPM1K
si PPM1K
si PPM1K
NS
Tm
Thp

AFT5
Relative gene expression
4
3
2
1
0
CTRL NS
Tm
Thp
si BCKDHA
si BCKDHA
si BCKDHA
si PPM1K
si PPM1K
si PPM1K
NS
Tm
Thp

PUMA
Relative gene expression
6
4
2
0
****
****
**
CTRL NS
Tm
Thp
si BCKDHA
si BCKDHA
si BCKDHA
si PPM1K
si PPM1K
si PPM1K
NS
Tm
Thp

### Supplementary Figure 9.pdf

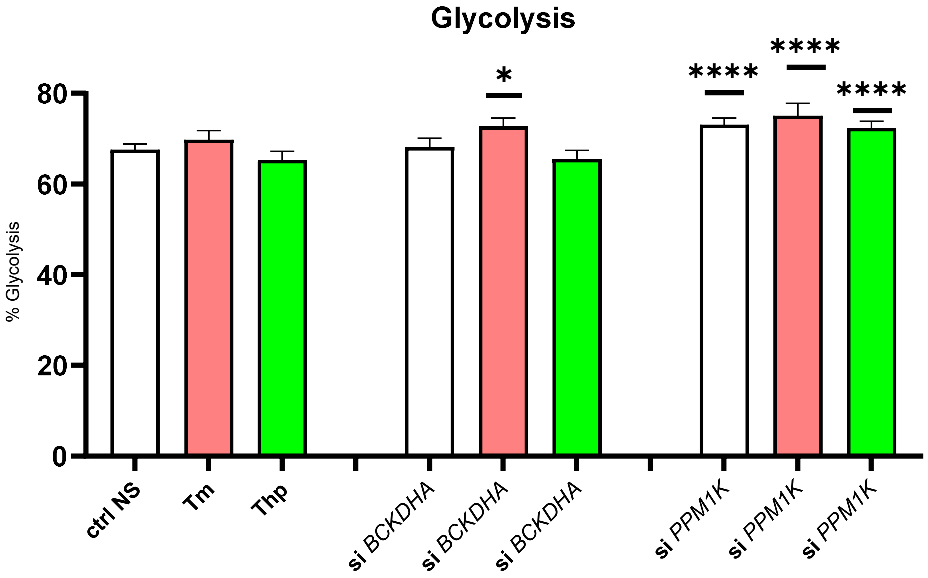

Glycolysis
% Glycolysis
80
60
40
20
0
*
****
****
****
ctrl NS
Tm
Thp
si *BCKDHA*
si *BCKDHA*
si *BCKDHA*
si *PPM1K*
si *PPM1K*
si *PPM1K*


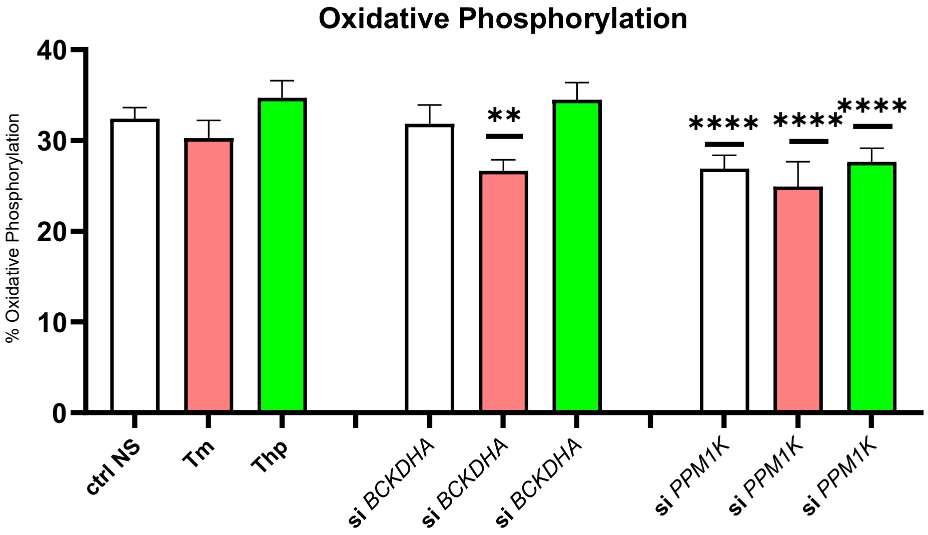

Oxidative Phosphorylation
% Oxidative Phosphorylation
40
30
20
10
0
**
****
****
****
ctrl NS
Tm
Thp
si *BCKDHA*
si *BCKDHA*
si *BCKDHA*
si *PPM1K*
si *PPM1K*
si *PPM1K*

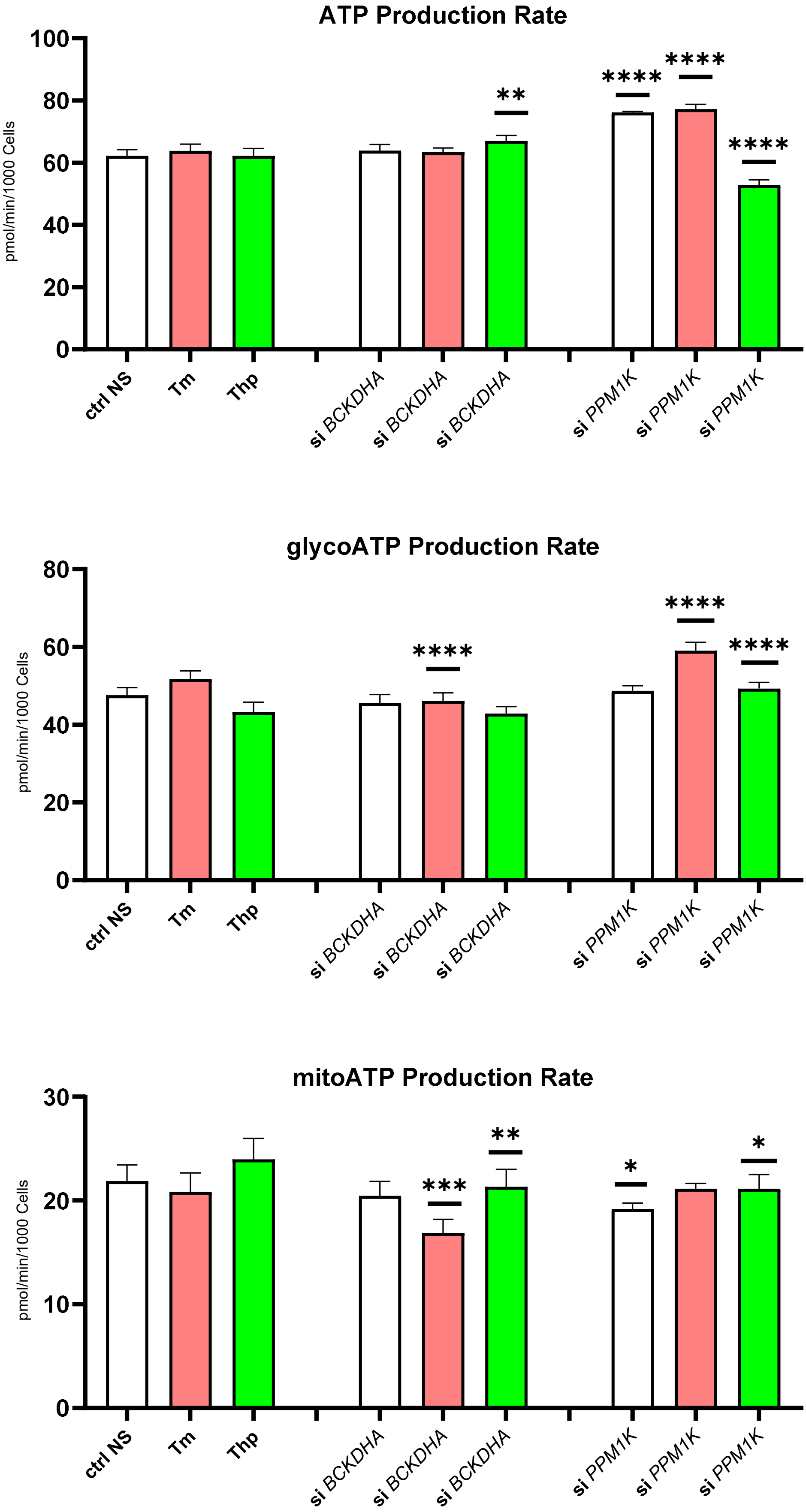

ATP Production Rate
pmol/min/1000 Cells
100
80
60
40
20
0
**
****
****
****
ctrl NS
Tm
Thp
si BCKDHA
si BCKDHA
si BCKDHA
si PPM1K
si PPM1K
si PPM1K
glycoATP Production Rate
pmol/min/1000 Cells
80
60
40
20
0
****
****
****
ctrl NS
Tm
Thp
si BCKDHA
si BCKDHA
si BCKDHA
si PPM1K
si PPM1K
si PPM1K
mitoATP Production Rate
pmol/min/1000 Cells
30
20
10
0
***
**
*
*
ctrl NS
Tm
Thp
si BCKDHA
si BCKDHA
si BCKDHA
si PPM1K
si PPM1K
si PPM1K

### Supplementary Material 2.pdf

**si *BCKDHA***

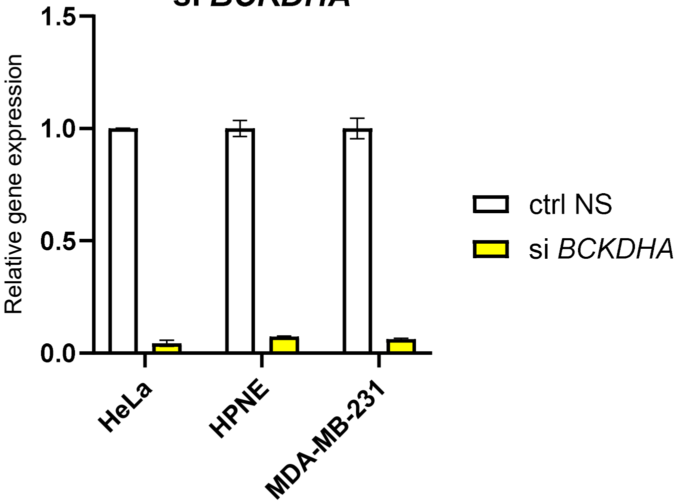


**si *ETV2***

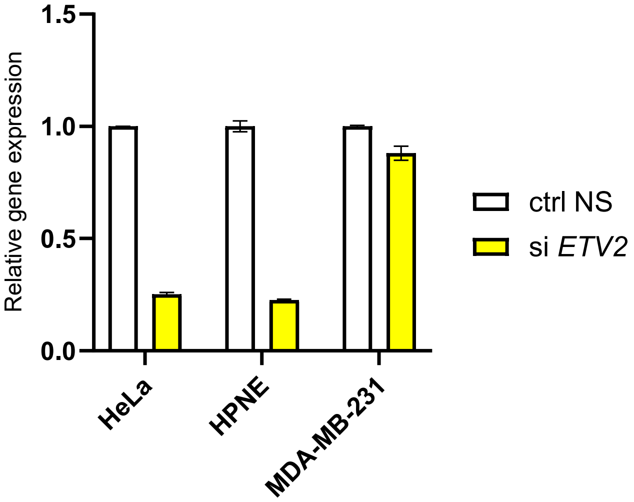


**si *PLPP5***

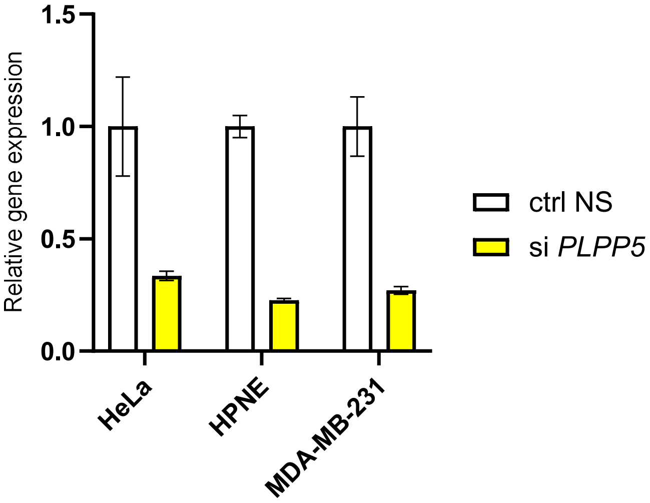

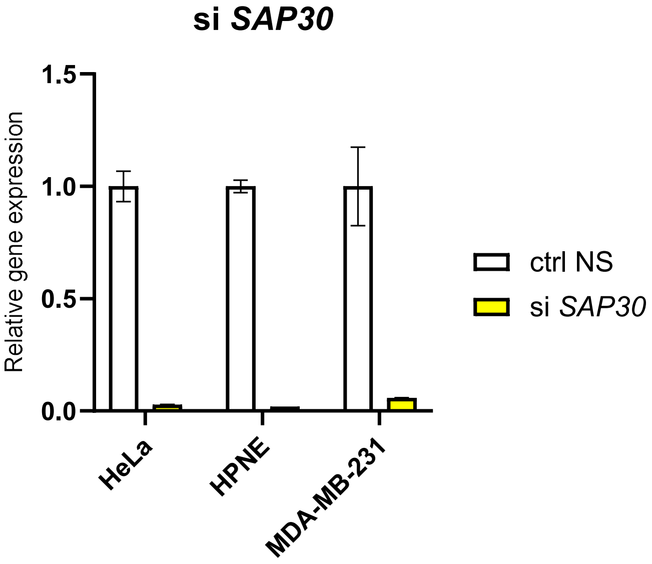

si *SAP30*
Relative gene expression
1.5
1.0
0.5
0.0
HeLa
HPNE
MDA-MB-231
ctrl NS
si *SAP30*


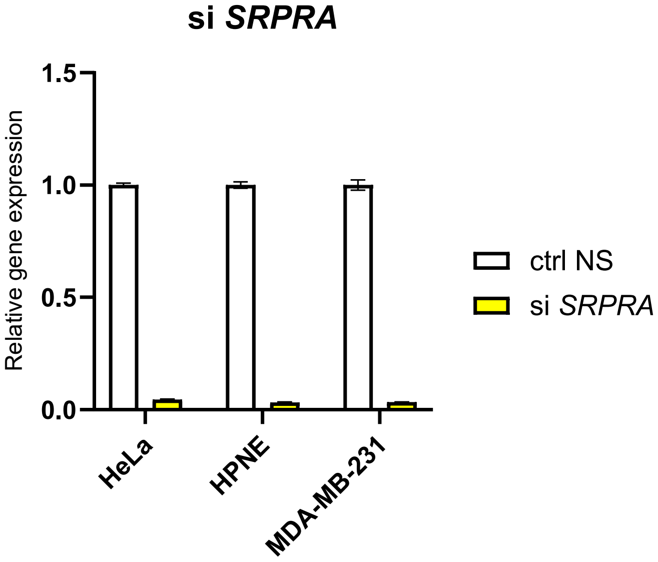

si *SRPRA*
Relative gene expression
1.5
1.0
0.5
0.0
HeLa
HPNE
MDA-MB-231
ctrl NS
si *SRPRA*


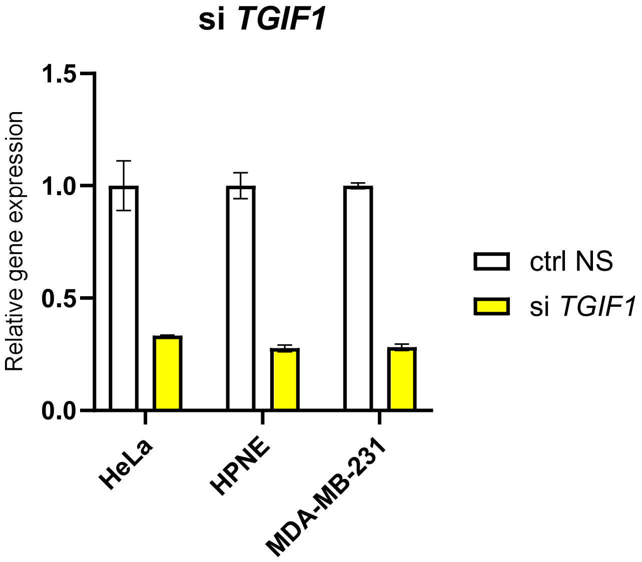

si *TGIF1*
Relative gene expression
1.5
1.0
0.5
0.0
HeLa
HPNE
MDA-MB-231
ctrl NS
si *TGIF1*

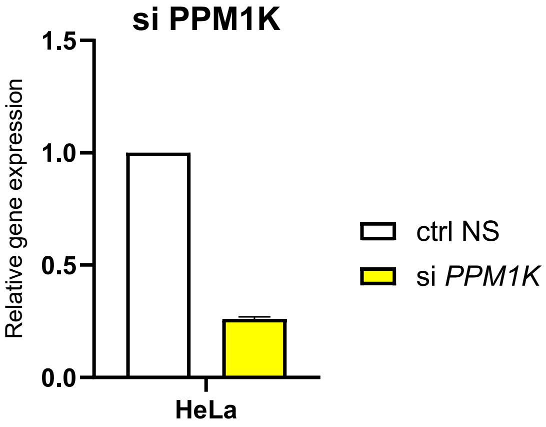

si PPM1K
Relative gene expression
1.5
1.0
0.5
0.0
HeLa
ctrl NS
si *PPM1K*
